# Fungicidal Cysteine Derivatives Active against Azole-Resistant *Cryptococcus* Induce Transcriptional Responses Distinct from Azoles and Polyenes

**DOI:** 10.64898/2026.12.15.774270

**Authors:** Mohammed K. Abd El-Gaber, Mario Djugovski, Mohamed M. Hefina, Tomayo Berida, Rebekah G. Watson, Camaron R. Hole, Sudeshna Roy

## Abstract

Cryptococcal meningitis causes an estimated 112,000 deaths each year. The three available drug classes are limited by toxicity, fungistatic activity, or emerging resistance. Through phenotypic screening of an in-house library, we identified an L-cysteine derivative as a hit compound with modest activity against *Cryptococcus neoformans*. This prompted a structure-activity optimization campaign across the eastern, western, and central regions of the hit compound and generated analogs with MIC values as low as 2 µg/mL and selectivity indices up to 32 over three mammalian cell lines. Lead compound **11** demonstrated fungicidal activity against *C. neoformans* with time-kill kinetics matching amphotericin B. Compound **11** retained potency against fluconazole-resistant clinical isolates of *C. neoformans* and *C. gattii* and also showed activity against *Candida* species and *Aspergillus fumigatus* isolates. Interestingly, RNA sequencing revealed an early transcriptional response to **11** that is distinct from that of fluconazole and amphotericin B, characterized by the upregulation of ABC transporters, lipid metabolism genes, redox-associated enzymes, and mitochondrially encoded oxidative phosphorylation transcripts. Moreover, compound **11** did not inhibit mammalian respiratory complexes I, II, or IV at concentrations ten-fold above its antifungal IC_50_, indicating a lack of host mitochondrial toxicity. We also observed that compound **11** reached the brain with a brain/plasma ratio of ∼0.25 following intraperitoneal administration in mice, and reduced the fungal burden in the brain, spleen, and lung in a murine model of cryptococcosis, despite limited exposure. These findings identify L-cysteine derivatives as a new class of fungicidal agents that retain activity against drug-resistant fungal pathogens and show proof-of-concept *in vivo* efficacy. Given their favorable safety profile, these derivatives demonstrate strong potential for further development as therapeutics for cryptococcal meningitis and other invasive fungal infections.

## INTRODUCTION

Invasive fungal infections pose a significant and often underrecognized global health burden, particularly among immunocompromised individuals. Among these pathogens, *Cryptococcus neoformans* stands out as a leading cause of life-threatening fungal meningitis, especially in people with advanced HIV/AIDS. Globally, cryptococcal meningitis is estimated to cause approximately 152,000 cases and 112,000 deaths annually, accounting for a substantial proportion of AIDS-related mortality.^1–3^

Cryptococcal infection is typically acquired via inhalation of fungal spores, with initial pulmonary involvement that can progress to hematogenous dissemination and central nervous system (CNS) invasion, resulting in meningitis associated with high morbidity and mortality.^4^

Current treatment options for cryptococcal infections remain limited and rely primarily on three drug classes: polyenes (amphotericin B, which is the representative antifungal used for invasive fungal infections from this class), nucleic acid analogues (flucytosine), and azoles (fluconazole). Standard induction therapy consists of amphotericin B combined with flucytosine for 2–4 weeks, followed by consolidation and maintenance phases with fluconazole for 6–12 months.^5–7^ Although amphotericin B exhibits the highest early fungicidal activity, it is associated with substantial nephrotoxicity and infusion-related reactions.^8^ Flucytosine can cause dose-dependent bone marrow suppression leading to cytopenias and requires therapeutic drug monitoring and regular hematologic assessment.^9^ Fluconazole is generally well tolerated for long-term suppression but is primarily fungistatic against *Cryptococcus* species at standard therapeutic doses.^10^

Despite increasing clinical demand, the development of new therapeutics for cryptococcal infections remains limited, with most efforts focused on repurposing or reformulating existing antifungal agents.^10–12^ Although several antifungal candidates are in clinical development, many lack intrinsic activity against *Cryptococcus* species or exhibit suboptimal physicochemical properties for blood–brain barrier penetration, resulting in insufficient CNS exposure.^13^ Furthermore, emerging fluconazole resistance in C*. neoformans* and *C. gattii* threatens the effectiveness of existing therapies.^14^ These challenges highlight the need for new fungicidal agents that combine activity against drug-resistant *Cryptococcus* with improved safety profiles, and adequate CNS exposure.^15^

Phenotypic screening has proven to be a valuable approach for discovering bioactive compounds independent of predefined molecular targets and has yielded multiple anti-infective agents. As part of our ongoing efforts to discover new antimicrobial scaffolds,^16–18^ we screened a structurally diverse in-house compound library and identified cysteine-derived compound **1** as a hit with selective activity against *C. neoformans*. Herein, we report the design, synthesis, and biological evaluation of cysteine derivatives as a new class of antifungal agents with activity against *Cryptococcus* species and other fungal pathogens, including drug-resistant clinical isolates. Structure–activity relationship (SAR) studies identified several analogs with potent antifungal activity against *C. neoformans* and favorable selectivity indices (SI) when evaluated against three mammalian cell lines. We further characterized the antifungal spectrum and fungicidal activity of the selected lead compound **11**, evaluated its *in vitro* drug-like properties and pharmacokinetic profile, and investigated its efficacy in a murine model of cryptococcal infection. To gain preliminary mechanistic insights, we also examined the transcriptional response induced by compound **11** and compared it with those induced by fluconazole and amphotericin B. Altogether, these findings identify L-cysteine derivatives as a promising new antifungal chemotype and provide a foundation for their further development against cryptococcal meningitis and other invasive fungal infections.

## RESULTS & DISCUSSION

### Hit Discovery & SAR Optimization

We identified L-cysteine derivative **1** as a hit through phenotypic screening of an in-house library of 200 compounds developed from our antituberculosis and antibacterial drug discovery programs (Figure 1). Compound **1** showed promising antifungal activity against *C. neoformans*, with a minimum inhibitory concentration (MIC) of 8 µg/mL and a half-maximal inhibitory concentration (IC_50_) of 19.20 µM, determined using the CLSI broth microdilution assay (BMA) method.^19^ Given the importance of selectivity over mammalian host cells in antifungal drug discovery, we also evaluated cytotoxicity in human hepatocellular carcinoma (HepG2) cells.^20–22^ Compound **1** exhibited a half-maximal cytotoxic concentration (CC_50_) of 22.48 µM and a selectivity index (SI = CC_50_/IC_50_) of 1.2.

**Figure 1.**
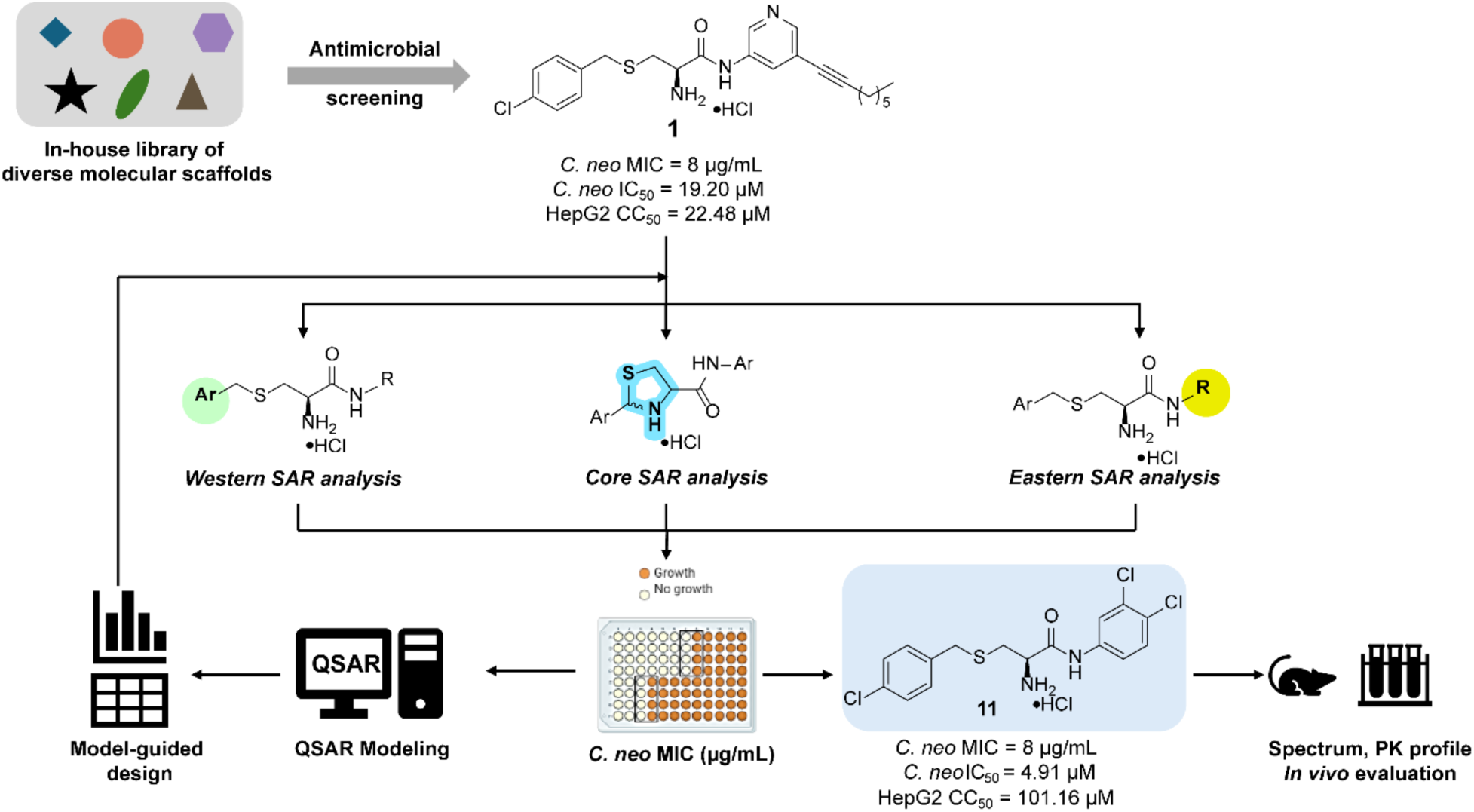
Discovery and QSAR-guided optimization of L-cysteine–derived antifungals. Phenotypic screening identified hit **1** with activity against *C. neoformans* (MIC = 8 µg/mL, IC_50_ = 19.20 µM, HepG2 SI = 1.2). QSAR-guided optimization targeted three scaffold regions independently: the western aryl (green), central cysteine core (blue), and eastern region (yellow). Lead **11** showed favorable potency and selectivity (MIC = 4 µg/mL, IC₅₀ = 4.91 µM, HepG2 SI = 21.04), and advanced to broader biological evaluations. MICs (µg/mL) were determined for all analogs; IC_50_ (µM) and CC_50_ (µM) values were determined only for selected potent compounds.

To improve the antifungal potency and selectivity of compound **1**, we synthesized and evaluated a series of analogs by modifying three regions of the cysteine scaffold: the eastern region, western aryl group, and central cysteine core (Figure 1). The resulting activity data were used to build a quantitative structure-activity relationship (QSAR) model. The model guided the choice of the new analogs to be synthesized in the subsequent design cycles. This SAR campaign initially identified our lead compound **11**, which showed enhanced potency and a favorable selectivity index (MIC = 4 µg/mL, IC_50_ = 4.91 µM; CC_50_ = 103.30 µM; SI = 21.04). Consequently, **11** was advanced into broader biological evaluation. The following sections detail the synthesis and comprehensive SAR of this novel series, the development of the QSAR model, and the biological evaluations of lead compound **11**.

### Chemistry

The synthetic strategies used to access the variations in the western and eastern regions of compound **1** and the rigidified core analog are demonstrated in Schemes 1–3. The synthetic route to compound **1** and its eastern-region analogs **3**–**15** is shown in Scheme 1. L-Cysteine was first subjected to alkylation with 4-chlorobenzyl bromide in THF/water mixture under basic conditions (NaOH).^23^ Upon completion of the alkylation step, the crude alkylated intermediate was treated with di-*tert*-butyl dicarbonate (Boc_2_O) to furnish the *S*-4-chlorobenzyl-*N*-Boc-protected L-cysteine acid **2** in 70% overall yield in a one pot operation.^23^ The subsequent amide bond formation was carried out either via ethyl chloroformate activation in the presence of triethylamine, followed by coupling with the appropriate amines,^24^ or by using (4-(4,6-dimethoxy-1,3,5-triazin-2-yl)-4-methylmorpholinium chloride) DMTMM-mediated coupling.^25^ The deprotection of Boc group with HCl in dioxane furnished the desired L-cysteine-based analogs as their hydrochloride salts (**1** and **3**–**15)** in 17–79% yield.

**Scheme 1: Synthesis of compound 1 and its eastern-region analogs 3–15^a^**

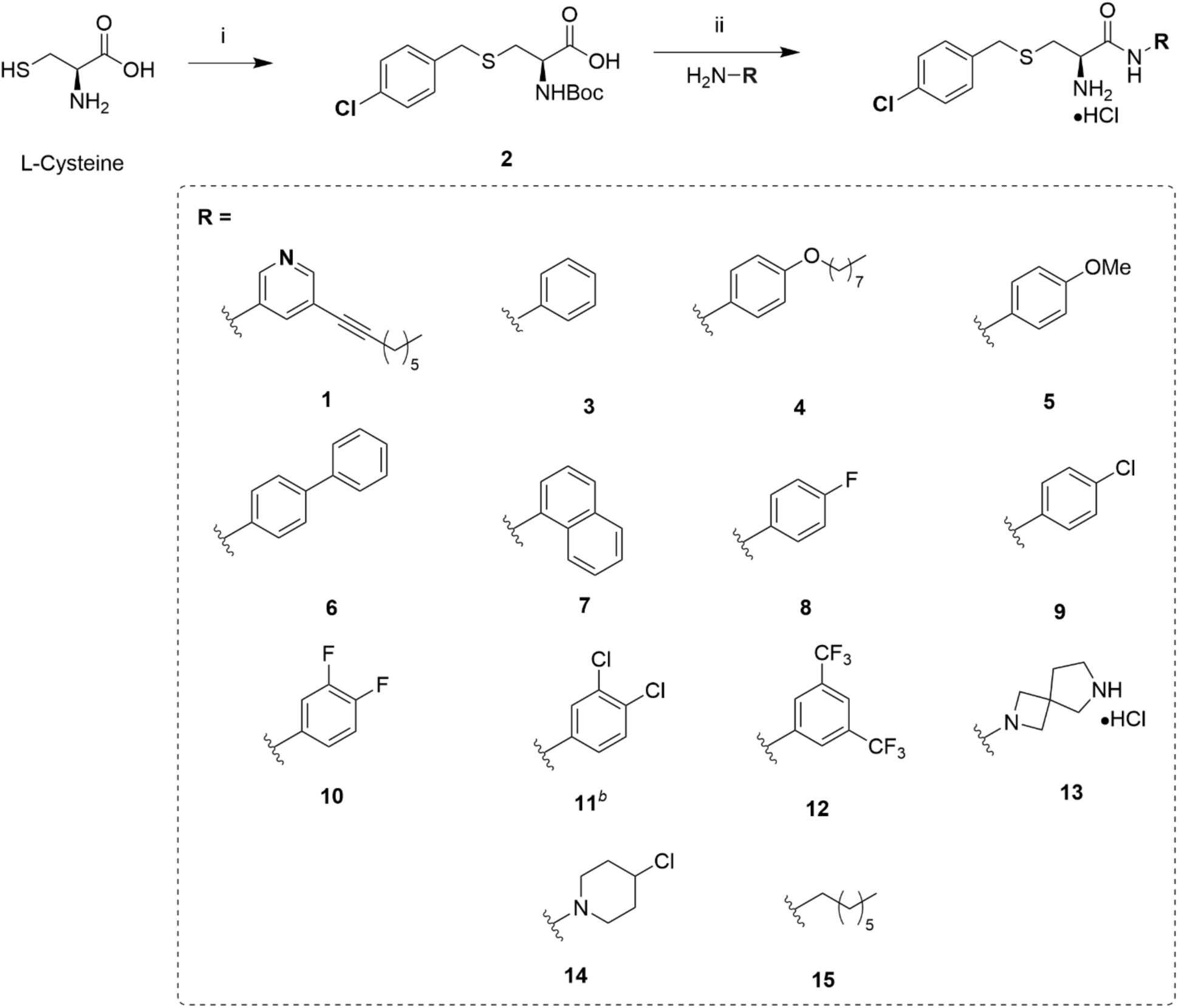

*^a^*Reagents and conditions: (i) 1 M NaOH in water/THF 1:1, 4-chlorobenzyl bromide, then add (Boc)₂O, rt, overnight, 70% yield; (ii) a. R-NH_2_, ethyl chloroformate, Et_3_N, THF, rt, 24 h, or R-NH_2_, DMTMM (4-(4,6-dimethoxy-1,3,5-triazin-2-yl)-4-methylmorpholinium chloride), DMF; b. 2.0 M HCl in diethyl ether, 1,4-dioxane, 40 °C, 24 h, 17–79% yield. *^b^* Enantiomeric ratio for compound **11** determined by chiral HPLC: 90:10.

The synthesis of the western-region analogs is shown in Scheme 2. L-Cysteine was alkylated with different substituted benzyl bromides using NaOH in THF/water, followed by Boc protection, generating the *S*-alkylated-*N*-Boc-protected L-cysteine acids **16**–**22** in 43–81% yield. These intermediates were coupled with selected aromatic amines, 1-naphthylamine **23**–**26**, 3,4-difluoroaniline **27**–**30**, 3,4-dichloroaniline **31** & **32**, and 3,5-dichloroaniline **33**, using ethyl chloroformate and triethylamine conditions. Deprotection of the Boc group under acidic conditions (HCl/dioxane) afforded the desired western-region analogs **23**‒**33** as hydrochloride salts in 6–42% yield. The susceptibility of the L-cysteine core to racemization under acidic conditions or during carboxyl activation was assessed by chiral HPLC for the lead **11** and the most potent analog **33**.^26,27^ The two derivatives exhibited enantiomeric ratios (*er*) of 90:10 and 98:2, respectively. Ongoing synthetic efforts are focused on minimizing racemization in this series.

**Scheme 2: Synthesis of western-region analogs 23-33^a^**

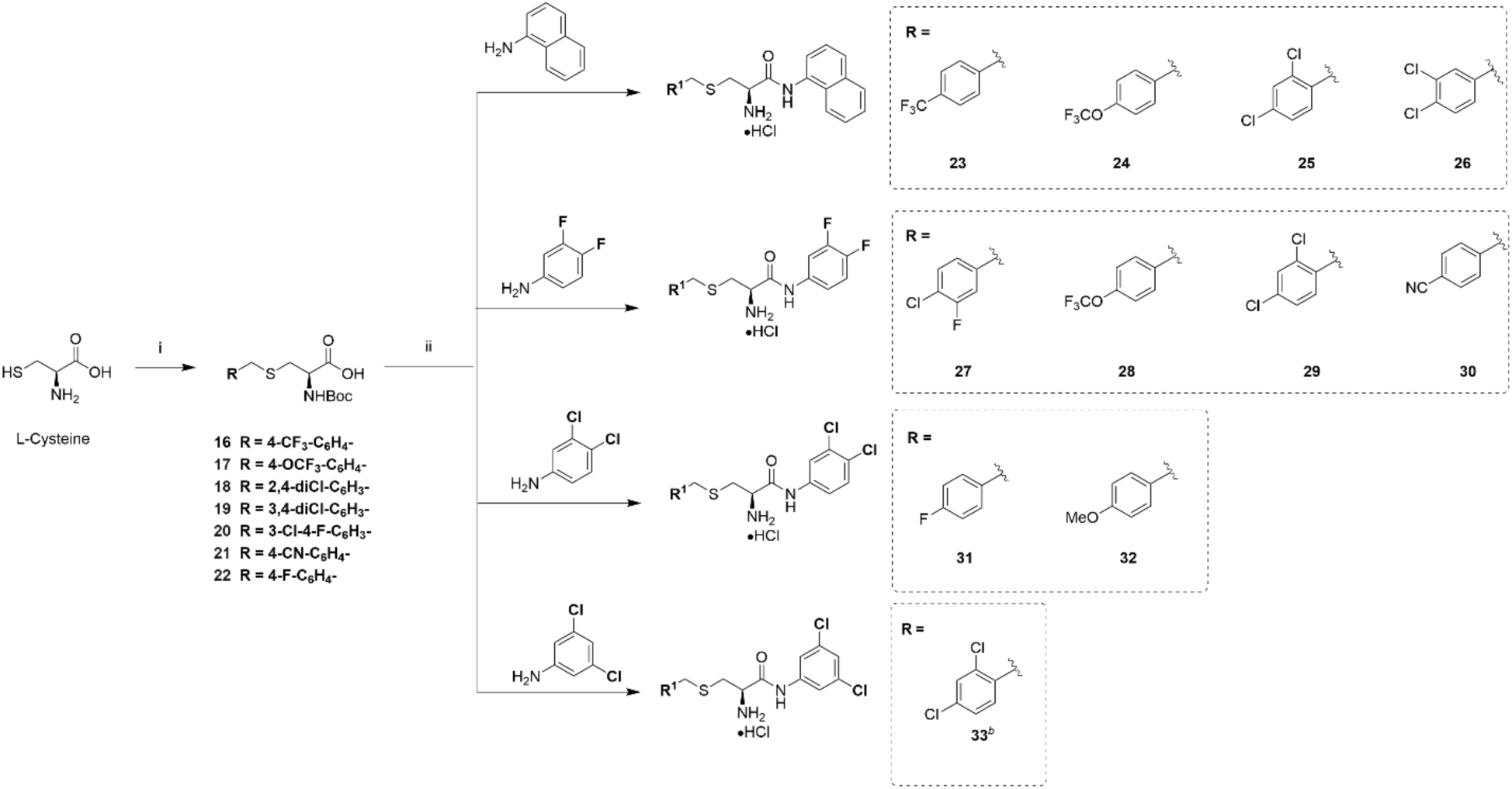

*^a^*Reagents and conditions: (i) 1 M NaOH in water/THF 1:1, R-CH_2_X, then add (Boc)₂O, rt, overnight, 43–81% yield; (ii) a. Amine, ethyl chloroformate, Et_3_N, THF, rt, 24 h; b. 2.0 M HCl in diethyl ether, 1,4-dioxane, 40 °C, 24 h, 6–42% yield. *^b^*Enantiomeric ratio for compound **33** determined by chiral HPLC: 98:2.

To evaluate the effect of conformational flexibility of central cysteine core on anti-cryptococcal activity, we synthesized a rigidified thiazolidine analog **36** as shown in Scheme 3. L-Cysteine was condensed with 4-chlorobenzaldehyde to produce thiazolidine derivative **34** which was subsequently Boc-protected with Boc₂O to furnish acid **35.** Coupling of acid **35** with 3,4-dichloroaniline and Boc-deprotection with HCl in dioxane, afforded the cyclic analog **36** as a mixture of diastereomers in 53% yield (dr 65:35).

**Scheme 3: Synthesis of cyclic analog 36 as a mixture of diasteromers (65:35)^a^**

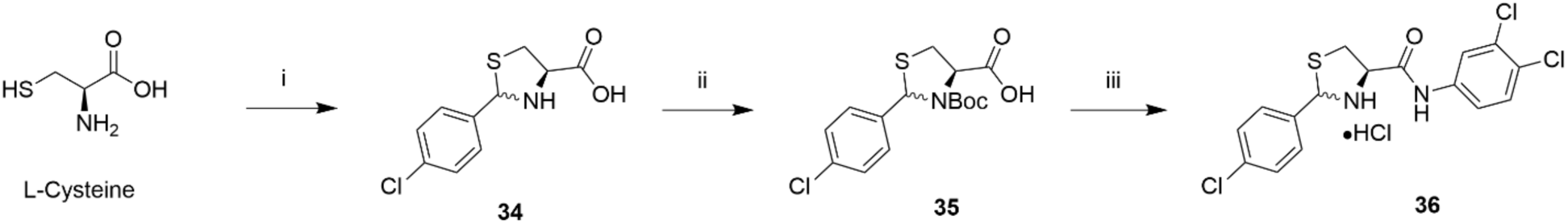

*^a^*Reagents and conditions: (i) 4-chlorobenzaldehyde, 1 M NaOH in MeOH, 60 °C, 24 h, 91% yield; (ii) Boc_2_O, NaOH, water/THF 1:1, 24 h, 94% yield; (iii) a. 3,4-diCl-C_6_H_3_-NH_2_, ethyl chloroformate, Et_3_N, THF, rt, 24 h; b. 2.0 M HCl in diethyl ether, 1,4-dioxane, 40 °C, 24 h, 53% yield (dr 65:35).

### Structure-Activity Relationship (SAR) Studies

To comprehensively explore the essential structural parameters and collect variable points for QSAR model building, we initiated a systematic SAR campaign of compound **1**. Our optimization focused on three design regions: (i) eastern region and (ii) western aryl, and (iii) core rigidification of the L-cysteine scaffold. The chosen derivatives were selected to probe different physicochemical parameters: lipophilicity, polarizability, conformational flexibility, aromaticity, electronic characteristics, and steric bulkiness. All synthesized derivatives were evaluated for their *in vitro* anti-cryptococcal activity against the *C. neoformans* KN99 strain using BMA, and MICs were determined in µg/mL (Table 1).

**Table 1.** *In vitro* anti-cryptococcal activity of new L-cysteine derivatives (**1, 3**–**15, 23**–**33 & 36**).^[a]^

| Eastern region analogs |  | Western region and core analogs |  |
| Compd. | MIC (µg/mL) | Compd. | MIC (µg/mL) |
|---|---|---|---|
| **1** | 8 | **23** | 64 |
| **3** | 32 | **24** | 32 |
| **4** | >128 | **25** | 8 |
| **5** | 32 | **26** | 16 |
| **6** | >128 | **27** | 16 |
| **7** | 8 | **28** | 16 |
| **8** | 64 | **29** | 8 |
| **9** | 8 | **30** | >128 |
| **10** | 16 | **31** | 4 |
| **11** | 4 | **32** | 8 |
| **12** | 2 | **33** | 2 |
| **13** | >128 | **36** | 64 |
| **14** | 64 | **Flu** | 1–2 |
| **15** | 4 | **AmB** | 0.5–1 |

<sup>[a]</sup> Anti-cryptococcal activity in KN99 strain was determined using BMA (*n* = 3). Fluconazole (Flu) and amphotericin B (AmB) were run concurrently on the same plates (*n* = 3).

### SAR of the eastern region (**Table 1**)

The SAR trends of eastern region are categorized into: (A) simple aryl replacements, (B) fused and extended aromatics, (C) halogenation patterns, and (D) aliphatic or heteroatom-containing substitutions.

A. **Simple aryl replacements.** Substitution of the pyridine ring with an unsubstituted phenyl **3** resulted in reduced potency (MIC = 32 µg/mL), indicating that activity is not dependent on the pyridyl nitrogen, and the eastern region tolerates a simple phenyl ring. The specific steric/hydrophobic complementarity of the long alkynyl chain was studied in the subsequent analogs. Introducing a 4-octyloxy substituent **4** to replace the alkynyl long chain abolished the activity (MIC >128 µg/mL), indicating that long-chain alkyloxy substituent is not tolerated when installed through an *O*-linkage. A smaller 4-methoxy substituent **5** likewise failed to retain activity (MIC = 32 µg/mL), suggesting that electron-donating, alkyloxy substituents, regardless of size, are generally unfavorable for the phenyl ring, and different substituents were tried next to find the best fit.
B. **Fused and extended aromatics.** A fused bicyclic motif (naphthalene, **7**) retained activity comparable to compound **1** (MIC = 8 µg/mL), implying that increased aromatic surface area is compatible with antifungal activity. In contrast, linear extension to a biphenyl **6** abolished activity (MIC >128 µg/mL), indicating that increased planar rigid bulkiness is not favored.
C. **Halogenation pattern.** Halogen substitution produced the most pronounced effect on activity, revealing a trend governed by both the halogen nature and degree of substitution. Among monohalogenated analogs, chloro substitution was significantly more favorable than fluoro, as the 4-chloro derivative **9** (MIC = 8 µg/mL) showed markedly improved activity compared to the 4-fluoro analogue **8** (MIC = 64 µg/mL). A similar trend was also observed upon disubstitution: while the 3,4-difluoro analogue **10** displayed only moderate activity (MIC = 16 µg/mL), the corresponding 3,4-dichloro compound **11** exhibited substantially enhanced potency (MIC = 4 µg/mL). Notably, introduction of two CF_3_ groups **12** further increased activity (MIC = 2 µg/mL). Overall, the halogenation potency trend follows di-CF_3_ > di-Cl >> mono-Cl > di-F > mono-F, indicating that increased lipophilicity, steric bulk, and polarizability via halogenation at the *meta* and *para* positions synergistically enhance antifungal activity.
D. **Aliphatic and saturated cyclic replacements.** Replacement of the aromatic ring with saturated cyclic systems **13** and **14** resulted in weak or no activity (MIC = >128 and 64 µg/mL, respectively). In contrast, introduction of an aliphatic open chain in analog **15** restored activity (MIC = 4 µg/mL), demonstrating that an optimum level of hydrophobic character supplied either by halogenated aryl group or by an open aliphatic chain is needed on the eastern region of the L-cysteine scaffold.

### SAR of the western region and L-cysteine core rigidification

To examine the influence of western region substitution and core rigidification, compounds **23**–**33** and **36** were synthesized, in parallel with the eastern series, selecting eastern region substituents that demonstrated activity (e.g., naphthyl or 3,4-dihalophenyl) rather than the most potent eastern groups that were identified subsequently. Western SAR is therefore discussed within each eastern series.

A. **Halogenation pattern with a naphthyl eastern group (23–26).** The CF_3_ analogs were poorly tolerated: the 4-CF_3_ **23** (MIC = 64 µg/mL) and 4-OCF_3_ **24** (MIC = 32 µg/mL) analogs were substantially weaker than the 4-chloro **7** (MIC = 8 µg/mL). Simple halogenation fared better, but only in specific patterns. The 2,4-dichloro analog **25** (MIC = 8 µg/mL) matched 4-chloro **7**, while the 3,4-isomer **26** was less active (MIC =16 µg/mL), indicating that the western ring favors chlorine substitution over CF_3_ and is more sensitive to substitution patterns than the eastern ring.
B. **Western substituent effects with a 3,4-difluorophenyl eastern group (27–30)**. The mixed-halogen analog **27** and the 4-OCF₃ analog **28** were equipotent (MIC = 16 µg/mL) with the 4-chloro **10** (16 µg/mL). The 2,4-dichloro analog **29** gave a further improvement in potency (MIC = 8 µg/mL). Introduction of a 4-cyano substituent **30** resulted in complete loss of activity, indicating poor tolerance for highly polar withdrawing groups in this region. Overall, 2,4-dichloro substitution continues to provide the strongest activity enhancements.
C. **Western substituent effects with a 3,4 or 3,5-dichlorophenyl eastern group (31–33)**. Replacement of the 4-chloro substituent in analog **11** with a 4-fluoro group **31** maintained comparable potency (MIC = 4 µg/mL). In contrast, introduction of an electron-donating 4-methoxy group **32** led to a modest reduction in activity (MIC = 8 µg/mL), suggesting a preference for halogenated substituents over electron-donating groups. Notably, increasing the overall chlorination in favored positions across both eastern and western regions **33** resulted in a marked enhancement in potency (MIC = 2 µg/mL). This identifies **33** as the most active compound in the series alongside the highly fluorinated analog **12**, highlighting the additive effect of halogenation on antifungal potency.
D. **Core rigidification (36).** Cyclization of the cysteine core in thiazolidine mixture **36** resulted in a pronounced loss of potency relative to **11** (MIC = 64 vs 4 µg/mL), demonstrating that uncyclized core is required for activity in this series.

### Quantitative Structure–Activity Relationship (QSAR) Analysis

QSAR analysis was used throughout the SAR campaign to rationalize activity trends and guide the design of new analogs. The final model, derived from the training dataset of 19 analogs, reveals that antifungal activity depends on three descriptors representing lipophilicity (GDE_SLOGP_1), molecular polarizability (GDE_SMR_2), and topology (Petitjean), regression equation and descriptor definitions are shown in the SI. At approximately six compounds per descriptor, the model is within accepted limits for a dataset of this size.^28^ The model demonstrated strong coefficient of determination (*R*^2^ = 0.89) and internal cross-validated coefficient (*Q*^2^ = 0.75), both are in agreement with the statistically recommended values (*Q*^2^ > 0.5, *R*^2^ > 0.6) with minimal gap between fit and cross-validation (*R*^2^‒*Q*^2^ = 0.14 < 0.3).^29^ The predicted pMIC values of training and test compounds were calculated based on the model (Table S4), and the correlation between experimental and predicted pMIC values is shown in Figure 2.

**Figure 2.**
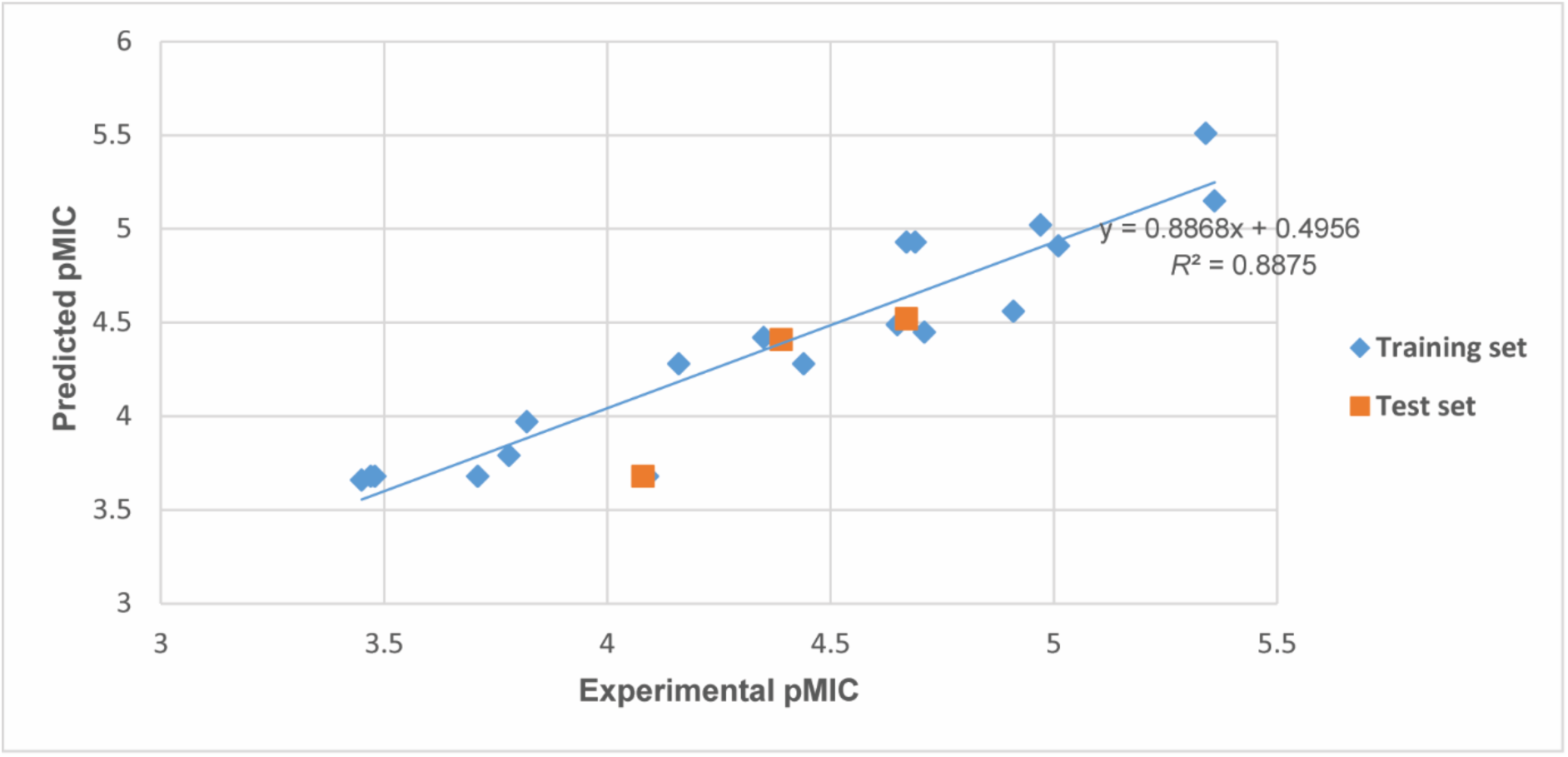
Correlation plot of predicted versus experimental pMIC values for the training and test sets.

Both lipophilicity and polarizability correlated positively with potency, which aligns with the need for the molecule to partition through the fungal cell wall and membrane and form favorable dispersion interactions. In contrast, topological shape correlates negatively, indicating a strong preference for compact frameworks over bulky rigid or branched ones.

### Toxicity Profiles of Selected Analogs

Following the SAR campaign, compounds **1**, **9**–**12**, **15**, **25**, **29**, and **31**–**33** were selected for triplicate evaluation in the broth microdilution assay (BMA) to confirm antifungal activity against *C. neoformans* KN99 and determine IC_50_ values. In parallel, mammalian cytotoxicity was assessed in HepG2 cells to determine CC_50_ values, and selectivity indices (SI) were calculated as the ratio of HepG2 CC_50_ to cryptococcal IC_50_. Higher SI values reflect greater selectivity toward fungal cells over mammalian cells and indicate a more favorable *in vitro* safety profile (Table 2).

**Table 2.** *In vitro* anti-cryptococcal activity, cytotoxicity, and Selectivity Index (SI) of selected potent compounds.^[a]^

| **ID** | **MIC (µg/mL)** | ***C. neo* IC<sub>50</sub> (µM)** | **HepG2 (glucose medium) CC<sub>50</sub> (µM)** | **Selectivity Index (SI)<sup>[b]</sup>** |
|---|---|---|---|---|
| **1** | 8 | 19.20±2.61 | 22.48±3.09 | 1.17 |
| **9** | 8 | 20.08±0.83 | 98.83±1.11 | 4.92 |
| **10** | 16 | 28.85±0.33 | >150 | >5.19 |
| **11** | 4 | 4.91±0.51 | 103.30±1.98 | 21.04 |
| **12** | 2 | 3.76±0.52 | 63.52±2.01 | 16.89 |
| **15** | 4 | 6.47±0.13 | 94.53±3.99 | 14.61 |
| **25** | 8 | 13.59±0.07 | 53.83±2.28 | 3.96 |
| **29** | 8 | 18.79±0.15 | 92.61±3.19 | 4.93 |
| **31** | 4 | 20.04±0.56 | 109.93±6.44 | 5.49 |
| **32** | 8 | 26.18±0.79 | 89.80± 1.71 | 3.43 |
| **33** | 2 | 2.61±0.33 | 84.15±2.61 | 32.24 |
| **Flu** | 1-2 | nd | >150 | — |
| **AmB** | 0.5–1 | nd | 14.77±0.38 | — |

<sup>[a]</sup> Anti-cryptococcal activity in KN99 strain was determined using BMA (*n* = 3). CC<sub>50</sub> in HepG2 (glucose medium) is based on the CellTiter-Glo Luminescent Cell Viability Assay (*n* = 3). nd = not determined. <sup>[b]</sup> SI = HepG2 CC<sub>50</sub>/*C. neo* IC<sub>50</sub>.

Compound **1** displayed moderate antifungal activity (IC_50_ = 19.20 µM) together with comparable mammalian cytotoxicity (CC_50_ = 22.48 µM), resulting in a low SI of 1.17 and establishing a starting point for SAR optimization. Comparative analysis of selectivity indices across the series enabled identification of structural features associated with both activity and cytotoxic liability, guiding choice of analogues with improved *in vitro* safety margins for further biological evaluation.

Incorporation of an eastern 4-chlorophenyl group **9** preserved antifungal activity (IC_50_ = 20.08 µM) while substantially reducing mammalian cytotoxicity (CC_50_ = 98.83 µM), leading to an improved SI of 4.92 relative to compound **1**. Similarly, the 3,4-difluorophenyl analogue **10** exhibited minimal HepG2 cytotoxicity (CC_50_ > 150 µM); however, reduced antifungal potency (IC_50_ = 28.85 µM) limited the overall selectivity improvement (SI > 5.19). Further variation of eastern aryl substitution demonstrated that the 3,4-dichloro analogue **11** provided the most favorable balance of potency and selectivity among this subset, outperforming both the 3,5-bis(trifluoromethyl) analogue **12** and the aliphatic heptyl analogue **15** (SI = 21.04 for **11** vs 16.89 for **12** and 14.61 for **15**). Consequently, compound **11** was prioritized for expanded biological evaluation while additional SAR optimization efforts continued.

Modification of the western aryl region further refined the selectivity profile. Introduction of a western 2,4-dichloro substitution **29** produced only modest changes in activity and cytotoxicity, yielding an SI of 4.93, although this remained superior to the naphthyl-substituted analogue **25** (SI = 3.96). Retaining the 3,4-dichloro eastern substitution while varying the western substituent revealed that analogues bearing 4-fluoro **31** (SI = 5.49) and 4-methoxy **32** groups (SI = 3.43) displayed reduced selectivity relative to the 4-chloro analogue **11** (SI = 21.04).

Notably, the fully optimized analogue **33**, incorporating eastern 3,5-dichloro and western 2,4-dichloro substituents, exhibited the most favorable overall profile in the series. Compound **33** demonstrated the lowest IC₅₀ value (2.61 µM), potent antifungal activity (MIC = 2 µg/mL), and low mammalian cytotoxicity (CC₅₀ = 84.15 µM), resulting in an SI of 32.24. Collectively, these findings suggest that eastern region substitutions primarily govern baseline antifungal potency and cytotoxicity, whereas chlorine-rich substitution patterns across both eastern and western aryl regions provide the optimal balance between antifungal efficacy and mammalian safety.

The most promising compounds **11**, **12**, **15**, and **33** were additionally tested against three human cell lines representing liver (HepG2 in galactose media), kidney (HEK293), and lung (A549) to ensure a broad selectivity profile (Table 3). In this test, HepG2 cells were assayed in galactose medium, which forces oxidative phosphorylation and exposes mitochondrial toxicity that glucose-grown HepG2 cells tolerate. All four compounds demonstrated favorable selectivity profiles across all tested cell types, with HepG2 being the least sensitive cell line. Compound **11** demonstrated the lowest cytotoxicity across all three cell lines with CC_50_ = 101.16, 75.78, and 74.67 µM, against HepG2 (galactose medium), A549, and HEK293, respectively. Compound **33**, which emerged later from validation of the QSAR model, was more cytotoxic than **11** (CC_50_ = 62.52, and 54.60 µM against A549, and HEK293, respectively). Accordingly, compound **11** was prioritized as the lead candidate and advanced into the extensive biological and mechanistic evaluations described below.

**Table 3.** Extended toxicity profiling of selected potent compounds against other mammalian cell lines.^[a]^

| ID | **HepG2 (galactose medium) CC<sub>50</sub> (µM)** | **A549 CC<sub>50</sub> (µM)** | **HEK293 CC<sub>50</sub> (µM)** |
|---|---|---|---|
| **11** | 101.16±2.51 | 75.78±4.89 | 74.67±1.82 |
| **12** | 58.93±1.67 | 52.44±0.73 | 46.31±1.19 |
| **15** | 91.22±0.98 | 77.58±0.47 | 75.30±1.15 |
| **33** | nd | 62.52±0.99 | 54.60±0.90 |
| **Flu** | >150 | >150 | >150 |
| **AmB** | 20.06±1.58 | 66.28±4.32 | 65.83±0.57 |

<sup>[a]</sup>CC<sub>50</sub> in HepG2 (galactose medium), HEK293, and A549 cells are based on the CellTiter-Glo Luminescent Cell Viability Assay (*n* = 3). nd = not determined.

### Antifungal Spectrum against *Cryptococcus* Species

To evaluate the pan-fungal inhibitory activity of compound **11**, susceptibility testing was extended beyond *C. neoformans* KN99 to include additional *Cryptococcus* reference strains, fluconazole-resistant clinical isolates, *Candida* species, and filamentous fungi (Table 4).

**Table 4.** *In vitro* antifungal activity of compound **11** against additional cryptococcal strains and other fungal organisms.^[a]^

| **Organism** | **Strain** | **Compound 11 MIC (µg/mL)** | **Azole MIC (µg/mL)** |
|---|---|---|---|
| ***Cryptococcus* reference strains** |  |  |  |
| *C. deneoformans* | JEC20 | 2 | — |
| *C. deneoformans* | JEC21 | 2 | — |
| *C. deneoformans* | 52D | 4 | — |
| *C. gattii* | R265 | 8 | — |
| *C. gattii* | WM276 | 8 | — |
| **Fluconazole-resistant *Cryptococcus***<sup>[b,c]</sup> |  |  |  |
| *C. neoformans* | DI26-524 | 4 | 128 |
| *C. neoformans* | DI26-525 | 4 | 32 |
| *C. neoformans* | DI26-526 | 4 | 32 |
| *C. gattii* | DI26-527 | 8 | > 256 |
| *C. gattii* | DI26-528 | 4–8 | > 256 |
| ***Candida* spp.**<sup>[c]</sup> |  |  |  |
| *C. albicans* | SC5314 | 8 | 0.5 |
| *C. albicans* | ATCC 90028 | 8 | 0.5 |
| *C. parapsilosis* | ATCC 22019 | 8 | 2 |
| *C. krusei* | ATCC 6258 | 8 | 32 |
| **Filamentous fungi**<sup>[d]</sup> |  |  |  |
| *A. fumigatus* | AF293 | 16 | 0.5 |
| *A. fumigatus* | DI15-106 | 16 | > 16 |
| *P. variotii* | MYA-3630 | 8 | 0.06 |

<sup>[a]</sup> MICs determined by broth microdilution following CLSI M27 or M38 with modifications optimized for each organism (*n* = 3).<sup>19,31</sup> —, not tested. <sup>[b]</sup> Fluconazole-susceptible control *C. neoformans* KN99: **11** MIC 4 µg/mL, fluconazole MIC 1–2 µg/mL. <sup>[c]</sup> Fluconazole used as the reference standard. <sup>[d]</sup> Voriconazole used as the reference standard.

Compound **11** maintained potent activity across the *Cryptococcus* species tested. MIC values were 2 µg/mL against *C. deneoformans* JEC20 and JEC21, 4 µg/mL against *C. deneoformans* 52D, and 8 µg/mL against *C. gattii* R265 and WM276. The relatively narrow MIC range (2–8 µg/mL) across genetically diverse *Cryptococcus* species demonstrates that antifungal activity is broadly conserved within the genus, suggesting that the cellular process targeted by compound **11** may be shared among these species.

Importantly, compound **11** retained activity against fluconazole-resistant clinical isolates. Three *C. neoformans* isolates (DI26-524, DI26-525, and DI26-526) with fluconazole MICs of 32–128 µg/mL remained susceptible to compound **11** (MIC = 4 µg/mL). Similarly, two highly fluconazole-resistant *C. gattii* isolates (DI26-527 and DI26-528; fluconazole MIC >256 µg/mL) exhibited compound **11** MICs of 4–8 µg/mL. These values were comparable to those observed against fluconazole-susceptible reference strains, including KN99 (fluconazole MIC = 1–2 µg/mL). Thus, despite substantial differences in fluconazole susceptibility, the activity of compound **11** remained largely unchanged, indicating a lack of apparent cross-resistance in the isolates tested. These findings are consistent with a mechanism of action distinct from that of azoles and suggest that compound **11** may retain efficacy against cryptococcal infections caused by fluconazole-resistant strains.

The antifungal activity of compound **11** also extended beyond *Cryptococcus*. Compound **11** inhibited *Candida albicans* (SC5314 and ATCC 90028), *C. parapsilosis* ATCC 22019, and *C. krusei* ATCC 6258 at 8 µg/mL, including the intrinsically fluconazole-resistant *C. krusei* strain (fluconazole MIC = 32 µg/mL). Activity was also observed against filamentous fungi, with MICs of 8 µg/mL against *Paecilomyces variotii* MYA-3630 and 16 µg/mL against both *Aspergillus fumigatus* strains tested. Notably, activity was retained against the voriconazole-resistant *A. fumigatus* clinical isolate DI15-106 (voriconazole MIC >16 µg/mL). Collectively, these results demonstrate that compound **11** exhibits pan-antifungal activity against both yeasts and filamentous fungi, with its greatest potency observed against *Cryptococcus* species. Furthermore, its activity against isolates resistant to fluconazole or voriconazole suggests that susceptibility to compound **11** is not directly associated with susceptibility to these azoles.

Given the importance of combination antifungal therapy in the treatment of cryptococcal meningitis, we next evaluated the interactions between compound **11** and the three antifungal agents used in current treatment regimens. Checkerboard susceptibility assays against *C. neoformans* KN99 yielded fractional inhibitory concentration indices (FICIs) of 1.5 for combinations of compound **11** with amphotericin B, fluconazole, or flucytosine (Table S5). These values indicate no interactions, with no evidence of either synergy or antagonism under the conditions tested.^30^ Thus, compound **11** does not exhibit detectable antagonistic interactions with these established antifungal agents *in vitro*, supporting further investigation of its potential use in combination antifungal therapy.

### Compound 11 Exhibits Rapid Fungicidal Activity Comparable to Amphotericin B

To determine whether compound **11** exhibits fungistatic or fungicidal activity, we performed time-kill assays against *C. neoformans* KN99 and compared its activity with fluconazole and amphotericin B (Figure 3A). Cultures were inoculated at 1 × 10^5^ cells/mL and treated with vehicle (1% DMSO), compound **11** at 1× MIC (4 µg/mL) or 2× MIC (8 µg/mL), fluconazole (2 µg/mL), or amphotericin B (1 µg/mL). Fungal viability was assessed by enumerating colony-forming units (CFU) over 48 h.

**Figure 3.**
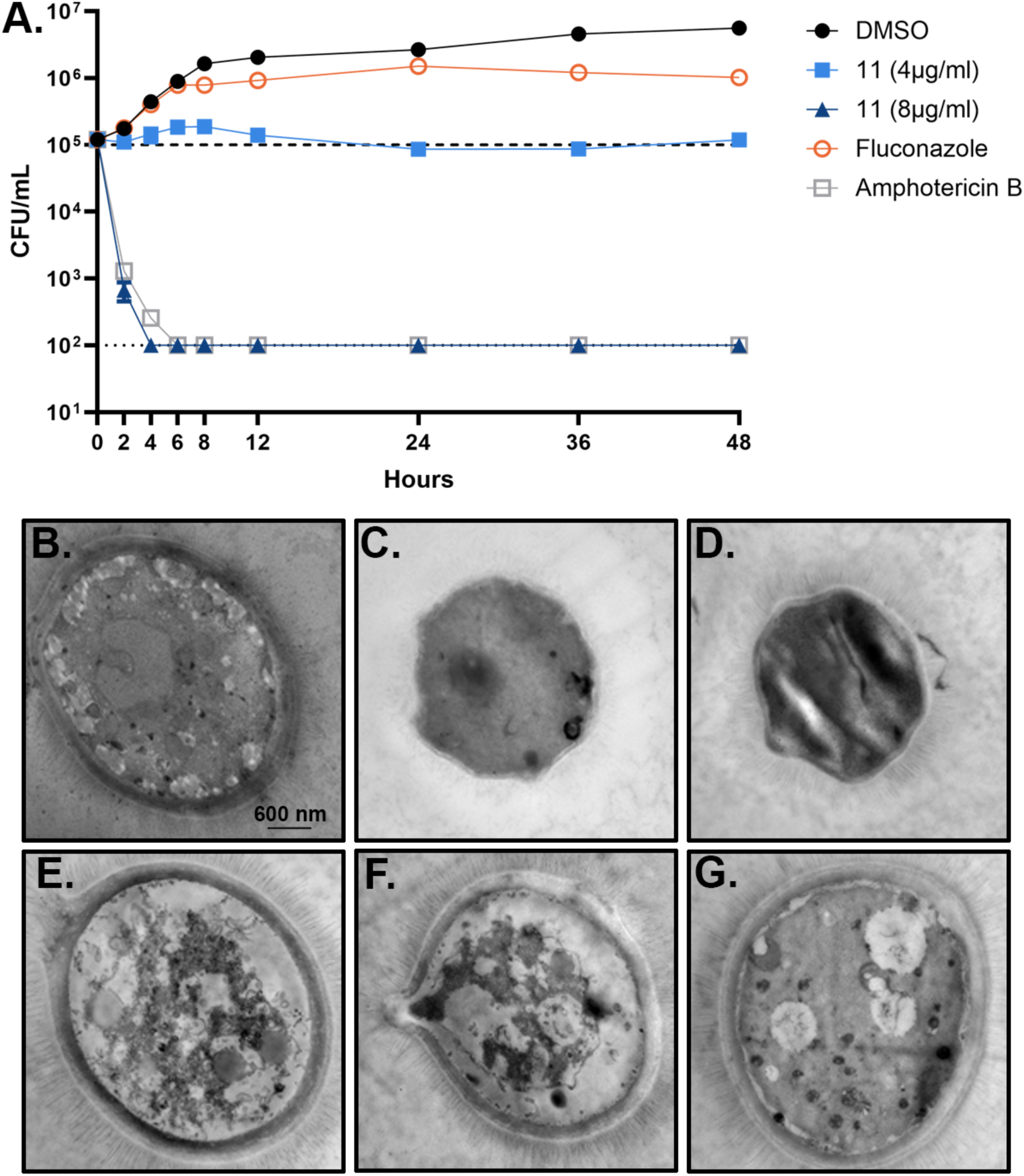
*In vitro* antifungal activity and ultrastructural effects of compound **11** against *C. neoformans*. (**A**) Time-kill kinetics. KN99 cells were inoculated at 1 × 10^5^ cells/mL and incubated at 37 °C with vehicle (1% DMSO), compound **11** at 4 µg/mL (1× MIC) or 8 µg/mL (2× MIC), fluconazole (2 µg/mL), or amphotericin B (1 µg/mL). At the indicated time points (0–48 h) aliquots were removed, serially diluted, and plated on drug-free YPD agar for CFU enumeration after 48 h of incubation. The dashed line marks the starting inoculum and the dotted line the limit of detection. Data are mean CFU counts from three independent experiments; error bars indicate ± SEM. (**B–G**) Transmission electron microscopy of KN99 after 2 h of treatment. (**B**) Vehicle-treated control cells with normal morphology. (**C–G**) Compound **11**–treated cells (4–8 µg/mL) showing ultrastructural damage. Scale bar, 600 nm.

Vehicle-treated cultures exhibited continuous growth, with viable counts increasing by approximately 1.7 log_10_ over 48 h. Fluconazole inhibited fungal proliferation but did not reduce viability below the initial inoculum, consistent with its established fungistatic activity against *C. neoformans* (Figure 3A). Similarly, compound **11** at 1× MIC maintained viable counts near the starting inoculum throughout the 48-h period, indicating predominantly fungistatic activity at this concentration. In contrast, increasing the concentration of compound **11** to 2× MIC resulted in rapid fungicidal activity, with viable counts decreasing by >3 log_10_ within 4 h and subsequently reaching the assay’s limit of detection (Figure 3A). No fungal regrowth was observed over the remaining observation period.

Notably, the rate and extent of fungal killing by compound **11** at 2× MIC closely paralleled those observed with amphotericin B, demonstrating comparable fungicidal activity under the conditions tested. These findings establish that compound **11** exhibits concentration-dependent antifungal activity, transitioning from fungistatic activity at 1× MIC to rapid fungicidal activity at 2× MIC. The ability to achieve rapid and sustained fungal killing distinguishes compound **11** from the fungistatic activity observed with fluconazole and supports its further development as a potential treatment for cryptococcosis.

### Compound 11 Induces Concentration-Dependent Ultrastructural Disruption in *C. neoformans*

To investigate the morphological effects of compound **11** on *C. neoformans*, transmission electron microscopy (TEM) was performed following short-term drug exposure. KN99 cells were inoculated at 1 × 10^5^ cells/mL and incubated for 2 h at 37°C with vehicle (1% DMSO) or compound **11** at 1× MIC (4 µg/mL) or 2× MIC (8 µg/mL). The 2-h exposure was selected based on the rapid fungicidal activity observed in the time-kill assays. Following treatment, cells were fixed and processed for ultrastructural analysis, and images were evaluated in a blinded manner.

Vehicle-treated cells exhibited normal fungal ultrastructure, with intact cell walls and well-organized intracellular contents (Figure 3B). In contrast, treatment with compound **11** induced concentration-dependent ultrastructural alterations (Figure 3C–G). At 1× MIC (4 µg/mL), cells exhibited apparent cell wall thickening, cytoplasmic retraction, increased vacuolization, and accumulation of electron-dense material (Figure 3E–G). At 2× MIC (8 µg/mL), cells displayed more extensive damage, including severe cytoplasmic disorganization, loss of recognizable organelles, and cellular collapse (Figure 3C–D). Notably, despite extensive intracellular damage, there was no evidence of overt cell lysis, suggesting that compound **11** may exert its fungicidal activity through a mechanism distinct from the membrane-disruptive effects of amphotericin B. Although the precise mechanism underlying these morphological changes remains to be established, the ultrastructural findings are consistent with the rapid loss of fungal viability observed in the time-kill assays.

### Transcriptional Response of *C. neoformans* to Compound 11

To characterize the early transcriptional response to compound **11**, we performed RNA sequencing (RNA-seq) of *C. neoformans* KN99 following 1 h of exposure to vehicle (1% DMSO), compound **11** at fungistatic (4 µg/mL) or fungicidal (8 µg/mL) concentrations, fluconazole (2 µg/mL), or amphotericin B (1 µg/mL). Principal component analysis (PCA) revealed distinct transcriptional profiles among treatments (Figure 4A). Compound **11**-treated cells separated from vehicle- and fluconazole-treated cells along PC1, whereas amphotericin B was primarily distinguished along PC2. The two concentrations of compound **11** clustered closely together, indicating similar early transcriptional responses despite their differences in fungicidal activity. Fluconazole-treated cells clustered near vehicle controls, suggesting a comparatively limited response following the 1-h exposure.

**Figure 4.**
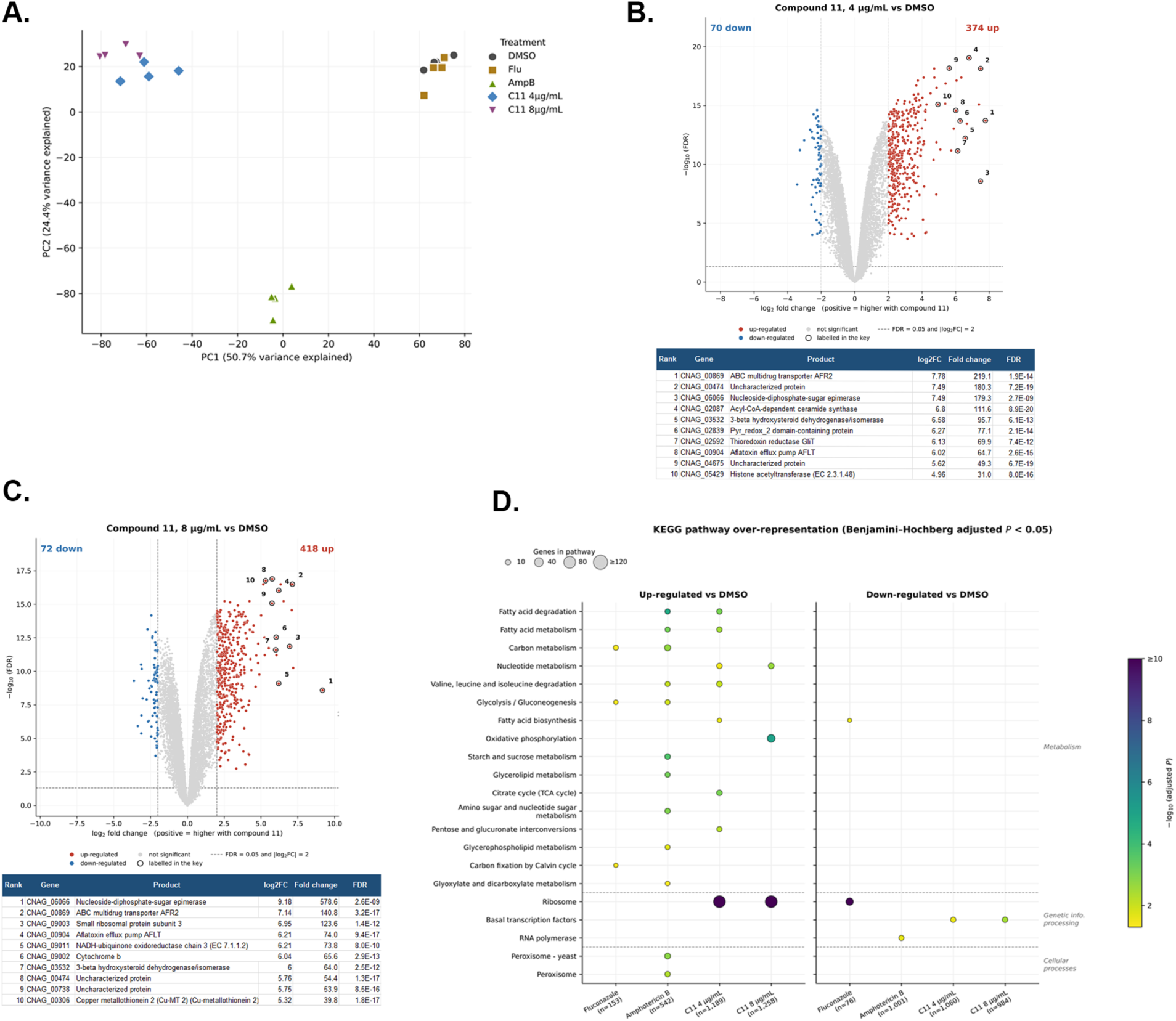
Transcriptional response of C. neoformans KN99 to compound **11** compared with fluconazole and amphotericin B. (A) Principal component analysis of normalized expression across all samples; PC1 and PC2 account for 50.7% and 24.4% of the variance. (B,C) Volcano plots of compound **11** versus vehicle at 4 µg/mL (B) and 8 µg/mL (C). Dashed lines mark FDR = 0.05 and |log2FC| = 2; red, significantly up-regulated; blue, significantly down-regulated; circled points are the ten most strongly induced protein-coding genes. (D) KEGG pathway over-representation analysis of the up- and down-regulated gene sets for each treatment versus vehicle (Benjamini–Hochberg adjusted P < 0.05). Point size reflects the number of genes in the pathway and color, the adjusted P value; n is the number of differentially expressed genes per list (fluconazole, FDR < 0.05; all others, FDR < 0.05 and |log2FC| ≥ 1).

Differential gene expression analysis identified 374 upregulated and 70 downregulated genes following treatment with compound **11** at 4 µg/mL, compared with 418 upregulated and 72 downregulated genes at 8 µg/mL (Figure 4B,C; Table S7). Eight of the ten most strongly induced genes were shared between concentrations (Figure 4B,C). Prominent transcriptional changes included increased expression of genes associated with drug efflux, lipid metabolism, redox regulation, and protein homeostasis. Among the most strongly induced were the ABC transporters AFR2 (CNAG_00869) and AFLT (CNAG_00904), which increased 141–219-fold and 65–74-fold, respectively. Additional induced genes included those encoding sterol-metabolizing enzymes, ceramide synthase, thioredoxin reductases, metallothioneins, and molecular chaperones (Table S7). These findings indicate a broad early transcriptional response involving multiple cellular stress and metabolic pathways.

KEGG pathway enrichment analysis identified the ribosome pathway as the most significantly enriched among genes upregulated by compound **11** at both concentrations (Figure 4D). Notably, oxidative phosphorylation (OXPHOS) was significantly enriched among genes upregulated at the fungicidal concentration (8 µg/mL). This response included seven mitochondrially encoded genes associated with respiratory chain complexes I, III, IV, and V (Table S7). Induction was substantially greater at 8 µg/mL than at 4 µg/mL, with cytochrome *b* expression increasing approximately 66-fold and 4-fold, respectively. In contrast, nuclear-encoded OXPHOS genes exhibited comparatively modest transcriptional changes, generally less than twofold. Other enriched pathways included the citrate cycle and pentose and glucuronate interconversions. The overall enrichment profile differed from that of amphotericin B, which predominantly affected pathways associated with central carbon and lipid metabolism, including glycolysis/gluconeogenesis, glycerolipid metabolism, and peroxisomal pathways.

Collectively, these findings demonstrate that compound **11** induces an early transcriptional response distinct from those of fluconazole and amphotericin B. The concentration-dependent induction of OXPHOS-associated genes, particularly at the fungicidal concentration, suggests that oxidative phosphorylation may be involved in the cellular response to compound **11.**

Whether these changes reflect a direct effect on respiratory processes or a secondary response to drug exposure remains to be determined.

### Compound 11 Does Not Inhibit Mammalian Mitochondrial Respiratory Complexes I, II, or IV

Given the transcriptional changes associated with mitochondrial oxidative phosphorylation in *C. neoformans,* we investigated whether compound **11** also affects mammalian mitochondrial respiration. Oxygen consumption rates (OCR) were measured in permeabilized HepG2 cells using an Agilent Seahorse XFe96 analyzer, with respiration driven through complex I (pyruvate/malate), complex II (succinate plus rotenone), or complex IV (ascorbate/TMPD plus antimycin A). Compound **11** did not significantly alter oxygen consumption through any of the three complexes at concentrations up to 50 µM, more than tenfold above its antifungal IC_50_ (Table S6). In contrast, the complex I inhibitor rotenone produced concentration-dependent inhibition of pyruvate-driven respiration, with a minimum effective concentration of 0.43 nM and half-maximal activity concentration (AC_50_) of 4.0 nM. These findings indicate that compound **11** does not detectably inhibit mammalian respiratory complexes I, II, or IV under the conditions tested. Together with its favorable selectivity indices across hepatic, renal, and pulmonary cell lines, these results provide additional evidence of limited mammalian toxicity and support further development of compound **11** as an antifungal candidate.

### *In Vitro* ADME Profiling of Compound 11

To characterize the drug-like and pharmacokinetic properties of lead compound **11**, we evaluated kinetic aqueous solubility, and liver microsomal and plasma stability in human and mouse matrices.

Compound **11** showed limited aqueous solubility at pH 7.4 (PBS; kinetic solubility = 0.71 µM; Table 5), consistent with its lipophilic character (clog *P* = 4.03).^32^ This lipophilicity also favors passive diffusion across the blood–brain barrier, an important consideration for the treatment of cryptococcal infections involving the central nervous system.^33^ Increasing aqueous solubility without sacrificing potency or brain penetration is therefore the main objective for the next generation of analogs.

**Table 5.** Physicochemical properties and *in vitro* ADME profile of compound **11**. ^[a]^

| **Parameters** | Compound **11** |
|---|---|
| clog *P* | 4.03 |
| Kinetic solubility (pH 7.4) (µM) | 0.71 |
| LMS CLint (µL/min/mg) (human; mouse) | 135.02; 221.73 |
| LMS *t*<sub>1/2</sub> (min) (human; mouse) | 10.27; 6.26 |
| Plasma stability (human; mouse) | >375; >375 |

<sup>[a]</sup>Data collected at Pharmaron. The information on the positive controls used in the above assays is listed in the SI (Tables S1–S3). clog *P* was calculated using SWISS ADME. LMS = Liver microsomal stability

We next evaluated metabolic stability using human and mouse liver microsomes (Table 5). Compound **11** exhibited low metabolic stability in both species, with an intrinsic clearance (Clint) of 135.02 μL/min/mg in human liver microsomes (*t*_1/2_ = 10.27 min), and 221.73 μL/min/mg in mouse liver microsomes (*t*_1/2_ = 6.26 min). The higher clearance in mouse liver microsomes is consistent with the elevated expression of drug-metabolizing enzymes in murine systems.^34,35^ In contrast, compound **11** was highly stable in both human and mouse plasma (*t*_1/2_ > 375 min; Table 5). These data suggest that oxidative metabolism is likely the predominant pathway, and that improving microsomal stability represents the most tractable route to extending *in vivo* exposure for this scaffold.

### *In Vivo* Pharmacokinetics and Efficacy of Compound 11

With this baseline ADME profile in hand, we evaluated the *in vivo* pharmacokinetics (PK) of compound **11** in female C3H/HeN mice following a single intraperitoneal (IP) dose of 20 mg/kg (Table 6). The IP route was chosen to accommodate the low aqueous solubility of **11** and to match the route to be used in the *in vivo* efficacy study. Compound **11** was rapidly absorbed following IP administration, reaching a plasma *C*_max_ of 901 ± 191 ng/mL at 1 h, and was cleared with a terminal *t*_1/2_ of 1.32 ± 0.63 h. Compound **11** fell near the limit of detection (∼3 ng/mL) by 24 h. Total plasma exposure was AUC_0–24h_ = 1,779 ± 262 ng·h/mL; Table 6).

**Table 6.** *In vivo* pharmacokinetic parameters of compound 11 (20 mg/kg IP, single dose, female C3H/HeN mice).^[a]^

| ***In vivo* pharmacokinetic parameter** | **Value** |
|---|---|
| *C*<sub>max</sub> | 901 ± 191 ng/mL (2.31 ± 0.49 µM) |
| *T*<sub>max</sub> | 1.0 h |
| AUC<sub>0–24h</sub> | 1,779 ± 262 ng·h/mL |
| Terminal *t*<sub>1/2</sub> | 1.32 ± 0.63 h |
| Brain concentration at 1 h | 212 ± 34 ng/g |
| Brain concentration at 24 h | 41 ± 26 ng/g<sup>[b]</sup> |
| Brain/plasma ratio at 1 h | ~0.25 |

<sup>[a]</sup> PK data determined at Fimbrion Therapeutics (Saint Louis, MO) by LC-MS/MS (verapamil internal standard; linear range 1–1,000 ng/mL, R² = 0.9995). AUC<sub>0–24h</sub> was determined by trapezoidal method (GraphPad Prism), reported as mean ± SE with 95% CI. Brain concentrations are expressed as ng compound per gram tissue. Plasma Limit of Detection (LOD) ~3 ng/mL and Brain tissue LOD ~15 ng/g. LC-MS quantified parent free base <sup>[b]</sup>One of three mice had a brain concentration below the LOD (~15 ng/g) at 24 h.

Remarkably, compound **11** achieved measurable CNS distribution. Brain concentrations were 212 ± 34 ng/g at 1 h, and declining to 41 ± 26 ng/g at 24 h (Limit of detection (LOD) ∼15 ng/g; Table 6), with a brain/plasma ratio of ∼0.25 at 1 h. Both plasma Cmax and brain concentrations fell below the *in vitro* IC_50_ (4.91 µM), and MIC (4 µg/mL). These data confirm systemic absorption and measurable CNS distribution of compound **11** following IP administration, with exposure at 20 mg/kg remaining modest and of short duration.

Encouraged by the CNS distribution of compound **11**, we next assessed the *in vivo* efficacy in a murine model of disseminated cryptococcosis. Male and female C57BL/6 mice were infected intravenously with 1 × 10^4^ CFU of *C. neoformans* KN99. Beginning 24 h post-infection, mice received daily IP injections of vehicle (5% DMSO, 5% Tween 80 in ddH₂O), compound **11** (20 mg/kg), or fluconazole (15 mg/kg) for four consecutive days.

Treatment with compound **11** significantly reduced fungal burden in the brain, spleen, and lungs compared with vehicle-treated controls (Figure 5; *p* < 0.0001 for all organs). Brain fungal burden was reduced by approximately 0.6 log_10_, with comparable reductions observed in the spleen and lungs. No overt behavioral abnormalities or treatment-associated weight loss were observed during treatment. Fluconazole also significantly reduced fungal burden in all three organs, with greater reductions than compound **11** in the brain (*p* < 0.001) and lungs (*p* < 0.01), whereas no significant difference was observed in the spleen. Collectively, these findings demonstrate that compound **11** exhibits significant *in vivo* antifungal activity despite its limited pharmacokinetic properties. The reduction in fungal burden across multiple organs, including the brain, provides initial proof of concept for this antifungal scaffold and supports further optimization to improve systemic exposure and therapeutic efficacy.

**Figure 5.**
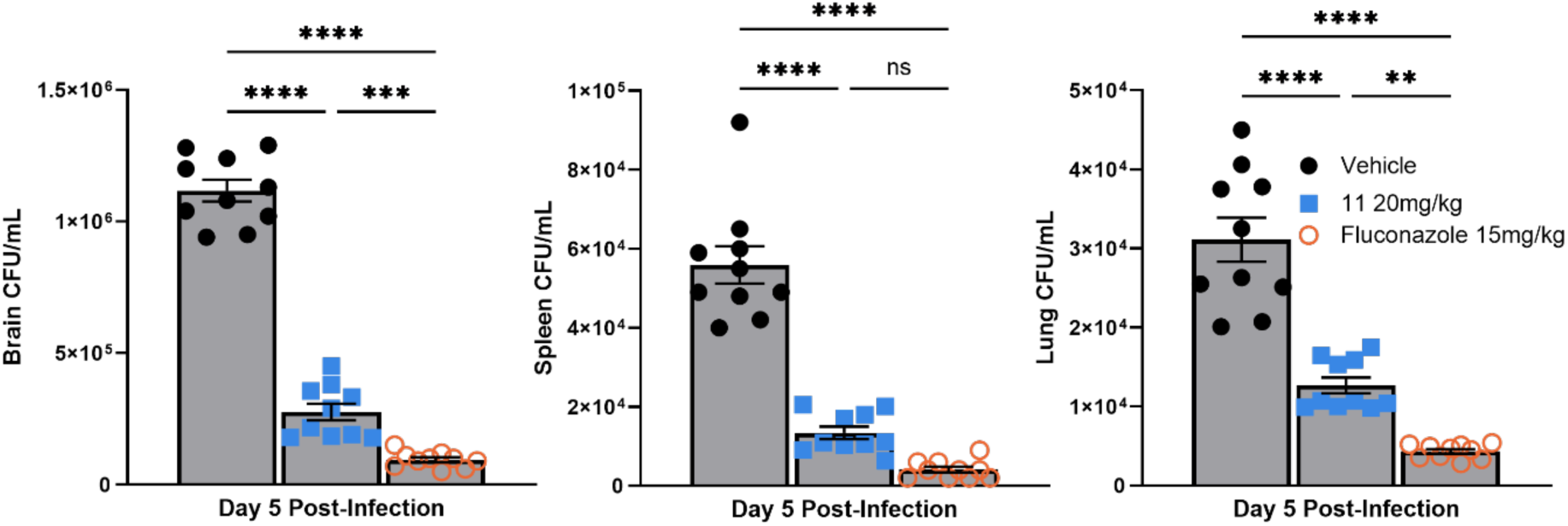
*In vivo* antifungal activity of compound **11** in a murine model of disseminated *Cryptococcus neoformans* infection. Male and female C57BL/6 mice (6–8 weeks old, *n* = 10 per group) were infected intravenously with 1 × 10^4^ CFU of *C. neoformans* KN99. At 24 h post-infection, mice were treated once daily by intraperitoneal injection with vehicle (5% DMSO, 5% Tween 80 in ddH_2_O), compound **11** (20 mg/kg/day), or fluconazole (15 mg/kg/day) for four consecutive days. On day 5 post-infection, mice were euthanized and fungal burden in the (**A**) brain, (**B**) spleen, and (**C**) lung was determined by CFU enumeration from homogenized tissue plated on YPD agar. Bars show mean ± SEM with individual animals overlaid. Statistical significance was determined by one-way ANOVA with Tukey’s multiple-comparisons test; ns, not significant; ** p < 0.01; *** p < 0.001; **** p < 0.0001.

## CONCLUSION

In summary, phenotypic screening of a structurally diverse in-house library against C. neoformans identified a new class of L-cysteine derivatives with potent anti-cryptococcal activity. Structure–activity relationship studies across the eastern, western, and central core regions identified the structural features governing antifungal potency and selectivity. Our lead compound 11 exhibited fungicidal activity with time-kill kinetics equivalent to amphotericin B. Transmission electron microscopy revealed pronounced ultrastructural alterations in treated fungal cells, consistent with extensive intracellular damage. Compound 11 retained potency across multiple fluconazole-resistant Cryptococcus clinical isolates and extended activity to Candida and Aspergillus species. The absence of azole cross-resistance, and the induction of a transcriptional response distinct from both fluconazole and amphotericin B indicate a mechanism of action not represented among current antifungal classes. Compound 11 demonstrated a favourable selectivity profile against three human cell lines and did not inhibit mammalian respiratory complexes I, II or IV at concentrations up to 50 μM. In vitro ADME profiling revealed low liver microsomal stability and excellent plasma stability. Compound 11 demonstrated measurable in vivo CNS exposure (brain/plasma ≈ 0.25) and reduced fungal burden in the brain, spleen, and lung in a murine model of disseminated cryptococcosis following IP administration. These findings establish L-cysteine derivatives as a promising antifungal chemotype and provide a foundation for the further development of agents targeting Cryptococcus infections, with improvement of aqueous solubility, metabolic stability and further mechanistic studies as the immediate priorities.

## EXPERIMENTAL SECTION

### Chemistry

#### General Methods and Instruments

Air- and moisture-sensitive reactions were carried out in oven-dried vials sealed with poly(tetrafluoroethylene) (PTFE)-lined septa or glassware sealed with rubber septa under an atmosphere of dry argon. Plastic syringes equipped with stainless-steel needles were used to transfer air- and moisture-sensitive liquid reagents. Reactions were stirred using Teflon-coated magnetic stir bars, and elevated temperatures were maintained using thermostat-controlled heating mantles. Organic solvents were removed using a rotary evaporator with a diaphragm vacuum pump. Thin-layer analytical chromatography was performed on Sorbtech silica XG UV254 plates, and spots were visualized by quenching of ultraviolet light (λ = 254 nm) or appropriate staining. Purification of products was accomplished by automated flash column chromatography on silica gel (Silicycle Common Silica Gel 60 Å, 40–60 μm), or C18 silica gel (Teledyne RediSep Gold C18 High Performance Columns, 100 Å, 20–40 μm).

Unless otherwise noted, reagents were purchased from various commercial sources and used as received. NMR spectra were recorded on a Bruker Avance-500 or Bruker Avance-400 spectrometer. ^1^H NMR spectra were calibrated against the peak of the residual CHCl_3_ (7.26 ppm), DMSO (2.50 ppm) or CH_3_OH (3.31 ppm). ^13^C NMR spectra were calibrated against the peak of CDCl_3_ (77.2 ppm), DMSO-*d*_6_ (39.5 ppm) or CD_3_OD (49.0 ppm). NMR spectra of poorly soluble hydrochloride salts were acquired on the free base and are specified for each compound. ^19^F NMR spectra were calibrated against the peak of CFCl_3_ (0.0 ppm). NMR data are represented as follows: chemical shift (ppm), multiplicity (s = singlet, br s = broad singlet, d = doublet, dd = doublet of doublet, t = triplet, q = quartet, p = pentet, m = multiplet), coupling constant in hertz (Hz), integration. High-resolution mass determinations were obtained by electrospray ionization (ESI) on a Xevo G2-S Tof mass spectrometer. Enantiomeric ratios were determined by chiral HPLC on a CHIRALPAK IG-3 column eluting with a water/acetonitrile gradient (90:10 → 10:90) at 1.0 mL/min and ambient temperature with UV detection at 230 nm. HPLC Purity (>95%) was determined using a Waters Acquity UPLC system.

The chemical abbreviations utilized in this document include Argon (Ar), water (H_2_O), tetrahydrofuran (THF), dimethyl formamide (DMF), ethyl acetate (EtOAc), acetonitrile (MeCN), diethyl ether (Et_2_O), sodium sulfate (Na_2_SO_4_), electrospray ionization (ESI).

#### General procedure A for preparation of L-Cysteine-derived amino acid mimetics

A solution of the *S*-alkylated Boc-protected L-cysteine acid (1.0 equiv) in THF (1.0 M) was cooled to 0 °C under Ar, and triethylamine (1.5 equiv) was added. Ethyl chloroformate (1.5 equiv) was then added dropwise at 0 °C, and the reaction mixture was stirred at 0 °C for 30 min. A solution of the appropriate amine (0.9‒1.1 equiv) in THF was added dropwise at 0 °C, and after addition the reaction mixture was allowed to warm to rt and stirred overnight until complete (TLC). The reaction mixture was quenched with H_2_O and extracted with EtOAc (2 × 25 mL). The combined organic layers were washed with saturated brine, dried over anhydrous Na_2_SO_4_, filtered, and concentrated to afford the crude Boc-protected amide.

The crude Boc-protected amide was dissolved in 1,4-dioxane (0.5 M), and 4.0 M HCl in 1,4-dioxane (15 equiv.) was added. The reaction mixture was stirred at 40 °C for 24 h until complete as shown by TLC. Upon completion, the reaction mixture was concentrated under reduced pressure and purified by reverse-phase flash column chromatography using 0.1% HCl in H_2_O and MeCN (0→100% MeCN) to give the corresponding L-cysteine amino acid mimetic hydrochloride salt.

#### General procedure B for preparation of L-Cysteine-derived amino acid mimetics

To an oven-dried reaction vial equipped with a magnetic stir bar were added *S*-alkylated Boc-protected L-cysteine acid (1.0 equiv) and amine (1.0 equiv). The vial was sealed and purged with argon and DMF (1.0 M) was added, and the reaction mixture was stirred at room temperature until complete dissolution was achieved. 4-(4,6-Dimethoxy-1,3,5-triazin-2-yl)-4-methyl-morpholinium chloride (DMTMM, 1.5 equiv) was then added in a single portion under an inert atmosphere and after addition the reaction mixture was stirred at rt until complete (TLC). Upon completion, the reaction mixture was diluted with ethyl acetate and washed successively with saturated aqueous NaHCO_3_, water, and brine. The organic layer was dried over anhydrous Na_2_SO_4_, filtered, and concentrated under reduced pressure to afford the crude Boc-protected amide.

The crude Boc-protected amide was dissolved in 1,4-dioxane (0.5 M), and 4.0 M HCl in 1,4-dioxane (15 equiv) was added. The reaction mixture was stirred at 40 ^°^C for 24 h until complete as shown by TLC. Upon completion, the reaction mixture was concentrated under reduced pressure and purified by reverse-phase flash column chromatography using 0.1% HCl in H_2_O and MeCN (0→100% MeCN) to give the corresponding L-cysteine amino acid mimetic hydrochloride salt.

#### (*R*)-2-Amino-3-((4-chlorobenzyl)thio)-*N*-(5-(oct-1-yn-1-yl)pyridin-3-yl)propanamide hydrochloride 1

Following general procedure A, *S*-alkylated Boc-protected L-cysteine acid **2** (171.0 mg, 0.5 mmol, 1.0 equiv) was reacted with 5-(oct-1-yn-1-yl)pyridin-3-amine (100 mg, 0.5 mmol, 1.0 equiv), affording the titled compound **1** as a yellow solid (99 mg, 43%); ^1^H NMR (400 MHz, CD_3_OD) δ 9.22 (s, 1H), 8.66 (s, 1H), 8.59 (s, 1H), 7.39 (d, *J* = 8.1 Hz, 2H), 7.28 (d, *J* = 7.9 Hz, 2H), 4.45 (s, 1H), 3.90 (s, 2H), 3.24 (dd, *J* = 14.1, 7.1 Hz, 1H), 3.03 (dd, *J* = 14.1, 7.1 Hz, 1H), 2.54 (t, *J* = 7.0 Hz, 2H), 1.70–1.62 (m, 2H), 1.53–1.47 (m, 2H), 1.38–1.33 (m, 4H), 0.94 (t, *J* = 7.1 Hz, 3H). ^13^C NMR (101 MHz, CD_3_OD) δ 168.6, 141.4, 137.8, 137.2, 134.1, 133.1, 131.8, 129.7, 100.7, 75.26, 54.4, 36.5, 33.3, 32.50, 29.7, 29.2, 23.6, 20.1, 14.4. HRMS (ESI): *m/z* [M + H]^+^ calcd for C_23_H_28_ClN_3_OS, 430.1720; found 430.1744. HPLC Purity: 98%.

#### (*R*)-2-Amino-3-((4-chlorobenzyl)thio)-*N*-phenylpropanamide hydrochloride 3

Following general procedure B, *S*-alkylated Boc-protected L-cysteine acid **2** (250.0 mg,0.72 mmol, 1.0 equiv) was reacted with aniline (66 µL,0.72 mmol, 1.0 equiv), affording the titled compound **3** as a yellow solid (164 mg, 64%); ^1^H NMR (400 MHz, CD_3_OD) δ 7.65 (dd, *J* = 8.7, 1.2 Hz, 2H), 7.40–7.29 (m, 4H), 7.29–7.23 (m, 2H), 7.18–7.11 (m, 1H), 4.28 (t, *J* = 6.4 Hz, 1H), 3.83 (d, *J* = 2.7 Hz, 2H), 3.10 (dd, *J* = 14.5, 6.1 Hz, 1H), 2.97 (dd, *J* = 14.5, 6.9 Hz, 1H). ^13^C NMR (101 MHz, CD_3_OD) δ 167.0, 139.0, 137.6, 134.1, 131.8, 130.0, 129.7, 125.9, 121.1, 54.2, 36.3, 33.2. HRMS (ESI): *m/z* [M + H]^+^ calcd for C_16_H_17_ClN_2_OS, 321.0828; found 321.0831. HPLC Purity: 98%.

#### (*R*)-2-Amino-3-((4-chlorobenzyl)thio)-*N*-(4-(octyloxy)phenyl)propanamide hydrochloride 4

Following general procedure A, *S*-alkylated Boc-protected L-cysteine acid **2** (136.0 mg, 0.4 mmol, 1.0 equiv) was reacted with 4-(octyloxy)aniline (87 mg, 0.4 mmol,1.0 equiv), affording the titled compound **4** as a yellow solid (76 mg, 39%); ^1^H NMR (400 MHz, CD_3_OD) δ 7.53 (d, *J* = 9.1 Hz, 2H), 7.32 (d, *J* = 8.5 Hz, 2H), 7.27 (d, *J* = 8.5 Hz, 2H), 6.90 (d, *J* = 9.1 Hz, 2H), 4.23 (t, *J* = 6.5 Hz, 1H), 3.95 (t, *J* = 6.4 Hz, 2H), 3.82 (dd, *J* = 7.2, 3.0 Hz, 2H), 3.08 (dd, *J* = 14.4, 6.1 Hz, 1H), 2.95 (dd, *J* = 14.4, 6.9 Hz, 1H), 1.80–1.69 (m, 2H), 1.52–1.41 (m, 2H), 1.38– 1.26 (m, 8H), 0.92 – 0.87 (m, 3H). ^13^C NMR (126 MHz, CDCl_3_, free base) δ 171.0, 156.1, 136.7, 133.2, 130.7, 130.4, 128.9, 124.6, 121.1, 115.0, 68.4, 54.3, 37.1, 35.8, 32.0, 29.5, 29.4, 29.38, 26.2, 22.8, 14.3. HRMS (ESI): *m/z* [M + H]^+^ calcd for C_24_H_33_ClN_2_O_2_S, 449.2030, found 449.2036. HPLC Purity: 97%.

#### (*R*)-2-Amino-3-((4-chlorobenzyl)thio)-*N*-(4-methoxyphenyl)propanamide hydrochloride 5

Following general procedure B, *S*-alkylated Boc-protected L-cysteine acid **2** (250.0 mg, 0.72 mmol, 1 equiv) was reacted with 4-methoxyaniline (89 mg, 0.72 mmol, 1.0 equiv), affording the titled compound **5** as a white solid (200 mg, 72%); ^1^H NMR (400 MHz, CD_3_OD) δ 7.56–7.51 (m, 2H), 7.35–7.25 (m, 4H), 6.94–6.89 (m, 2H), 4.19 (t, *J* = 6.6 Hz, 1H), 3.82 (m, 2H), 3.79 (s, 3H), 3.07 (dd, *J* = 14.4, 6.2 Hz, 1H), 2.94 (dd, *J* = 14.4, 6.9 Hz, 1H).^13^C NMR (101 MHz, CD_3_OD) δ 166.7, 158.3, 137.6, 134.0, 131.9, 131.7, 129.6, 122.8, 115.1, 55.9, 54.1, 36.2, 33.2. HRMS (ESI): *m/z* [M + H]^+^ calcd for C_17_H_19_ClN_2_O_2_S, 351.0933, found 351.0945. HPLC Purity: 100%.

#### (*R*)-*N*-([1,1’-Biphenyl]-4-yl)-2-amino-3-((4-chlorobenzyl)thio)propanamide hydrochloride 6

Following general procedure A, *S*-alkylated Boc-protected L-cysteine acid **2** (150.0 mg, 0.43 mmol, 1.0 equiv) was reacted with [1,1’-biphenyl]-4-amine (81.0 mg, 0.47 mmol, 1.1 equiv), affording the titled compound **6** as a white solid (56 mg, 30%); ^1^H NMR (400 MHz, CD_3_OD) δ 7.73 (d, *J* = 8.8 Hz, 2H), 7.67–7.58 (m, 4H), 7.43 (t, *J* = 7.6 Hz, 2H), 7.35–7.31 (m, 3H), 7.30–7.27 (m, 2H), 4.21 (t, *J* = 7.1 Hz, 1H), 3.83 (d, *J* = 3.3 Hz, 2H), 3.10 (dd, *J* = 14.4, 6.1 Hz, 1H), 2.96 (dd, *J* = 14.4, 7.0 Hz, 1H). ^13^C NMR (101 MHz, CD_3_OD) δ 167.0, 141.6, 139.1, 138.3, 137.6, 134.2, 131.7, 129.9, 129.7, 128.5, 128.3, 127.7, 121.4, 54.3, 36.3, 33.1. HRMS (ESI): *m/z* [M + H]^+^ calcd for C_22_H_21_ClN_2_OS, 397.1141, found 397.1164. HPLC Purity: 99%.

#### (*R*)-2-Amino-3-((4-chlorobenzyl)thio)-*N*-(naphthalen-1-yl)propanamide hydrochloride 7

Following general procedure A, *S*-alkylated Boc-protected L-cysteine acid **2** (150.0 mg, 0.43 mmol, 1.0 equiv) was reacted with naphthalen-1-amine (69.0 mg, 0.47 mmol, 1.1 equiv), affording the titled compound **7** as a white solid (88 mg, 50%); ^1^H NMR (400 MHz, CD_3_OD) δ 8.09 – 8.02 (m, 1H), 7.99 – 7.93 (m, 1H), 7.86 (d, *J* = 8.3 Hz, 1H), 7.73 (dd, *J* = 7.5, 1.2 Hz, 1H), 7.61–7.50 (m, 3H), 7.38 (d, *J* = 8.4 Hz, 2H), 7.32 (d, *J* = 8.4 Hz, 2H), 4.40 (t, *J* = 6.1 Hz, 1H), 3.92 (d, *J* = 4.7 Hz, 2H), 3.20 (dd, *J* = 14.1, 6.4 Hz, 1H), 3.09 (dd, *J* = 13.9, 7.0 Hz, 1H). ^13^C NMR (101 MHz, CD_3_OD) δ 168.4, 137.6, 135.7, 134.2, 133.0, 131.8, 129.8, 129.6, 129.5, 128.2, 127.6, 127.4, 126.5, 123.7, 123.2, 54.1, 36.5, 33.4. HRMS (ESI): *m/z* [M + H]^+^ calcd for C_20_H_19_ClN_2_OS, 371.0985, found 371.0995. HPLC Purity: 99%.

#### (*R*)-2-Amino-3-((4-chlorobenzyl)thio)-*N*-(4-fluorophenyl)propanamide hydrochloride 8

Following general procedure A, *S*-alkylated Boc-protected L-cysteine acid **2** (208.0 mg, 0.6 mmol, 1.0 equiv) was reacted with 4-fluoroaniline (63.0 mg, 0.57 mmol, 0.95 equiv), affording the titled compound **8** as a white solid (55 mg, 21%); ^1^H NMR (400 MHz, CD_3_OD) δ 7.64 (dd, *J* = 9.1, 4.8 Hz, 2H), 7.36 – 7.25 (m, 2H), 7.11 (t, *J* = 9.0 Hz, 2H), 4.18 (t, *J* = 6.6 Hz, 1H), 3.82 (d, *J* = 3.7 Hz, 2H), 3.08 (dd, *J* = 14.4, 6.1 Hz, 1H), 2.94 (dd, *J* = 14.4, 7.1 Hz, 1H). ^13^C NMR (101 MHz, CD_3_OD) δ 167.0, 161.04 (d, *J* = 242.9 Hz), 137.6, 135.2 (d, *J* = 2.6 Hz), 134.2, 131.7, 129.7, 123.0 (d, *J* = 7.8 Hz), 116.6 (d, *J* = 22.8 Hz), 54.2, 36.3, 33.2. ^19^F NMR (376 MHz, CD_3_OD) δ - 117.68 – -117.61 (m, 1F). HRMS (ESI): *m/z* [M + H]^+^ calcd for C_16_H_16_ClFN_2_OS, 339.0734, found 339.0742. HPLC Purity: 97%.

#### (*R*)-2-Amino-3-((4-chlorobenzyl)thio)-*N*-(4-chlorophenyl)propanamide hydrochloride 9

Following general procedure A, *S*-alkylated Boc-protected L-cysteine acid **2** (150.0 mg, 0.43 mmol, 1.0 equiv) was reacted with 4-chloroaniline (55.0 mg, 0.43 mmol, 1.0 equiv), affording the titled compound **9** as a white solid (100 mg, 68%); ^1^H NMR (400 MHz, CD_3_OD) δ 7.67–7.62 (m, 2H), 7.38–7.34 (m, 2H), 7.32 (d, *J* = 8.5 Hz, 2H), 7.28 (d, *J* = 8.6 Hz, 2H), 4.22 (t, *J* = 6.2 Hz, 1H), 3.82 (d, *J* = 3.0 Hz, 2H), 3.09 (dd, *J* = 14.4, 6.0 Hz, 1H), 2.95 (dd, *J* = 14.4, 7.0 Hz, 1H). ^13^C NMR (101 MHz, CD_3_OD) δ 167.1, 137.8, 137.6, 134.2, 131.7, 130.9, 130.1, 129.7, 122.5, 54.2, 36.4, 33.2. HRMS (ESI): *m/z* [M + H]^+^ calcd for C_16_H_16_Cl_2_N_2_OS, 355.0439, found 355.0442. HPLC Purity: 100%.

#### (*R*)-2-Amino-3-((4-chlorobenzyl)thio)*-N-*(3,4-difluorophenyl)propanamide hydrochloride 10

Following general procedure B, *S*-alkylated Boc-protected L-cysteine acid **2** (250.0 mg, 0.72 mmol, 1.0 equiv) was reacted with 3,4-difluoroaniline (72 µL, 0.72 mmol,1.0 equiv), affording the titled compound **10** as a white solid (223 mg, 79%); ^1^H NMR (400 MHz, CD_3_OD) δ 7.79 (ddd, *J* = 12.6, 7.3, 2.6 Hz, 1H), 7.38–7.30 (m, 3H), 7.30–7.19 (m, 3H), 4.28 (t, *J* = 6.5 Hz, 1H), 3.84 (d, *J* = 2.8 Hz, 2H), 3.12 (dd, *J* = 14.4, 6.0 Hz, 1H), 2.97 (dd, *J* = 14.4, 7.1 Hz, 1H). ^13^C NMR (101 MHz, CD_3_OD) δ 167.2, 151.1 (dd, *J* = 245.3, 13.3 Hz), 148.3 (dd, *J* = 244.5, 12.7 Hz), 137.6, 135.9 (dd, *J* = 8.9, 3.2 Hz), 134.1, 131.7, 129.7, 118.4 (d, *J* = 18.5 Hz), 117.1 (dd, *J* = 6.0, 3.6 Hz), 110.4 (d, *J* = 22.1 Hz), 54.2, 36.3, 33.2. ^19^F NMR (376 MHz, CD_3_OD) δ -136.80 (ddd, *J* = 21.1, 12.6, 8.4 Hz, 1F), -143.08 (dddd, *J* = 21.4, 10.8, 7.3, 4.0 Hz, 1F). HRMS (ESI): *m/z* [M + H]^+^ calcd for C_16_H_15_ClF_2_N_2_OS, 357.0639, found 357.0642. HPLC Purity: 100%.

#### (*R*)-2-Amino-3-((4-chlorobenzyl)thio)*-N-*(3,4-dichlorophenyl)propanamide hydrochloride 11

Following general procedure A, *S*-alkylated Boc-protected L-cysteine acid **2** (237.0 mg, 0.69 mmol, 1.0 equiv) was reacted with 3,4-dichloroaniline (122.0 mg, 1.1 equiv, 0.75 mmol), affording the titled compound **11** as a white solid (211 mg, 76%); 90:10 er [HPLC, Chiralpak IG-3, H₂O/MeCN gradient (90:10 to 10:90), 1.0 mL/min, λ = 230 nm, t*_R_* (major) = 16.70 min, t*_R_* (minor) = 18.73 min]; ^1^H NMR (400 MHz, CD_3_OD) δ 7.97 (d, *J* = 2.1Hz, 1H), 7.55–7.45 (m, 2H), 7.35– 7.24 (m, 4H), 4.19 (t, *J* = 6.8 Hz, 1H), 3.88–3.76 (m, 2H), 3.10 (dd, *J* = 14.3, 6.0 Hz, 1H), 2.95 (dd, *J* = 14.3, 7.1 Hz, 1H).^13^C NMR (101 MHz, CD_3_OD) δ 167.4, 138.9, 137.6, 134.2, 133.6, 131.8, 131.7, 129.7, 128.8, 122.6, 120.6, 54.3, 36.4, 33.2. HRMS (ESI): *m/z* [M + H]^+^ calcd for C_16_H_15_Cl_3_N_2_OS, 389.0049, found 389.0067. HPLC Purity: 99%.

#### (*R*)-2-Amino-*N*-(3,5-bis(trifluoromethyl)phenyl)-3-((4-chlorobenzyl)thio)propanamide hydrochloride 12

Following general procedure B, *S*-alkylated Boc-protected L-cysteine acid **2** (250.0 mg, 0.72 mmol, 1.0 equiv) was reacted with 3,5-bis(trifluoromethyl)aniline (112 µL, 0.72 mmol, 1.0 equiv), affording the titled compound **12** as a yellow solid (61 mg, 17%); ^1^H NMR (400 MHz, CD_3_OD) δ 8.29 (s, 2H), 7.73 (s, 1H), 7.34 (d, *J* = 8.5 Hz, 2H), 7.26 (d, *J* = 8.4 Hz, 2H), 4.35 (d, *J* = 7.1 Hz, 1H), 3.87 (d, *J* = 5.1 Hz, 2H), 3.19 (dd, *J* = 14.4, 5.9 Hz, 1H), 3.00 (dd, *J* = 14.4, 7.4 Hz, 1H). ^13^C NMR (101 MHz, CD_3_OD) δ 168.1, 141.1, 137.6, 134.2, 133.4 (q, *J* = 33.4 Hz), 131.7, 129.7, 124.6 (q, *J* = 271.9 Hz), 120.7 (q, *J* = 4.2 Hz), 118.7–118.4 (m), 54.3, 36.4, 33.2. ^19^F NMR (376 MHz CD_3_OD) δ -62.95 (s, 6F). HRMS (ESI): *m/z* [M + H]^+^ calcd for C_18_H_15_ClF_6_N_2_OS, 457.0576, found 457.0581. HPLC Purity: 98%.

#### (*R*)-2-Amino-3-((4-chlorobenzyl)thio)-1-(2,6-diazaspiro[3.4]octan-2-yl)propan-1-one dihydrochloride 13

Following general procedure A, *S*-alkylated Boc-protected L-cysteine acid **2** (210.0 mg, 0.61 mmol, 1.0 equiv) was reacted with tert-butyl 2,6-diazaspiro[3.4]octane-2-carboxylate (123.0 mg, 0.58 mmol, 0.95 equiv), affording the titled compound **13** as a white solid (68 mg, 27%); ^1^H NMR (400 MHz, CD_3_OD) 7.48–7.39 (m, 2H), 7.39–7.32 (m, 2H), 4.32–4.23 (m, 1H), 4.20–3.99 (m, 3H), 3.87 (d, J = 14.4 Hz, 2H), 3.83–3.74 (m, 1H), 3.72–3.64 (m, 1H), 3.63–3.52 (m, 1H), 3.52– 3.43 (m, 1H), 2.96 (dd, J = 14.5, 6.0 Hz, 1H), 2.81 (s, 2H), 2.81–2.74 (m, 1H), 2.39–2.26 (m, 1H). ^13^C NMR (101 MHz, CD_3_OD) δ 167.5, 137.7, 134.3, 134.3, 132.0, 131.9, 129.9, 66.9, 56.3, 55.9, 55.7, 55.6, 55.6, 54.5, 52.1, 51.8, 46.4, 46.1, 46.0, 44.5, 42.7, 38.9, 36.3, 36.1, 36.0, 34.6, 32.0, 31.8, 15.5. HRMS (ESI): *m/z* [M + H]^+^ calcd for C_16_H_22_ClN_3_OS, 340.1250, found 340.1252. HPLC Purity: 95.1%.

#### (*R*)-2-Amino-3-((4-chlorobenzyl)thio)-1-(4-chloropiperidin-1-yl)propan-1-one hydrochloride 14

Following general procedure A, *S*-alkylated Boc-protected L-cysteine acid **2** (186.0 mg, 0.53 mmol, 1.0 equiv) was reacted with 4-chloropiperidine (56.0 µL, 0.50 mmol, 0.95 equiv), affording the titled compound **14** as a white solid (73 mg, 36%); ^1^H NMR (400 MHz, CD_3_OD) δ 7.41 (dd, *J* = 8.5, 5.8 Hz, 2H), 7.37 (dd, *J* = 8.5, 1.5 Hz, 2H), 4.50 (dd, *J* = 8.7, 4.8 Hz, 1H), 4.34 (ddt, *J* = 16.1, 8.0, 3.8 Hz, 1H), 3.97–3.77 (m, 3H), 3.65–3.40 (m, 2H), 3.30–3.15 (m, 1H), 2.87 (dt, *J* = 14.7, 5.4 Hz, 1H), 2.75 (dt, *J* = 14.6, 8.3 Hz, 1H), 2.14–1.97 (m, 2H), 1.82–1.66 (m, 2H). ^13^C NMR (101 MHz, CD_3_OD) δ 168.6, 137.7, 134.2, 131.7, 129.8, 53.6, 40.8, 36.3, 33.4, 30.2, 30.1, 28.0. HRMS (ESI): *m/z* [M + H]^+^ calcd for C_15_H_20_Cl_2_N_2_OS, 347.0751, found 347.0752. HPLC Purity: 97%.

#### (*R*)-2-Amino-3-((4-chlorobenzyl)thio)-*N*-heptylpropanamide hydrochloride 15

Following general procedure B, *S*-alkylated Boc-protected L-cysteine acid **2** (250.0 mg, 0.72 mmol, 1.0 equiv) was reacted with *n*-heptylamine (83.3 mg, 1.0 equiv, 0.72 mmol), affording the titled compound **15** as a white solid (199 mg, 73%); ^1^H NMR (400 MHz, CD_3_OD) δ 7.39–7.35 (m, 2H), 7.35–7.30 (m, 2H), 3.97 (t, *J* = 6.4 Hz, 1H), 3.87–3.70 (m, 2H), 3.29–3.15 (m, 2H), 2.93 (dd, *J* = 14.2, 6.2 Hz, 1H), 2.83 (dd, *J* = 14.2, 7.2 Hz, 1H), 1.59–1.53 (m, 2H), 1.35–1.29 (m, 8H), 0.92–0.89 (m, 3H). ^13^C NMR (101 MHz, CD_3_OD) δ 168.8, 137.7, 134.2, 131.7, 129.7, 53.6, 42.1, 40.8, 36.3, 33.4, 33.0, 30.1, 28.0, 23.7, 14.4. HRMS (ESI): *m/z* [M + H]^+^ calcd for C_17_H_27_ClN_2_OS, 343.1610, found 343.1621. HPLC Purity: 97%.

#### (*R*)-2-Amino-*N*-(naphthalen-1-yl)-3-((4-(trifluoromethyl)benzyl)thio)propanamide hydrochloride 23

Following general procedure A, *S*-alkylated Boc-protected L-cysteine acid **16** (136.0 mg, 0.36 mmol, 1.0 equiv) was reacted with naphthalen-1-amine (51.0 mg, 0.36 mmol, 1.0 equiv), affording the titled compound **23** as a white solid (57 mg, 36%); ^1^H NMR (400 MHz, CD_3_OD) δ 8.12–8.06 (m, 1H), 7.96–7.91 (m, 1H), 7.84 (d, *J* = 8.3 Hz, 1H), 7.72 (dd, *J* = 7.4, 1.1 Hz, 1H), 7.63–7.48 (m, 7H), 4.48 (t, *J* = 6.7 Hz, 1H), 4.00 (d, *J* = 4.3 Hz, 2H), 3.20 (dd, *J* = 14.1, 6.5 Hz, 1H), 3.10 (dd, *J* = 14.1, 7.0 Hz, 1H). ^13^C NMR (101 MHz, CD_3_OD) δ 168.3, 135.6, 133.02, 133.01, 130.9, 130.8, 129.6, 128.2, 127.6, 127.4, 126.6, 126.5, 123.7, 123.1, 120.4, 117.0, 54.1, 36.7, 33.4. ^19^F NMR (377 MHz, CD_3_OD) δ -62.33 (s, 3F). HRMS (ESI): *m/z* [M + H]^+^ calcd for C_21_H_19_F_3_N_2_OS, 405.1248, found 405.1248. HPLC purity: 97%.

#### (*R*)-2-Amino-*N*-(naphthalen-1-yl)-3-((4-(trifluoromethoxy)benzyl)thio)propanamide hydrochloride 24

Following general procedure A, *S*-alkylated Boc-protected L-cysteine acid **17** (200.0 mg, 0.50 mmol, 1.0 equiv) was reacted with naphthalen-1-amine (65.0 mg, 0.46 mmol, 0.90 equiv), affording the titled compound **24** as a white solid (25 mg, 11%); ^1^H NMR (400 MHz, CD_3_OD) δ 8.13–8.05 (m, 1H), 7.97–7.89 (m, 1H), 7.84 (d, *J* = 8.3 Hz, 1H), 7.72 (dd, *J* = 7.5, 1.2 Hz, 1H), 7.59–7.52 (m, 2H), 7.52–7.45 (m, 3H), 7.21 (d, *J* = 8.1 Hz, 2H), 4.48 (t, *J* = 6.7 Hz, 1H), 3.96 (d, *J* = 3.9 Hz, 2H), 3.21 (dd, *J* = 14.1, 6.5 Hz, 1H), 3.11 (dd, *J* = 14.2, 7.0 Hz, 1H). ^13^C NMR (101 MHz, CD_3_OD) δ 168.4, 149.7, 138.1, 135.7, 133.0, 131.9, 129.6, 129.5, 128.2, 127.6, 127.4, 126.5, 123.7, 123.2, 122.2, 120.6, 120.4, 117.0, 54.1, 36.4, 33.5. ^19^F NMR (377 MHz, CD_3_OD) δ -57.87 (s, 3F). HRMS (ESI): *m/z* [M + H]^+^ calcd for C_21_H_19_F_3_N_2_O_2_S, 421.1198, found 421.1202. HPLC purity: 100%.

#### (*R*)-2-Amino-3-((2,4-dichlorobenzyl)thio)-*N*-(naphthalen-1-yl)propanamide hydrochloride 25

Following general procedure A, *S*-alkylated Boc-protected L-cysteine acid **18** (210.0 mg, 0.55 mmol, 1.0 equiv) was reacted with naphthalen-1-amine (71.0 mg, 0.50 mmol 0.90 equiv), affording the titled compound **25** as a white solid (61 mg, 25%); ^1^H NMR (400 MHz, CD_3_OD) δ 8.09–8.03 (m, 1H), 7.98–7.91 (m, 1H), 7.84 (d, *J* = 8.3 Hz, 1H), 7.70 (dd, *J* = 7.5, 1.2 Hz, 1H), 7.63–7.38 (m, 5H), 7.29 (dd, *J* = 8.2, 2.1 Hz, 1H), 4.43 (t, *J* = 6.7 Hz, 1H), 4.02 (d, *J* = 3.0 Hz, 2H), 3.29–3.24 (m, 1H), 3.17 (dd, *J* = 14.0, 7.1 Hz, 1H). ^13^C NMR (101 MHz, CD_3_OD) δ 169.8, 136.0, 135.7, 135.0, 133.2, 130.6, 129.6, 129.5, 128.4, 128.1, 127.5, 127.4, 126.5, 123.6, 123.3, 120.4, 117.0, 54.5, 34.5, 30.8. HRMS (ESI): *m/z* [M + H]^+^ calcd for C_20_H_18_Cl_2_N_2_OS, 405.0595, found 405.0590. HPLC purity: 100%.

#### (*R*)-2-Amino-3-((3,4-dichlorobenzyl)thio)-*N*-(naphthalen-1-yl)propanamide hydrochloride 26

Following general procedure A, *S*-alkylated Boc-protected L-cysteine acid **19** (210.0 mg, 0.55 mmol, 1.0 equiv) was reacted with naphthalen-1-amine (71.0 mg, 0.50 mmol 0.90 equiv), affording the titled compound **26** as a white solid (71 mg, 29%); ^1^H NMR (400 MHz, CD_3_OD) δ 8.12–8.03 (m, 1H), 7.97–7.89 (m, 1H), 7.84 (d, *J* = 8.3 Hz, 1H), 7.71 (d, *J* = 7.4 Hz, 1H), 7.61– 7.48 (m, 4H), 7.44 (d, *J* = 8.3 Hz, 1H), 7.32 (d, *J* = 8.4 Hz, 1H), 4.46 (t, *J* = 6.6 Hz, 1H), 3.91 (d, *J* = 2.8 Hz, 2H), 3.20 (dd, *J* = 14.1, 6.5 Hz, 1H), 3.11 (dd, *J* = 14.1, 6.9 Hz, 1H). ^13^C NMR (101 MHz, CD_3_OD) δ 168.4, 139.8, 135.8, 133.5, 133.0, 132.1, 131.7, 130.1, 129.5, 128.2, 127.6, 127.4, 126.5, 123.7, 123.2, 120.4, 117.1, 54.1, 36.0, 33.4. HRMS (ESI): *m/z* [M + H]^+^ calcd for C_20_H_18_Cl_2_N_2_OS, 405.0595, found 405.0597. HPLC purity: 95.1%.

#### (*R*)-2-Amino-3-((4-chloro-3-fluorobenzyl)thio)-*N*-(3,4-difluorophenyl)propanamide hydrochloride 27

Following general procedure A, *S*-alkylated Boc-protected L-cysteine acid **20** (163.0 mg, 0.45 mmol, 1.0 equiv) was reacted with 3,4-difluoroaniline (42 µL, 0.43 mmol, 0.95 equiv), affording the titled compound **27** as a white solid (44 mg, 22%); ^1^H NMR (400 MHz, CD_3_OD) δ 7.78 (ddd, *J* = 12.6, 7.3, 2.5 Hz, 1H), 7.38 (t, *J* = 7.9 Hz, 1H), 7.35–7.28 (m, 1H), 7.28–7.21 (m, 2H), 7.16 (dd, *J* = 8.2, 2.0 Hz, 1H), 4.24 (t, *J* = 6.5 Hz, 1H), 3.85 (d, *J* = 2.5 Hz, 2H), 3.11 (dd, *J* = 14.4, 6.0 Hz, 1H), 2.96 (dd, *J* = 14.4, 7.1 Hz, 1H). ^13^C NMR (101 MHz, CD_3_OD) δ 167.1, 160.4, 158.0, 152.4 (d, *J* = 13.3 Hz), 150.0 (d, *J* = 13.4 Hz), 149.6 (d, *J* = 12.8 Hz), 147.1 (d, *J* = 12.7 Hz), 135.9 (dd, *J* = 8.8, 3.2 Hz),131.2, 127.0 (d, *J* = 3.6 Hz), 120.6 (d, *J* = 17.7 Hz), 118.5 (d, *J* = 18.3 Hz), 118.2 (d, *J* = 21.6 Hz), 117.1 (dd, *J* = 6.0, 3.6 Hz), 110.4 (d, *J* = 22.1 Hz), 54.1, 36.1 (d, *J* = 1.6 Hz), 33.1. ^19^F NMR (376 MHz, CD_3_OD) δ -115.76 (dd, *J* = 9.9, 7.5 Hz, 1F), -136.76 (ddd, *J* = 21.0, 12.5, 8.4 Hz, 1F), -143.04 (dddd, *J* = 21.2, 10.8, 7.2, 3.7 Hz, 1F). HRMS (ESI): *m/z* [M + H]^+^ calcd for C_16_H_14_ClF_3_N_2_OS, 375.0546, found 375.0547. HPLC purity: 96%.

#### (*R*)-2-Amino-*N*-(3,4-difluorophenyl)-3-((4-(trifluoromethoxy)benzyl)thio)propanamide hydrochloride 28

Following general procedure A, *S*-alkylated Boc-protected L-cysteine acid **17** (200.0 mg, 0.50 mmol, 1.0 equiv) was reacted with 3,4-difluoroaniline (48 µL, 0.48 mmol, 0.95 equiv), affording the titled compound **28** as a white solid (48 mg, 22%); ^1^H NMR (400 MHz, CD_3_OD) δ 7.78 (ddd, *J* = 12.7, 7.2, 2.5 Hz, 1H), 7.45 (d, *J* = 8.2 Hz, 2H), 7.37–7.30 (m, 1H), 7.30–7.21 (m, 1H), 7.19 (d, *J* = 8.2 Hz, 2H), 4.24 (s, 1H), 3.88 (d, *J* = 3.1 Hz, 2H), 3.11 (dd, *J* = 15.0, 5.6 Hz, 1H), 2.96 (dd, *J* = 14.4, 7.2 Hz, 1H). ^13^C NMR (101 MHz, CD_3_OD) δ 167.2, 152.3, 149.7, 146.5, 138.1, 131.8, 123.2, 122.2, 120.4, 118.5 (d, *J* = 18.9 Hz), 117.0, 110.5 (d, *J* = 21.8 Hz), 54.2, 36.2, 33.2. ^19^F NMR (376 MHz, CD_3_OD) δ -57.83 (s, 3F), -136.84 (ddd, *J* = 21.5, 12.5, 8.7 Hz, 1F), -143.11 (dq, *J* = 21.2, 7.3 Hz, 1F). HRMS (ESI): *m/z* [M + H]^+^ calcd for C_17_H_15_F_5_N_2_O_2_S, 407.0853, found 407.0845. HPLC purity: 98%.

#### (*R*)-2-Amino-3-((2,4-dichlorobenzyl)thio)-*N*-(3,4-difluorophenyl)propanamide hydrochloride 29

Following general procedure A, *S*-alkylated Boc-protected L-cysteine acid **18** (217.0 mg, 0.57 mmol, 1.0 equiv) was reacted with 3,4-difluoroaniline (54 µL, 0.54 mmol, 0.95 equiv), affording the titled compound **29** as a white solid (75 mg, 31%); ^1^H NMR (400 MHz, CD_3_OD) δ 7.77 (ddd, *J* = 12.6, 7.3, 2.5 Hz, 1H), 7.51–7.41 (m, 2H), 7.35–7.20 (m, 3H), 4.26 (t, *J* = 6.6 Hz, 1H), 3.95 (d, *J* = 0.9 Hz, 2H), 3.19 (dd, *J* = 14.3, 6.1 Hz, 1H), 3.05 (dd, *J* = 14.3, 7.2 Hz, 1H). ^13^C NMR (101 MHz, CD_3_OD, free base) δ 173.9, 152.3 (d, *J* = 13.2 Hz), 149.9 (d, *J* = 13.2 Hz), 149.2 (d, *J* = 12.7 Hz), 146.8 (d, *J* = 12.7 Hz), 136.1, 135.9, 134.7, 133.1, 130.4, 128.3, 120.4, 118.2 (d, *J* = 18.0 Hz), 117.1 (dd, *J* = 6.2, 3.4 Hz), 110.4 (d, *J* = 22.0 Hz), 56.2, 37.5, 34.3. ^19^F NMR (376 MHz, CD_3_OD) δ -137.20 (ddd, *J* = 21.2, 12.8, 8.5 Hz, 1F), -143.93 (dddd, *J* = 21.7, 10.9, 7.4, 4.1 Hz, 1F). HRMS (ESI): *m/z* [M + H]^+^ calcd for C_16_H_14_Cl_2_F_2_N_2_OS, 391.0250, found 391.0264. HPLC purity: 100%.

#### (*R*)-2-Amino-3-((4-cyanobenzyl)thio)-*N*-(3,4-difluorophenyl)propanamide hydrochloride 30

Following general procedure A, *S*-alkylated Boc-protected L-cysteine acid **21** (173.0 mg, 0.51 mmol, 1.0 equiv) was reacted with 3,4-difluoroaniline (48.0 µL, 0.51 mmol, 1.0 equiv), affording the titled compound **30** as a white solid (22 mg, 11%); ^1^H NMR (400 MHz, CD_3_OD) δ 7.78 (ddd, *J* = 12.7, 7.2, 2.3 Hz, 1H), 7.66 (d, *J* = 7.9 Hz, 2H), 7.54 (d, *J* = 8.0 Hz, 2H), 7.35–7.20 (m, 2H), 4.21 (t, *J* = 6.5 Hz, 1H), 3.92 (s, 2H), 3.11 (dd, *J* = 14.3, 5.8 Hz, 1H), 2.95 (dd, *J* = 14.3, 7.1 Hz, 1H). ^13^C NMR (101 MHz, CD_3_OD) δ 167.2, 152.3 (d, *J* = 12.3 Hz), 149.96 (d, *J* = 13.3 Hz), 147.2 (d, *J* = 12.7 Hz), 144.8, 135.2, (dd, *J* = 6.2, 3.4 Hz), 133.5, 131.1, 120.3, 119.5, 118.5 (d, *J* = 18.1 Hz), 117.0, 112.2, 110.4 (d, *J* = 22.2 Hz), 54.2, 36.7, 33.3. ^19^F NMR (376 MHz, CD_3_OD) δ -136.74 (ddd, *J* = 20.5, 12.3, 7.9 Hz, 1F), -142.95 (dddd, *J* = 17.0, 9.5, 7.0, 4.4 Hz, 1F). HRMS (ESI): *m/z* [M + H]^+^ calcd for C_17_H_15_F_2_N_3_OS, 348.0982, found 348.0984. HPLC purity: 99%.

#### (*R*)-2-Amino-*N*-(3,4-dichlorophenyl)-3-((4-fluorobenzyl)thio)propanamide hydrochloride 31

Following general procedure A, *S*-alkylated Boc-protected L-cysteine acid **22** (102.0 mg, 0.31 mmol, 1.0 equiv) was reacted with 3,4-dichloroaniline (48 mg, 0.29 mmol, 0.95 equiv), affording the titled compound **31** as a white solid (49 mg, 42%); ^1^H NMR (400 MHz, CD_3_OD) δ 8.01 (d, *J* = 2.4 Hz, 1H), 7.54 (dd, *J* = 8.8, 2.4 Hz, 1H), 7.47 (d, *J* = 8.7 Hz, 1H), 7.36 (dd, *J* = 8.5, 5.5 Hz, 2H), 7.00 (t, *J* = 8.7 Hz, 2H), 4.30 (t, *J* = 6.5 Hz, 1H), 3.85 (d, *J* = 3.0 Hz, 2H), 3.12 (dd, *J* = 14.4, 5.9 Hz, 1H), 2.96 (dd, *J* = 14.4, 7.2 Hz, 1H). ^13^C NMR (101 MHz, CD_3_OD) δ 167.5, 164.6, 162.2, 138.9, 134.7 (d, *J* = 3.2 Hz), 133.5, 132.0 (d, *J* = 8.1 Hz), 131.7, 128.6, 122.5, 120.6, 116.2 (d, *J* = 21.7 Hz), 54.2, 36.3, 33.2. ^19^F NMR (376 MHz, CD_3_OD) δ -115.52 (tt, *J* = 8.9, 5.1 Hz, 1F). HRMS (ESI): *m/z* [M + H]^+^ calcd for C_16_H_15_Cl_2_FN_2_OS, 373.0344, found 373.0349. HPLC purity: 98%.

#### (*R*)-2-Amino-N-(3,4-dichlorophenyl)-3-((4-methoxybenzyl)thio)propanamide hydrochloride 32

Following general procedure A, (*R*)-2-((tert-Butoxycarbonyl)amino)-3-((4-methoxybenzyl)thio)propanoic acid (250.0 mg, 0.73 mmol, 1.0 equiv) was reacted with 3,4-dichloroaniline (113.0 mg, 0.69 mmol, 0.95 equiv), affording the titled compound **32** as a white solid (70 mg, 23%); ^1^H NMR (400 MHz, CD_3_OD) δ 7.97 (d, *J* = 2.1 Hz, 1H), 7.56–7.45 (m, 2H), 7.23 (d, *J* = 8.3 Hz, 2H), 6.83 (d, *J* = 8.6 Hz, 2H), 4.15 (t, *J* = 6.5 Hz, 1H), 3.77 (d, *J* = 4.3 Hz, 2H), 3.76 (s, 3H), 3.08 (dd, *J* = 14.3, 5.9 Hz, 1H), 2.92 (dd, *J* = 14.4, 7.1 Hz, 1H). ^13^C NMR (101 MHz, CD_3_OD) δ 167.5, 160.5, 138.9, 133.6, 131.9, 131.2, 130.3, 128.7, 122.6, 120.6, 115.0, 55.7, 54.3, 36.6, 33.0. HRMS (ESI): *m/z* [M + H]^+^ calcd for C_17_H_18_Cl_2_N_2_O_2_S, 385.0544, found 385.0522. HPLC purity: 98%.

#### *(R*)-2-Amino-3-((2,4-dichlorobenzyl)thio)-*N*-(3,5-dichlorophenyl)propanamide hydrochloride 33

Following general procedure A, *S*-alkylated Boc-protected L-cysteine acid **18** (131.0 mg, 0.34 mmol, 1.0 equiv) was reacted with 3,5-dichloroaniline (53.0 mg, 0.32 mmol, 0.95 equiv), affording the titled compound **33** as a white solid (48 mg, 31%); 98:2 er [HPLC, Chiralpak IG-3, H₂O/MeCN gradient (90:10 to 10:90), 1.0 mL/min, λ = 230 nm, t*_R_* (major) = 16.16 min, t*_R_* (minor) = 17.31 min]; ^1^H NMR (400 MHz, CD_3_OD) δ 7.68–7.63 (m, 2H), 7.47–7.41 (m, 2H), 7.29 (dd, *J* = 8.3, 2.1 Hz, 1H), 7.24 (t, *J* = 1.8 Hz, 1H), 4.19 (t, *J* = 6.3 Hz, 1H), 3.94 (d, *J* = 2.6 Hz, 2H), 3.19 (dd, *J* = 14.3, 6.0 Hz, 1H), 3.03 (dd, *J* = 14.3, 7.3 Hz, 1H). ^13^C NMR (101 MHz, CD_3_OD) δ 167.5, 141.2, 136.3, 135.9, 135.6, 135.0, 133.2, 130.5, 128.4, 125.3, 119.2, 54.4, 34.4, 33.6. HRMS (ESI): *m/z* [M + H]^+^ calcd for C_16_H_14_Cl_4_N_2_OS, 422.9659, found 422.9655. HPLC purity: 96%.

#### (*4R*)-2-(4-Chlorophenyl)-N-(3,4-dichlorophenyl)thiazolidine-4-carboxamide hydrochloride 36

Following general procedure A, Boc-protected 2-arylthiazolidine-4-carboxylic acid **35** (150.0 mg, 0.43 mmol, 1.0 equiv) was reacted with 3,4-dichloroaniline (67.0 mg, 0.41 mmol, 0.95 equiv), affording the titled compound **36** as a white solid (90 mg, 53%; dr 65:35); ^1^H NMR (400 MHz, DMSO-*d*_6_) δ 10.65–10.40 (m, 1H), 8.10–7.97 (m, 1H), 7.68–7.50 (m, 4H), 7.48–7.35 (m, 2H), 5.72–5.60 (m, 1H), 4.42–4.09 (m, 1H), 3.44–3.35 (m, 1H), 3.32–3.15 (m, 1H). ^13^C NMR (101 MHz, DMSO-*d*_6_) δ 169.6, 168.7, 139.6, 138.7, 138.6, 137.9, 132.8, 132.3, 131.0, 130.9, 130.7, 130.6, 129.4, 129.1, 128.4, 128.2, 125.2, 125.1, 121.0, 120.8, 119.8, 119.6, 70.4, 69.9, 66.8, 66.1, 37.9, 37.4. HRMS (ESI): *m/z* [M + H]^+^ calcd for C_16_H_13_Cl_3_N_2_OS, 386.9892, found 386.9887. HPLC purity: 96%.

### Biology

#### Strains and Culture Conditions

*Cryptococcus neoformans* strain KN99 was used as the primary laboratory strain for all experiments. Fluconazole-resistant *Cryptococcus* strains were a kind gift from Dr. Nathan Wiederhold. Overnight cultures were grown in yeast extract–peptone–dextrose (YPD) broth at 30°C with shaking, washed twice with sterile phosphate-buffered saline (PBS), and diluted into drug testing medium (RPMI 1640 without sodium bicarbonate, supplemented with 2% dextrose and 50 mM MOPS (pH 7.0)) or PBS.

#### Antifungal Susceptibility Testing

Drug susceptibility testing was performed using the broth microdilution method, as outlined in the Clinical and Laboratory Standards Institute (CLSI) protocol M27,^19^ with modifications optimized for *C. neoformans*. Overnight KN99 cultures were diluted to 2.5 × 10³ cells/mL in drug testing medium, and 100 μL of the inoculum was dispensed into each well of a 96-well U-bottom plate containing serial twofold dilutions of test compounds (ranging from 128 µg/mL to 0.25 µg/mL). Plates were incubated at 37°C for 48 h before visual inspection and measurement of optical density at 600 nm (OD600). All assays were performed in technical triplicate and repeated independently in three biological replicates.

To determine the spectrum of activity, the same broth microdilution assay was applied to the *Cryptococcus* reference strains *C. deneoformans* JEC20, JEC21 and 52D and *C. gattii* R265 and WM276; to fluconazole-resistant clinical isolates of *C. neoformans* (DI26-524, DI26-525, DI26-526) and *C. gattii* (DI26-527, DI26-528); to *Candida albicans* SC5314 and ATCC 90028, *C. parapsilosis* ATCC 22019 and *C. krusei* ATCC 6258; and to *Aspergillus fumigatus* AF293 and DI15-106 and *Paecilomyces variotii* MYA-3630.^19,31^ Fluconazole and voriconazole were tested in parallel as comparators.

#### Determination of Fungal IC_50_ Values

To determine half-maximal inhibitory concentrations (IC_50_) of cysteine mimetics against *Cryptococcus neoformans*, broth microdilution assays were performed as described above. Briefly, overnight KN99 cultures were washed, diluted to 2.5 × 10^3^ cells/mL in drug testing medium, and dispensed into 96-well U-bottom plates containing serial twofold dilutions of test compounds (ranging from 100 µM to 0 µM). Plates were incubated at 37°C for 48 h, after which optical density at 600 nm (OD₆₀₀) was measured using a plate reader. Growth inhibition was calculated relative to the vehicle-treated control. Nonlinear regression analysis was performed in GraphPad Prism (version 10) using a four-parameter logistic model to fit dose–response curves and calculate IC_50_ values. Each compound was tested in technical duplicates and repeated in at least three independent biological experiments.

#### Mammalian Cell Cytotoxicity Assay

Mammalian cell cytotoxicity was evaluated using the CellTiter-Glo Luminescent Cell Viability Assay (Promega, Madison, WI). Initial screening of the cysteine mimetics was performed using human hepatocellular carcinoma (HepG2) cells, while compound 11 was further evaluated against human embryonic kidney (HEK293) and human lung epithelial (A549) cells. HepG2 cells were maintained in Minimum Essential Medium (MEM), HEK293 cells in Eagle’s Minimum Essential Medium (EMEM), and A549 cells in F-12K medium. All media were supplemented with 10% fetal bovine serum (FBS) and 1% penicillin–streptomycin, and cells were maintained at 37°C in a humidified atmosphere containing 5% CO₂. For cytotoxicity assays, cells were seeded into white, opaque 96-well plates at a density of 1 × 10⁴ cells/well and allowed to adhere overnight. The following day, cells were treated with serial dilutions of the test compounds (12.5–150 µM) or vehicle (1% DMSO). Following 48 h of incubation, CellTiter-Glo reagent was added according to the manufacturer’s instructions, and luminescence was measured. Relative luminescence units, reflecting cellular ATP levels, were normalized to vehicle-treated controls to determine relative cell viability. Dose–response curves were generated, and the concentrations resulting in a 50% reduction in cell viability (CC₅₀) were calculated by nonlinear regression using GraphPad Prism (version 10). All conditions were tested in technical duplicate, with at least three independent experiments performed.

#### Time-Kill Kinetics

Time-kill assays were performed to distinguish fungistatic from fungicidal activity. KN99 cells were inoculated at 1 × 10^5^ cells/mL in 10 mL of drug testing medium and cultured at 37 °C with vehicle control (1% DMSO), compound **11** at 4 µg/mL (1× MIC) or 8 µg/mL (2× MIC), fluconazole at 2 µg/mL, or amphotericin B at 1 µg/mL. At 0, 2, 4, 6, 8, 12, 24, 36, and 48 h, aliquots were removed, serially diluted, and plated on drug-free YPD agar. CFUs were enumerated after 48 h of incubation at 30 ^°^C. Assays were performed in three independent biological replicates. The limit of detection was 1 × 10^2^ CFU/mL.

#### Transmission Electron Microscopy

KN99 cells were inoculated at 1×10^5^ cells/mL in 10 mL drug testing medium and cultured at 37°C for 2 hours in the presence of either vehicle control (1% DMSO), compound **11** at 4 µg/mL (1× MIC), or compound **11** at 8 µg/mL (2× MIC). Following incubation, cells were harvested by centrifugation, washed, and processed for ultrastructural analysis. Cells were resuspended at 1×10⁷ cells/mL in 1 mL of fixative containing 4% paraformaldehyde and 2% glutaraldehyde in 0.1 M sodium cacodylate buffer supplemented with 3% low-melting agarose. Cells were fixed for 1 hour at room temperature, followed by overnight fixation at 4 ^°^C. Samples were washed in sodium cacodylate buffer and post-fixed in 1% osmium tetroxide for 1 hour at room temperature. Dehydration was performed through a graded ethanol series, with successive 30-minute incubations in water–ethanol mixtures of increasing ethanol concentration. Dehydrated samples were transitioned through two 30-minute incubations in propylene oxide, then infiltrated and embedded in Epon 812 resin. Ultrathin sections (65–70 nm) were cut and stained with uranyl acetate-free stain (Uranyless) and lead citrate. Sections were examined at 60 kV on a JEOL JEM-2000 transmission electron microscope. TEM analysis was performed in a blinded manner.

#### RNA Sequencing and Differential Expression Analysis

Four independent cultures of Cryptococcus neoformans KN99 were grown overnight in YPD at 30 ^°^C, washed with PBS, and transferred to drug-testing medium at 1 × 10^5^ cells/mL. After 2 h at 37 ^°^C, cells were exposed for 1 h to vehicle (1% DMSO), compound 11 (4 or 8 µg/mL), fluconazole (2 µg/mL), or amphotericin B (1 µg/mL). Total RNA was isolated by TRIzol extraction following bead beating and treated with DNase. UMI-based, poly(dT)-primed 3′-end RNA-seq libraries were prepared by Plasmidsaurus and sequenced on an Illumina NovaSeq X Plus (18.5–20.3 million reads/sample). Quality-filtered reads were aligned to the H99 reference genome with STAR, deduplicated by unique molecular identifier, and quantified at the gene level with featureCounts. Differential expression was assessed with the edgeR quasi-likelihood pipeline using TMM normalization and Benjamini–Hochberg false-discovery rate (FDR) correction. Principal component analysis used gene-standardized log2(CPM + 1) values. KEGG and Gene Ontology (GO) enrichment was assessed by over-representation analysis (FDR < 0.05), with preranked gene set enrichment analysis (GSEA) and an expression-matched sensitivity analysis. Processing parameters, gene-selection thresholds, and assay-specific quality-control considerations are provided in the Supplementary Methods.

#### Ethics Statement

All animal experiments were conducted in compliance with the Public Health Service Policy on Humane Care and Use of Laboratory Animals and adhered to the guidelines in the Guide for the Care and Use of Laboratory Animals. The study protocols were reviewed and approved by the Institutional Animal Care and Use Committee (IACUC) at the University of Tennessee Health Science Center (UTHSC) and Saint Louis University. Mice were provided with standard rodent chow and water ad libitum and were monitored daily for clinical signs of distress, including significant weight loss, labored breathing, or lethargy.

Humane endpoints were applied as necessary to minimize suffering. The Laboratory Animal Care Unit (LACU) at UTHSC ensures compliance with all applicable provisions of the Animal Welfare Act, guidance from the Office of Laboratory Animal Welfare (OLAW), and the American Veterinary Medical Association Guidelines for the Euthanasia of Animals.

#### *In Vivo* PK Study

PK studies were conducted in 6-7 week old, female, C3H/HeN mice weighing ∼20 g from Envigo. Mice were provided with food and water *ad libitum*. Compound **11** was prepared in a vehicle composed of 5% DMSO (Sigma-Aldrich), 5% Tween-80 (Sigma-Aldrich), and 90% sterile, purified water (all % v/v) and administered as a single intraperitoneal dose of 20 mg/kg to two groups of three mice. Serial 10-20 µL blood samples were collected from a tail nick made with a 4 mm lancet from all mice at each time-point. Samples were expelled into EDTA coated tubes (Fisher Scientific) and 10 µL of blood was removed, mixed with 10 µL of HPLC grade water, and frozen on dry-ice prior to storage at -80 °C until plasma bioanalysis. Sampling time points from one group were at 30, 60, 120, 240, 480, 720, 1440 minutes post dose and sampling from the other group at 60 minutes post dose. Following the final sampling (at 60 and 1440 minutes post dose), the mice were euthanized by isoflurane overdose and cervical dislocation. Following euthanasia, brains were removed without perfusion, placed into pre-weighed polypropylene tubes, and re-weighed to determine sample weight. Brain samples were then frozen on dry-ice prior to storage at -80 °C until bioanalysis. All protocols and procedures were approved by the Saint Louis University IACUC, protocol number 2633.

Non-perfused brain samples collected at euthanasia were homogenized by bead beater homogenization in water (0.2 g/mL) in a polypropylene tube. Experimental compound concentration was measured in plasma and tissue samples by liquid chromatography-tandem mass spectrometry (LC/MS/MS) using experimental compound spiked into a 7-point standard curve in matrix (control blood or homogenized tissue).

An internal standard (Verapamil, Fisher scientific, Cat# V01185G) was added to acetonitrile (Fisher Scientific, Cat# A955-4) “crash solution” for sample preparation. Samples were mixed 4 parts “crash solution” to 1 part sample, vortexed and then centrifuged at 13,000 RPM, 4°C in a Fisherbrand accuSpin Micro R centrifuge. The supernatant was added to a fresh tube and analyzed by LC/MS/MS (SCIEX 3500 Triple Quad Mass Spec) using compound specific protocols.

#### *In Vivo* Model of Disseminated Cryptococcosis

To evaluate *in vivo* antifungal efficacy, male and female C57BL/6 mice (6–8 weeks old) were infected intravenously via the lateral tail vein with 1 × 10⁴ CFU of *C. neoformans* KN99. At 24 h post-infection, mice were randomly assigned to three treatment groups (*n* =10 per group) receiving vehicle (5% DMSO, 5% Tween 80 in ddH₂O), compound **11** (20 mg/kg), or fluconazole (15 mg/kg). Treatments were administered intraperitoneally in a volume of 100 µL once daily for four consecutive days. On day 5 post-infection, mice were euthanized, and the lungs, brain, and spleen were aseptically harvested. Organs were homogenized in sterile phosphate-buffered saline (PBS), serially diluted, and plated onto yeast extract–peptone–dextrose (YPD) agar. Plates were incubated at 30 ^°^C for 48 h, after which colony-forming units (CFU) were enumerated to determine fungal burden in each organ.

#### Statistical Analysis

Statistical analyses were performed in GraphPad Prism (version 10). Fungal burden across the three treatment groups was compared by one-way ANOVA with Tukey’s multiple-comparisons test. Differences were considered significant at *p* < 0.05. Data are presented as mean ± SEM.

## ASSOCIATED CONTENT

### Supporting Information

The Supporting Information is available free of charge at ADME data protocols for compound **11** (Tables S1‒S3); Chemistry procedures and characterization of intermediates including ^1^H, ^13^C NMR, ^19^F NMR, and HPLC purity analysis, and HPLC trace for all tested compounds; QSAR study (Table S4); Checkerboard drug-interaction data for compound **11** with amphotericin B, fluconazole, and flucytosine (Table S5); Effect of compound **11** on mitochondrial respiratory complex activity in permeabilized HepG2 cells (Table S6); Processing parameters, gene-selection thresholds, and assay-specific quality-control considerations of RNA sequencing (PDF) Complete list of protein-coding genes significantly up-regulated at both concentrations of compound **11** (Table S7) (CSV) Smiles molecular formula strings and potency of all the final analogs tested in biological assays (CSV)

## Data Availability

The RNA sequencing data generated in this study have been deposited in the NCBI Gene Expression Omnibus under accession (GSE358674)

## Author Contributions

The manuscript was written through contributions of all authors. All authors have given approval to the final version of the manuscript.

## Notes

The authors declare no competing financial interest.

## ACKNOWLEDGMENT

University of Tennessee Health Science Center College of Pharmacy for providing the resources to conduct the studies. The University of Tennessee Health Sciences has utilized the non-clinical and pre-clinical services program offered by the National Institute of Allergy and Infectious Diseases (Contract No. 75N93019D00022 Task Order No. 75N93026F00001). We thank Dr. Bernd Meibohm for his help with the PK data analysis and discussion.

## REFERENCES

(1) Rajasingham, R.; Govender, N. P.; Jordan, A.; Loyse, A.; Shroufi, A.; Denning, D. W.; Meya, D. B.; Chiller, T. M.; Boulware, D. R. The Global Burden of HIV-Associated Cryptococcal Infection in Adults in 2020: A Modelling Analysis. Lancet Infect. Dis. 2022, 22 (12), 1748–1755. 10.1016/S1473-3099(22)00499-6

(2) Kabir, Z.; Cunningham, C. The Global Burden of Cryptococcosis—a Neglected Tropical Disease? Lancet Infect. Dis. 2022, 22 (12), 1658–1660. 10.1016/S1473-3099(22)00516-3

(3) Cryptococcosis Facts and Stats. Centers for Disease Control and Prevention, April 24, 2024. https://www.cdc.gov/cryptococcosis/data-research/index.html (accessed 2026-05-06)

(4) Liu, T.-B.; Perlin, D. S.; Xue, C. Molecular Mechanisms of Cryptococcal Meningitis. Virulence 2012, 3 (2), 173–181. 10.4161/viru.18685

(5) Perfect, J. R.; Dismukes, W. E.; Dromer, F.; Goldman, D. L.; Graybill, J. R.; Hamill, R. J.; Harrison, T. S.; Larsen, R. A.; Lortholary, O.; Nguyen, M.-H.; Pappas, P. G.; Powderly, W. G.; Singh, N.; Sobel, J. D.; Sorrell, T. C. Clinical Practice Guidelines for the Management of Cryptococcal Disease: 2010 Update by the Infectious Diseases Society of America. Clin. Infect. Dis. 2010, 50 (3), 291–322. 10.1086/649858

(6) Iyer, K. R.; Revie, N. M.; Fu, C.; Robbins, N.; Cowen, L. E. Treatment Strategies for Cryptococcal Infection: Challenges, Advances and Future Outlook. Nat. Rev. Microbiol. 2021, 19 (7), 454–466. 10.1038/s41579-021-00511-0

(7) Chang, C. C.; Harrison, T. S.; Bicanic, T. A.; Chayakulkeeree, M.; Sorrell, T. C.; Warris, A.; Hagen, F.; Spec, A.; Oladele, R.; Govender, N. P.; Chen, S. C.; Mody, C. H.; Groll, A. H.; Chen, Y.-C.; Lionakis, M. S.; Alanio, A.; Castañeda, E.; Lizarazo, J.; Vidal, J. E.; Takazono, T.; Hoenigl, M.; Alffenaar, J.-W.; Gangneux, J.-P.; Soman, R.; Zhu, L.-P.; Bonifaz, A.; Jarvis, J. N.; Day, J. N.; Klimko, N.; Salmanton-García, J.; Jouvion, G.; Meya, D. B.; Lawrence, D.; Rahn, S.; Bongomin, F.; McMullan, B. J.; Sprute, R.; Nyazika, T. K.; Beardsley, J.; Carlesse, F.; Heath, C. H.; Ayanlowo, O. O.; Mashedi, O. M.; Queiroz-Telles Filho, F.; Hosseinipour, M. C.; Patel, A. K.; Temfack, E.; Singh, N.; Cornely, O. A.; Boulware, D. R.; Lortholary, O.; Pappas, P. G.; Perfect, J. R. Global Guideline for the Diagnosis and Management of Cryptococcosis: An Initiative of the ECMM and ISHAM in Cooperation with the ASM. Lancet Infect. Dis. 2024, 24 (8), e495–e512. 10.1016/S1473-3099(23)00731-4

(8) Laniado-Laborín, R.; Cabrales-Vargas, M. N. Amphotericin B: Side Effects and Toxicity. Rev. Iberoam. Micol. 2009, 26 (4), 223–227. 10.1016/j.riam.2009.06.003

(9) Vermes, A.; Guchelaar, H.-J.; Dankert, J. Flucytosine: A Review of Its Pharmacology, Clinical Indications, Pharmacokinetics, Toxicity and Drug Interactions. J. Antimicrob. Chemother. 2000, 46 (2), 171–179. 10.1093/jac/46.2.171

(10) Perfect, J. R. The Antifungal Pipeline: A Reality Check. Nat. Rev. Drug Discov. 2017, 16 (9), 603–616. 10.1038/nrd.2017.46

(11) Coelho, C.; Casadevall, A. Cryptococcal Therapies and Drug Targets: The Old, the New and the Promising. Cell. Microbiol. 2016, 18 (6), 792–799. 10.1111/cmi.12590

(12) Wu, Q.; Cen, F.; Xie, Y.; Ning, X.; Wang, J.; Lin, Z.; Huang, J. Nanoparticle-Based Antifungal Therapies Innovations Mechanisms and Future Prospects. PeerJ 2025, 13, e19199. 10.7717/peerj.19199

(13) Meya, D. B.; De Rycker, M.; Gilbert, I. H.; Hope, W.; Odionyi, J. J.; Keegan, M.; Loyse, A.; Moral-Lopez, P.; Williamson, P. R.; Tan, L. K.; Ribeiro, I.; Miles, T. J. Target Product Profile and Discovery and Development Path for Novel Cryptococcal Disease Treatments. J. Infect. 2025, 91 (5), 106643. 10.1016/j.jinf.2025.106643

(14) Moreira, I. de M. B.; Sousa, N. S. O. de; Almeida, J. D. R. de; Rosas Filho, R. L. L.; Cruz, K. S.; Matsuura, A. B. J.; Melhem, M. de S. C.; Souza, É. S. de; Frickmann, H.; Lacerda, M. V. G.; Souza, J. V. B. de. Fluconazole Resistance and Heteroresistance in *Cryptococcus* Spp.: Mechanisms and Implications. Rev. Soc. Bras. Med. Trop. 2025, 58, e00200. 10.1590/0037-8682-0328-2024

(15) Wall, G.; Lopez-Ribot, J. L. Current Antimycotics, New Prospects, and Future Approaches to Antifungal Therapy. Antibiotics 2020, 9 (8), 445. 10.3390/antibiotics9080445

(16) Berida, T.; Huang, T.-Y.; Weck, S. C.; Lutz, M.; McKee, S. R.; Kagerah, N.; Manning, D. L.; Jahan, M. E.; Mishra, S.; Herrmann, J.; Müller, R.; Doerksen, R. J.; Stallings, C. L.; Ducho, C.; Roy, S. 1,2,4-Triazole-Based First-in-Class Non-Nucleoside Inhibitors of the Bacterial Enzyme MraY. ACS Bio Med Chem Au 2025, 5 (6), 966–981. 10.1021/acsbiomedchemau.5c00158

(17) Berida, T.; McKee, S. R.; Chatterjee, S.; Manning, D. L.; Li, W.; Pandey, P.; Tripathi, S. K.; Mreyoud, Y.; Smirnov, A.; Doerksen, R. J.; Jackson, M.; Ducho, C.; Stallings, C. L.; Roy, S. Discovery, Synthesis, and Optimization of 1,2,4-Triazolyl Pyridines Targeting Mycobacterium Tuberculosis. ACS Infect. Dis. 2023, 9 (11), 2282–2298. 10.1021/acsinfecdis.3c00341

(18) Berida, T.; Manning, D. L.; Mckee, S. R.; Elsawi, A. E.; Septien Alonso, I.; Miller, T.; Smirnov, A.; Herrmann, J.; Stallings, C. L.; Roy, S. Cysteine-Based Amino Acid Mimetics as First-in-Class Antitubercular Agents: Discovery, SAR, and Identification of a Lead Compound with Intracellular Activity. ACS Bio Med Chem Au 2026. 10.1021/acsbiomedchemau.6c00128

(19) CLSI. Reference Method for Broth Dilution Antifungal Susceptibility Testing of Yeasts, M27, 4th ed. https://clsi.org/shop/standards/m27/ (accessed 2026-05-06)

(20) Knasmüller, S.; Mersch-Sundermann, V.; Kevekordes, S.; Darroudi, F.; Huber, W. W.; Hoelzl, C.; Bichler, J.; Majer, B. J. Use of Human-Derived Liver Cell Lines for the Detection of Environmental and Dietary Genotoxicants; Current State of Knowledge. Toxicology 2004, 198 (1), 315–328. 10.1016/j.tox.2004.02.008

(21) Mersch-Sundermann, V.; Knasmüller, S.; Wu, X.; Darroudi, F.; Kassie, F. Use of a Human-Derived Liver Cell Line for the Detection of Cytoprotective, Antigenotoxic and Cogenotoxic Agents. Toxicology 2004, 198 (1), 329–340. 10.1016/j.tox.2004.02.009

(22) Beattie, S. R.; Krysan, D. J. Antifungal Drug Screening: Thinking Outside the Box to Identify Novel Antifungal Scaffolds. Curr. Opin. Microbiol. 2020, 57, 1–6. 10.1016/j.mib.2020.03.005

(23) Jung, S.; Fuchs, N.; Johe, P.; Wagner, A.; Diehl, E.; Yuliani, T.; Zimmer, C.; Barthels, F.; Zimmermann, R. A.; Klein, P.; Waigel, W.; Meyr, J.; Opatz, T.; Tenzer, S.; Distler, U.; Räder, H.-J.; Kersten, C.; Engels, B.; Hellmich, U. A.; Klein, J.; Schirmeister, T. Fluorovinylsulfones and -Sulfonates as Potent Covalent Reversible Inhibitors of the Trypanosomal Cysteine Protease Rhodesain: Structure–Activity Relationship, Inhibition Mechanism, Metabolism, and In Vivo Studies. J. Med. Chem. 2021, 64 (16), 12322–12358. 10.1021/acs.jmedchem.1c01002

(24) Milani, P.; Demasi, M.; Rezende, L. de; Amaral, A. T. -do; Andrade, L. H. Synthesis of L-Cysteine-Based Boron Compounds and Their Evaluation as Proteasome Inhibitors. New J. Chem. 2014, 38 (10), 4859–4871. 10.1039/C4NJ00612G

(25) Hosozawa, T.; Niwa, M.; Takeuchi, H.; Inohana, T.; Okumura, K.; Itoh, S. High-Yield and High-Purity Amide Bond Formation Using DMTMM PF6 for DNA-Encoded Libraries. Bioorg. Med. Chem. Lett. 2024, 110, 129859. 10.1016/j.bmcl.2024.129859

(26) Jacobson, S. J.; Willson, C. G.; Rapoport, H. Mechanism of Cystine Racemization in Strong Acid. J. Org. Chem. 1974, 39 (8), 1074–1077. 10.1021/jo00922a013

(27) Han, Y.; Albericio, F.; Barany, G. Occurrence and Minimization of Cysteine Racemization during Stepwise Solid-Phase Peptide Synthesis. J. Org. Chem. 1997, 62 (13), 4307–4312. 10.1021/jo9622744

(28) Topliss, J. G.; Costello, R. J. Chance Correlations in Structure-Activity Studies Using Multiple Regression Analysis. J. Med. Chem. 1972, 15 (10), 1066–1068. 10.1021/jm00280a017

(29) Eriksson, L.; Jaworska, J.; Worth, A. P.; Cronin, M. T. D.; McDowell, R. M.; Gramatica, P. Methods for Reliability and Uncertainty Assessment and for Applicability Evaluations of Classification- and Regression-Based QSARs. Environ. Health Perspect. 2003, 111 (10), 1361– 1375. 10.1289/ehp.5758

(30) Odds, F. C. Synergy, Antagonism, and What the Chequerboard Puts between Them. J. Antimicrob. Chemother. 2003, 52 (1), 1. 10.1093/jac/dkg301

(31) CLSI. Reference Method for Broth Dilution Antifungal Susceptibility Testing of Filamentous Fungi, M38, 3rd ed. https://clsi.org/shop/standards/m38/ (accessed 2026-05-06)

(32) Daina, A.; Michielin, O.; Zoete, V. SwissADME: A Free Web Tool to Evaluate Pharmacokinetics, Drug-Likeness and Medicinal Chemistry Friendliness of Small Molecules. Sci. Rep. 2017, 7 (1), 42717. 10.1038/srep42717

(33) Wager, T. T.; Hou, X.; Verhoest, P. R.; Villalobos, A. Moving beyond Rules: The Development of a Central Nervous System Multiparameter Optimization (CNS MPO) Approach To Enable Alignment of Druglike Properties. ACS Chem. Neurosci. 2010, 1 (6), 435– 449. 10.1021/cn100008c

(34) Brian Houston, J.; Galetin, A. Progress Towards Prediction of Human Pharmacokinetic Parameters from In Vitro Technologies. Drug Metab. Rev. 2003, 35 (4), 393–415. 10.1081/DMR-120026870

(35) Martignoni, M.; Groothuis, G. M. M.; de Kanter, R. Species Differences between Mouse, Rat, Dog, Monkey and Human CYP-Mediated Drug Metabolism, Inhibition and Induction. Expert Opin. Drug Metab. Toxicol. 2006, 2 (6), 875–894. 10.1517/17425255.2.6.875

