## Supporting Information for "Fungicidal Cysteine Derivatives Active against Azole-Resistant *Cryptococcus* Induce Transcriptional Responses Distinct from Azoles and Polyenes"

*****Corresponding authors: roy@uthsc.edu ; chole@uthsc.edu

### Table of Contents



1. ADME Data Protocols ... S2

2. Chemistry procedures ... S6

3. Quantitative structure–activity relationship (QSAR) study ... S12

4. Drug interaction studies ... S15

5. Mitochondrial toxicity assesment ... S15

6. RNA sequencing studies ... S16

7. $^{1}H$, $^{13}C$, $^{19}F$ NMR spectra ... S199

8. HPLC Purity chromatograms ... S103

9. References ... S119



### 1. ADME Data protocols

#### Experimental procedure for determining kinetic solubility:

The stock solutions of test compounds and control compound Progesterone were prepared in DMSO at the concentrations of 10 mM. 30 µL of stock solution (10 mM) of each sample was placed in order into their proper 96-well rack. 970 µL of PBS pH 2.0 and pH 7.4 was added into each vial of the cap-less Solubility Sample plate. The assay was performed in duplicate. Add one stir stick to each vial and seal using a molded PTFE/Silicone plug. Then the Solubility Sample plate was transferred to the Eppendorf Thermomixer Comfort plate shaker and shaked at 25°C at 1100 RPM for 2 hours. After completion of the 2 hours, plugs were removed and the stir sticks were removed using a big magnet, the samples from the Solubility Sample plate were transferred into the filter plate. Using the Vacuum Manifold, all the samples were filtered. Aliquot of 10 µL and 10 µL DMSO were taken from the filtrate followed by addition of 980 µL of a mixture of $H_2O$ and acetonitrile containing internal standard (1:1). A certain proportion of ultrapure water was used to dilute the diluent according to the peak shape. The dilution factor was changed according to the solubility values and the LC-MS signal response. From the 10 mM DMSO STD plate, 30 µL was transferred into the remaining empty plate, and then 970 µL of DMSO was added to that plate to have a STD concentration of 300 µM. From the 300 µM DMSO STD plate, 10 µL was transferred into the remaining empty plate, and then 10 µL PBS and 980 µL of a mixture of H2O and acetonitrile containing internal standard (1:1) were added to that plate to have a final STD concentration of 3 µM. A certain proportion of ultrapure water was used to dilute the diluent according to the peak shape. The concentrations of the standard samples were changed according to the LC-MS signal response. The plate was placed into the well plate autosampler. The samples were evaluated by LC-MS/MS analysis. All calculations were carried out using Microsoft Excel.

The filtrate was analyzed and quantified against a standard of known concentration using LC coupled with mass spectral peak identification and quantitation. Solubility values of the test compound and control compound were calculated as follows:

"[Sample] = Area Ratio sample × DF sample × [STD] / Area Ratio STD

DF means the dilution factor. "

Any value of the compounds that was not within the specified limits was rejected and the experiment was repeated.

**Table S1:** The solubility data of 1 test compound and control compound, Progesterone, in PBS pH 7.4.

| Compound ID | Replicate | Solubility (µM) in PBS pH 7.4 |
| --- | --- | --- |
| Progesterone | Replicate 1 | 18.01 |
| | Replicate 2 | 18.42 |
| | Mean | 18.21 |
| Test Compound | Replicate 1 | 0.74 |
| | Replicate 2 | 0.68 |
| | Mean | 0.71 |

#### Experimental procedure for determining liver microsomal stability:

10 mM stock solutions of test compounds and positive control were prepared in DMSO. Thawing medium and supplement incubation medium (serum-free) were placed in a 37°C water bath for at least 15 minutes prior to use. Stock solutions were diluted to 100 µM by combining 198 µL acetonitrile and 2 µL of 10 mM stock solution. Verapamil was use as positive control in the assay. Vials of cryopreserved hepatocytes were removed from storage, ensured that vials remain at cryogenic temperatures. The pressure was removed by loosening and re-tightening the cap. The vials were thawed in a 37°C water bath with gently shaking. Vials were remained in water bath

until all ice crystals had dissolved and were no longer visible. Vials were sprayed with 70% ethanol before being transferred to a biosafety cabinet. And then the contents were poured into the 50 mL thawing medium conical tube. Vials were centrifuged at 100 g for 10 minutes at room temperature. Thawing medium was aspirated and hepatocytes were re-suspended with serum-free incubation medium to yield ~1.5 × 106 cells/mL.

Cell viability and density were counted using Cellometer® Vision, and then cells were diluted with serum-free incubation medium to a working cell density of 0.5×106 viable cells/ml. Aliquots of 198 μL hepatocytes were dispensed into each well of a 96-well non-coated plate. The plate was placed in the incubator on an orbital shaker at 800 rpm for approximately 10 minutes. Aliquots of 2 μL of the 100 μM test compounds or verapamil were added into respective wells of the non-coated 96-well plate to start the reaction. This assay was performed in duplicate. The plate was incubated in the incubator on an orbital shaker at 800 rpm for the designed time points. Samples of 25 μL of contents were transferred and mixed with 5 volumes (125 μL) of cold acetonitrile with IS (100 nM ketoprofen, 100 nM labetalol and 200 nM tolbutamide) to terminate the reaction at time points of 0.5, 15, 30, 60, 90 and 120 minutes. Samples were centrifuges for 30 minutes at 3,220 g. Then transfer 100 μL of the supernatant to new 96-well plates for analysis. Add 100 μL of distilled water to each sample and mix for analysis by LC-MS/MS. All calculations were carried out using Microsoft Excel. Peak areas were determined from extracted ion chromatograms. Determine the in vitro half-life ($\mathrm{t}_{1/2}$) of parent compound by regression analysis of the percent parent disappearance vs. time curve.

a. The in vitro half-life (in vitro $t_{1/2}$) was determined from the slope value: in vitro $t_{1/2}$ = 0.693 / k

b. Conversion of the in vitro $t_{1/2}$ (in min) into the in vitro intrinsic clearance (*in vitro* CLint, in μL/min/106 cells) is done using the following equation:

in vitro CLint = kV/N

V = incubation volume (0.2 mL);

N = number of hepatocytes per well (0.1 × 106cells).

**Table S2:** Metabolic stability of 1 compound in human and mouse hepatocytes at 1 μM.

| Compound ID | Species | Replicate | $t_{1/2}$ (min) | $CL_{int}$ (μL/min/$10^6$ cells) |
| --- | --- | --- | --- | --- |
| Verapamil | Human | Replicate 1 | 22.62 | 61.26 |

| | | | | |
|---|---|---|---|---|
| | | Replicate 2 | 21.26 | 65.18 |
| | | Mean | 21.94 | 63.22 |
| | Mouse | Replicate 1 | 3.32 | 417.75 |
| | | Replicate 2 | 3.42 | 405.61 |
| | | Mean | 3.37 | 411.68 |
| Test Compound | Human | Replicate 1 | 23.79 | 58.26 |
| | | Replicate 2 | 22.43 | 61.79 |
| | | Mean | 23.11 | 60.03 |
| | Mouse | Replicate 1 | 5.63 | 246.06 |
| | | Replicate 2 | 5.68 | 243.99 |
| | | Mean | 5.66 | 245.02 |

**Experimental procedure for determining plasma stability:**

Prepare 1 mM working solutions of test compound and 1 mM working solution of control compound propantheline in acetonitrile. Use propantheline bromide as positive control in human, and mouse, plasma stability assays Add 796 µL of plasma into the incubation plate, pre-warm the incubation plate at 37°C for 10 minutes. Add 4 µL of working solution to 796 µL of pre-incubated plasma to reach a final concentration of 5 µM. The final concentration of solvent is 0.5%. Prepare time 0 samples by adding 50 µL of the spiked plasma to new tubes containing 300 µL of room temperature quench solution. Incubate the plasma samples at 37°C water bath with shaking at approximately 60 rpm. Transfer 50 µL aliquots of the incubated plasma into new tubes for different time points including 15, 30, 60 and 120 minutes. The assay is performed in duplicate. Stop the reaction by adding 300 µL of room temperature quench solution (acetonitrile containing internal standards (IS, 100 nM Alprazolam, 500 nM Labetalol and 2 µM Ketoprofen)). at the appointed time points. Vortex for 5 minutes. Centrifuge samples in plate at 3,220 g for 30 minutes at 4°C to precipitate protein. Transfer 100 µL of the supernatant to a new plate. The supernatant may be diluted with 100 µL or 200 µL of water according to the LC-MS signal response and peak shape. The samples were analyzed by LC-MS/MS. All calculations were carried out using Microsoft Excel. Peak area ratios were determined from extracted ion chromatograms. Percent compounds remaining at each time point were calculated by the following equation:

Remaining Percentage $_{t\ min}$ (%)=Peak Area Ratio $_{t\ min}$/Peak Area Ratio $_{0\ min}$ x100

Where Peak Area Ratio $_{t\ min}$ is peak area ratio of control and test compounds at t min; Peak Area Ratio $_{0\ min}$ is peak area ratio of control and test compounds at zero time point. The in vitro half-life (*in vitro* $t_{1/2}$) was determined from the slope value: *in vitro* $t_{1/2}$ = (0.693/k)

**Table S3:** The stability of control Compound and test compound in mouse and human plasma**.**

| **Compound** | **$t_{1/2}$ (min)** | |
| --- | --- | --- |
| | **Human** | **Mouse** |
| Test Compound | >372.75 | >372.75 |
| Propantheline | 24.7 | 39.4 |

#### 2. Chemistry Procedures

##### 2.1 General experimental conditions

Air- and moisture-sensitive reactions were carried out in oven-dried vials sealed with poly(tetrafluoroethylene) (PTFE)-lined septa or glassware sealed with rubber septa under an atmosphere of dry argon. Plastic syringes equipped with stainless-steel needles were used to transfer air- and moisture-sensitive liquid reagents. Reactions were stirred using Teflon-coated magnetic stir bars, and elevated temperatures were maintained using thermostat-controlled heating mantles. Organic solvents were removed using a rotary evaporator with a diaphragm vacuum pump. Thin-layer analytical chromatography was performed on Sorbtech silica XG UV254 plates, and spots were visualized by quenching of ultraviolet light ($\lambda$ = 254 nm) or appropriate staining. Purification of products was accomplished by automated flash column chromatography on silica gel (Silicycle Common Silica Gel 60 Å, 40–60 μm), or C18 silica gel (Teledyne RediSep Gold C18 High Performance Columns, 100 Å, 20–40 μm).

Unless otherwise noted, reagents were purchased from various commercial sources and used as received. NMR spectra were recorded on a Bruker Avance-500 or Bruker Avance-400 spectrometers. $^1H$ NMR spectra were calibrated against the peak of the residual $CHCl_3$ (7.26 ppm) or CH3OH (3.31 ppm). $^{13}C$ NMR spectra were calibrated against the peak of $CDCl_3$ (77.2 ppm) or $CD_3OD$ (49.0 ppm). $^{19}F$ NMR spectra were calibrated against the peak of $CFCl_3$ (0.0 ppm). NMR data are represented as follows: chemical shift (ppm), multiplicity (s = singlet, br s = broad singlet, d = doublet, t = triplet, q = quartet, p = pentet, m = multiplet), coupling constant in hertz (Hz), integration. High-resolution mass determinations were obtained by electrospray ionization (ESI) on a Xevo G2-S Tof mass spectrometer. Uncorrected melting points were measured on a Chemglass Digital Melting Point apparatus. HPLC Purity (>95%) were determined using a Walters Acquity UPLC system.

The chemical abbreviations utilized in this document include Argon (Ar), water ($H_2O$), tetrahydrofuran (THF), dimethyl formamide (DMF), ethyl acetate (EtOAc), acetonitrile (MeCN), diethyl ether ($Et_2O$), sodium sulfate ($Na_2SO_4$), melting point (mp), electrospray ionization (ESI).

#### 2.2 Synthetic procedures for starting materials

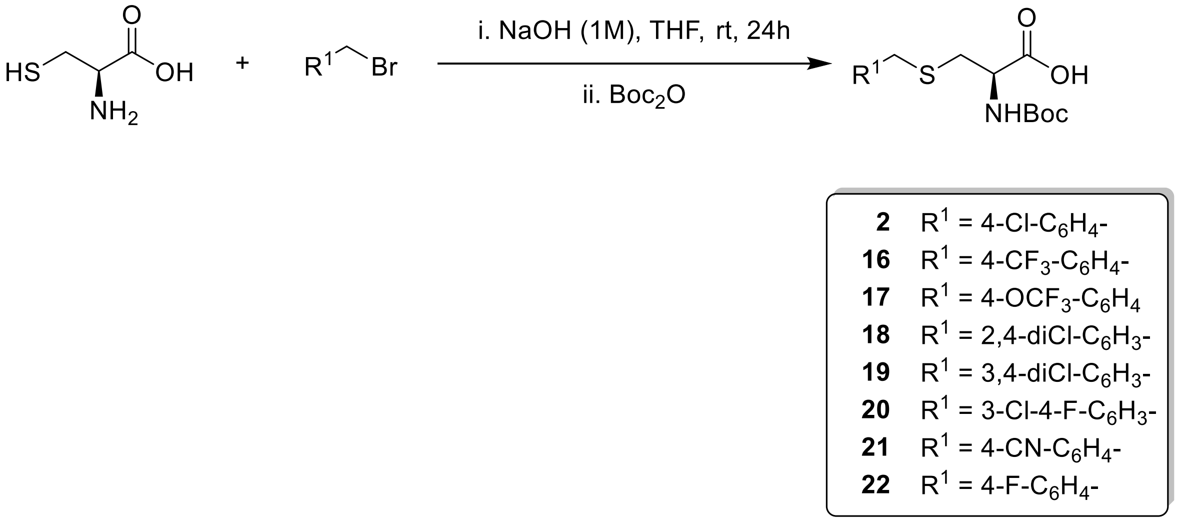


**Scheme S1: Synthetic procedure for *S*-alkylated Boc-protected L-cysteine acids**

**General procedure for synthesis of *S*-alkylated Boc-protected L-cysteine acids starting material:**

To a round-bottom flask equipped with a magnetic stir bar were added L-cysteine (1.0 equiv) and THF/$H_2O$ (1:1, 15 mL, 0.05–0.10 M with respect to L-cysteine). Aqueous NaOH

(1.0 M, 2.0 equiv) was added, and the reaction mixture was stirred at room temperature until a homogeneous solution was obtained. The appropriate benzyl bromide derivative (1.0 equiv) was added dropwise, and the reaction mixture was stirred at room temperature. Reaction progress was monitored by TLC analysis. Upon completion of the alkylation step, di-*tert*-butyl dicarbonate ($Boc_2O$, 2.0 equiv) was added in a single portion, and the reaction mixture was stirred at room temperature for 24 h. The reaction mixture was then acidified to pH 1–2 using 1 N aqueous HCl. The resulting mixture was extracted with $CH_2Cl_2$ (3 × 20 mL). The combined organic extracts were washed with brine (20 mL), dried over anhydrous $Na_2SO_4$, filtered, and concentrated under reduced pressure. The crude residue was used directly when purity was deemed sufficient by $^1H$ NMR analysis or further purified by normal phase flash column chromatography (gradient elution: 1–10% MeOH in $CH_2Cl_2$) to afford the desired *S*-alkylated Boc-protected L-cysteine acids as solid products (43–81% yield).

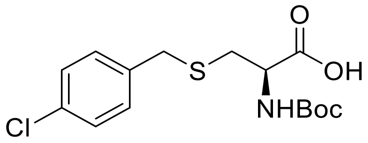


***N-(tert-*Butoxycarbonyl)-*S*-(4-chlorobenzyl)-L-cysteine 2**

L-Cysteine (500 mg, 4.13 mmol, 1.0 equiv) was reacted with 1-(bromomethyl)-4-chlorobenzene (848 mg, 4.13 mmol, 1.1 equiv) following the general procedure to afford the titled compound as an off-white solid (986 mg, 70%). mp 78.2 °C. $^1H$ NMR (400 MHz, $CD_3OD$) δ 7.33 (d, $J$ = 8.6 Hz, 2H), 7.28 (d, $J$ = 8.6 Hz, 3H), 4.26 (d, $J$ = 5.3 Hz, 1H), 3.75 (s, 2H), 2.88 (dd, $J$ = 13.9, 4.7 Hz, 1H), 2.73 (dd, $J$ = 13.8, 7.5 Hz, 1H), 1.45 (s, 9H). $^{13}C$ NMR (126 MHz, $CDCl_3$) δ 175.6, 155.6, 136.3, 133.2, 130.4, 128.9, 80.8, 53.1, 36.1, 33.4, 28.4. HRMS (ESI): *m/z* $[M + Cs]^+$ calcd for $C_{15}H_{20}NO_4S$, 477.9856, found 477.9832.

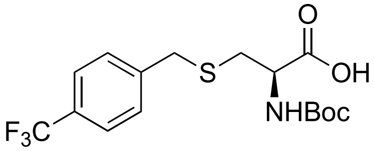


***N-(tert-*Butoxycarbonyl)-*S*-(4-(trifluoromethyl)benzyl)-L-cysteine 16**

L-cysteine (218 mg, 1.80 mmol, 1.0 equiv) was reacted with 1-(bromomethyl)-4-(trifluoromethyl)benzene (473 mg, 1.98 mmol, 1.1 equiv) following the general procedure to afford the titled compound as a yellow oil (431 mg, 63%). $^1H$ NMR (400 MHz, $CDCl_3$)

δ 7.56 (d, *J* = 8.0 Hz, 2H), 7.42 (d, *J* = 8.0 Hz, 2H), 5.35 – 5.29 (m, 1H), 4.56 (t, *J* = 6.1 Hz, 1H), 3.77 (s, 2H), 2.88 (qd, *J* = 14.0, 5.2 Hz, 2H), 1.45 (s, 9H).$^{13}C$ NMR (101 MHz, $CDCl_3$) δ 175.5, 155.6, 141.9, 129.4, 125.7 (q, *J* = 3.7 Hz), 122.9 (q, *J* = 271.4 Hz), 120.16, 119.1, 115.8, 81.0, 53.6, 53.1, 36.2, 33.4, 28.4. $^{19}F$ NMR (376 MHz, $CDCl_3$) δ -62.99 (S, 3F). HRMS (ESI): *m/z* $[M + Na]^+$ calcd for $C_{16}H_{20}F_3NO_4S$, 402.0963, found 402.0970.

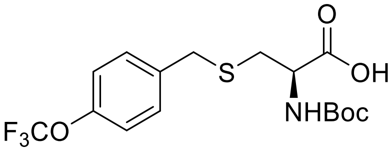


***N-(tert*-Butoxycarbonyl)-*S*-(4-(trifluoromethoxy)benzyl)-L-cysteine 17**

L-cysteine (235 mg, 1.94 mmol, 1.0 equiv) was reacted with 1-(bromomethyl)-4-(trifluoromethoxy)benzene (544 mg, 2.43 mmol, 1.1 equiv) following the general procedure to afford the titled compound as a yellow oil (578 mg, 75%). $^1H$ NMR (400 MHz, $CDCl_3$) δ 7.33 (d, *J* = 8.7 Hz, 2H), 7.15 (d, *J* = 8.1 Hz, 2H), 5.32 (d, *J* = 7.9 Hz, 1H), 4.55 (q, *J* = 6.0 Hz, 1H), 3.73 (s, 2H), 2.89 (qd, *J* = 14.1, 5.5 Hz, 2H), 1.45 (s, 9H). $^{13}C$ NMR (101 MHz, $CDCl_3$) δ 175.6, 155.6, 148.5, 136.5, 130.5, 121.2, 118.00 (q, *J* = 257.1 Hz), 80.9, 53.1, 36.0, 33.4, 28.4. $^{19}F$ NMR (376 MHz, $CDCl_3$) δ -58.37 (S, 3F). HRMS (ESI): *m/z* $[M + Na]^+$ calcd for $C_{16}H_{20}F_3NO_4S$, 418.0911, found 418.0939.

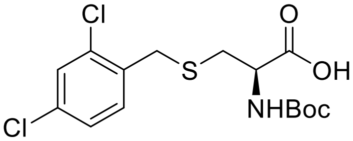


***N-(tert*-Butoxycarbonyl)-*S*-(2,4-dichlorobenzyl)-*L*-cysteine 18**

L-cysteine (562 mg, 4.64 mmol, 1.0 equiv) was reacted with 1-(bromomethyl)- 2,4-dichlorobenzene (1.14 g, 5.1 mmol, 1.0 equiv) following the general procedure to afford the titled compound as a white solid (1.4 g, 81%). mp 80.0 °C. $^1H$ NMR (400 MHz, $CDCl_3$) δ 7.26 (d, *J* = 2.1 Hz, 1H), 7.22 – 7.16 (m, 1H), 7.08 (dd, *J* = 8.2, 2.2 Hz, 1H), 5.58 (s, 1H), 4.28 (s, 1H), 3.69 (s, 2H), 2.87 (d, *J* = 16.3 Hz, 1H), 2.75 (dd, *J* = 13.8, 6.5 Hz, 1H), 1.33 (s, 9H). $^{13}C$ NMR (101 MHz, $CDCl_3$) δ 176.6, 156.0, 134.7, 134.4, 133.5, 131.6, 129.6, 127.2, 80.3, 54.3, 50.8, 33.7, 28.3. HRMS (ESI): *m/z* $[M + Na]^+$ calcd for $C_{15}H_{19}Cl_2NO_4S$, 402.0308, found 402.0330.

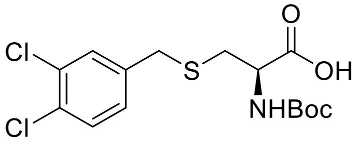


##### *N-(tert*-Butoxycarbonyl)-*S*-(3,4-dichlorobenzyl)-L-cysteine 19

L-cysteine (246 mg, 2.03 mmol, 1.0 equiv) was reacted with 1-(bromomethyl)- 3,4-dichlorobenzene (535 mg, 2.33 mmol, 1.1 equiv) following the general procedure to afford the titled compound as a white solid (500 mg, 81%). mp 80.0 °C. $^1H$ NMR (400 MHz, $CDCl_3$) δ 7.41 (s, 1H), 7.35 (d, $J$ = 8.2 Hz, 1H), 7.14 (dd, $J$ = 8.2, 2.1 Hz, 1H), 5.39 (s, 1H), 4.51 (s, 1H), 3.67 (s, 2H), 2.96 – 2.73 (m, 2H), 1.44 (s, 9H). $^{13}C$ NMR (101 MHz, $CDCl_3$) δ 175.6, 155.7, 138.2, 132.7, 131.4, 131.0, 130.6, 128.5, 80.8, 53.3, 35.7, 33.6, 28.5. HRMS (ESI): *m/z* $[M + Na]^+$ calcd for $C_{15}H_{19}Cl_2NO_4S$, 402.0308, found 402.0321.

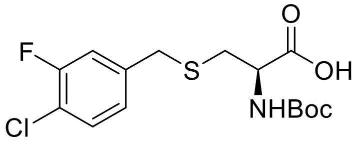


##### *N-(tert*-Butoxycarbonyl)-*S*-(4-chloro-3-fluorobenzyl)-L-cysteine 20

L-cysteine (212 mg, 1.76 mmol, 1.0 equiv) was reacted with 1-(bromomethyl)- 3-chloro-4-fluorobenzene (431 mg, 1.93 mmol, 1.1 equiv) following the general procedure to afford the titled compound as a yellow oil (272 mg, 43%). $^1H$ NMR (400 MHz, $CDCl_3$) δ 7.27 (m, 1H), 7.11 (d, $J$ = 9.8 Hz, 1H), 7.00 (d, $J$ = 8.2 Hz, 1H), 5.51 (s, 1H), 4.49 (s, 1H), 3.66 (s, 2H), 2.86 (dd, $J$ = 30.2, 9.3 Hz, 2H), 1.41 (s, 9H). $^{13}C$ NMR (101 MHz, $CDCl_3$) δ 176.0, 159.3, 156.8, 155.7, 139.0, 130.7, 125.5, 119.8 (d, $J$ = 17.7 Hz), 117.2 (d, $J$ = 22.4 Hz), 80.8, 53.5, 35.9, 33.7, 28.4. $^{19}F$ NMR (376 MHz, $CDCl_3$) δ -115.44 (S, 1F). HRMS (ESI): *m/z* $[M + Na]^+$ calcd for $C_{16}H_{20}F_3NO_5S$, 418.0911, found 418.0939.

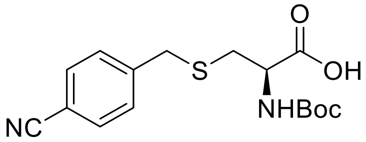


##### *N-(tert*-Butoxycarbonyl)-*S*-(4-cyanobenzyl)-L-cysteine 21

L-cysteine (245 mg, 2.02 mmol, 1.0 equiv) was reacted with 4-(bromomethyl)benzonitrile (396 mg, 2.02 mmol, 1.0 equiv) following the general procedure to afford the titled compound as a yellow oil (464 mg, 68%). $^1H$ NMR (400 MHz, $CDCl_3$) δ 7.58 (d, $J$ = 7.9 Hz, 2H), 7.40 (d, $J$ = 7.9 Hz, 2H), 5.49 (s, 1H), 4.37 (s, 1H), 3.73 (s, 2H), 2.94 – 2.68 (m,

2H), 1.41 (s, 9H). $^{13}C$ NMR (101 MHz, $CDCl_3$) δ 176.2, 156.0, 143.6, 132.5, 129.9, 118.8, 111.2, 80.8, 53.9, 36.3, 33.6, 28.5. HRMS (ESI): *m/z* $[M + Na]^+$ calcd for $C_{16}H_{20}N_2O_4S$, 359.1041, found 359.1031.

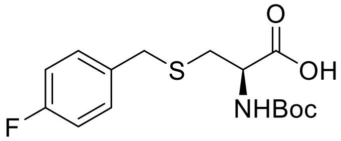


##### *N-(tert*-Butoxycarbonyl)-*S*-(4-fluorobenzyl)-L-cysteine 22

L-cysteine (250 mg, 2.06 mmol, 1.0 equiv) was reacted with 1-(bromomethyl)-4-fluorobenzene (390 mg, 2.06 mmol, 1.0 equiv) following the general procedure to afford the titled compound as a yellow oil (393 mg, 58%). $^1H$ NMR (400 MHz, $CDCl_3$) δ 7.25 (dd, $J$ = 8.5, 5.5 Hz, 2H), 6.96 (t, $J$ = 8.5 Hz, 2H), 5.41 (s, 1H), 4.49 (s, 1H), 3.68 (s, 2H), 2.97 – 2.72 (m, 2H), 1.43 (s, 9H). $^{13}C$ NMR (101 MHz, CDCl3) δ 176.0, 163.3, 160.8, 155.7, 133.6, 130.7 (d, $J$ = 8.1 Hz), 115.6 (d, $J$ = 21.5 Hz), 80.7, 53.4, 36.0, 33.5, 28.4. $^{19}F$ NMR (376 MHz, MeOD) δ -116.22 (tt, $J$ = 9.3, 5.4 Hz, 1F). HRMS (ESI): *m/z* $[M + Na]^+$ calcd for $C_{15}H_{20}FNO_4S$, 352.0994, found 352.1015.

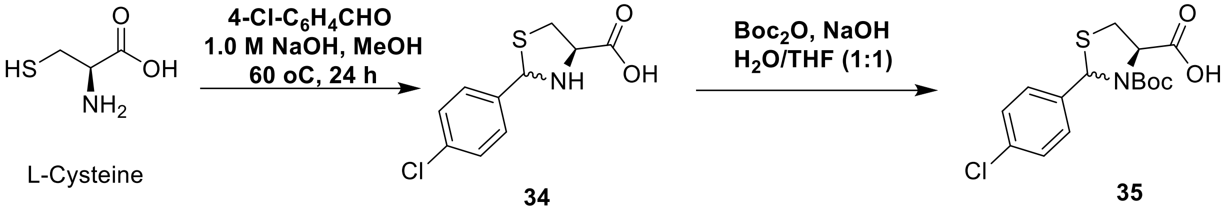


##### 2-(4-Chlorophenyl)thiazolidine-4-carboxylic acid 34 & 3-(*tert*-butoxycarbonyl)-2-(4-chlorophenyl)thiazolidine-4-carboxylic acid 35

Acids **34** and **35** were prepared following a reported procedure and obtained as an off-white solid (86% of two steps). Spectroscopic data were consistent with those reported in the literature.[1]

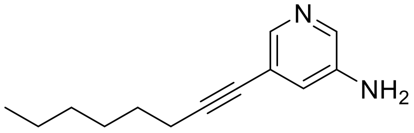


##### 5-(Oct-1-yn-1-yl)pyridin-3-amine 37

Amine **37** was prepared following a reported procedure and obtained as an off-white solid (86% of two steps). Spectroscopic data were consistent with those reported in the literature.[2]

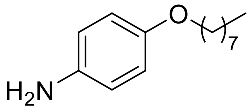


**4-(Octyloxy)aniline 38**

Amine **38** was prepared following a reported procedure and obtained as an off-white solid (98%). Spectroscopic data were consistent with those reported in the literature.[3]

#### 3. Quantitative structure‐activity relationship (QSAR) study

All computational work was performed with scikit-learn 1.7.2 (PLS and MLR analysis). Structures were built from the SMILES strings using RDKit (version 2026.09.2). Analogs with MIC values above the highest concentration tested (>128 µg/mL) were excluded as a defined pMIC cannot be assigned. Each structure was subjected to energy minimization to a gradient tolerance of 0.01 kcal/mol Å using the MMFF94s force field. Partial charges were calculated and a conformational search of each energy-minimized structure was carried out to build 3D models of every compound, generating 300 trial conformers per molecule with the ETKDGv3 distance-geometry method. The RMSD tolerance was set to 0.5 Å, so that conformers differing by less than this were treated as duplicates.

The most stable conformer of each structure was selected and saved into a database to calculate the molecular descriptors. Mordred (version 2.0.7) and RDKit were used to calculate 2061 descriptors for each molecule, including both 2D and 3D parameters. The eigenvalue-based descriptors were computed with an in-house implementation, following the graph-distance formulation of Burden and of Pearlman and Smith. A square atom-pair matrix was constructed in which each off-diagonal element is the reciprocal square root of the number of bonds separating the two atoms, and each diagonal element is that atom’s Wildman–Crippen contribution to either the octanol/water partition coefficient or molar refractivity. The eigenvalues were sorted in ascending order, and the value one third of the way up the list was taken as GDE_SLOGP_1 and two thirds of the way up as GDE_SMR_2. Regression analysis was performed using pMIC as dependent variable and the calculated 2D and 3D descriptors as predictor variables. Initially, descriptor filtration was carried out by removing low-variance descriptors that provided no additional information to the model, leaving 1482 descriptors. A refined set of descriptors was then selected by ranking each descriptor two ways: by its straight-line correlation with pMIC, and by its contingency coefficient, which divides both the descriptor and the activity into low, medium and high thirds and measures how strongly the two sort together. The top 40 parameters were retained for further analysis. These descriptors were subsequently filtered through iterative partial least squares (PLS) analyses, discarding the least influential descriptor at each round, with a focus on those exhibiting the highest linear correlation values. The final QSAR model was then derived by multiple linear regression (MLR, ordinary least squares), using descriptors selected for individual correlation with pMIC ($|r| = 0.47–0.79$) and low intercorrelation (maximum pairwise $|r| = 0.49$; variance inflation factors 1.11–1.46). The model was validated with the leave-one-out (LOO) method (Table S4, Figure S1).

pMIC = 20.33474 + 8.41738(GDE_SLOGP_1) + 2.48992(GDE_SMR_2) − 20.41631(Petitjean)

$n = 19$, RMSE = 0.20, $R^2 = 0.89$, $Q^2 = 0.75$, $F(3,15) = 39.2$; $R^2$pred = 0.86, RMSEpred = 0.25 (test set, $n = 3$)

Model robustness was further assessed by response permutation (y-randomization). The pMIC values were randomly permuted 1000 times. The randomised models gave mean $R^2 = 0.17$ and mean $Q^2 = -0.47$, with no permutation reaching the $R^2$ or $Q^2$ of the true model ($p < 0.001$).

**Table S4:** The molecular descriptor values, experimental and predicted pMIC of the anticryptococcal activities of the studied compounds.

| ID | GDE_SLOGP_1 | GDE_SMR_2 | Petitjean | pMIC (exp) | pMIC (pred) |
|---|---|---|---|---|---|
| 1 | −0.8002 | 0.2301 | 0.4762 | 4.71 | 4.45 |
| 3 | −0.8192 | 0.1799 | 0.5000 | 4.09 | 3.68 |
| 4[a] | −0.8192 | 0.1799 | 0.4783 | 3.53 | 4.12 |
| 5[b] | −0.8192 | 0.1799 | 0.5000 | 4.08 | 3.68 |
| 6 | −0.8192 | 0.1799 | 0.5000 | 3.47 | 3.68 |
| 7 | −0.8057 | 0.1857 | 0.4667 | 4.65 | 4.49 |
| 8[a] | −0.8192 | 0.1799 | 0.4667 | 3.70 | 4.36 |
| 9[b] | −0.8192 | 0.2429 | 0.4667 | 4.67 | 4.52 |
| 10[b] | −0.8131 | 0.1801 | 0.4667 | 4.39 | 4.41 |
| 11 | −0.7704 | 0.2814 | 0.4667 | 4.97 | 5.02 |
| 12 | −0.6831 | 0.1799 | 0.4667 | 5.34 | 5.51 |
| 13 | −0.8192 | 0.1712 | 0.5000 | 3.45 | 3.66 |
| 14 | −0.8192 | 0.1799 | 0.5000 | 3.71 | 3.68 |

| | | | | | |
|---|---|---|---|---|---|
| 15 | −0.7878 | 0.1864 | 0.4706 | 4.91 | 4.56 |
| 23 | −0.8057 | 0.1799 | 0.5000 | 3.78 | 3.79 |
| 24 | −0.8192 | 0.1799 | 0.4706 | 4.16 | 4.28 |
| 25 | −0.7723 | 0.2521 | 0.4667 | 4.69 | 4.93 |
| 26[a] | −0.7711 | 0.2549 | 0.4667 | 4.40 | 4.95 |
| 27 | −0.8126 | 0.1801 | 0.4667 | 4.35 | 4.42 |
| 28 | −0.8192 | 0.1799 | 0.4706 | 4.44 | 4.28 |
| 29 | −0.7712 | 0.2486 | 0.4667 | 4.67 | 4.93 |
| 30 | −0.8192 | 0.1801 | 0.5000 | 3.48 | 3.68 |
| 31 | −0.7705 | 0.2372 | 0.4667 | 5.01 | 4.91 |
| 32[a] | −0.8192 | 0.2371 | 0.5000 | 4.72 | 3.82 |
| 33 | −0.6934 | 0.3437 | 0.5000 | 5.36 | 5.15 |
| 36 | −0.8192 | 0.2970 | 0.5000 | 3.82 | 3.97 |

[a] not used in model construction. [b] chosen as test set.

#### 4. Drug interaction studies

**Checkerboard assays.** Potential drug interactions between compound **11** and approved antifungals were assessed using checkerboard assays with amphotericin B (AmB), flucytosine (5-FC), and fluconazole (FLU). Overnight *C. neoformans* KN99 cultures in YPD were washed and diluted to $2.5 \times 10^3$ cells/mL in drug testing medium. Aliquots of 100 μL of diluted cells were added to 96-well U-bottom plates containing twofold serial dilutions of compound **11** combined with twofold serial dilutions of each antifungal. Plates were incubated for 48 h at 37 °C, after which $OD_{600}$ was measured. The fractional inhibitory concentration index (FICI) was calculated as FIC(A) + FIC(B), where FIC(A) = MIC of drug A in combination ÷ MIC of drug A alone, and likewise for drug B. Interactions were defined as synergistic (FICI ≤ 0.5), additive (0.5 < FICI ≤ 1.0), indifferent (1.0 < FICI < 2.0), or antagonistic (FICI ≥ 2.0).

**Table S5.** Drug interactions between compound **11** and first-line antifungals against *C. neoformans* KN99.[a]

| Combination | Drug | MIC alone (μg/mL) | MIC in combination (μg/mL) | FIC | FICI | Interpretation |
|---|---|---|---|---|---|---|
| **11** + AmB | Compound **11** | 4 | 2 | 0.5 | 1.5 | Indifferent |
| | Amphotericin B | 0.5 | 0.5 | 1.0 | | |
| **11** + FLU | Compound **11** | 4 | 2 | 0.5 | 1.5 | Indifferent |
| | Fluconazole | 1 | 1 | 1.0 | | |

| | | | | | | |
|---|---|---|---|---|---|---|
| **11** + 5-FC | Compound **11** | 4 | 2 | 0.5 | 1.5 | Indifferent |
| | Flucytosine | 1 | 1 | 1.0 | | |

[a] AMB, amphotericin B; FLU, fluconazole; 5-FC, flucytosine; FIC, fractional inhibitory concentration; FICI, FIC index. Values are from three independent experiments. FICI values between 1.0 and 2.0 indicate indifference — neither synergy nor antagonism.

#### 5. Mitochondrial toxicity assessment

The effect of compound **11** on mammalian mitochondrial respiratory complex activity was determined in permeabilized HepG2 cells by Cyprotex (Evotec, UK). Oxygen consumption rate was measured on an Agilent Seahorse XFe96 analyzer immediately after compound injection (0 h exposure) in cells permeabilized in buffer containing pyruvate, malate, and ADP to drive electron entry through complex I. Succinate plus rotenone and then ascorbate/TMPD plus antimycin A were added in sequence to direct electron entry through complex II and complex IV, respectively. Compound **11** was tested at seven concentrations from 0.05 to 50 µM (n = 3) and the complex I inhibitor rotenone was run as a positive control at six concentrations from 0.0003 to 0.1 µM (n = 1). Responses are expressed as a ratio of vehicle control; the minimum effective concentration (MEC) was defined as the lowest concentration significantly crossing the vehicle-control threshold, and $AC_{50}$ as the concentration producing 50% of the maximal effect.

**Table S6.** Effect of compound **11** on mitochondrial respiratory complex activity in permeabilized HepG2 cells.[a]

| Compound | Concentrations tested (µM) | Complex I–driven respiration (pyruvate/malate) | Complex II–driven respiration (succinate + rotenone) | Complex IV–driven respiration (ascorbate/TMPD + antimycin A) |
|---|---|---|---|---|
| Compound **11** | 0.05–50 (7 concentrations, n = 3) | NR | NR | NR |
| Rotenone (control) | 0.0003–0.1 (6 concentrations, n = 1) | ↓ MEC 0.43 nM; $AC_{50}$ 4.0 nM (74% maximum inhibition) | NR | ↓ MEC 61 nM; $AC_{50}$ > 100 nM[b] (34% maximum inhibition) |

[a] MEC, minimum effective concentration that significantly crosses the vehicle-control threshold; $AC_{50}$, concentration producing 50% of the maximal effect; ↓, decrease in OCR; NR, no significant response at any concentration tested. [b] $AC_{50}$ estimated above the highest concentration tested. Compound **11** did not change oxygen consumption through complex I, II, or IV at any concentration up to 50 µM.

#### 6. RNA sequencing supplementary data

**Table S7.** Complete list of the 471 protein-coding genes significantly up-regulated at both the fungistatic (4 µg/mL) and fungicidal (8 µg/mL) concentrations of compound **11** relative to vehicle

(FDR < 0.05, $|\log_2$ fold change$| \geq 1$ at both concentrations). Columns: gene identifier, predicted product, $\log_2$ fold change and FDR at each concentration, mean $\log_2$ fold change.

#### Culture treatment and library preparation

*Cryptococcus neoformans* H99 was grown overnight in YPD at 30 °C, washed three times with PBS, and counted. Flasks containing 10 mL of drug-testing medium were inoculated at $1 \times 10^6$ cells/mL and incubated at 37 °C for 2 h before compound addition. Cultures were exposed for 1 h to vehicle (1% DMSO), fluconazole (2 µg/mL), amphotericin B (1 µg/mL), or compound **11** (4 or 8 µg/mL), with four independent biological replicates per condition (20 samples). The 2-h preincubation reduced transient effects of the temperature shift on ribosomal gene transcription. Cells were lysed in TRIzol by bead beating with 750 µL of 0.5-mm silica–zirconia beads for 3 min (Mini-Beadbeater; BioSpec). RNA was purified according to the manufacturer’s protocol and treated with the TURBO DNA-free Kit. Plasmidsaurus generated forward-stranded 3′-end counting libraries using poly(dT)VN primers, unique molecular identifiers (UMIs), tagmentation, amplification, and dual indexing. Libraries were sequenced on an Illumina NovaSeq X Plus (approximately 90 bases for the mRNA read; 18.5–20.3 million reads per sample).

#### Read processing and gene quantification

Reads were demultiplexed with BCL Convert and fqtk, trimmed using fastp v0.24.0;[4] minimum Phred score 15, minimum length 25 bp, poly-X and 3′ quality trimming), and assessed with FastQC v0.12.1. Reads were aligned with STAR v2.7.11b[5] to the *C. neoformans* H99 reference genome,[6] sorted with samtools v1.21,[7] and deduplicated using UMICollapse v1.1.0.[8] Overall mapping rates were 94.8–98.2%. Strand-specific gene counts were generated with featureCounts (subread v2.1.1),[9] counting exon and 3′-UTR features by gene_id with ≥10% read overlap, mapping quality ≥1, and fractional assignment of multi-mapping or overlapping reads. Library metrics were summarized with RustQC v0.2.1 and MultiQC v1.33,[10] including QualiMap and RSeQC metrics.[11,12]

#### Differential expression and principal components

Gene-level counts were analyzed separately for each treatment-versus-vehicle comparison using edgeR quasi-likelihood negative-binomial models.[13,14] Low-expression genes were removed with filterByExpr, libraries were normalized by the trimmed mean of M-values (TMM), and differential expression was tested using quasi-likelihood F-tests with Benjamini–Hochberg correction. Between 7,214 and 7,351 genes were tested per comparison. Genes were considered differentially expressed at FDR $< 0.05$; volcano plots additionally required |log2 fold change| $\geq 2$. For over-representation analyses, gene lists required FDR $< 0.05$ and |log2 fold change| $\geq 1$ for compound 11 and amphotericin B, but FDR $< 0.05$ alone for fluconazole because few genes exceeded the fold-change cutoff. Principal component analysis used gene-wise z-score-standardized log2(CPM + 1) values for 7,522 filtered genes across the five conditions (PC1, 50.7%; PC2, 24.4% of variance).

#### KEGG and GO enrichment

H99 KEGG pathway assignments (organism code cng) were retrieved through the KEGG REST API (October 2026).[15–17] After exclusion of two global maps and 13 non-fungal disease/signaling maps, 127 pathways remained. GO annotations were obtained from the UniProt H99 reference proteome (UP000010091),[18] mapped to current GO identifiers, and propagated through is_a and part_of ancestor relationships using GO.db v3.18.0;[19,20] 4,838 genes had at least one GO annotation. Upregulated and downregulated lists were analyzed separately by one-sided hypergeometric tests, using genes tested in each comparison and annotated to the relevant library as the background. Gene sets required 5–500 (KEGG) or 10–500 (GO) background genes; lists with fewer than 10 genes were not tested. Benjamini–Hochberg adjustment was applied within each comparison, direction, and library, following the convention used by clusterProfiler;[21] adjusted $P < 0.05$ indicated enrichment.

### 7. $^{1}H$, $^{13}C$, $^{19}F$ NMR spectra

#### 7.1 $^{1}H$, $^{13}C$, $^{19}F$ NMR spectra of starting materials

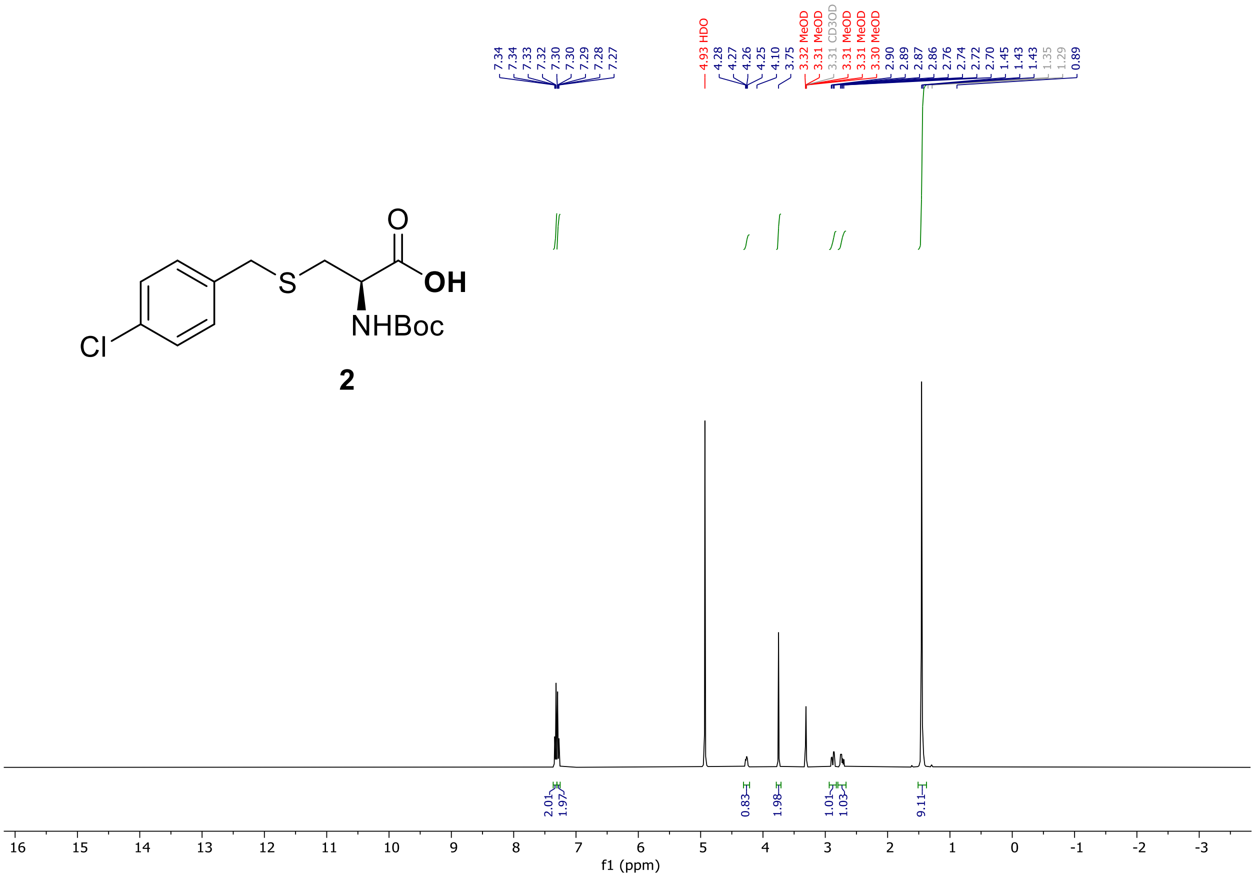

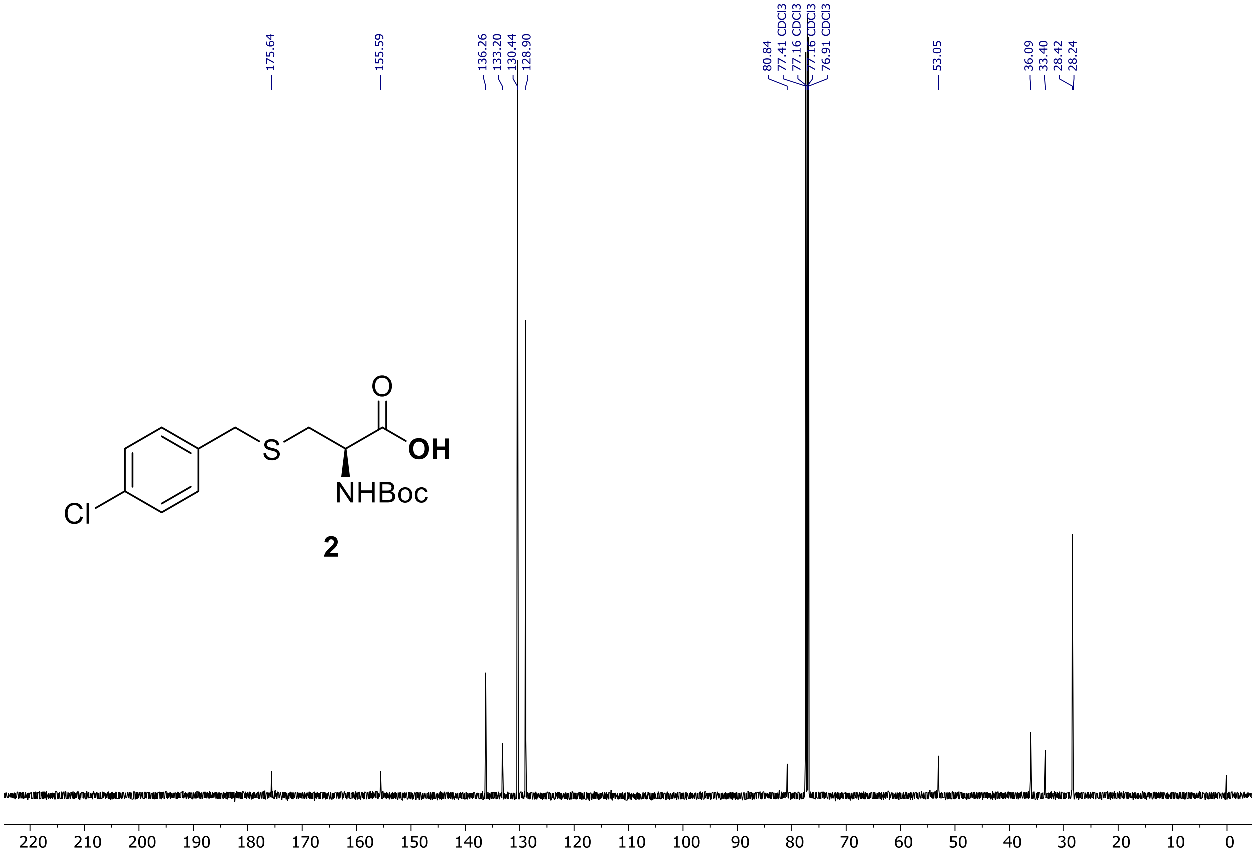


175.64
155.59
136.26
133.20
130.44
128.90
80.84
77.41 CDCl3
77.16 CDCl3
77.16 CDCl3
76.91 CDCl3
53.05
36.09
33.40
28.42
28.24
O
S
OH
NHBoc
Cl
2
220 210 200 190 180 170 160 150 140 130 120 110 100 90 80 70 60 50 40 30 20 10 0

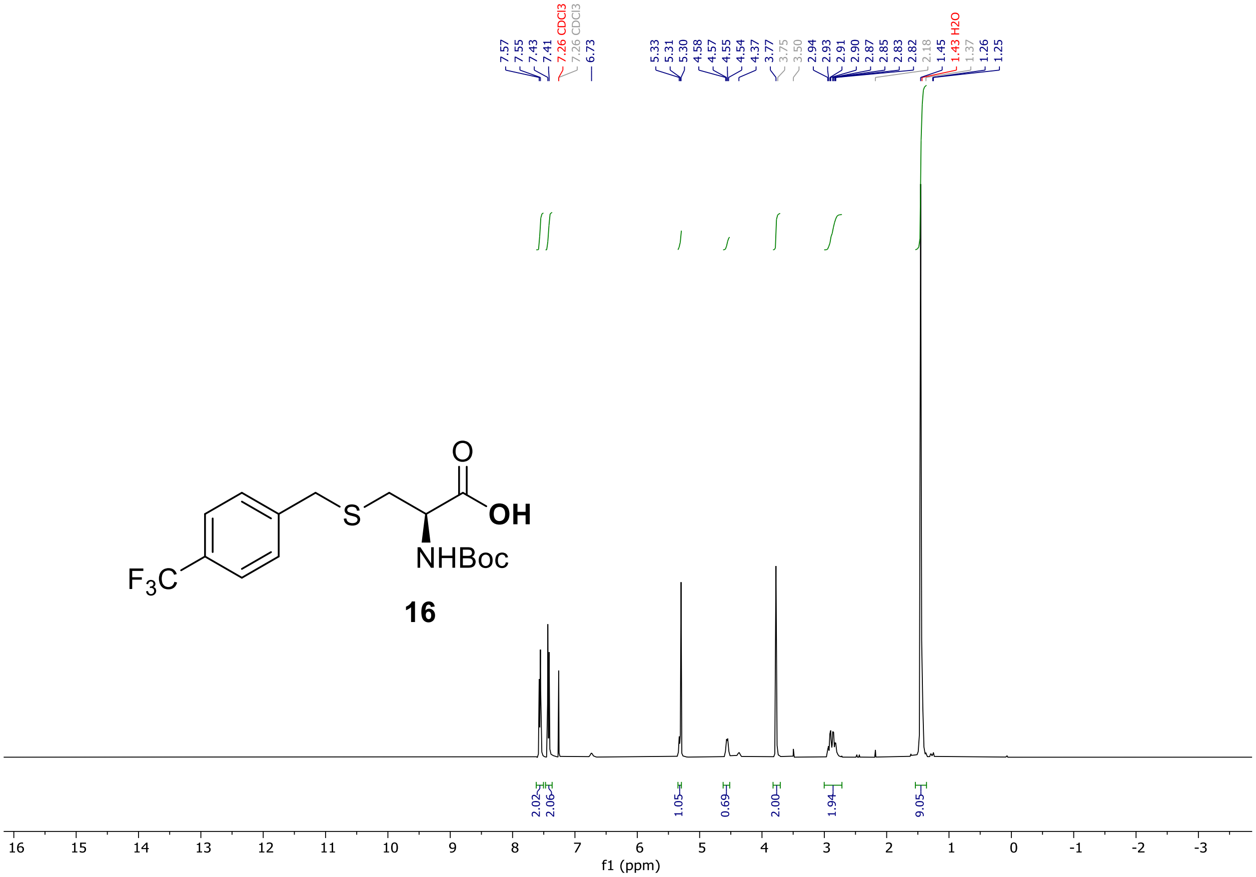

7.57
7.55
7.43
7.41
7.26 CDCl3
7.26 CDCl3
6.73
5.33
5.31
5.30
4.58
4.57
4.55
4.54
4.37
3.77
3.75
3.50
2.94
2.93
2.91
2.90
2.87
2.85
2.83
2.82
2.18
1.45
1.43 H2O
1.37
1.26
1.25
O
S
OH
NHBoc
$F_3C$
**16**
2.02
2.06
1.05
0.69
2.00
1.94
9.05
16 15 14 13 12 11 10 9 8 7 6 5 4 3 2 1 0 -1 -2 -3
f1 (ppm)

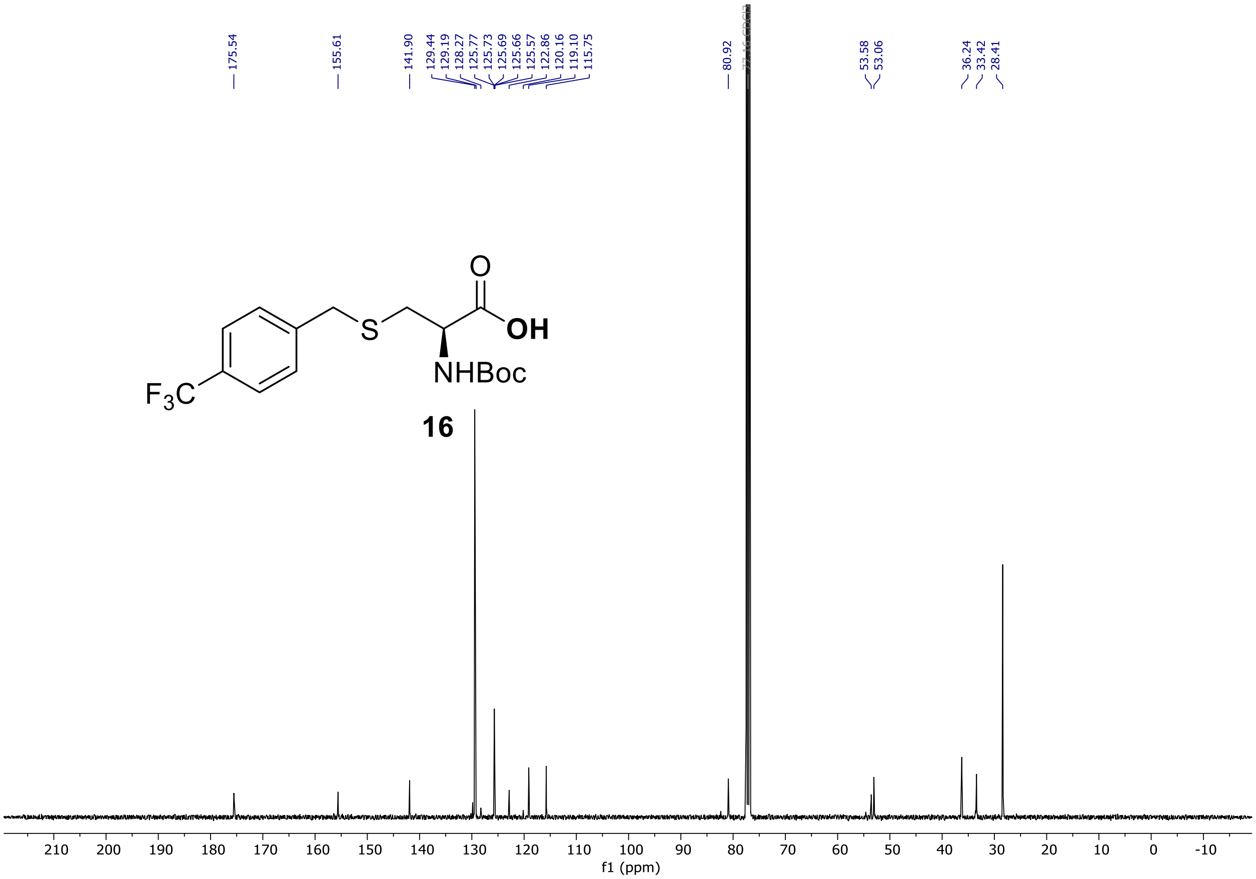

175.54
155.61
141.90
129.44
129.19
128.27
125.77
125.73
125.69
125.66
125.57
122.86
120.16
119.10
115.75
80.92
77.16 CDCl3
53.58
53.06
36.24
33.42
28.41
O
S
OH
NHBoc
$F_3C$
**16**
210 200 190 180 170 160 150 140 130 120 110 100 90 80 70 60 50 40 30 20 10 0 -10
f1 (ppm)

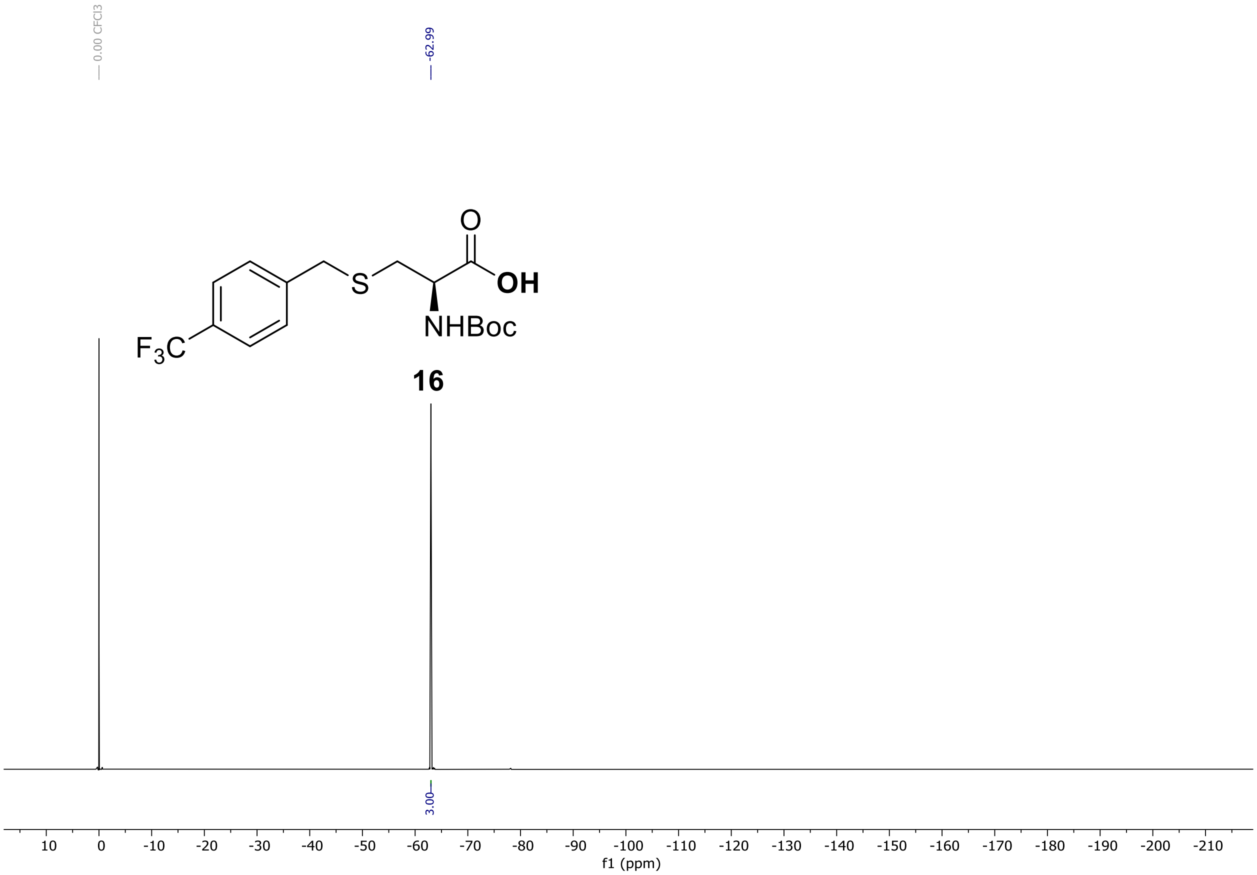

0.00 CFCl3
-62.99
O
S
OH
NHBoc
$F_3C$
16
3.00
10 0 -10 -20 -30 -40 -50 -60 -70 -80 -90 -100 -110 -120 -130 -140 -150 -160 -170 -180 -190 -200 -210
f1 (ppm)

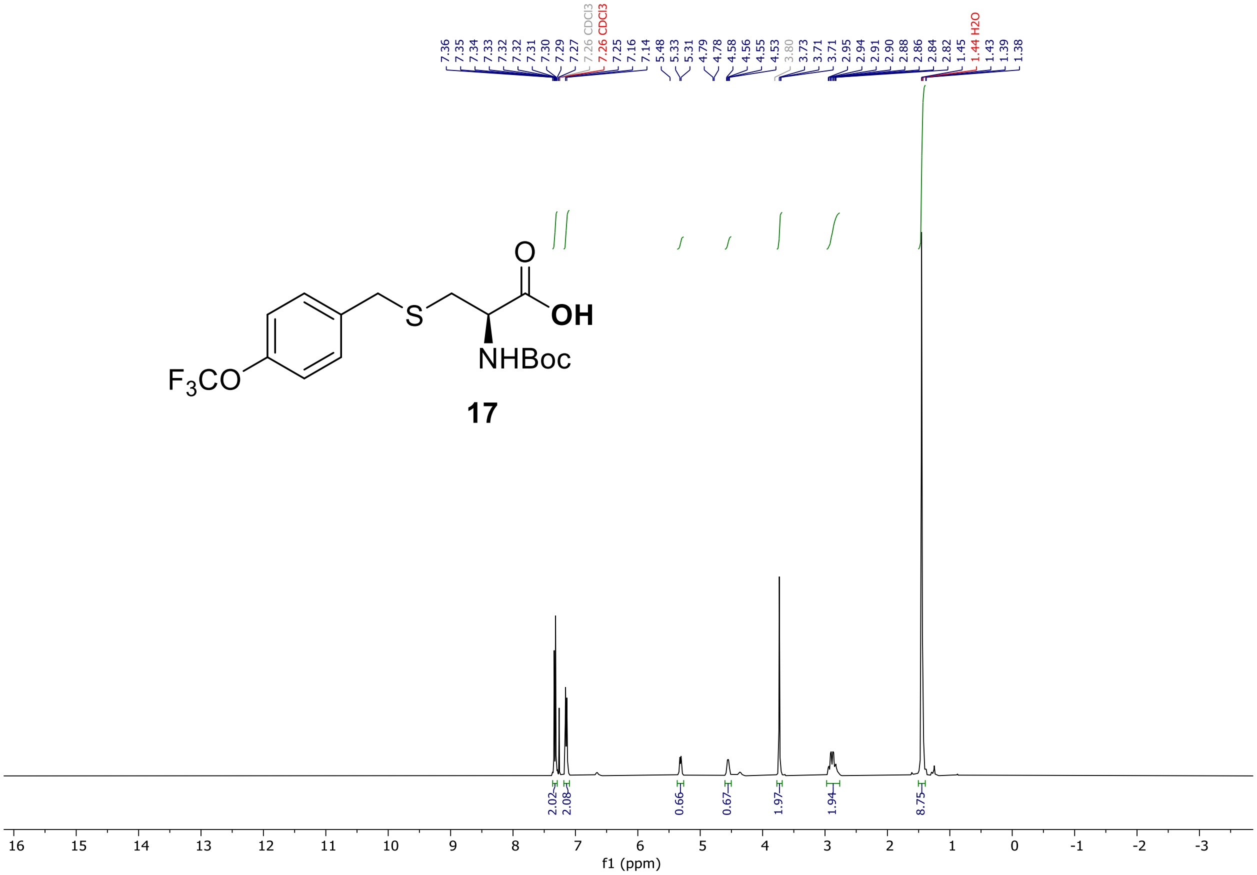

7.36
7.35
7.34
7.33
7.32
7.32
7.31
7.30
7.29
7.27
7.26 CDCl3
7.26 CDCl3
7.25
7.16
7.14
5.48
5.33
5.31
4.79
4.78
4.58
4.56
4.55
4.53
3.80
3.73
3.71
3.71
2.95
2.94
2.91
2.90
2.88
2.86
2.84
2.82
1.45
1.44 H2O
1.43
1.39
1.38
O
S
OH
NHBoc
$F_3CO$
17
2.02
2.08
0.66
0.67
1.97
1.94
8.75
16 15 14 13 12 11 10 9 8 7 6 5 4 3 2 1 0 -1 -2 -3
f1 (ppm)

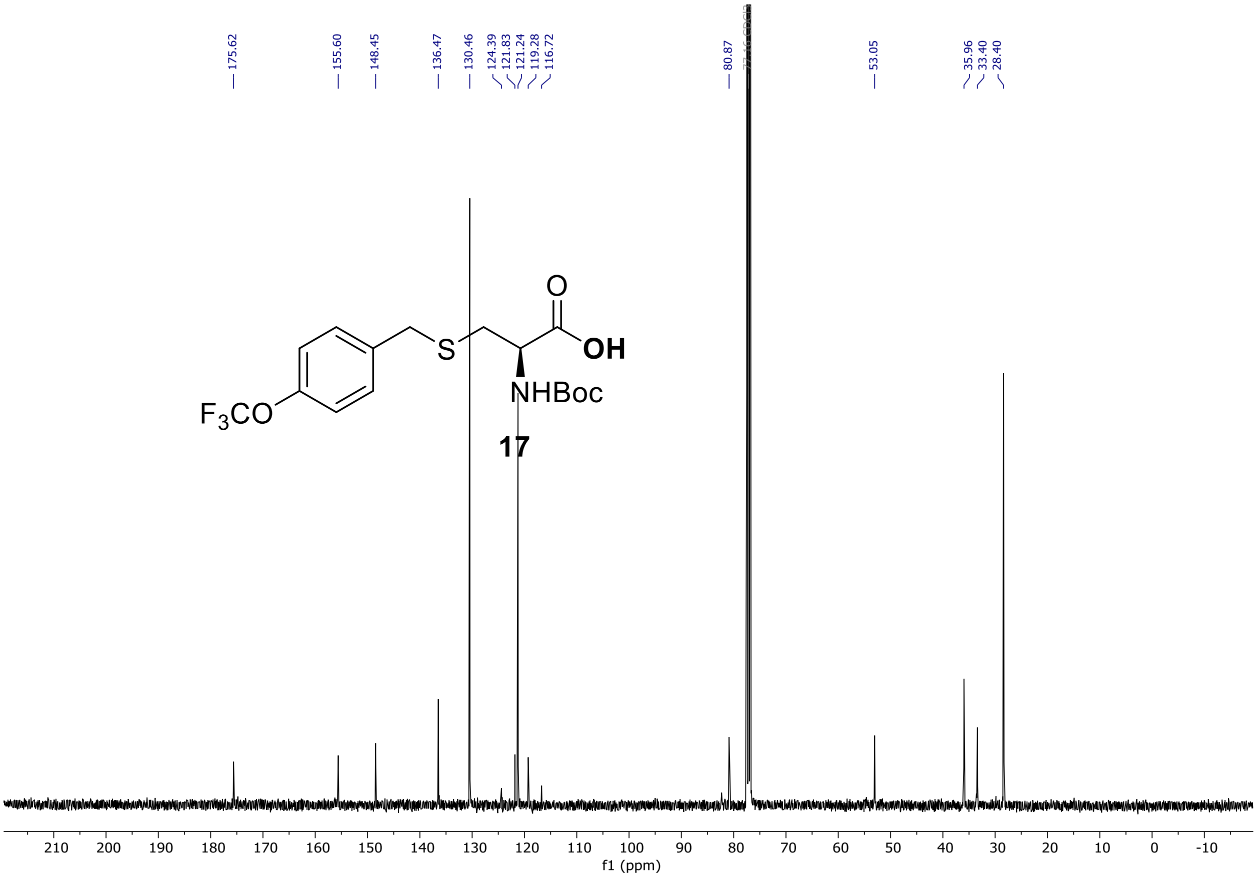

175.62
155.60
148.45
136.47
130.46
124.39
121.83
121.24
119.28
116.72
80.87
77.16 CDCl3
53.05
35.96
33.40
28.40
O
S
OH
NHBoc
$F_3CO$
17
210 200 190 180 170 160 150 140 130 120 110 100 90 80 70 60 50 40 30 20 10 0 -10
f1 (ppm)

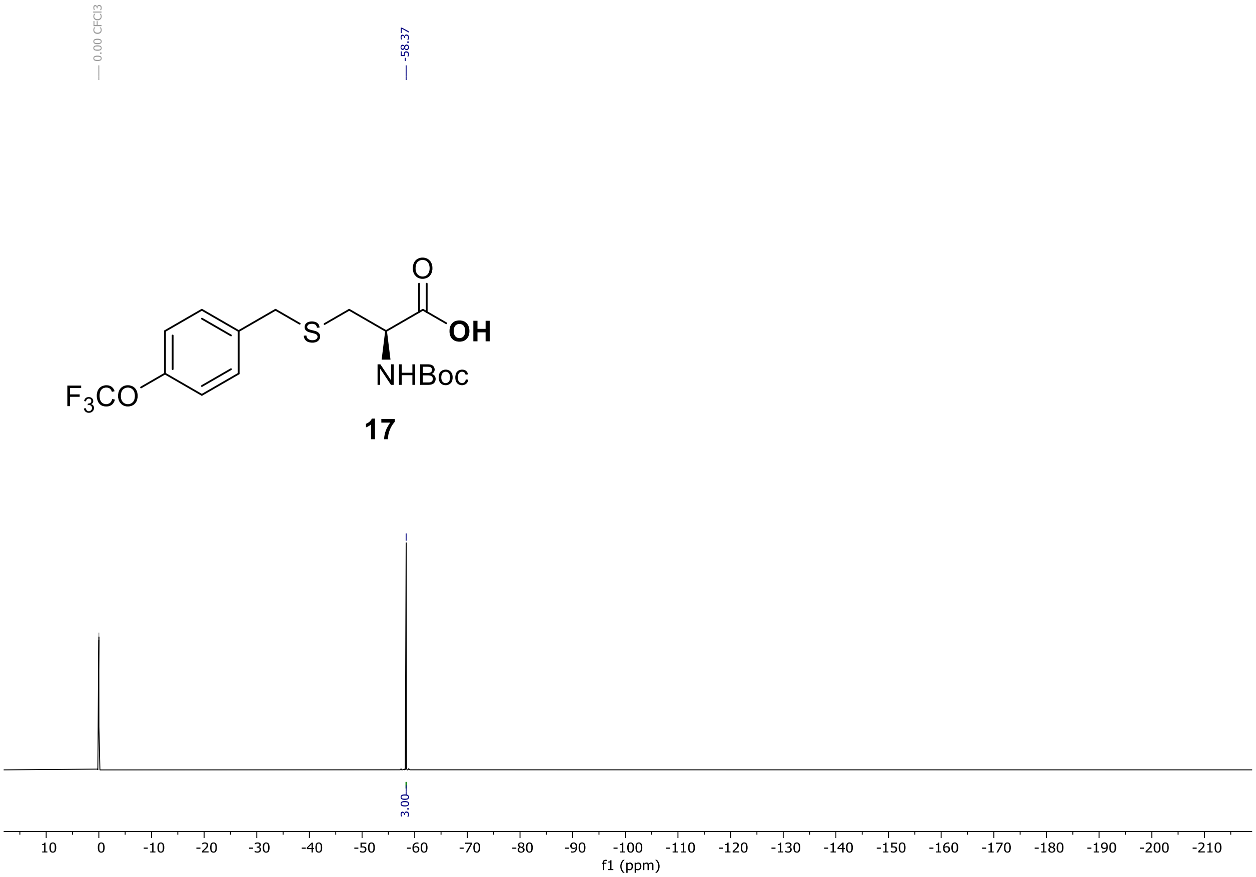

0.00 CFCl3
-58.37
F3CO
S
O
OH
NHBoc
17
3.00
10 0 -10 -20 -30 -40 -50 -60 -70 -80 -90 -100 -110 -120 -130 -140 -150 -160 -170 -180 -190 -200 -210
f1 (ppm)

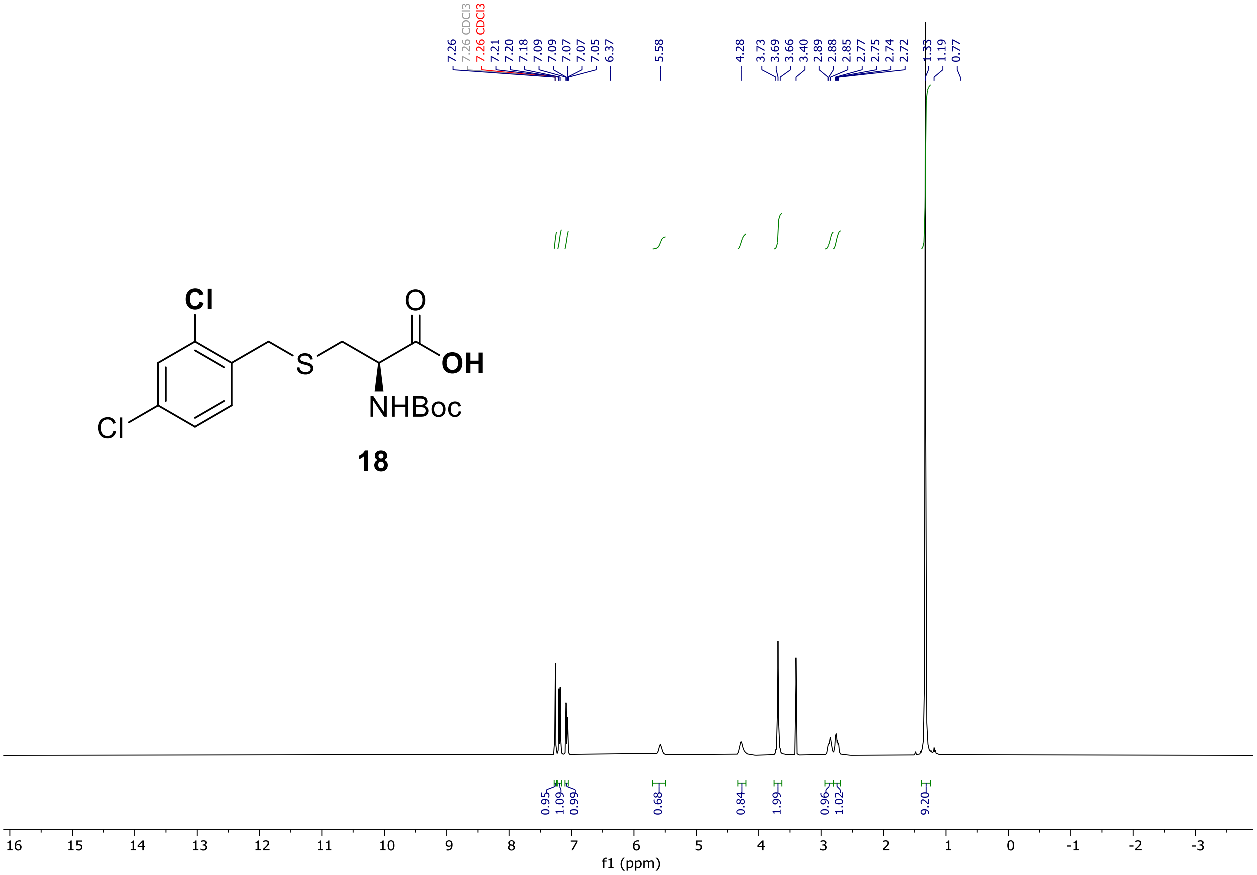

7.26
7.26 CDCl3
7.26 CDCl3
7.21
7.20
7.18
7.09
7.09
7.07
7.07
7.05
6.37
5.58
4.28
3.73
3.69
3.66
3.40
2.89
2.88
2.85
2.77
2.75
2.74
2.72
1.33
1.19
0.77
Cl
Cl
S
O
OH
NHBoc
18
0.95
1.09
0.99
0.68
0.84
1.99
0.96
1.02
9.20
16 15 14 13 12 11 10 9 8 7 6 5 4 3 2 1 0 -1 -2 -3
f1 (ppm)

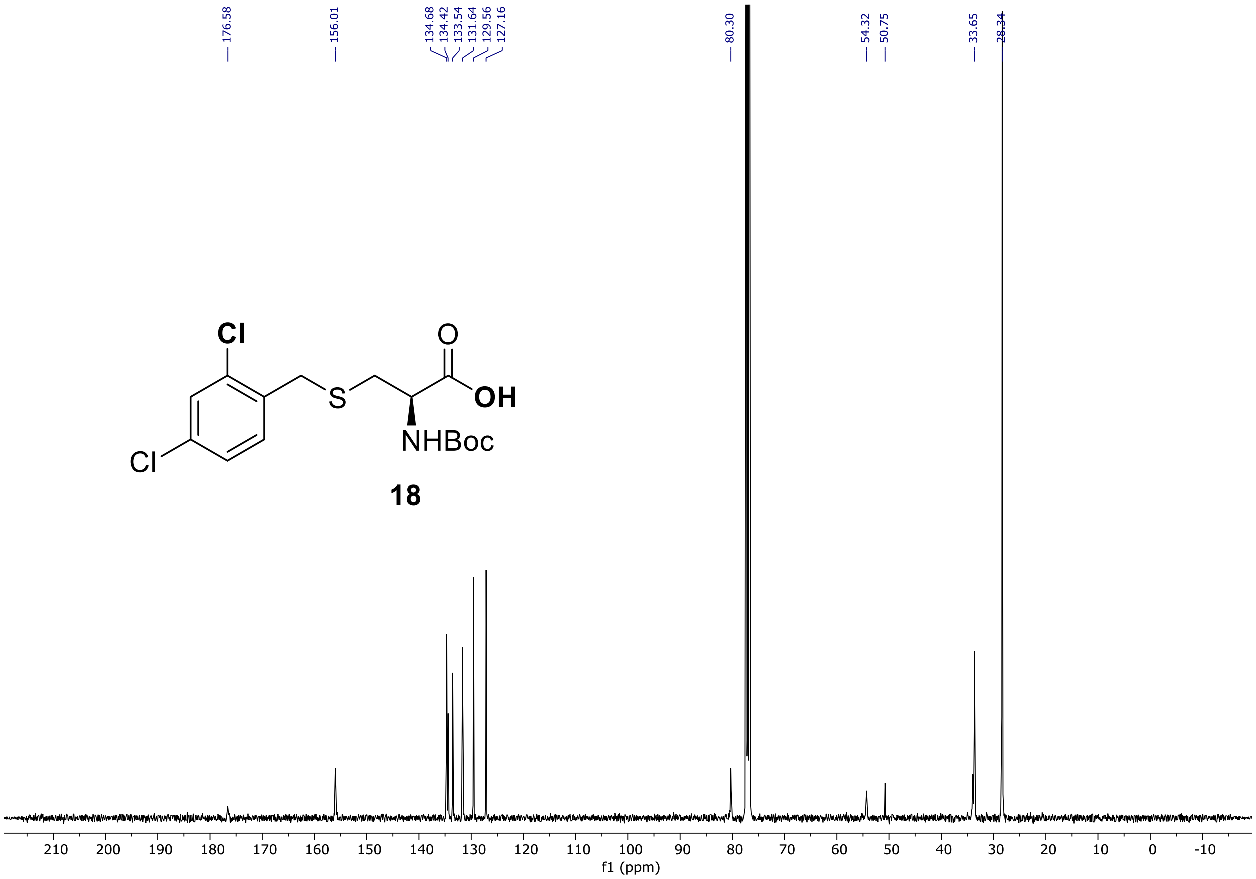

176.58
156.01
134.68
134.42
133.54
131.64
129.56
127.16
80.30
54.32
50.75
33.65
28.34
Cl
Cl
S
O
OH
NHBoc
18
210 200 190 180 170 160 150 140 130 120 110 100 90 80 70 60 50 40 30 20 10 0 -10
f1 (ppm)

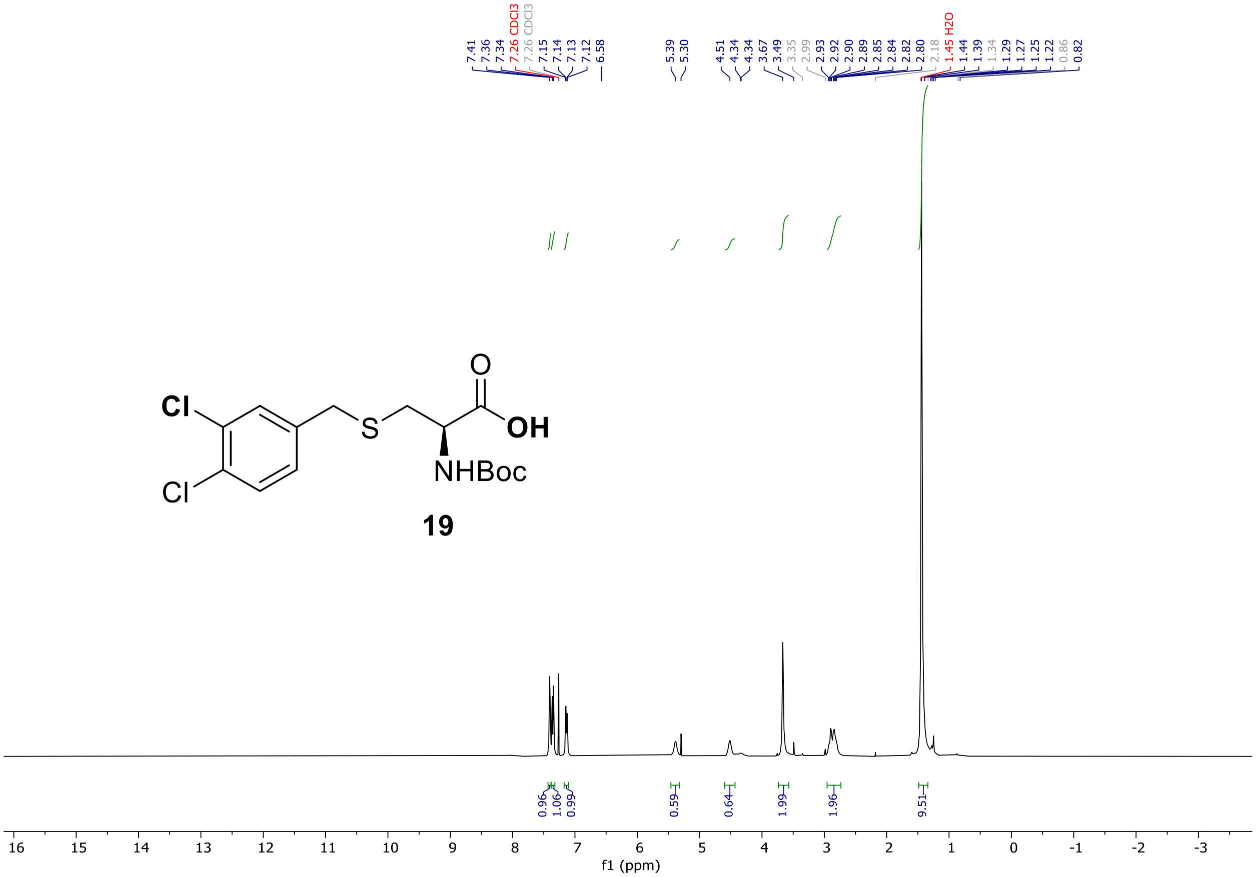

7.41
7.36
7.34
7.26 CDCl3
7.26 CDCl3
7.15
7.14
7.13
7.12
6.58
5.39
5.30
4.51
4.34
4.34
3.67
3.49
3.35
2.99
2.93
2.92
2.90
2.89
2.85
2.84
2.82
2.80
2.18
1.45 H2O
1.44
1.39
1.34
1.29
1.27
1.25
1.22
0.86
0.82
Cl
Cl
S
O
OH
NHBoc
19
0.96
1.06
0.99
0.59
0.64
1.99
1.96
9.51
16 15 14 13 12 11 10 9 8 7 6 5 4 3 2 1 0 -1 -2 -3
f1 (ppm)

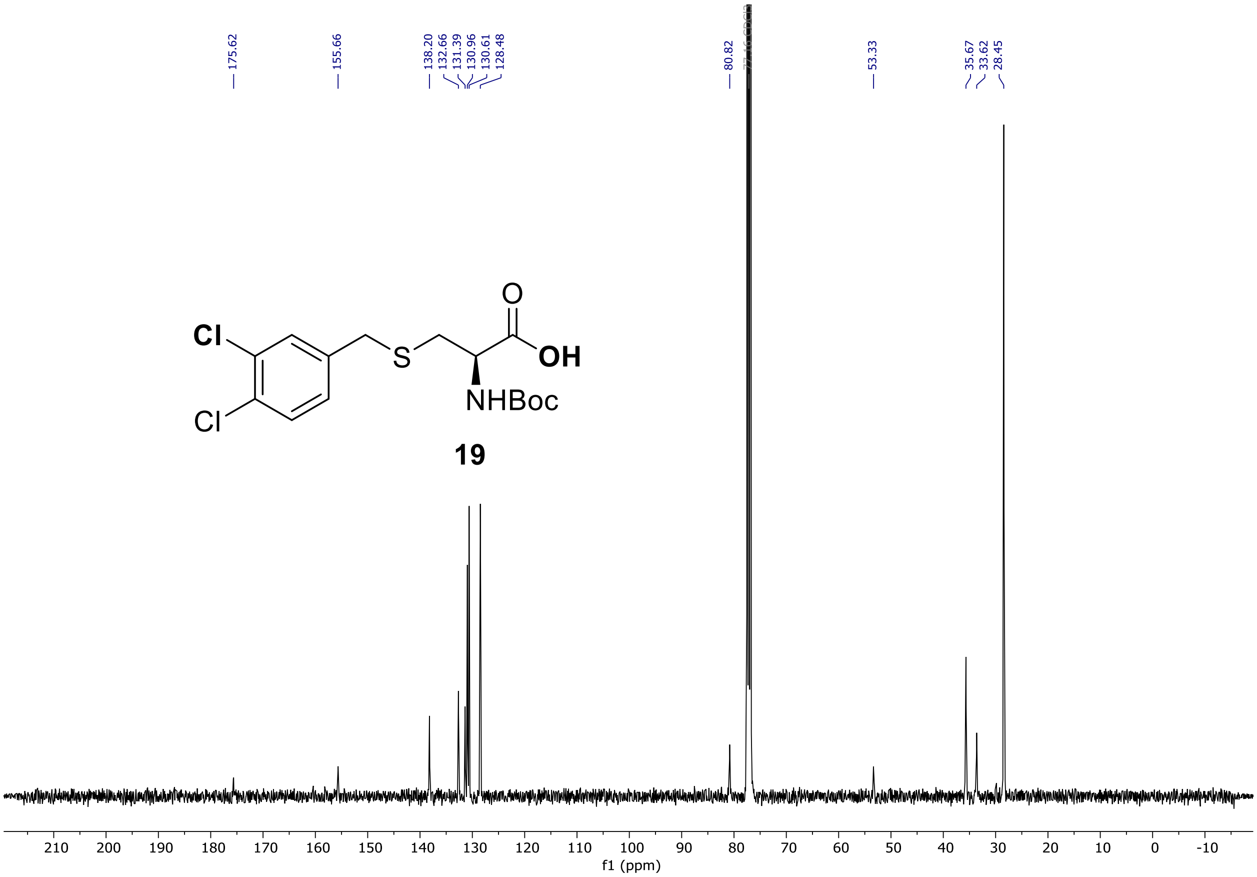

175.62
155.66
138.20
132.66
131.39
130.96
130.61
128.48
80.82
77.16 CDCl3
53.33
35.67
33.62
28.45
Cl
Cl
S
O
OH
NHBoc
19
210 200 190 180 170 160 150 140 130 120 110 100 90 80 70 60 50 40 30 20 10 0 -10
f1 (ppm)

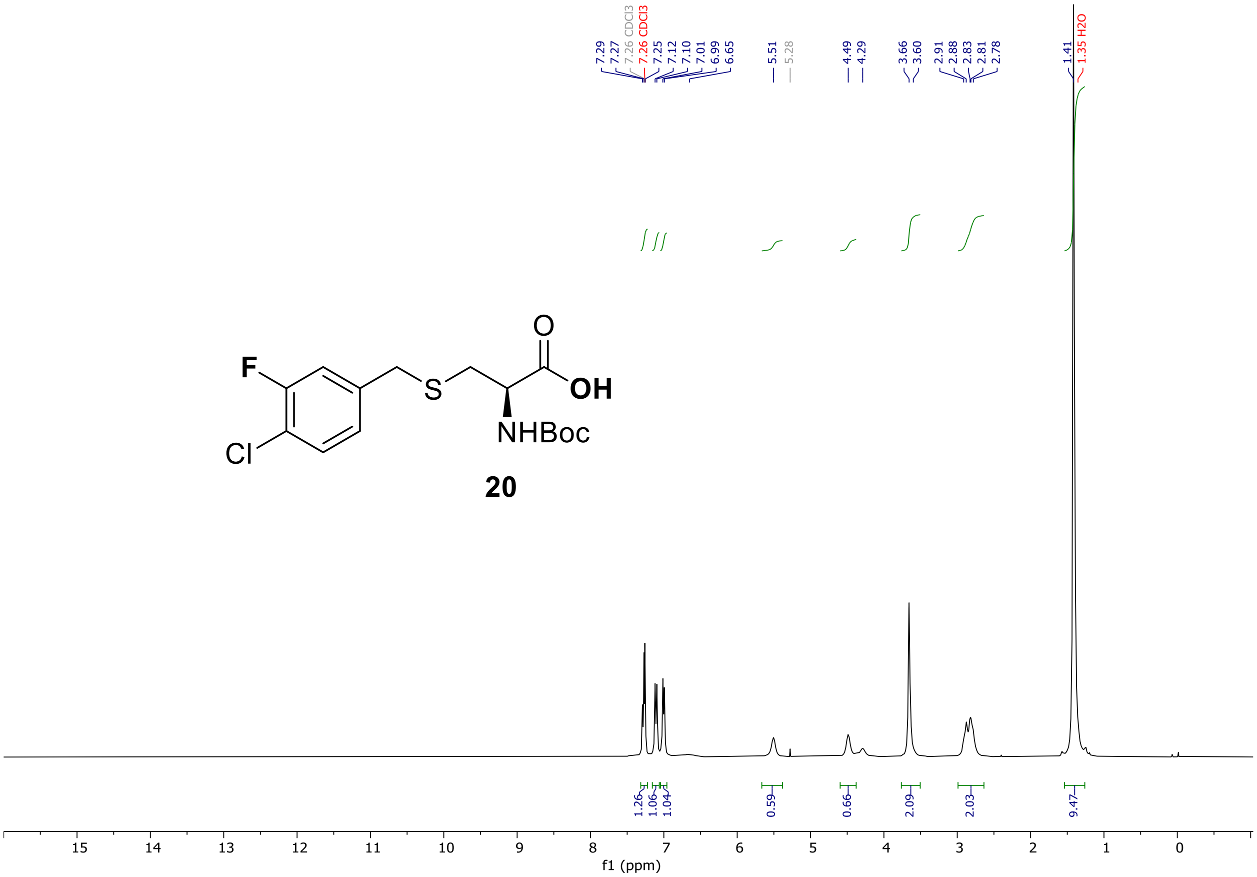

7.29
7.27
7.26 CDCl3
7.26 CDCl3
7.25
7.12
7.10
7.01
6.99
6.65
5.51
5.28
4.49
4.29
3.66
3.60
2.91
2.88
2.83
2.81
2.78
1.41
1.35 H2O
F
Cl
S
O
OH
NHBoc
20
1.26
1.06
1.04
0.59
0.66
2.09
2.03
9.47
15 14 13 12 11 10 9 8 7 6 5 4 3 2 1 0
f1 (ppm)

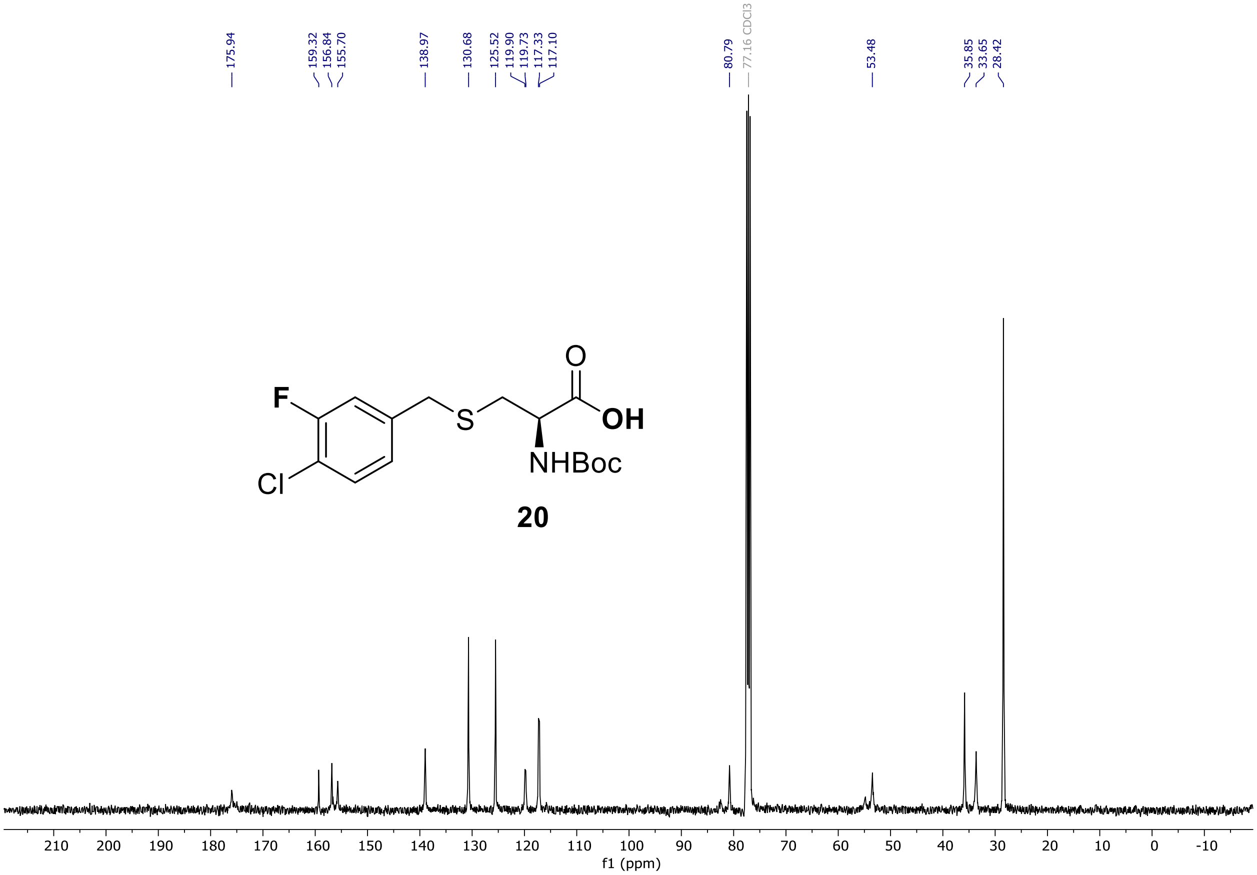

175.94
159.32
156.84
155.70
138.97
130.68
125.52
119.90
119.73
117.33
117.10
80.79
77.16 CDCl3
53.48
35.85
33.65
28.42
F
Cl
S
O
OH
NHBoc
20
210 200 190 180 170 160 150 140 130 120 110 100 90 80 70 60 50 40 30 20 10 0 -10
f1 (ppm)

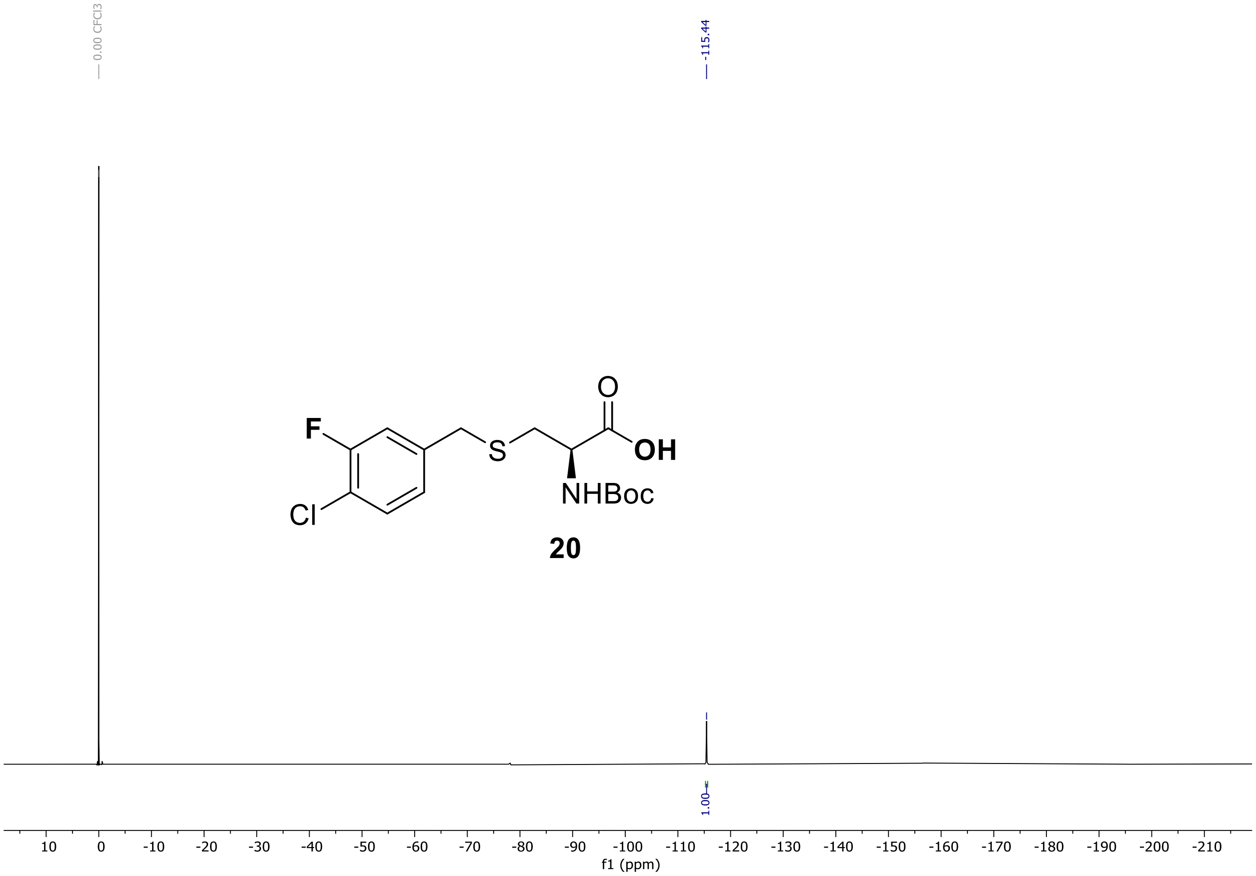

0.00 CFCl3
-115.44
F
Cl
S
O
OH
NHBoc
20
1.00
10 0 -10 -20 -30 -40 -50 -60 -70 -80 -90 -100 -110 -120 -130 -140 -150 -160 -170 -180 -190 -200 -210
f1 (ppm)

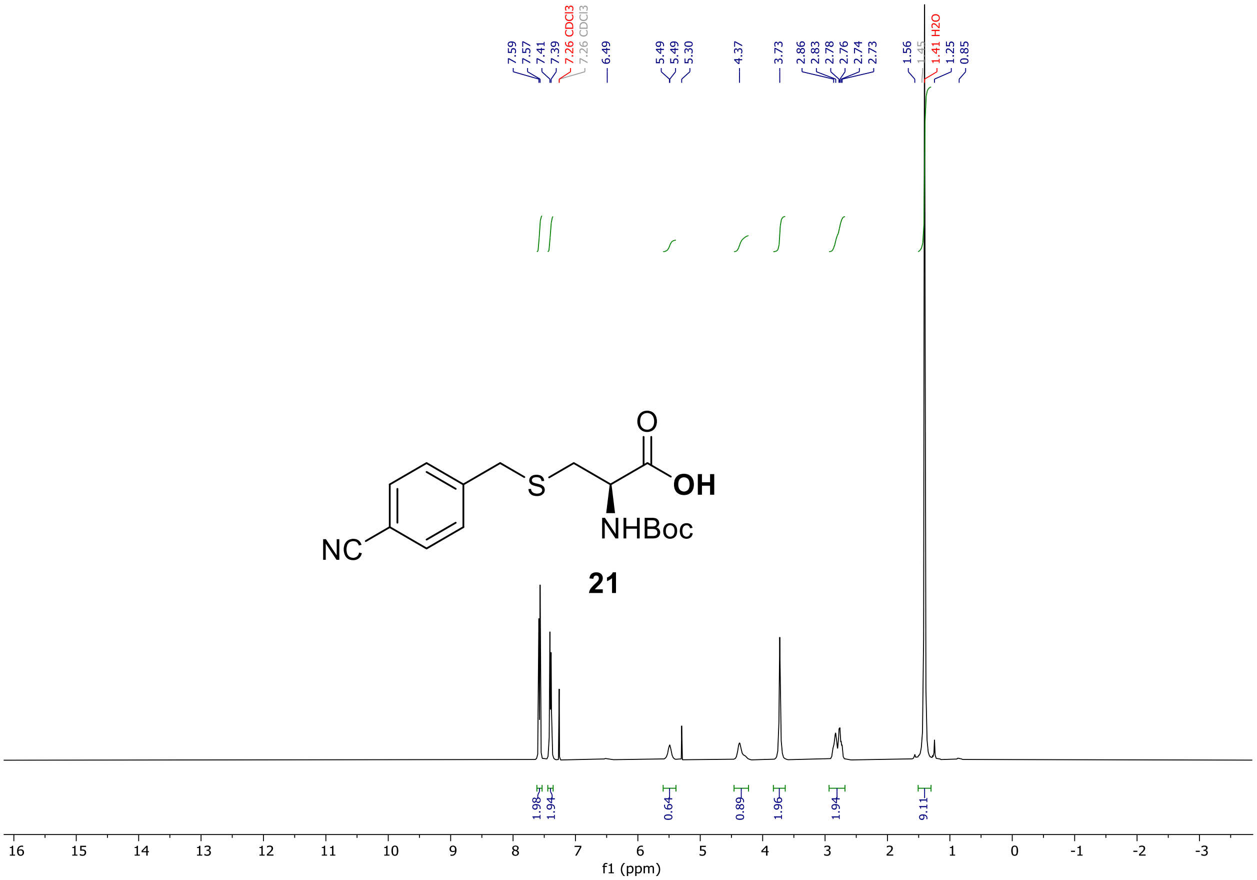

7.59
7.57
7.41
7.39
7.26 CDCl3
7.26 CDCl3
6.49
5.49
5.49
5.30
4.37
3.73
2.86
2.83
2.78
2.76
2.74
2.73
1.56
1.45
1.41 H2O
1.25
0.85
O
S
OH
NHBoc
NC
21
1.98
1.94
0.64
0.89
1.96
1.94
9.11
16 15 14 13 12 11 10 9 8 7 6 5 4 3 2 1 0 -1 -2 -3
f1 (ppm)

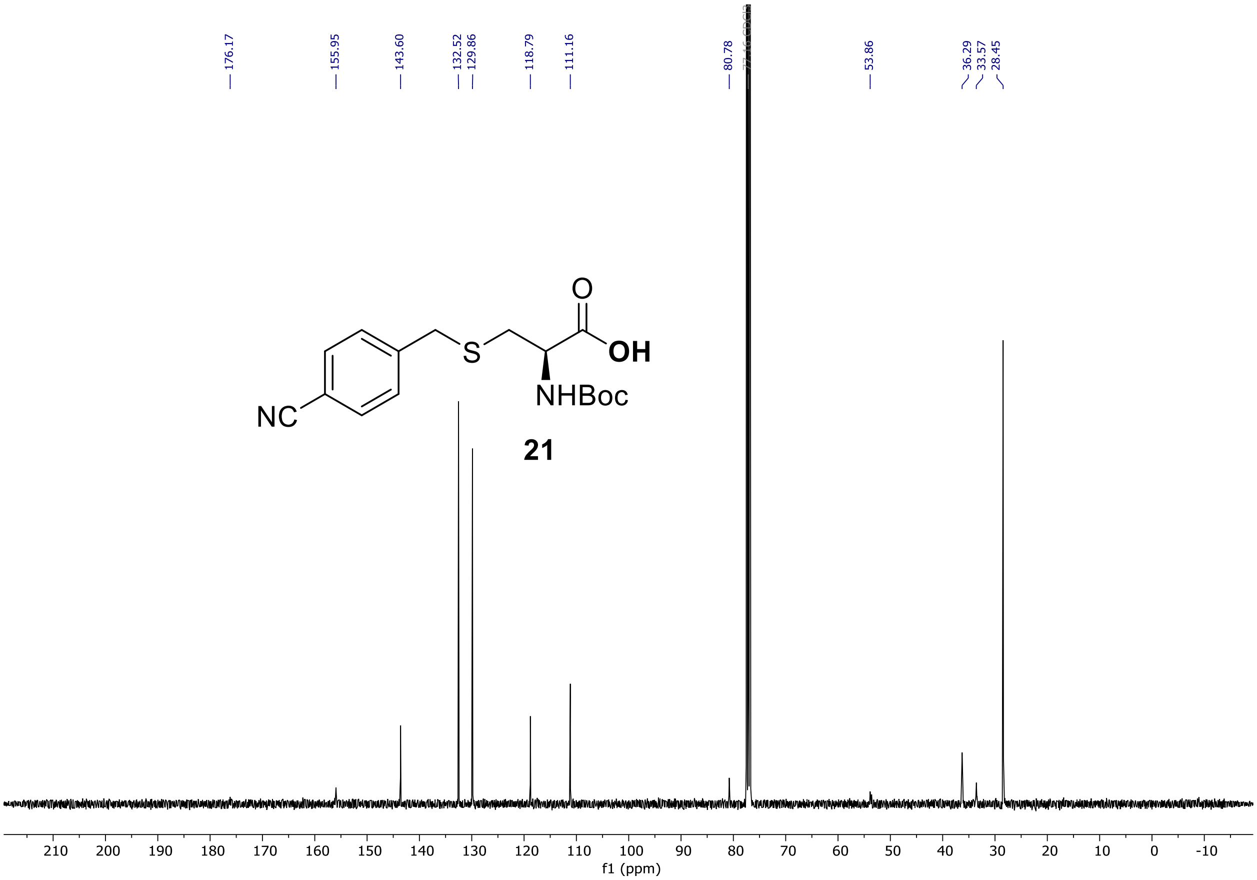

176.17
155.95
143.60
132.52
129.86
118.79
111.16
80.78
77.16 CDCl3
53.86
36.29
33.57
28.45
O
S
OH
NHBoc
NC
21
210 200 190 180 170 160 150 140 130 120 110 100 90 80 70 60 50 40 30 20 10 0 -10
f1 (ppm)

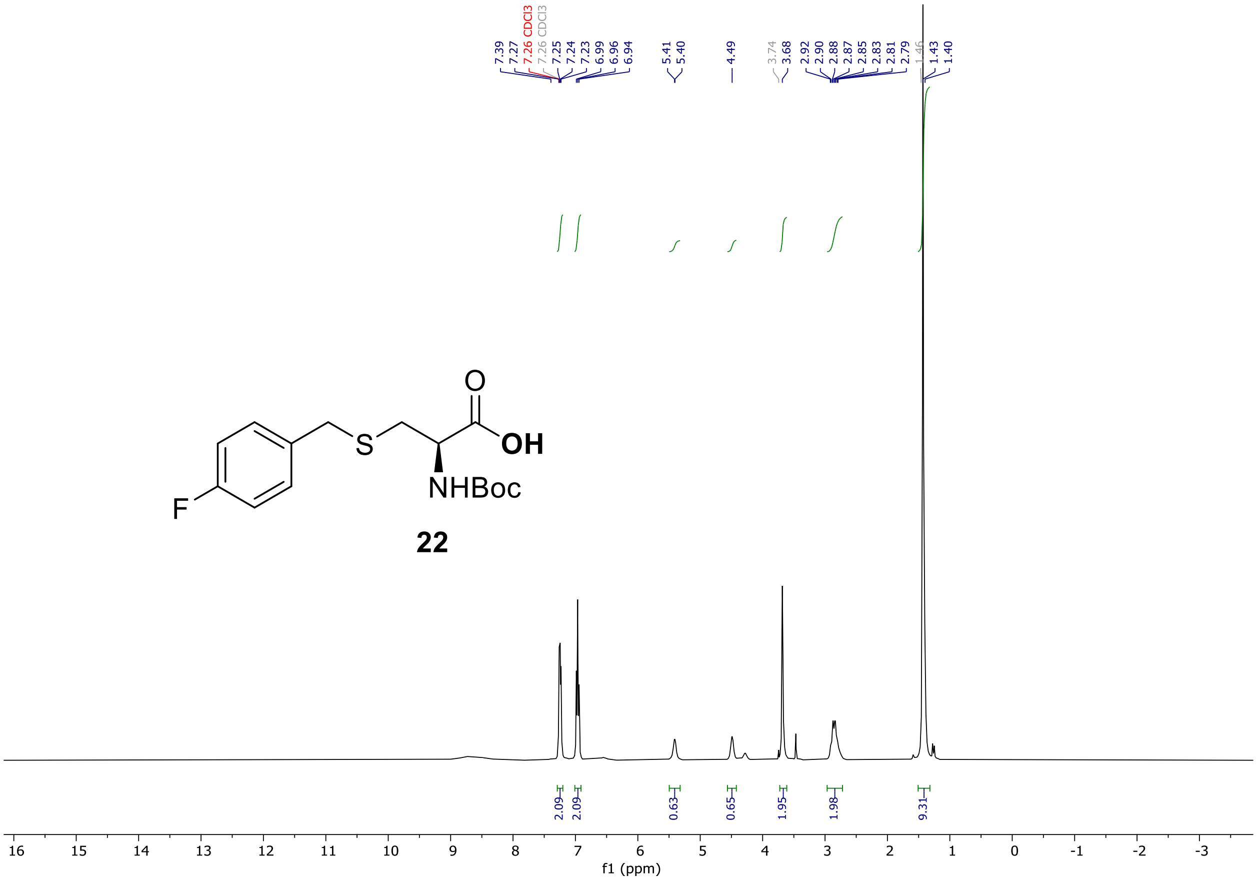

7.39
7.27
7.26 CDCl3
7.26 CDCl3
7.25
7.24
7.23
6.99
6.96
6.94
5.41
5.40
4.49
3.74
3.68
2.92
2.90
2.88
2.87
2.85
2.83
2.81
2.79
1.46
1.43
1.40
O
OH
S
NHBoc
F
22
2.09
2.09
0.63
0.65
1.95
1.98
9.31
16 15 14 13 12 11 10 9 8 7 6 5 4 3 2 1 0 -1 -2 -3
f1 (ppm)

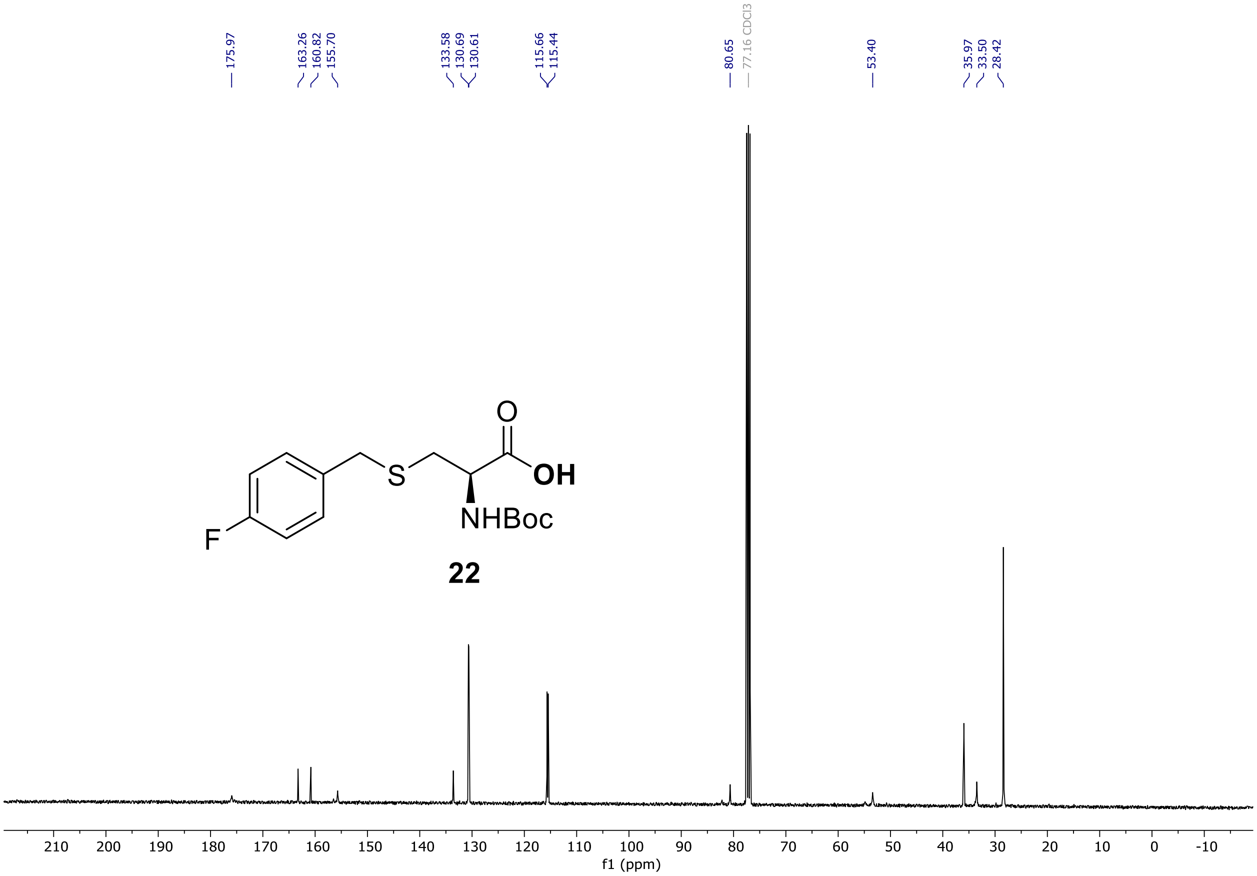

175.97
163.26
160.82
155.70
133.58
130.69
130.61
115.66
115.44
80.65
77.16 CDCl3
53.40
35.97
33.50
28.42
O
S
OH
NHBoc
F
**22**
210 200 190 180 170 160 150 140 130 120 110 100 90 80 70 60 50 40 30 20 10 0 -10
f1 (ppm)

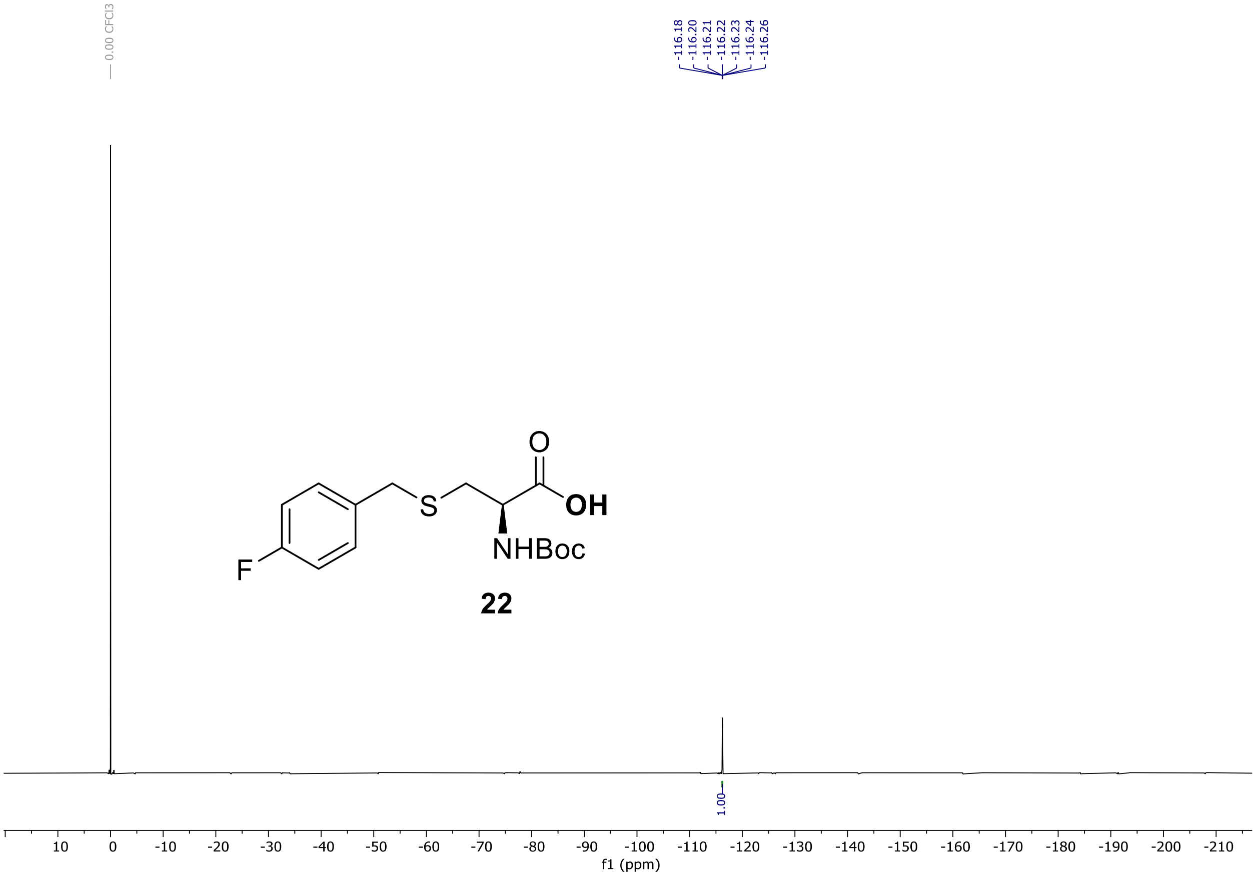

0.00 CFCl3
-116.18
-116.20
-116.21
-116.22
-116.23
-116.24
-116.26
O
S
OH
NHBoc
F
22
1.00
10 0 -10 -20 -30 -40 -50 -60 -70 -80 -90 -100 -110 -120 -130 -140 -150 -160 -170 -180 -190 -200 -210
f1 (ppm)

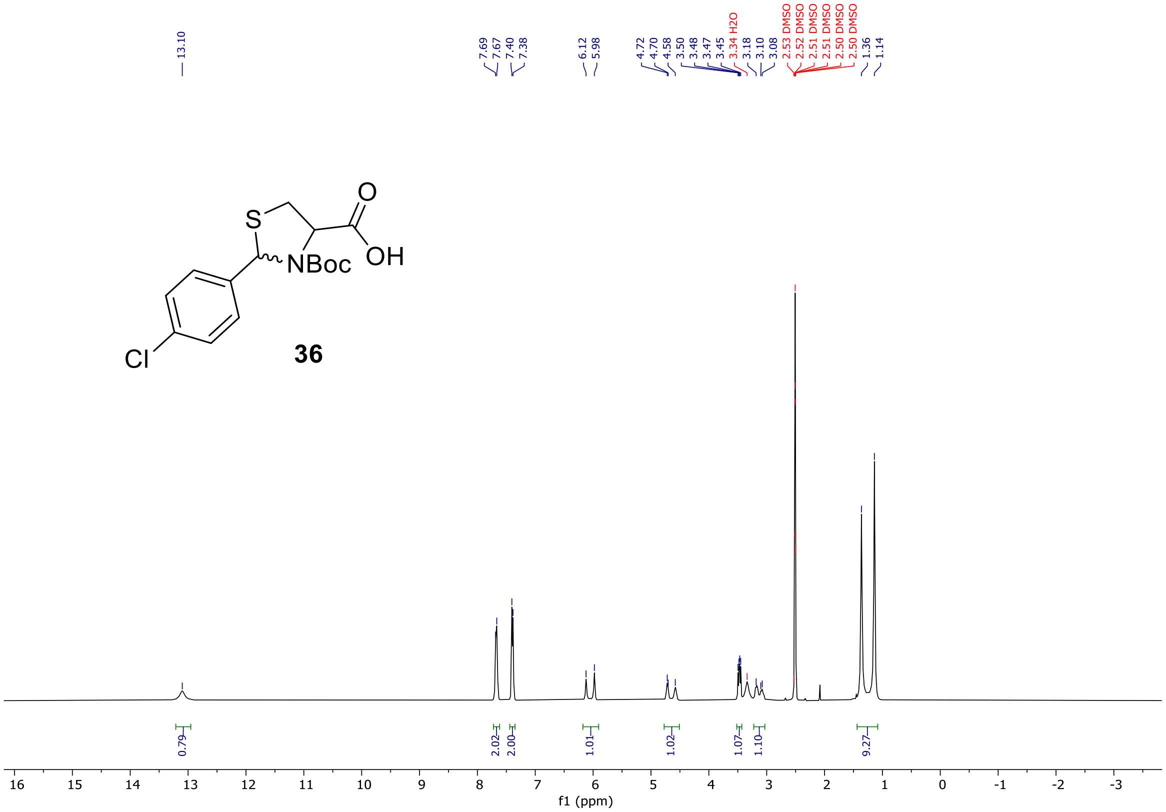

13.10
7.69
7.67
7.40
7.38
6.12
5.98
4.72
4.70
4.58
3.50
3.48
3.47
3.45
3.34 H2O
3.18
3.10
3.08
2.53 DMSO
2.52 DMSO
2.51 DMSO
2.51 DMSO
2.50 DMSO
2.50 DMSO
1.36
1.14
S
O
OH
NBoc
Cl
36
0.79
2.02
2.00
1.01
1.02
1.07
1.10
9.27
16 15 14 13 12 11 10 9 8 7 6 5 4 3 2 1 0 -1 -2 -3
f1 (ppm)


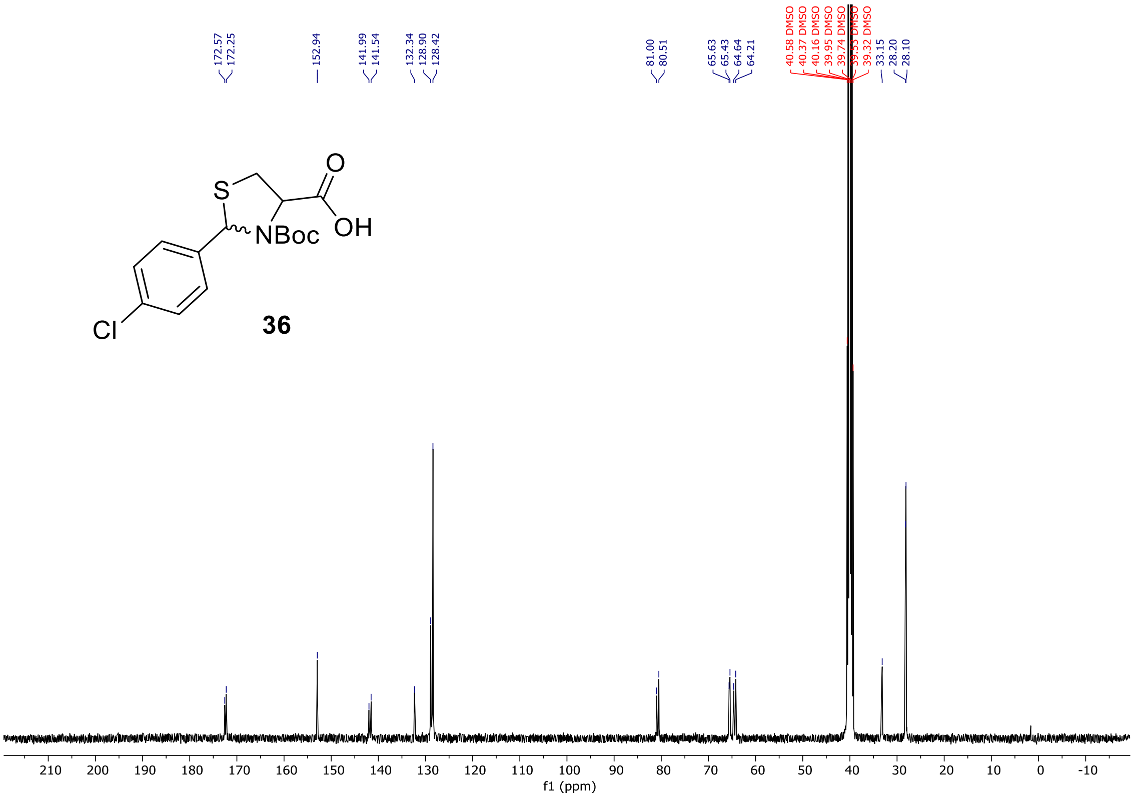

172.57
172.25
152.94
141.99
141.54
132.34
128.90
128.42
81.00
80.51
65.63
65.43
64.64
64.21
40.58 DMSO
40.37 DMSO
40.16 DMSO
39.95 DMSO
39.74 DMSO
39.53 DMSO
39.32 DMSO
33.15
28.20
28.10
S
O
OH
NBoc
Cl
36
210 200 190 180 170 160 150 140 130 120 110 100 90 80 70 60 50 40 30 20 10 0 -10
f1 (ppm)

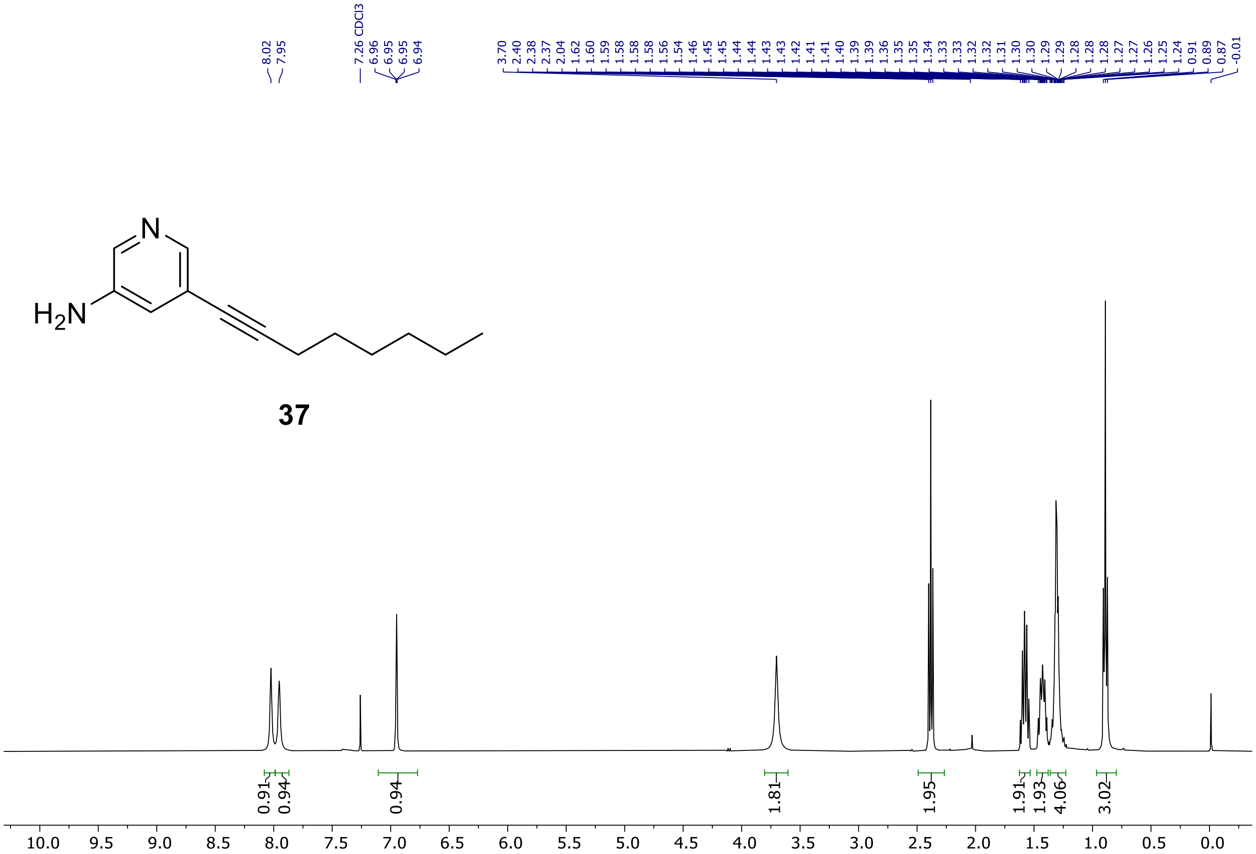

8.02
7.95
7.26 CDCl3
6.96
6.95
6.95
6.94
3.70
2.40
2.38
2.37
2.04
1.62
1.60
1.59
1.58
1.58
1.58
1.56
1.54
1.46
1.45
1.45
1.44
1.44
1.43
1.43
1.42
1.41
1.41
1.40
1.39
1.39
1.36
1.35
1.35
1.34
1.33
1.33
1.32
1.32
1.31
1.30
1.30
1.29
1.29
1.28
1.28
1.28
1.27
1.27
1.26
1.25
1.24
0.91
0.89
0.87
-0.01
N
$H_2N$
**37**
0.91
0.94
0.94
1.81
1.95
1.91
1.93
4.06
3.02
10.0 9.5 9.0 8.5 8.0 7.5 7.0 6.5 6.0 5.5 5.0 4.5 4.0 3.5 3.0 2.5 2.0 1.5 1.0 0.5 0.0

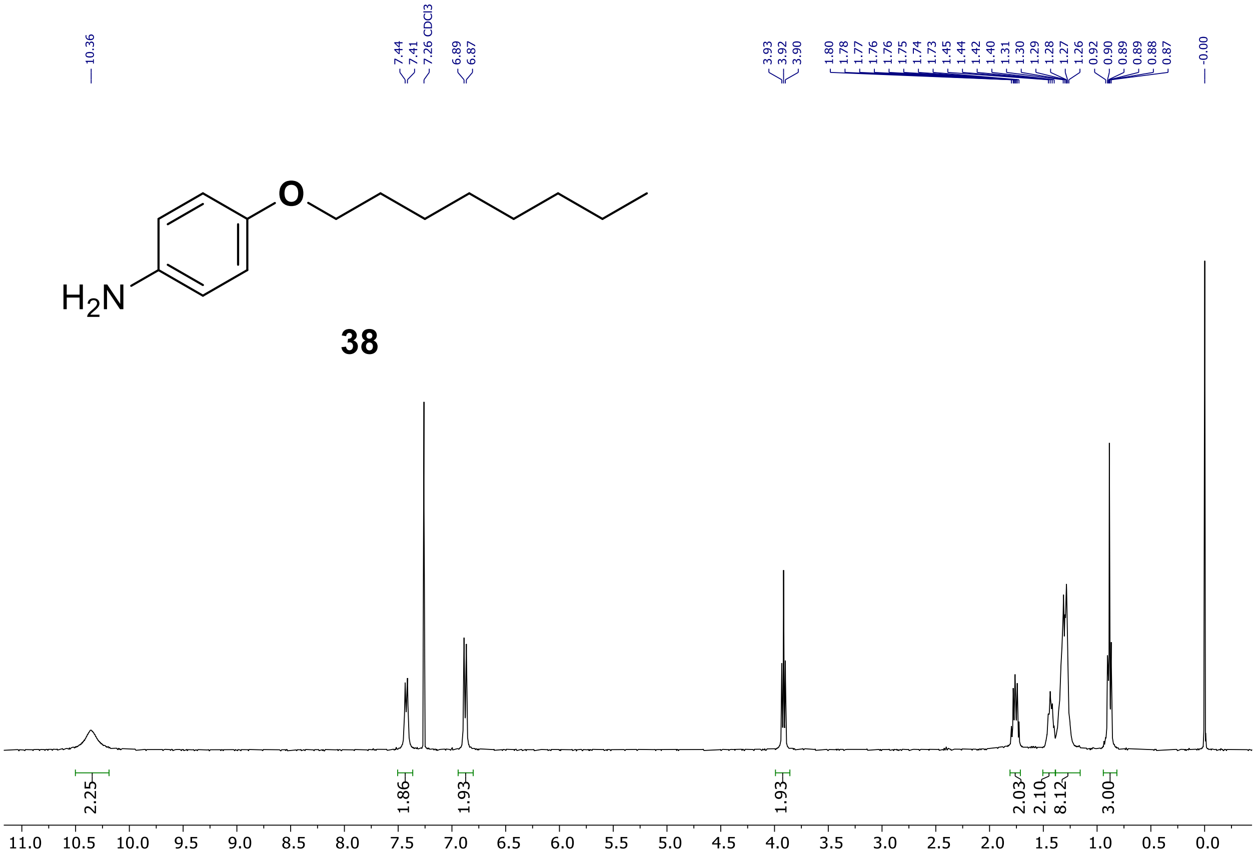

10.36
7.44
7.41
7.26 CDCl3
6.89
6.87
3.93
3.92
3.90
1.80
1.78
1.77
1.76
1.76
1.75
1.74
1.73
1.45
1.44
1.42
1.40
1.31
1.30
1.29
1.28
1.27
1.26
0.92
0.90
0.89
0.89
0.88
0.87
-0.00
O
$H_2N$
**38**
2.25
1.86
1.93
1.93
2.03
2.10
8.12
3.00
11.0 10.5 10.0 9.5 9.0 8.5 8.0 7.5 7.0 6.5 6.0 5.5 5.0 4.5 4.0 3.5 3.0 2.5 2.0 1.5 1.0 0.5 0.0

### 7.2 $^{1}H$, $^{19}F$, $^{13}C$ NMR spectra of final analogs

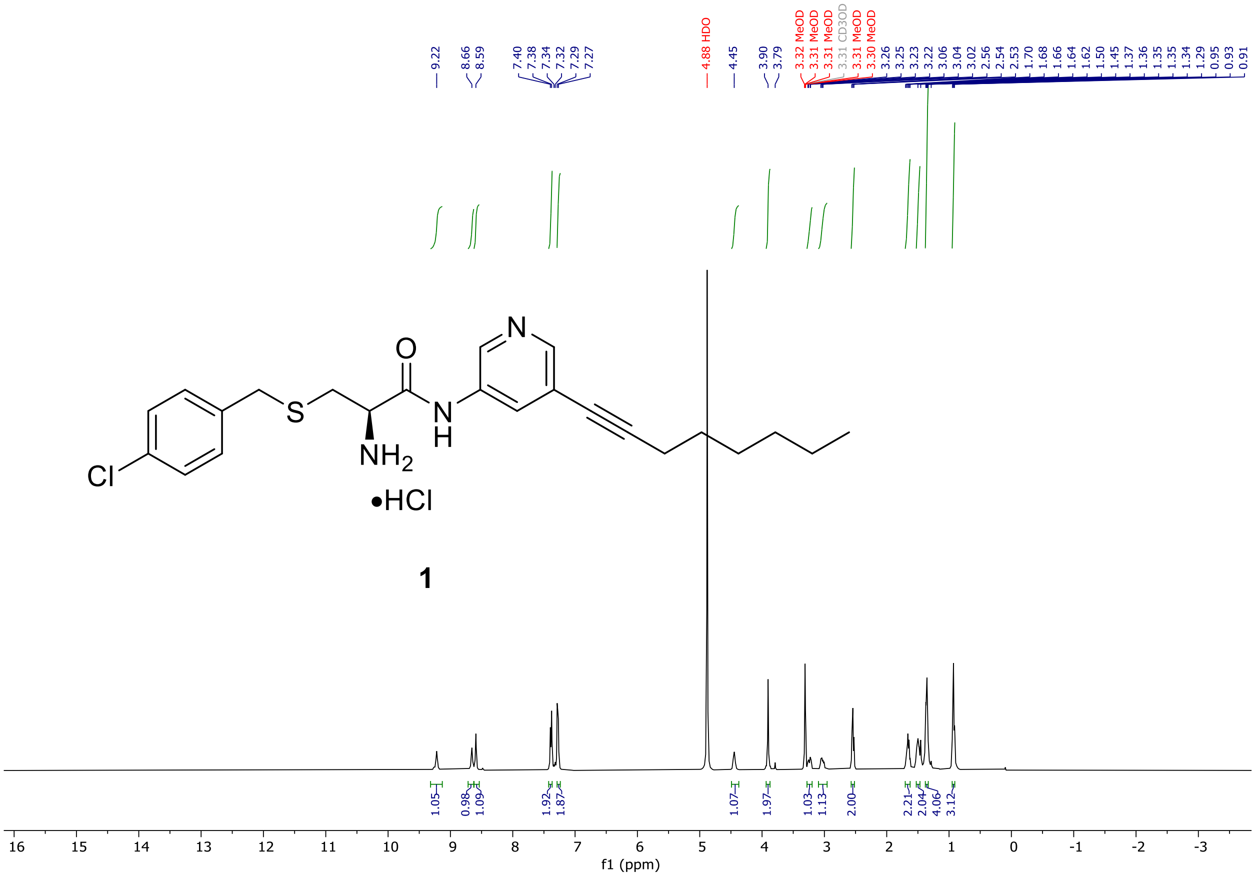

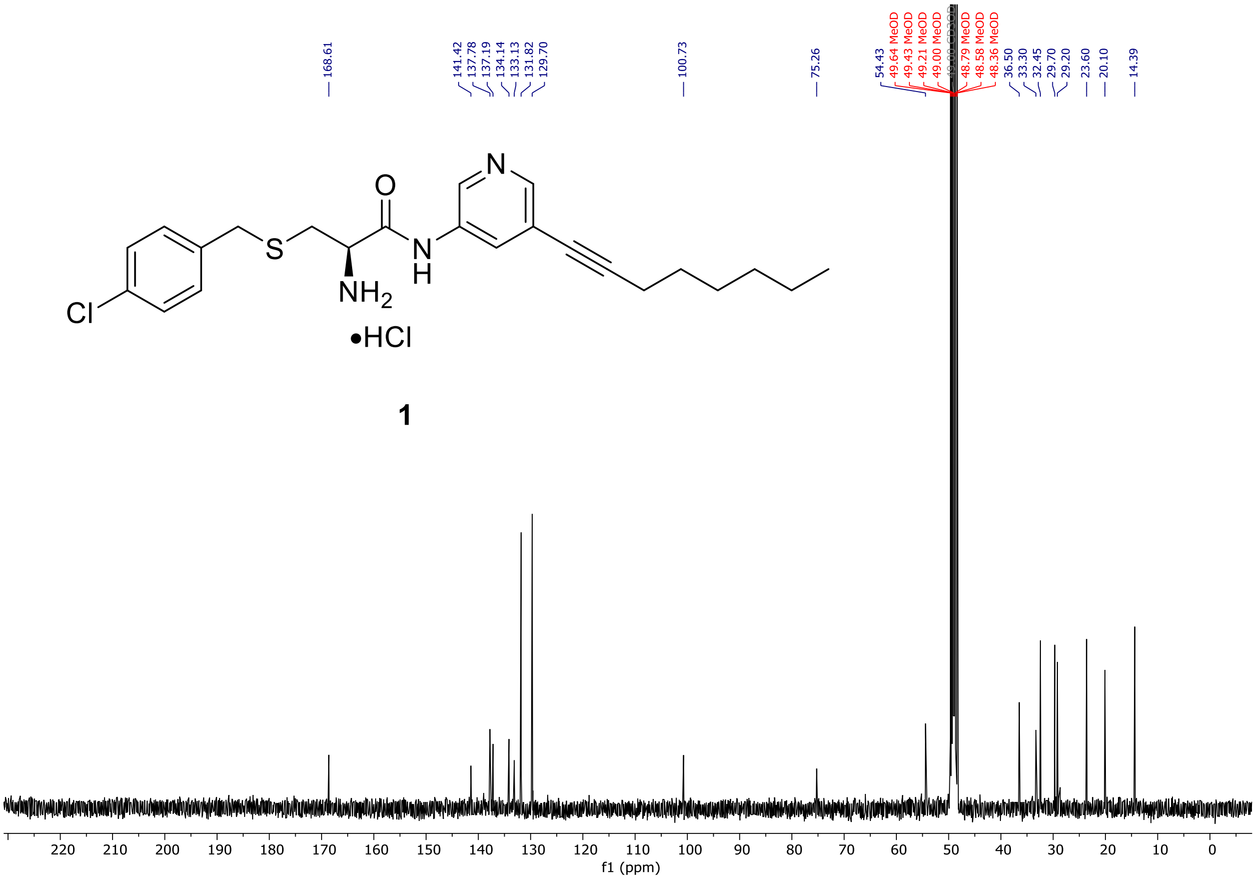

168.61
141.42
137.78
137.19
134.14
133.13
131.82
129.70
100.73
75.26
54.43
49.64 MeOD
49.43 MeOD
49.21 MeOD
49.00 MeOD
49.00 CD3OD
48.79 MeOD
48.58 MeOD
48.36 MeOD
36.50
33.30
32.45
29.70
29.20
23.60
20.10
14.39
Cl
S
O
$NH_2$
N
H
N
•HCl
**1**
220 210 200 190 180 170 160 150 140 130 120 110 100 90 80 70 60 50 40 30 20 10 0
f1 (ppm)

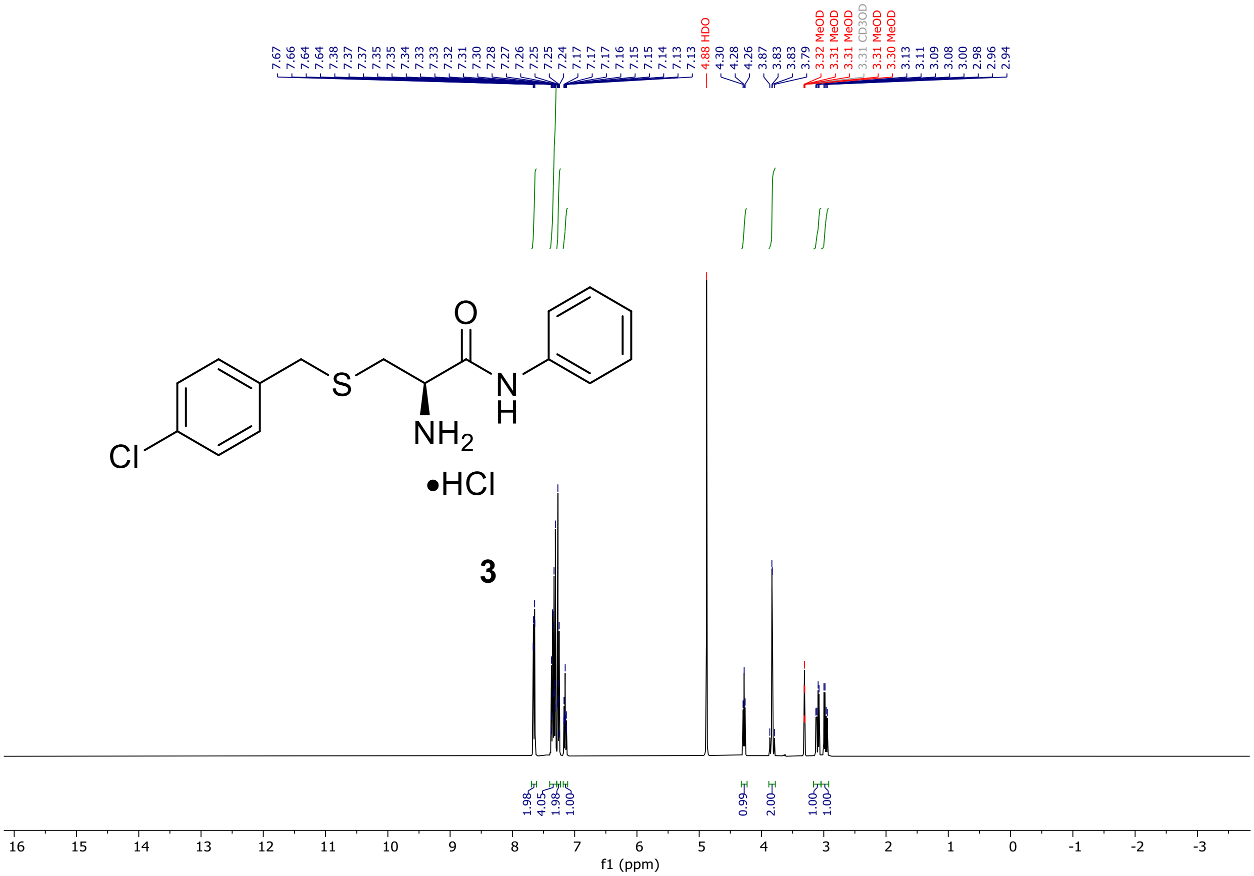

7.67
7.66
7.64
7.64
7.38
7.37
7.37
7.35
7.35
7.34
7.33
7.33
7.32
7.31
7.30
7.28
7.27
7.26
7.25
7.25
7.24
7.17
7.17
7.17
7.16
7.15
7.15
7.14
7.13
7.13
4.88 HDO
4.30
4.28
4.26
3.87
3.83
3.83
3.79
3.32 MeOD
3.31 MeOD
3.31 MeOD
3.31 CD3OD
3.31 MeOD
3.30 MeOD
3.13
3.11
3.09
3.08
3.00
2.98
2.96
2.94
Cl
S
O
N
H
$NH_2$
•HCl
**3**
1.98
4.05
1.98
1.00
0.99
2.00
1.00
1.00
16 15 14 13 12 11 10 9 8 7 6 5 4 3 2 1 0 -1 -2 -3
f1 (ppm)

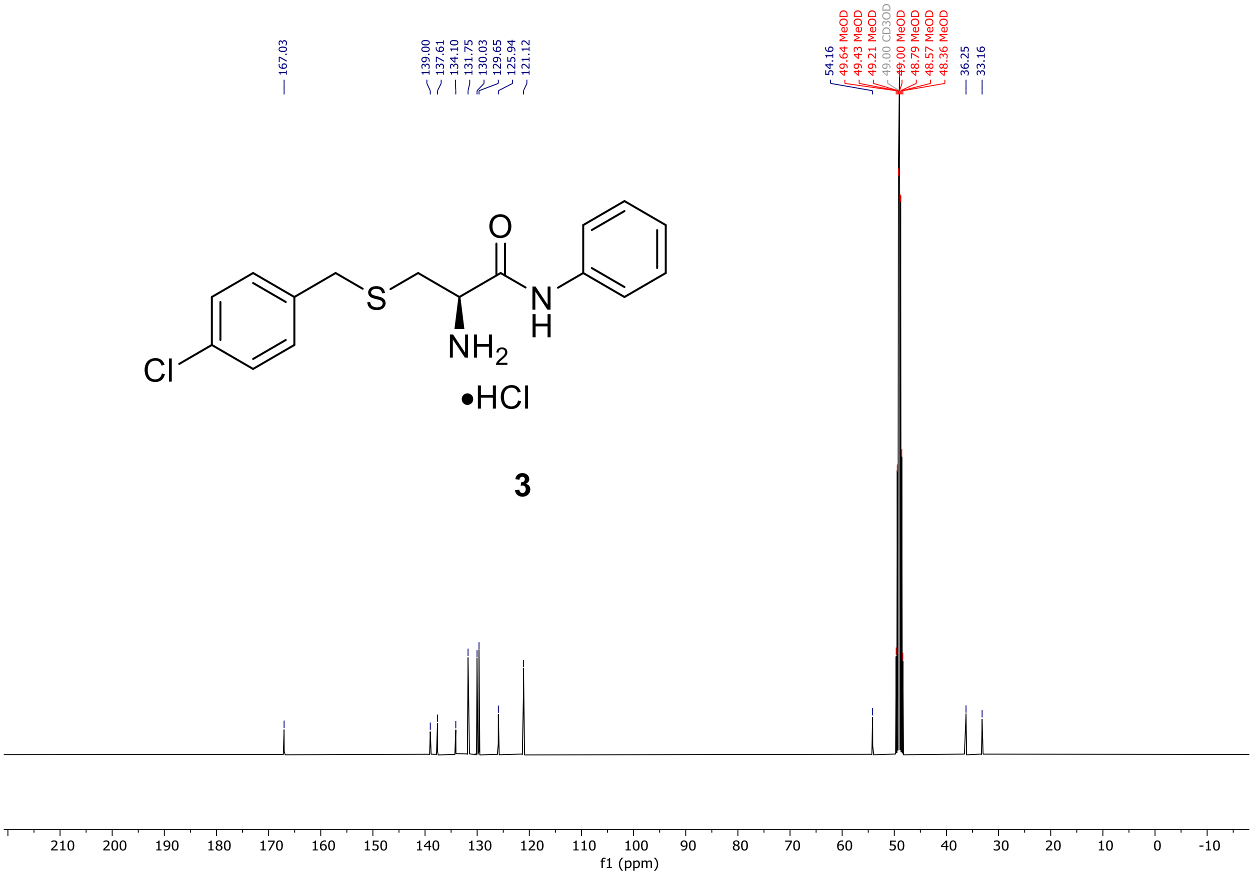

167.03
139.00
137.61
134.10
131.75
130.03
129.65
125.94
121.12
54.16
49.64 MeOD
49.43 MeOD
49.21 MeOD
49.00 CD3OD
49.00 MeOD
48.79 MeOD
48.57 MeOD
48.36 MeOD
36.25
33.16
Cl
S
O
N
H
$NH_2$
•HCl
3
210 200 190 180 170 160 150 140 130 120 110 100 90 80 70 60 50 40 30 20 10 0 -10
f1 (ppm)

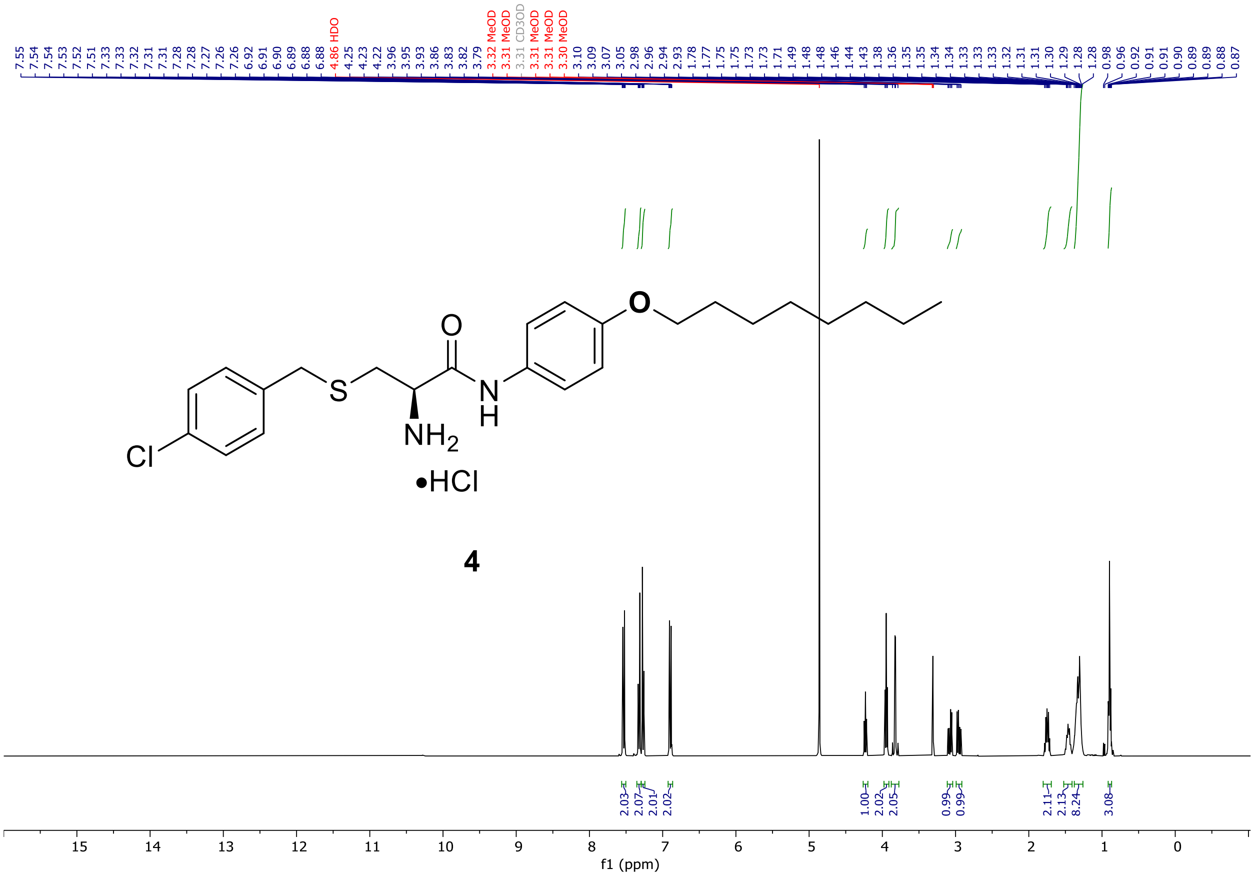

7.55
7.54
7.54
7.53
7.52
7.51
7.33
7.33
7.32
7.31
7.31
7.28
7.28
7.27
7.26
7.26
6.92
6.91
6.90
6.89
6.88
6.88
4.86 HDO
4.25
4.23
4.22
3.96
3.95
3.93
3.86
3.83
3.82
3.79
3.32 MeOD
3.31 MeOD
3.31 CD3OD
3.31 MeOD
3.31 MeOD
3.30 MeOD
3.10
3.09
3.07
3.05
2.98
2.96
2.94
2.93
1.78
1.77
1.75
1.75
1.73
1.73
1.71
1.49
1.48
1.48
1.46
1.44
1.43
1.38
1.36
1.35
1.35
1.34
1.34
1.33
1.33
1.33
1.32
1.31
1.31
1.30
1.29
1.28
1.28
0.98
0.96
0.92
0.91
0.91
0.90
0.89
0.89
0.88
0.87
O
O
S
N
H
$NH_2$
Cl
•HCl
**4**
2.03
2.07
2.01
2.02
1.00
2.02
2.05
0.99
0.99
2.11
2.13
8.24
3.08
15 14 13 12 11 10 9 8 7 6 5 4 3 2 1 0
f1 (ppm)

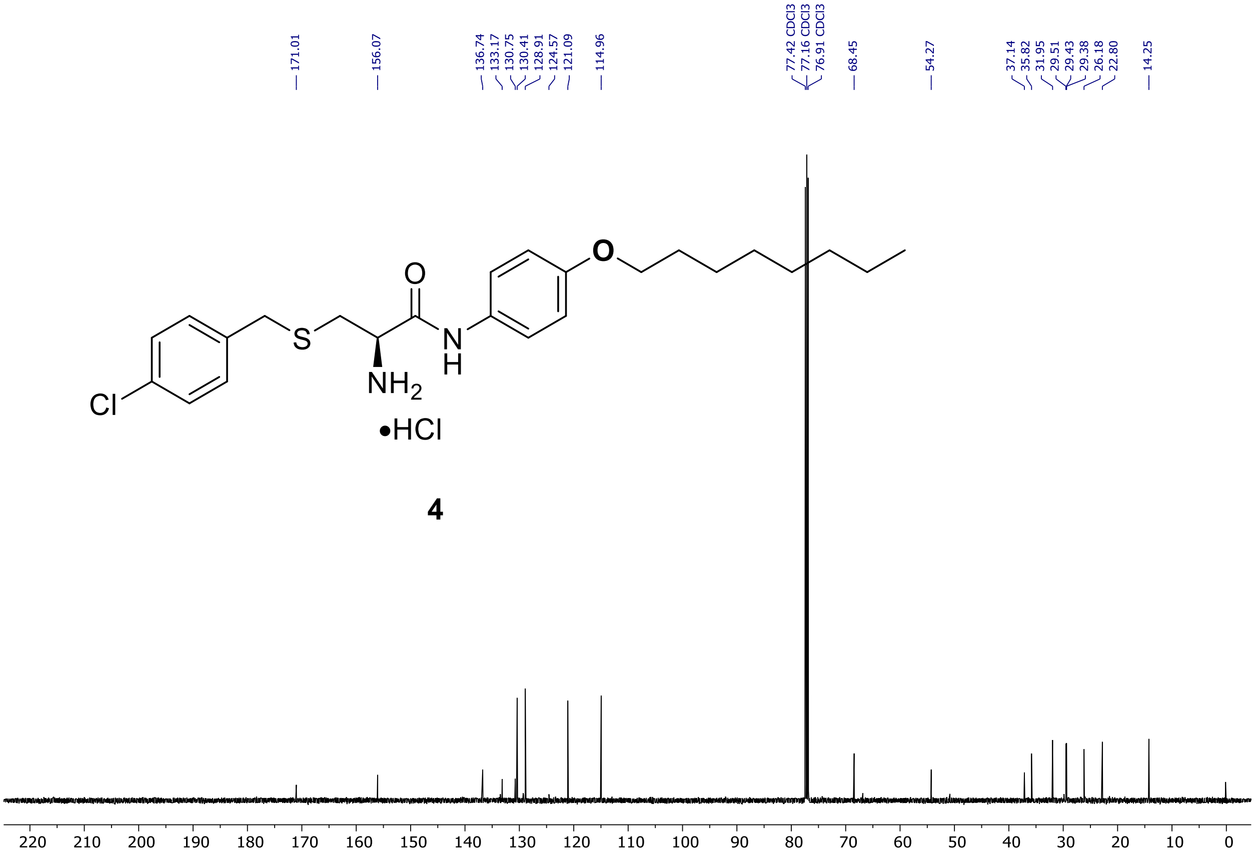

171.01
156.07
136.74
133.17
130.75
130.41
128.91
124.57
121.09
114.96
77.42 CDCl3
77.16 CDCl3
76.91 CDCl3
68.45
54.27
37.14
35.82
31.95
29.51
29.43
29.38
26.18
22.80
14.25
Cl
S
O
$NH_2$
N
H
**O**
•HCl
**4**
220 210 200 190 180 170 160 150 140 130 120 110 100 90 80 70 60 50 40 30 20 10 0

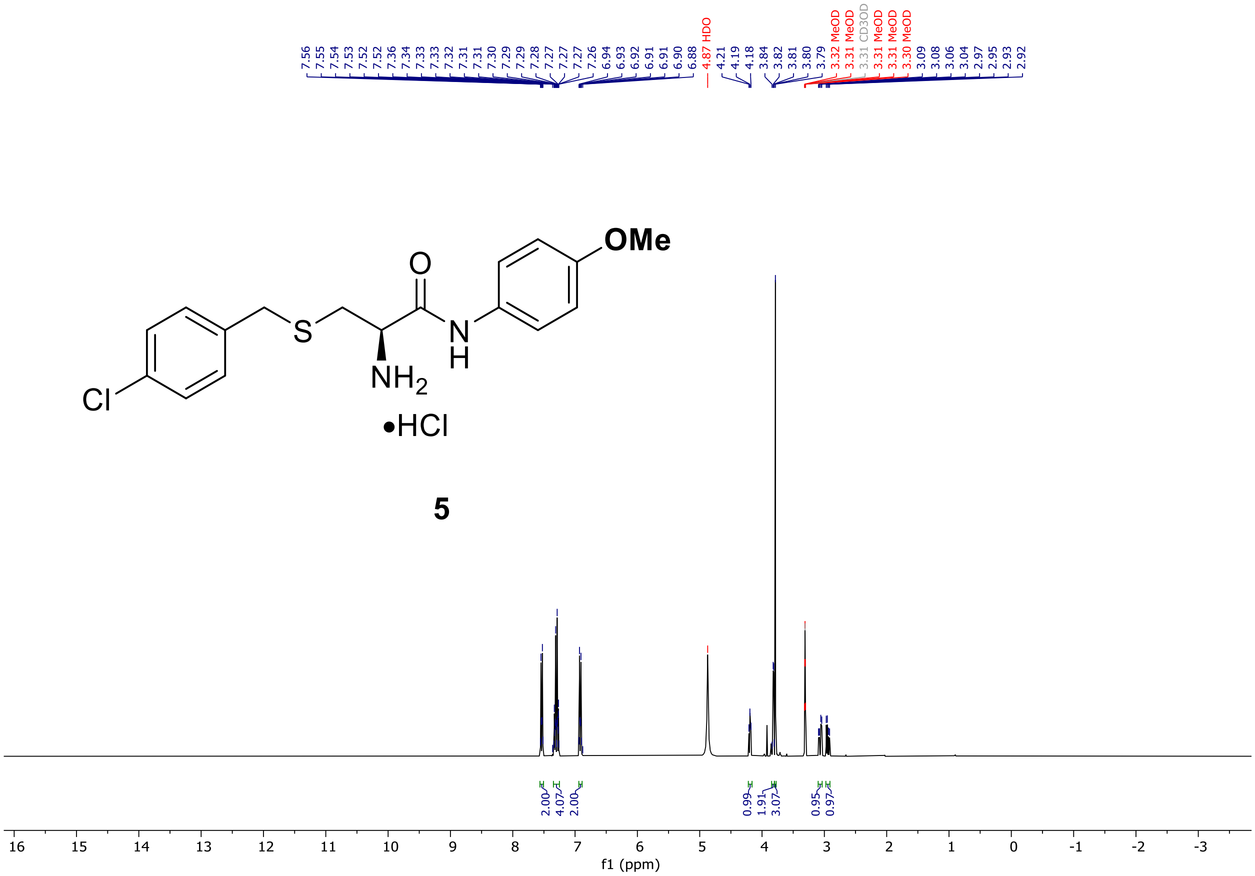

7.56
7.55
7.54
7.53
7.52
7.52
7.36
7.34
7.33
7.33
7.32
7.31
7.31
7.30
7.29
7.29
7.28
7.27
7.27
7.27
7.26
6.94
6.93
6.92
6.91
6.91
6.90
6.88
4.87 HDO
4.21
4.19
4.18
3.84
3.82
3.81
3.80
3.79
3.32 MeOD
3.31 MeOD
3.31 CD3OD
3.31 MeOD
3.31 MeOD
3.30 MeOD
3.09
3.08
3.06
3.04
2.97
2.95
2.93
2.92
**OMe**
O
S
N
H
$NH_2$
Cl
•HCl
**5**
2.00
4.07
2.00
0.99
1.91
3.07
0.95
0.97
16 15 14 13 12 11 10 9 8 7 6 5 4 3 2 1 0 -1 -2 -3
f1 (ppm)

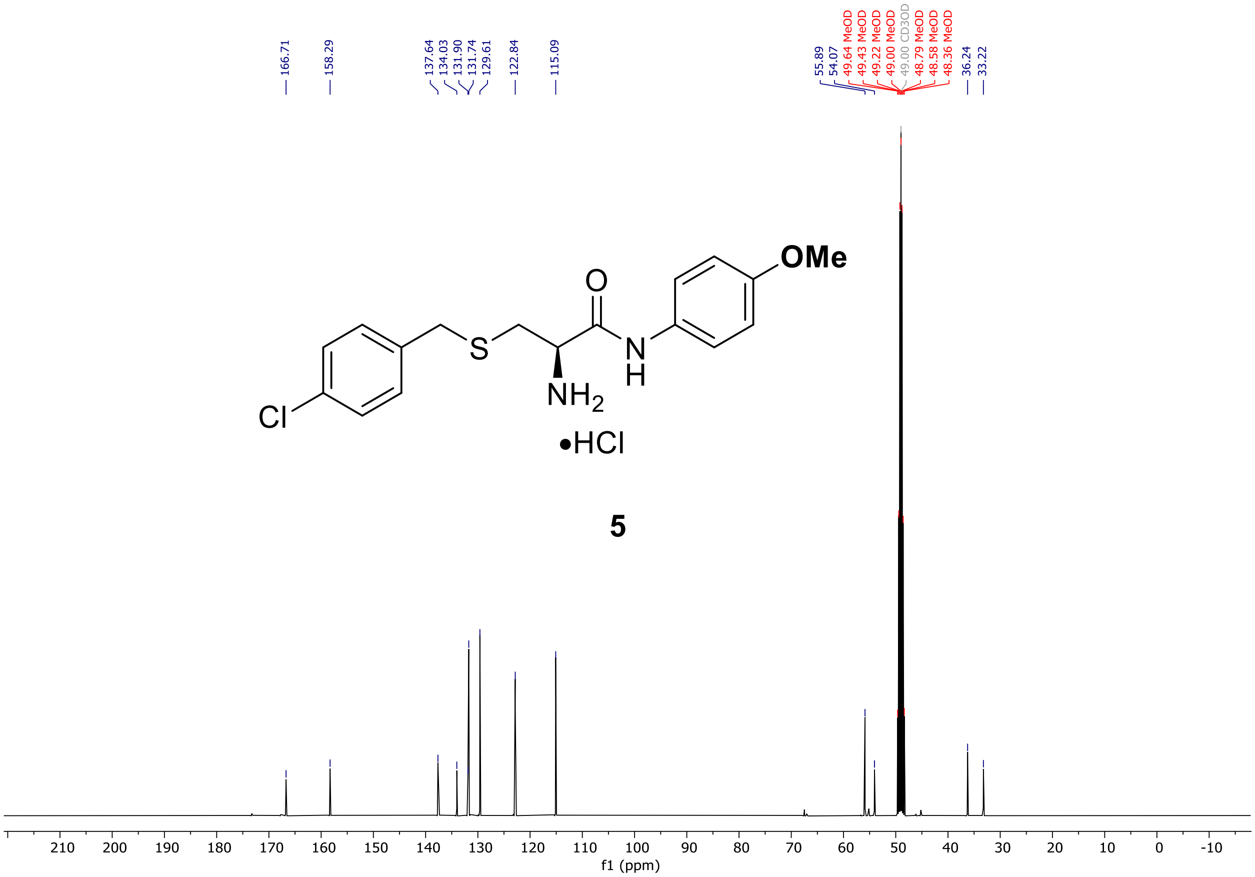

166.71
158.29
137.64
134.03
131.90
131.74
129.61
122.84
115.09
55.89
54.07
49.64 MeOD
49.43 MeOD
49.22 MeOD
49.00 MeOD
49.00 CD3OD
48.79 MeOD
48.58 MeOD
48.36 MeOD
36.24
33.22
OMe
O
S
N
H
$NH_2$
Cl
•HCl
**5**
210 200 190 180 170 160 150 140 130 120 110 100 90 80 70 60 50 40 30 20 10 0 -10
f1 (ppm)

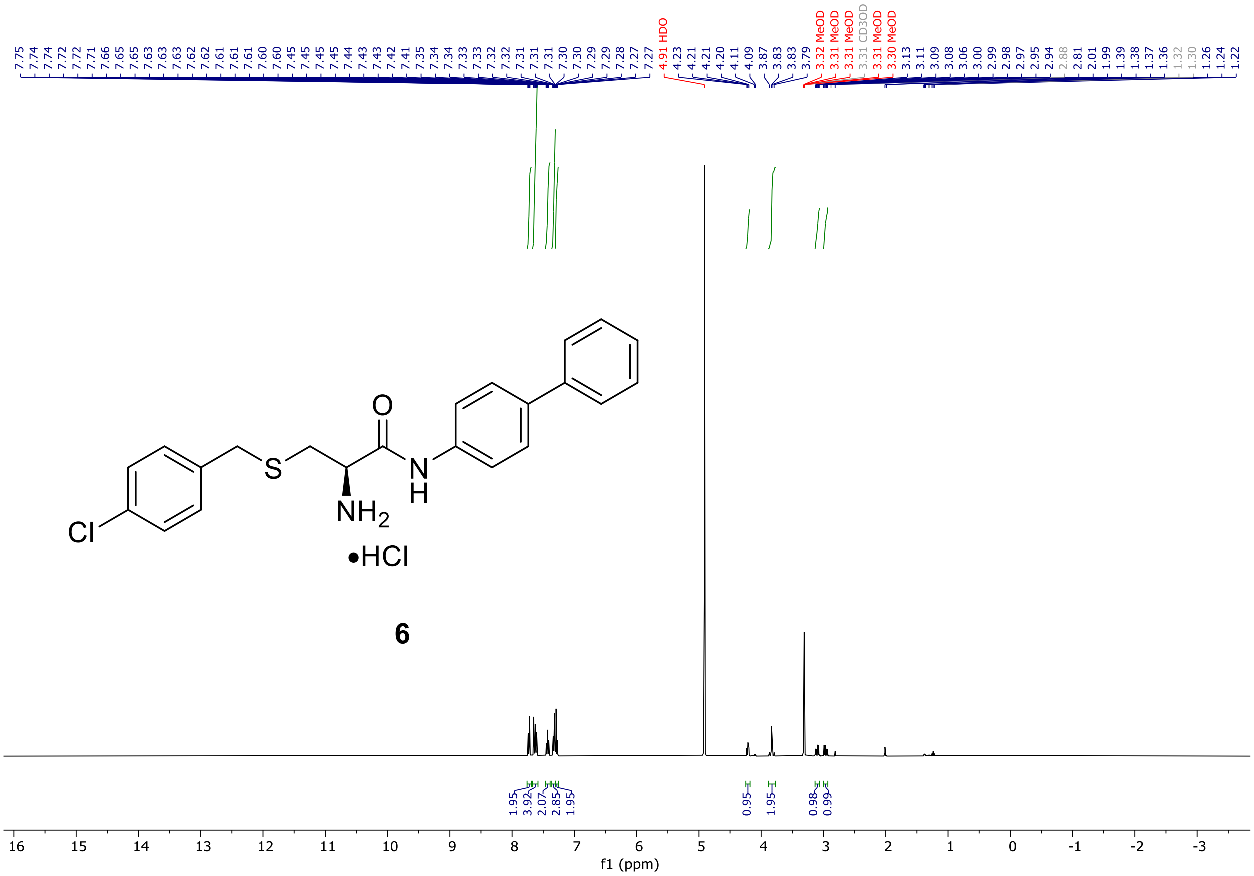

7.75
7.74
7.74
7.72
7.72
7.71
7.66
7.65
7.65
7.63
7.63
7.63
7.62
7.62
7.61
7.61
7.61
7.60
7.60
7.45
7.45
7.45
7.45
7.44
7.43
7.43
7.42
7.41
7.35
7.34
7.34
7.33
7.33
7.32
7.32
7.31
7.31
7.31
7.30
7.30
7.29
7.29
7.28
7.27
7.27
4.91 HDO
4.23
4.21
4.21
4.20
4.11
4.09
3.87
3.83
3.83
3.79
3.32 MeOD
3.31 MeOD
3.31 MeOD
3.31 CD3OD
3.31 MeOD
3.30 MeOD
3.13
3.11
3.09
3.08
3.06
3.00
2.99
2.98
2.97
2.95
2.94
2.88
2.81
2.01
1.99
1.39
1.38
1.37
1.36
1.32
1.30
1.26
1.24
1.22
Cl
S
O
$NH_2$
N
H
•HCl
**6**
1.95
3.92
2.07
2.85
1.95
0.95
1.95
0.98
0.99
16 15 14 13 12 11 10 9 8 7 6 5 4 3 2 1 0 -1 -2 -3
f1 (ppm)

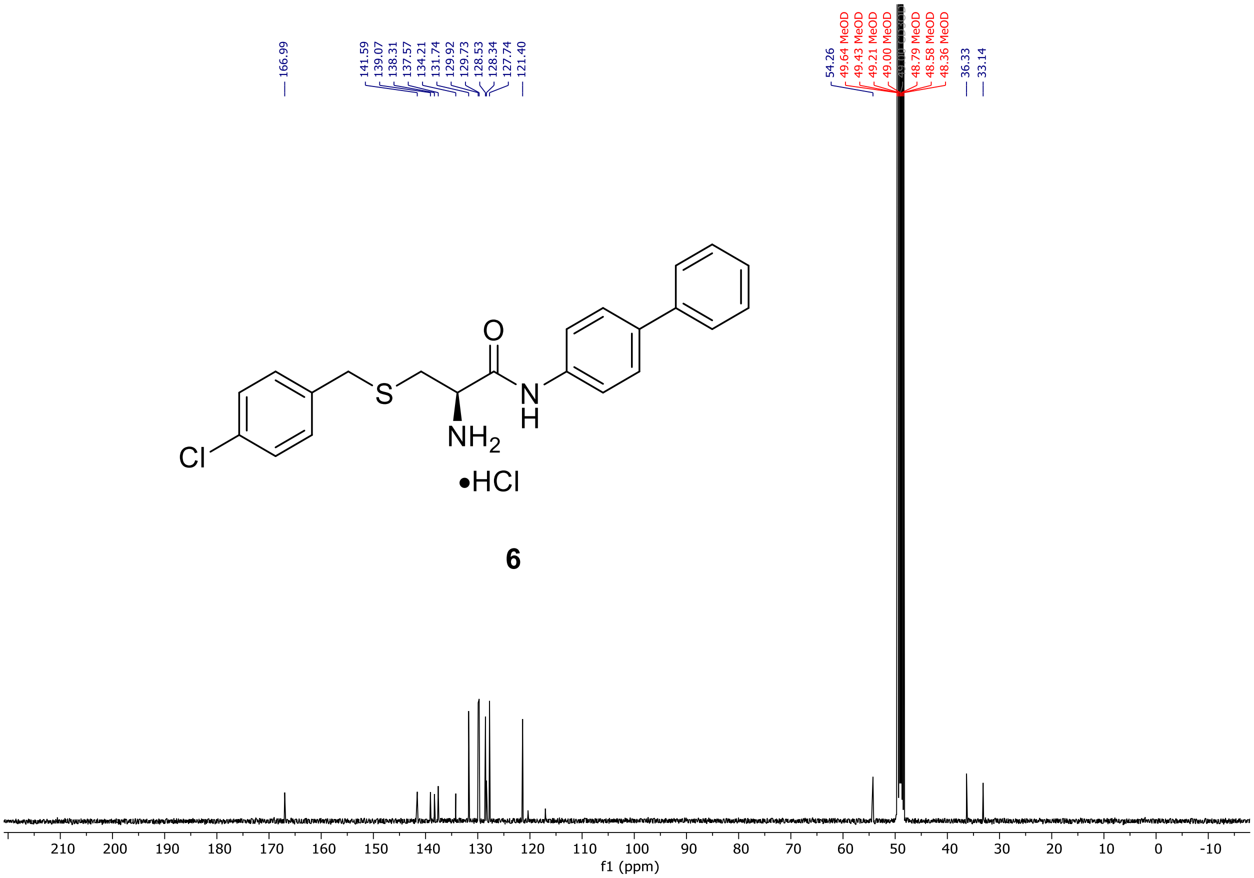

166.99
141.59
139.07
138.31
137.57
134.21
131.74
129.92
129.73
128.53
128.34
127.74
121.40
54.26
49.64 MeOD
49.43 MeOD
49.21 MeOD
49.00 MeOD
49.00 CD3OD
48.79 MeOD
48.58 MeOD
48.36 MeOD
36.33
33.14
Cl
S
O
N
H
$NH_2$
•HCl
**6**
210 200 190 180 170 160 150 140 130 120 110 100 90 80 70 60 50 40 30 20 10 0 -10
f1 (ppm)

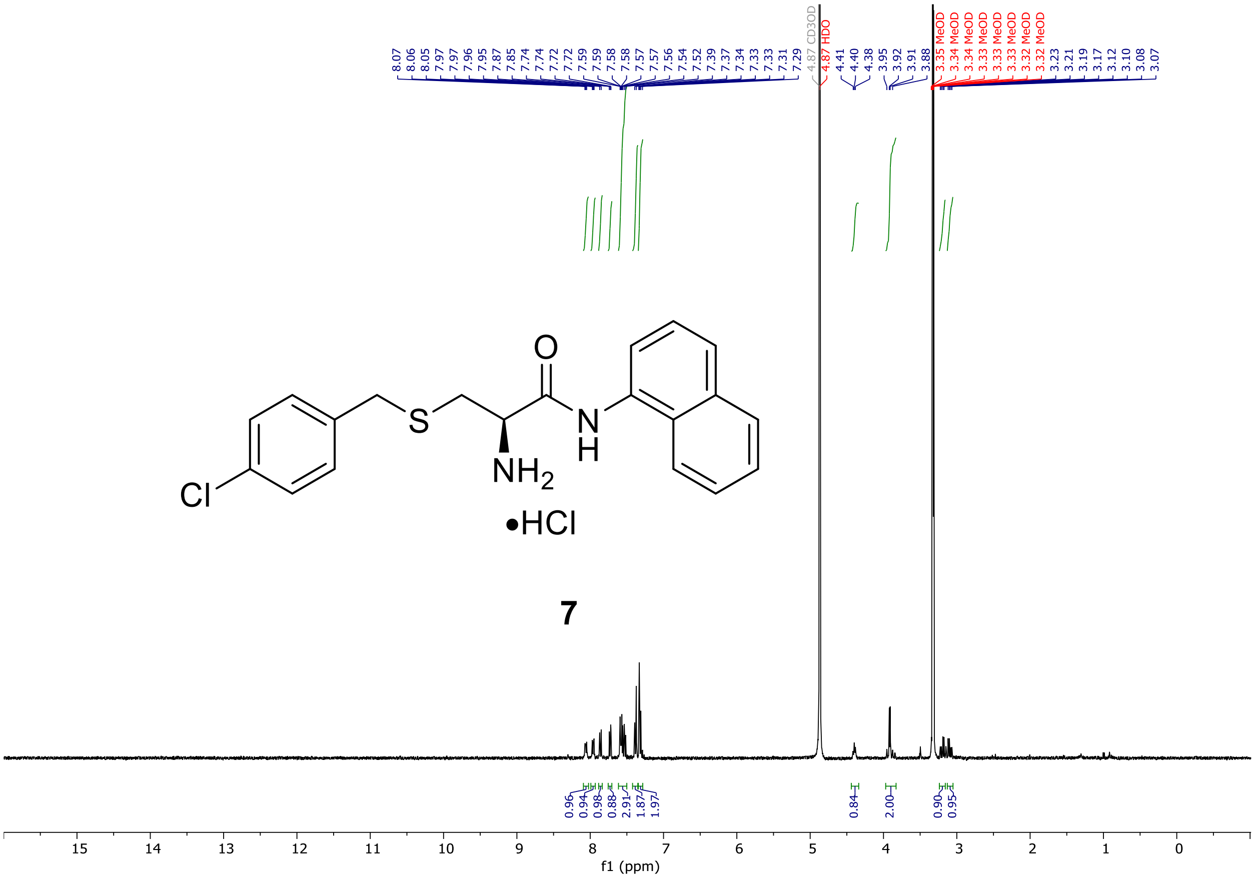

8.07
8.06
8.05
7.97
7.97
7.96
7.95
7.87
7.85
7.74
7.74
7.72
7.72
7.59
7.59
7.58
7.58
7.57
7.57
7.56
7.54
7.52
7.39
7.37
7.34
7.33
7.33
7.31
7.29
4.87 CD3OD
4.87 HDO
4.41
4.40
4.38
3.95
3.92
3.91
3.88
3.35 MeOD
3.34 MeOD
3.34 MeOD
3.33 MeOD
3.33 MeOD
3.33 MeOD
3.32 MeOD
3.32 MeOD
3.23
3.21
3.19
3.17
3.12
3.10
3.08
3.07
Cl
S
O
N
H
$NH_2$
•HCl
7
0.96
0.94
0.98
0.88
2.91
1.87
1.97
0.84
2.00
0.90
0.95
15 14 13 12 11 10 9 8 7 6 5 4 3 2 1 0
f1 (ppm)

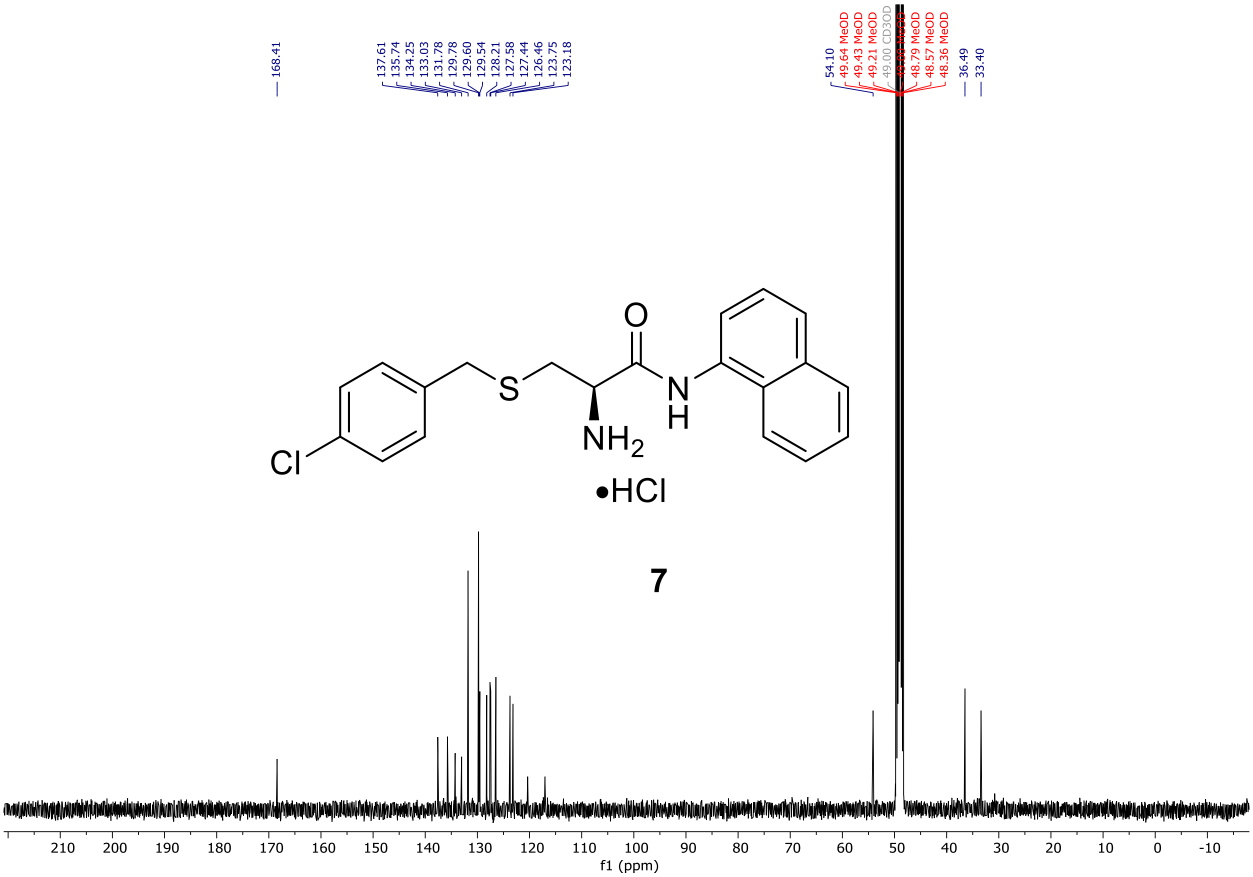

168.41
137.61
135.74
134.25
133.03
131.78
129.78
129.60
129.54
128.21
127.58
127.44
126.46
123.75
123.18
54.10
49.64 MeOD
49.43 MeOD
49.21 MeOD
49.00 CD3OD
49.00 MeOD
48.79 MeOD
48.57 MeOD
48.36 MeOD
36.49
33.40
Cl
S
O
N
H
$NH_2$
•HCl
7
210 200 190 180 170 160 150 140 130 120 110 100 90 80 70 60 50 40 30 20 10 0 -10
f1 (ppm)

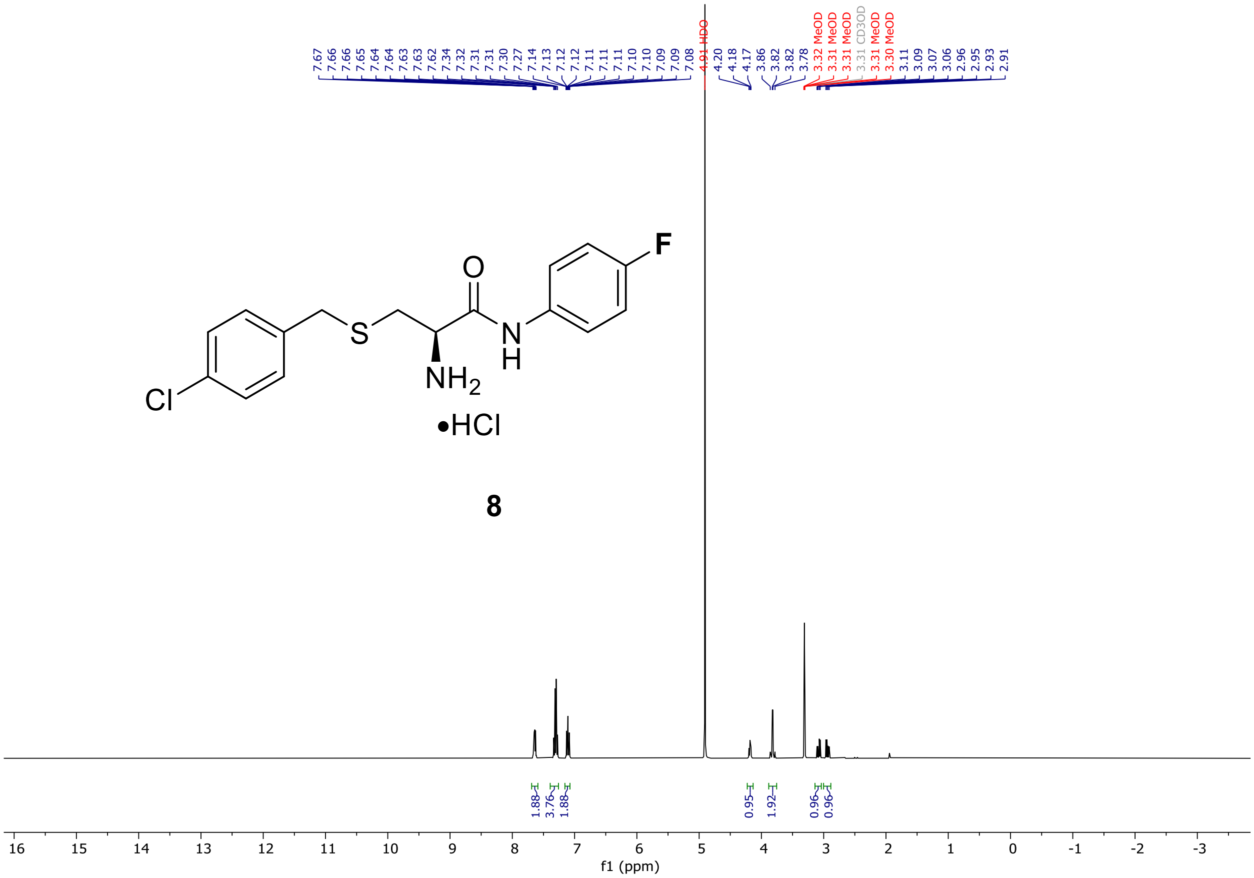

7.67
7.66
7.66
7.65
7.64
7.64
7.63
7.63
7.62
7.34
7.32
7.31
7.31
7.30
7.27
7.14
7.13
7.12
7.12
7.11
7.11
7.11
7.10
7.10
7.09
7.09
7.08
4.91 HDO
4.20
4.18
4.17
3.86
3.82
3.82
3.78
3.32 MeOD
3.31 MeOD
3.31 MeOD
3.31 CD3OD
3.31 MeOD
3.30 MeOD
3.11
3.09
3.07
3.06
2.96
2.95
2.93
2.91
Cl
S
O
$NH_2$
N
H
F
•HCl
**8**
1.88
3.76
1.88
0.95
1.92
0.96
0.96
16 15 14 13 12 11 10 9 8 7 6 5 4 3 2 1 0 -1 -2 -3
f1 (ppm)

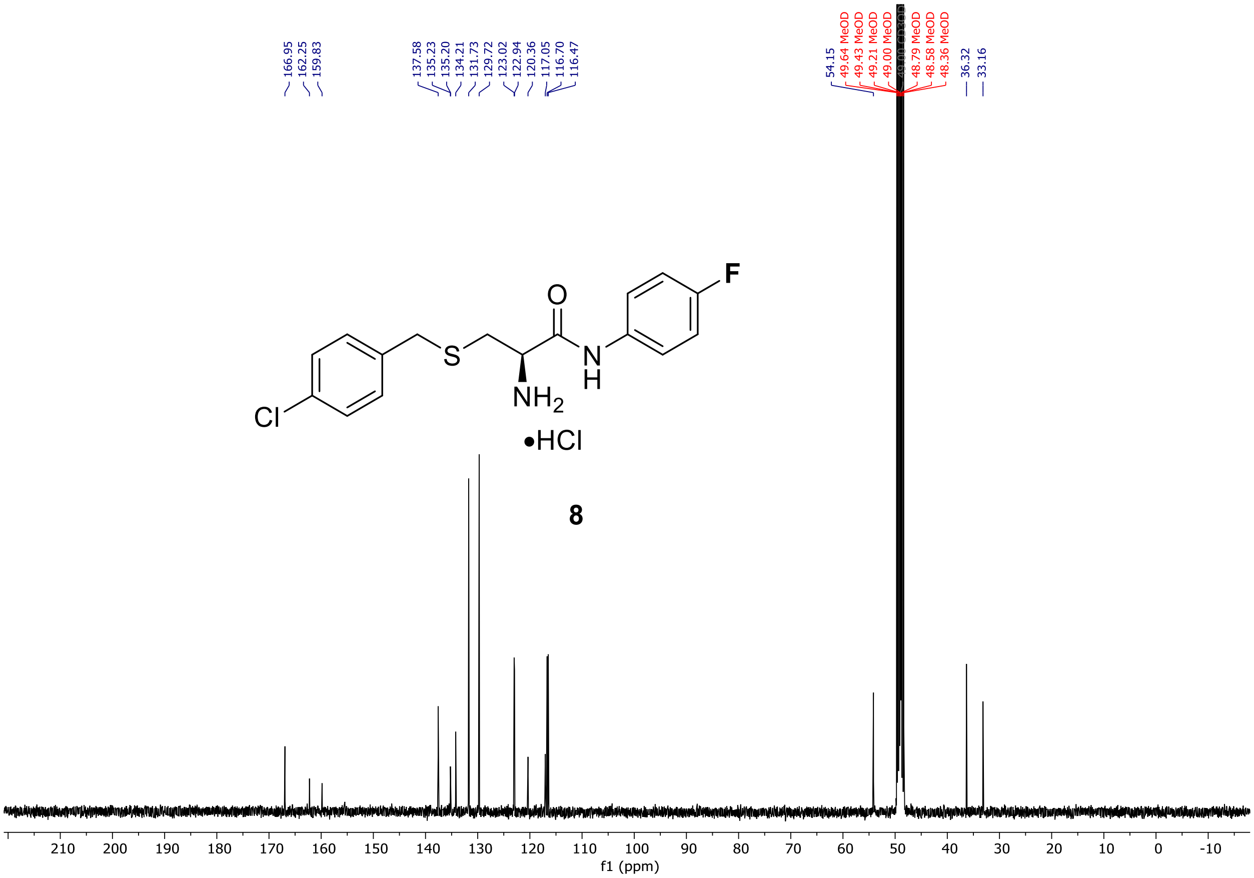

166.95
162.25
159.83
137.58
135.23
135.20
134.21
131.73
129.72
123.02
122.94
120.36
117.05
116.70
116.47
54.15
49.64 MeOD
49.43 MeOD
49.21 MeOD
49.00 MeOD
49.00 CD3OD
48.79 MeOD
48.58 MeOD
48.36 MeOD
36.32
33.16
Cl
S
O
$NH_2$
N
H
F
•HCl
**8**
210 200 190 180 170 160 150 140 130 120 110 100 90 80 70 60 50 40 30 20 10 0 -10
f1 (ppm)

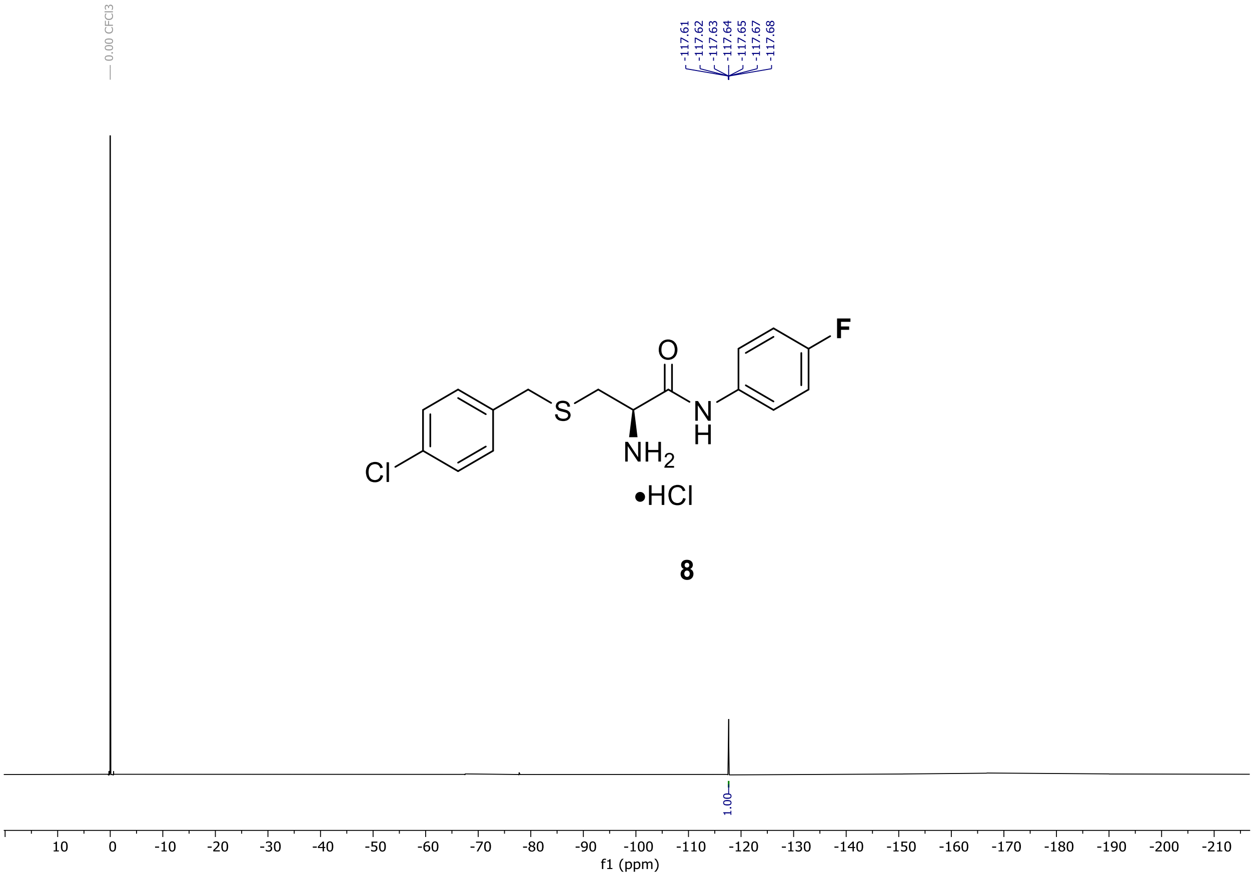

0.00 CFCl3
-117.61
-117.62
-117.63
-117.64
-117.65
-117.67
-117.68
F
O
S
N
H
$NH_2$
Cl
•HCl
**8**
1.00
10 0 -10 -20 -30 -40 -50 -60 -70 -80 -90 -100 -110 -120 -130 -140 -150 -160 -170 -180 -190 -200 -210
f1 (ppm)

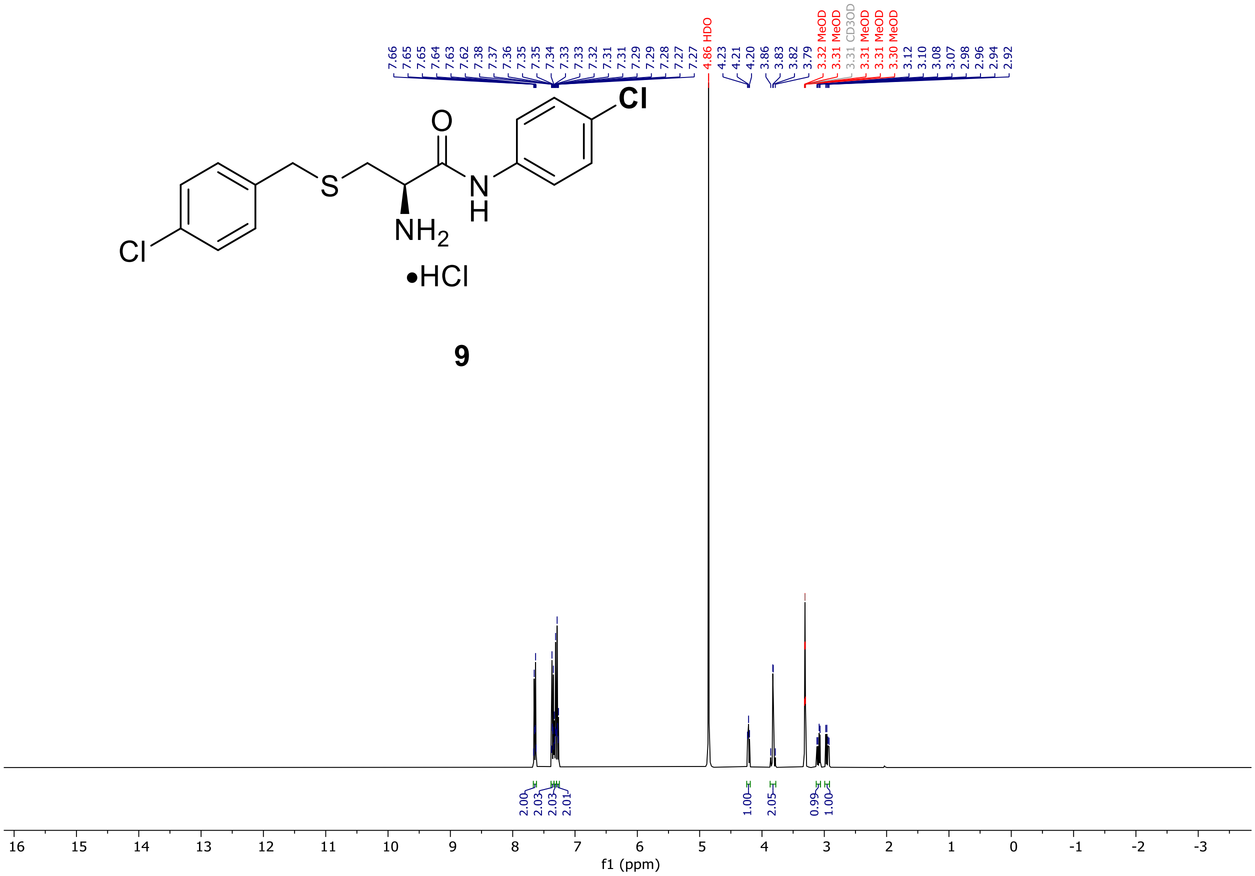

7.66
7.65
7.65
7.64
7.63
7.62
7.38
7.37
7.36
7.35
7.35
7.34
7.33
7.33
7.32
7.31
7.31
7.29
7.29
7.28
7.27
7.27
4.86 HDO
4.23
4.21
4.20
3.86
3.83
3.82
3.79
3.32 MeOD
3.31 MeOD
3.31 CD3OD
3.31 MeOD
3.31 MeOD
3.30 MeOD
3.12
3.10
3.08
3.07
2.98
2.96
2.94
2.92
Cl
O
S
N
H
$NH_2$
Cl
•HCl
**9**
2.00
2.03
2.03
2.01
1.00
2.05
0.99
1.00
16 15 14 13 12 11 10 9 8 7 6 5 4 3 2 1 0 -1 -2 -3
f1 (ppm)

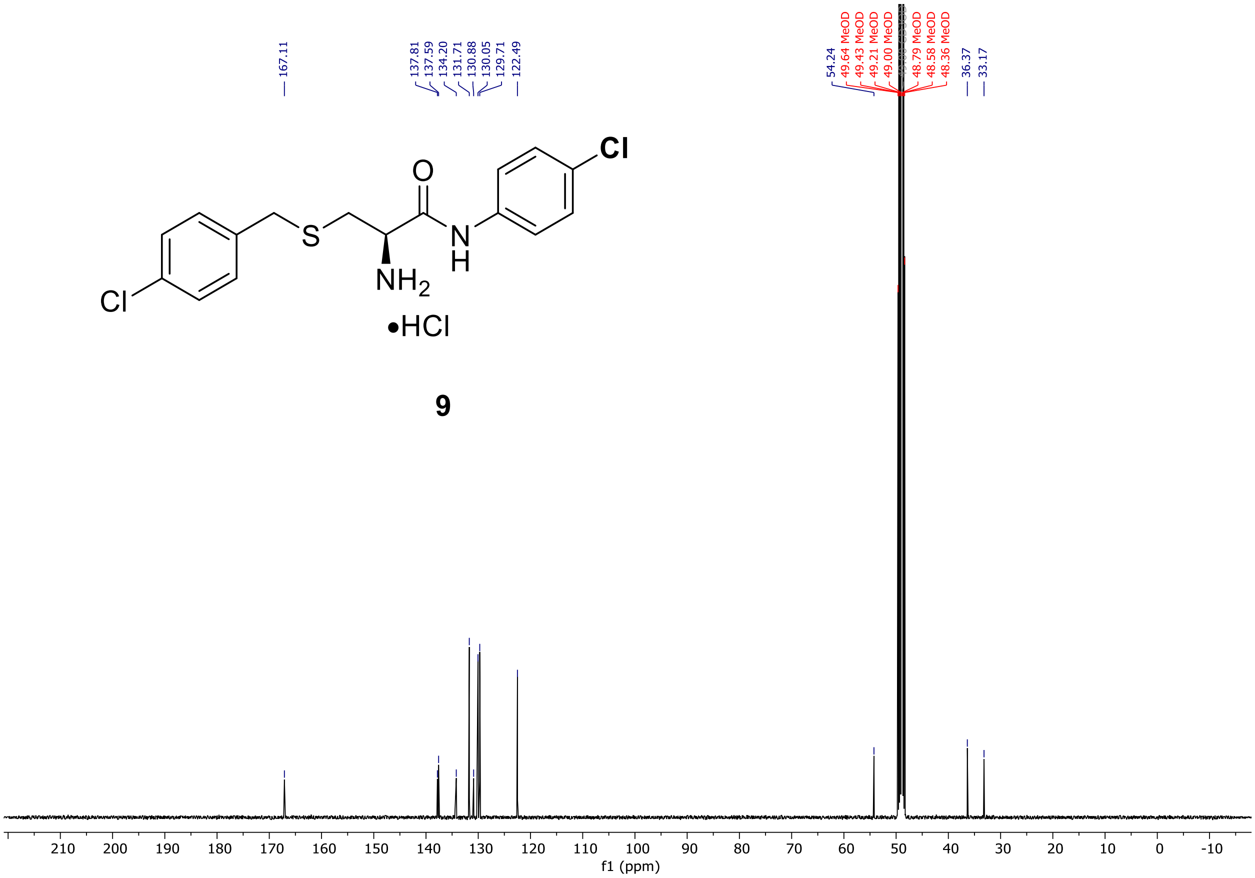

167.11
137.81
137.59
134.20
131.71
130.88
130.05
129.71
122.49
54.24
49.64 MeOD
49.43 MeOD
49.21 MeOD
49.00 MeOD
49.00 CD3OD
48.79 MeOD
48.58 MeOD
48.36 MeOD
36.37
33.17
Cl
S
O
$NH_2$
N
H
Cl
•HCl
9
210 200 190 180 170 160 150 140 130 120 110 100 90 80 70 60 50 40 30 20 10 0 -10
f1 (ppm)

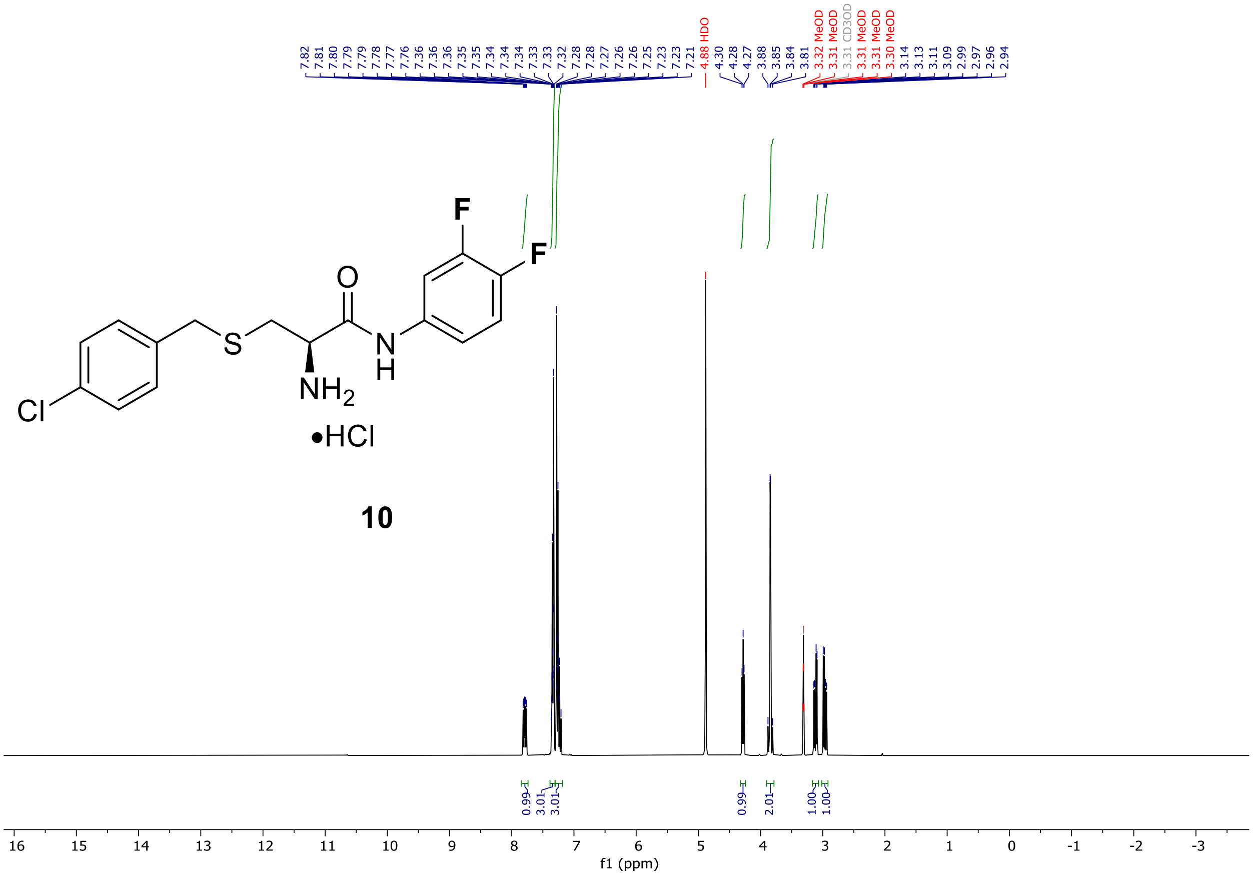

7.82
7.81
7.80
7.79
7.79
7.78
7.77
7.76
7.36
7.36
7.36
7.35
7.35
7.34
7.34
7.34
7.33
7.33
7.32
7.28
7.28
7.27
7.26
7.26
7.25
7.23
7.23
7.21
4.88 HDO
4.30
4.28
4.27
3.88
3.85
3.84
3.81
3.32 MeOD
3.31 MeOD
3.31 CD3OD
3.31 MeOD
3.31 MeOD
3.30 MeOD
3.14
3.13
3.11
3.09
2.99
2.97
2.96
2.94
F
F
O
S
N
H
$NH_2$
Cl
•HCl
**10**
0.99
3.01
3.01
0.99
2.01
1.00
1.00
16 15 14 13 12 11 10 9 8 7 6 5 4 3 2 1 0 -1 -2 -3
f1 (ppm)

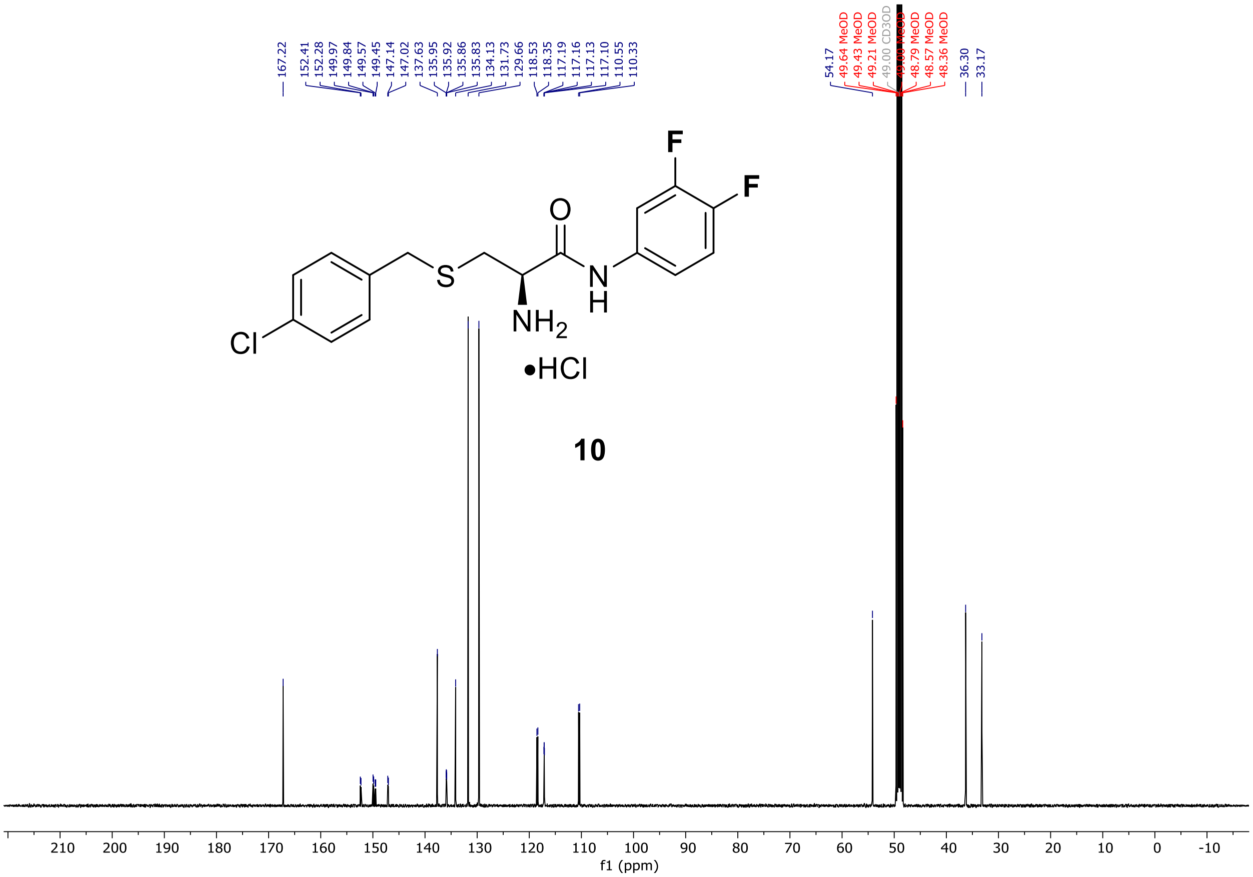

167.22
152.41
152.28
149.97
149.84
149.57
149.45
147.14
147.02
137.63
135.95
135.92
135.86
135.83
134.13
131.73
129.66
118.53
118.35
117.19
117.16
117.13
117.10
110.55
110.33
54.17
49.64 MeOD
49.43 MeOD
49.21 MeOD
49.00 CD3OD
49.00 MeOD
48.79 MeOD
48.57 MeOD
48.36 MeOD
36.30
33.17
F
F
O
S
N
H
$NH_2$
Cl
•HCl
**10**
210 200 190 180 170 160 150 140 130 120 110 100 90 80 70 60 50 40 30 20 10 0 -10
f1 (ppm)

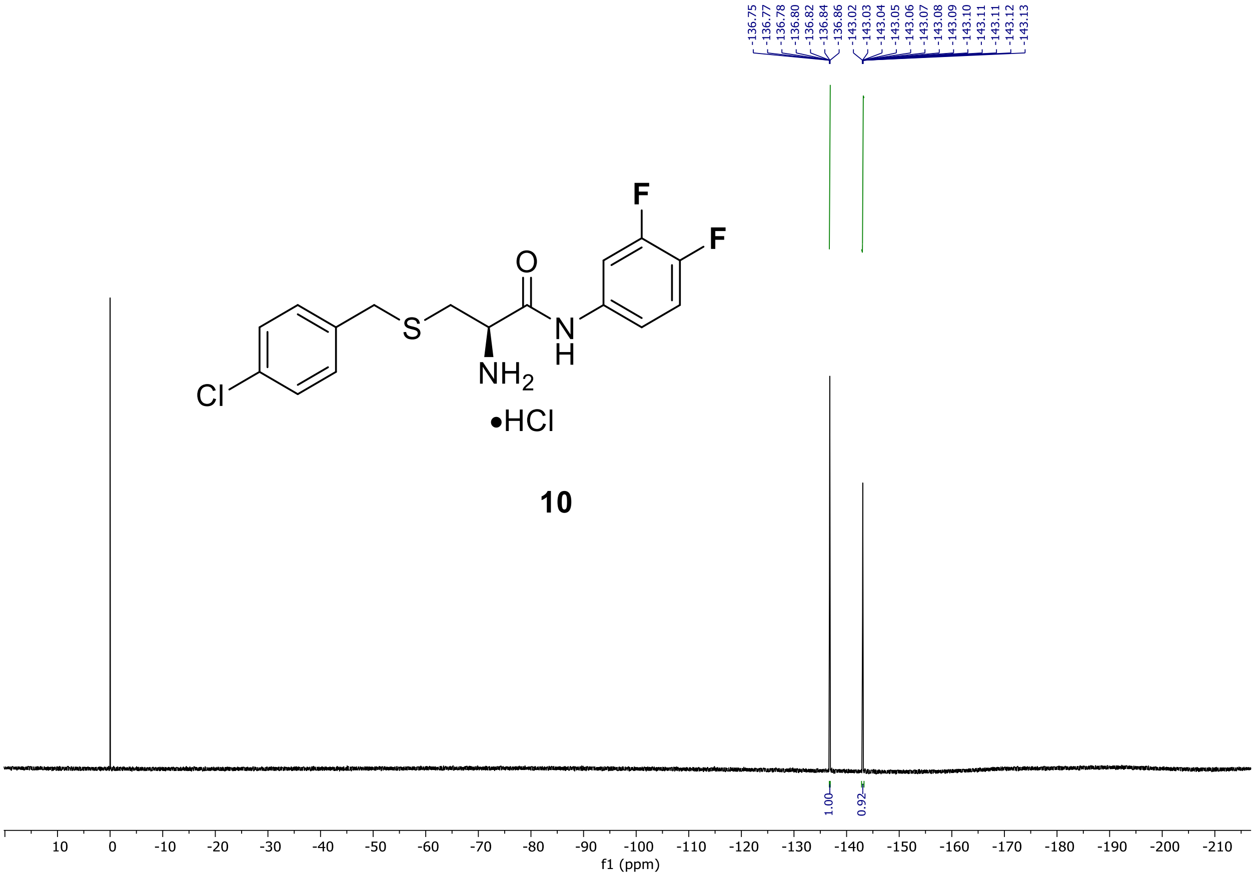

-136.75
-136.77
-136.78
-136.80
-136.82
-136.84
-136.86
-143.02
-143.03
-143.04
-143.05
-143.06
-143.07
-143.08
-143.09
-143.10
-143.11
-143.11
-143.12
-143.13
F
F
O
S
N
H
$NH_2$
Cl
•HCl
**10**
1.00
0.92
10 0 -10 -20 -30 -40 -50 -60 -70 -80 -90 -100 -110 -120 -130 -140 -150 -160 -170 -180 -190 -200 -210
f1 (ppm)

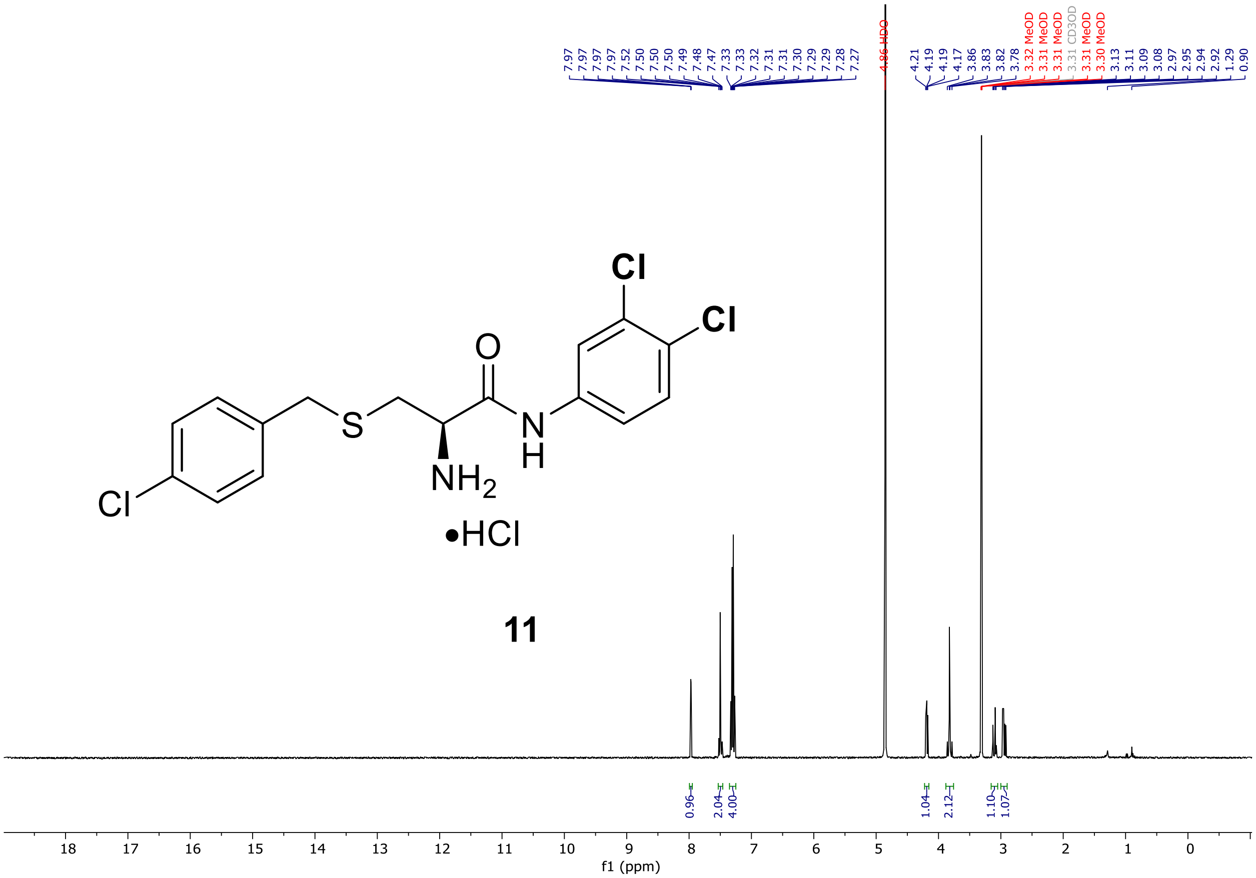

7.97
7.97
7.97
7.97
7.52
7.50
7.50
7.50
7.49
7.48
7.47
7.33
7.33
7.32
7.31
7.31
7.30
7.29
7.29
7.28
7.27
4.86 HDO
4.21
4.19
4.19
4.17
3.86
3.83
3.82
3.78
3.32 MeOD
3.31 MeOD
3.31 MeOD
3.31 CD3OD
3.31 MeOD
3.30 MeOD
3.13
3.11
3.09
3.08
2.97
2.95
2.94
2.92
1.29
0.90
Cl
Cl
O
S
N
H
$NH_2$
Cl
•HCl
**11**
0.96
2.04
4.00
1.04
2.12
1.10
1.07
18 17 16 15 14 13 12 11 10 9 8 7 6 5 4 3 2 1 0
f1 (ppm)

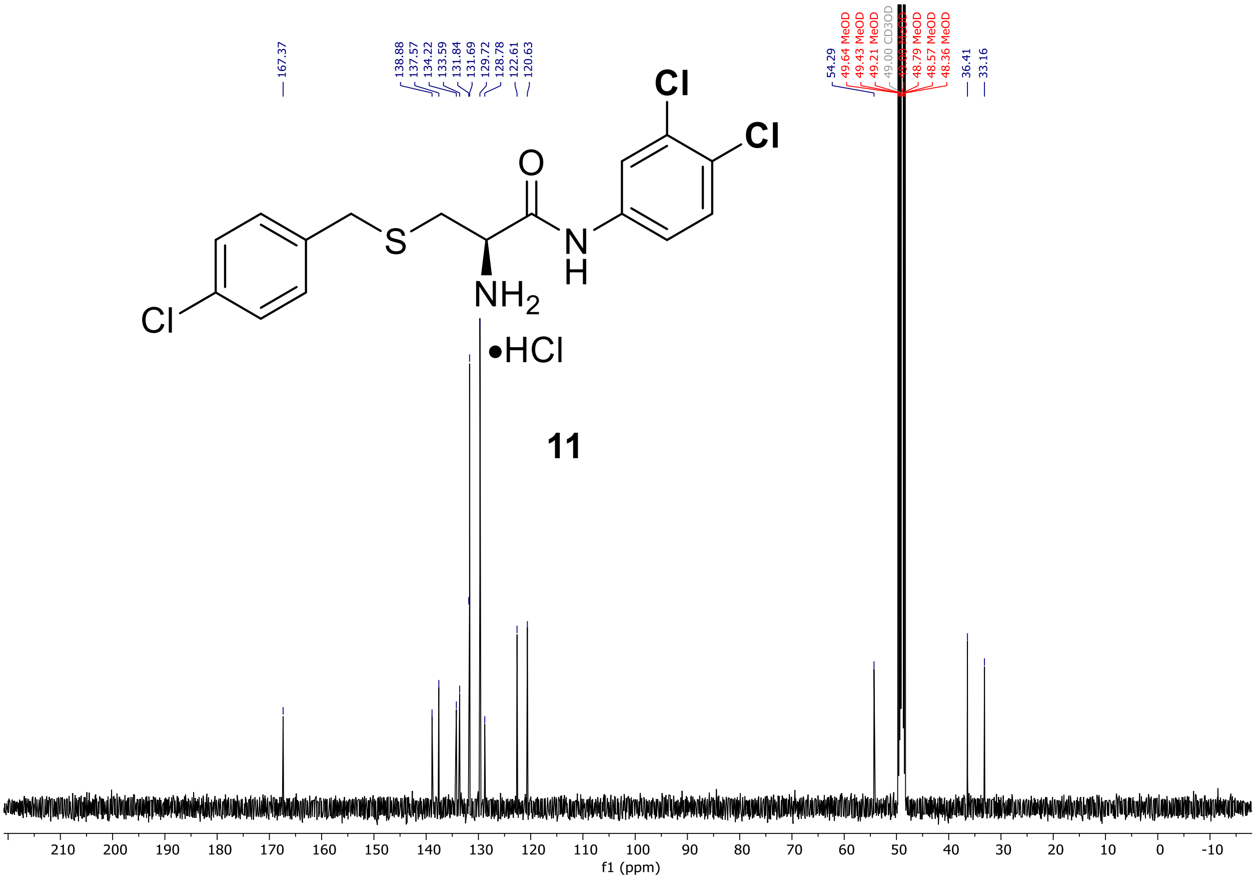

167.37
138.88
137.57
134.22
133.59
131.84
131.69
129.72
128.78
122.61
120.63
54.29
49.64 MeOD
49.43 MeOD
49.21 MeOD
49.00 CD3OD
49.00 MeOD
48.79 MeOD
48.57 MeOD
48.36 MeOD
36.41
33.16
Cl
Cl
O
S
N
H
$NH_2$
Cl
•HCl
**11**
210 200 190 180 170 160 150 140 130 120 110 100 90 80 70 60 50 40 30 20 10 0 -10
f1 (ppm)

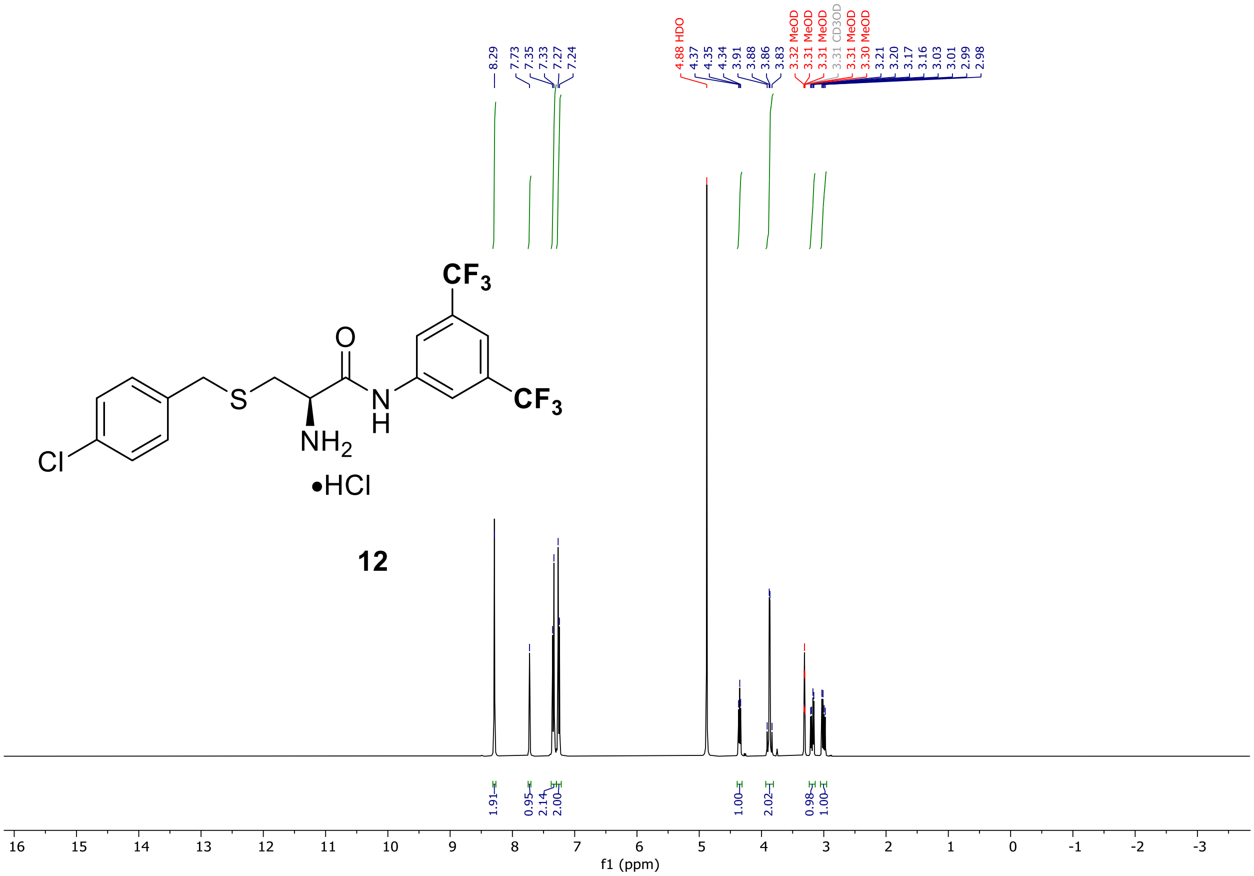

8.29
7.73
7.35
7.33
7.27
7.24
4.88 HDO
4.37
4.35
4.34
3.91
3.88
3.86
3.83
3.32 MeOD
3.31 MeOD
3.31 MeOD
3.31 CD3OD
3.31 MeOD
3.30 MeOD
3.21
3.20
3.17
3.16
3.03
3.01
2.99
2.98
$CF_3$
$CF_3$
O
S
N
H
$NH_2$
Cl
•HCl
**12**
1.91
0.95
2.14
2.00
1.00
2.02
0.98
1.00
16 15 14 13 12 11 10 9 8 7 6 5 4 3 2 1 0 -1 -2 -3
f1 (ppm)

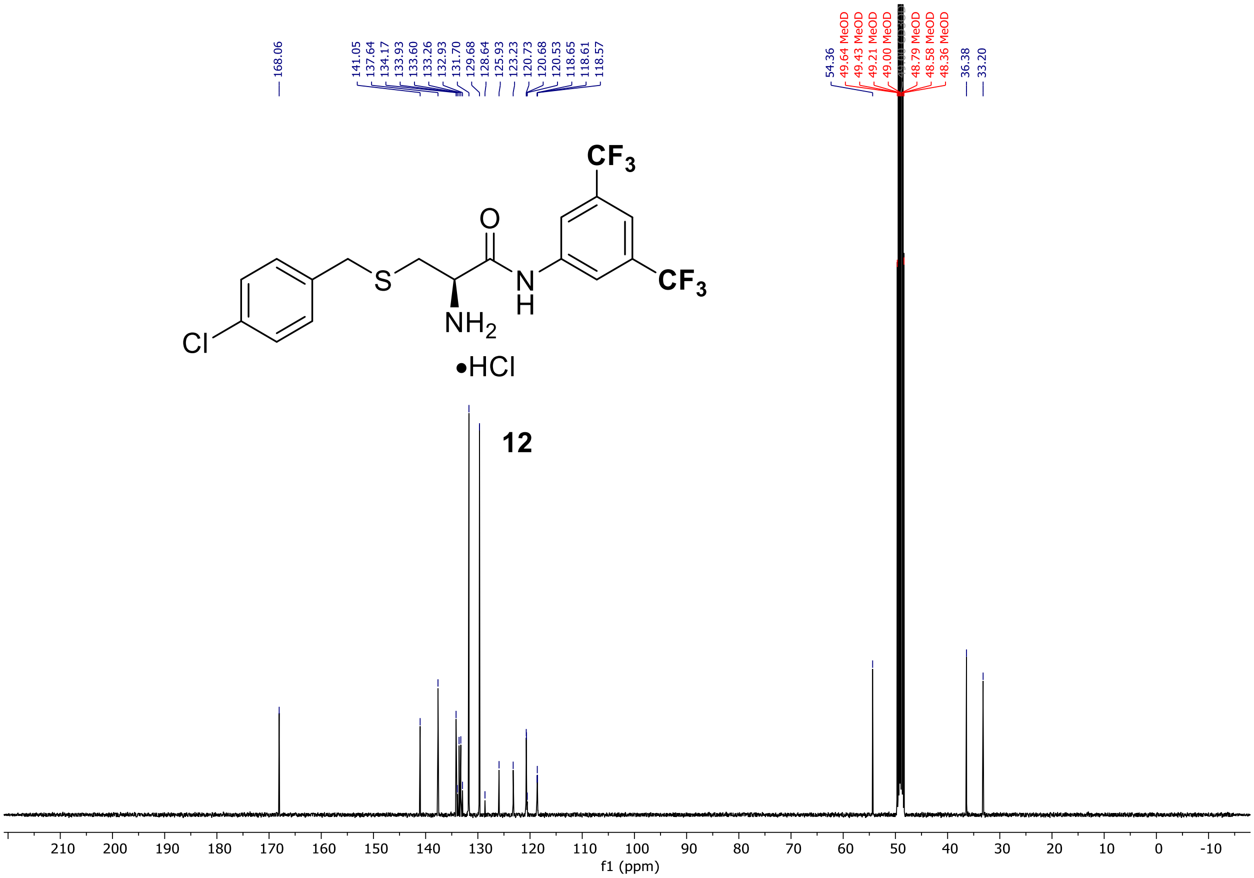

168.06
141.05
137.64
134.17
133.93
133.60
133.26
132.93
131.70
129.68
128.64
125.93
123.23
120.73
120.68
120.53
118.65
118.61
118.57
54.36
49.64 MeOD
49.43 MeOD
49.21 MeOD
49.00 MeOD
49.00 CD3OD
48.79 MeOD
48.58 MeOD
48.36 MeOD
36.38
33.20
$CF_3$
O
$CF_3$
S
N
H
$NH_2$
Cl
•HCl
**12**
210 200 190 180 170 160 150 140 130 120 110 100 90 80 70 60 50 40 30 20 10 0 -10
f1 (ppm)

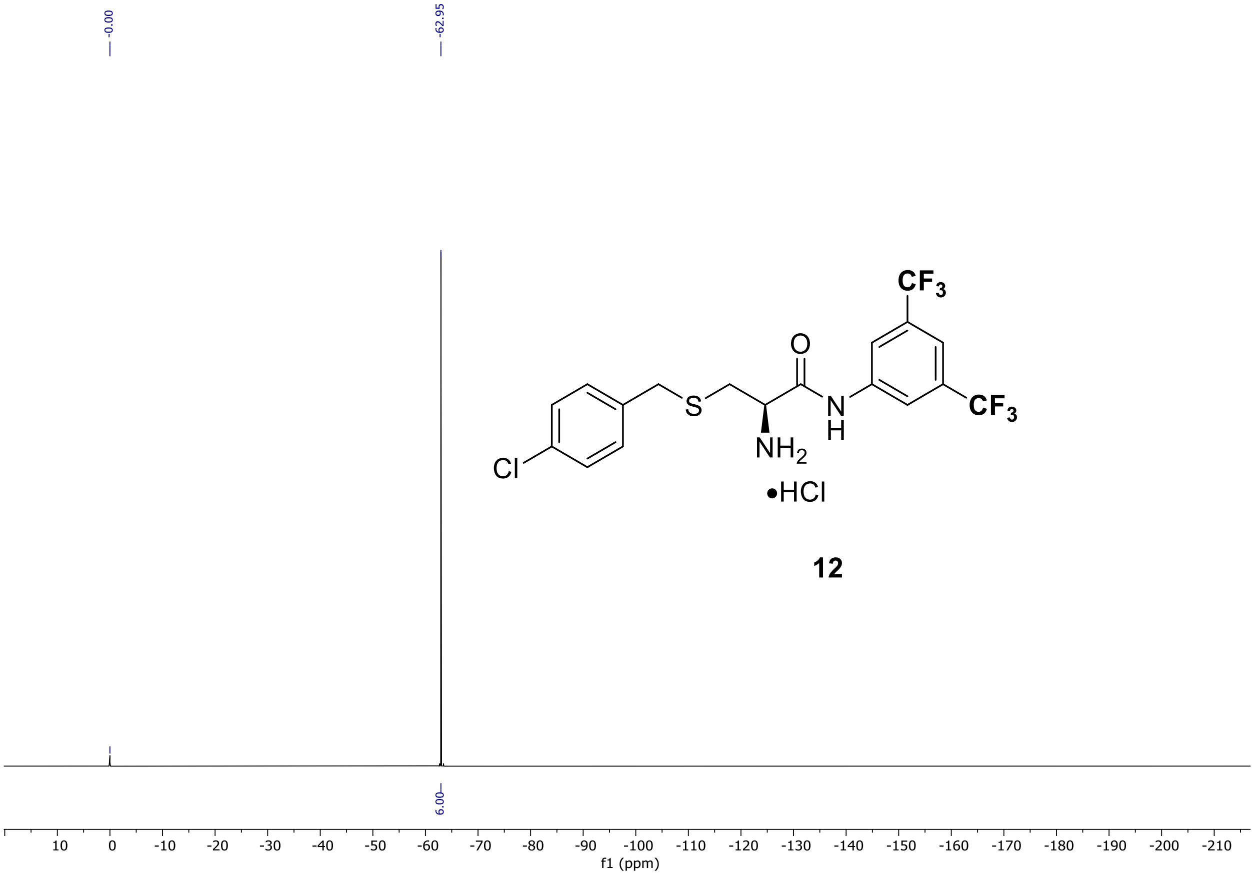

-0.00
-62.95
$CF_3$
O
S
N
H
$CF_3$
$NH_2$
Cl
•HCl
**12**
6.00
10 0 -10 -20 -30 -40 -50 -60 -70 -80 -90 -100 -110 -120 -130 -140 -150 -160 -170 -180 -190 -200 -210
f1 (ppm)

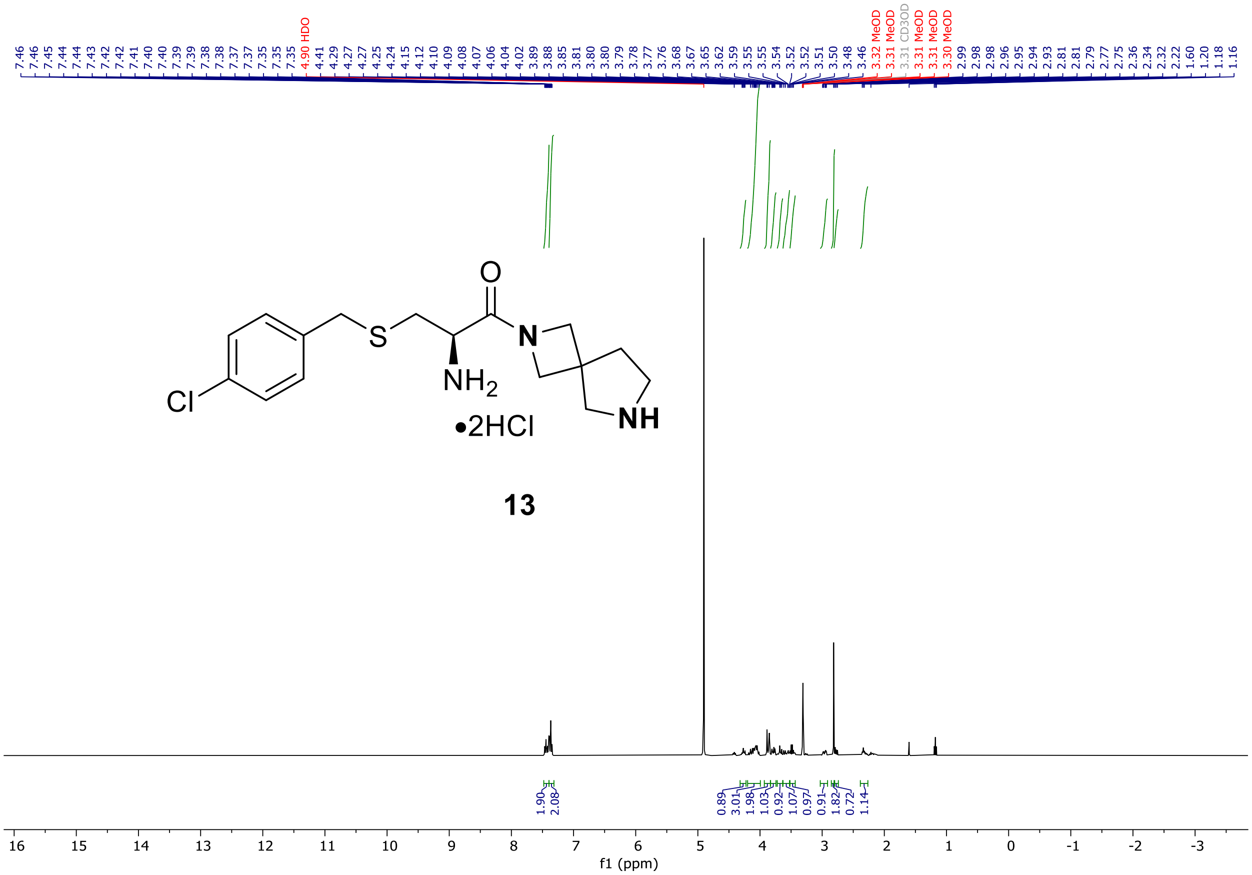

7.46
7.46
7.45
7.44
7.44
7.43
7.42
7.42
7.41
7.40
7.40
7.39
7.39
7.38
7.38
7.37
7.37
7.35
7.35
7.35
4.90 HDO
4.41
4.29
4.27
4.27
4.25
4.24
4.15
4.12
4.10
4.09
4.08
4.07
4.06
4.04
4.02
3.89
3.88
3.85
3.81
3.80
3.80
3.79
3.78
3.77
3.76
3.68
3.67
3.65
3.62
3.59
3.55
3.55
3.54
3.52
3.52
3.51
3.50
3.48
3.46
3.32 MeOD
3.31 MeOD
3.31 CD3OD
3.31 MeOD
3.31 MeOD
3.30 MeOD
2.99
2.98
2.98
2.96
2.95
2.94
2.93
2.81
2.81
2.79
2.77
2.75
2.36
2.34
2.32
2.22
1.60
1.20
1.18
1.16
O
S
N
$NH_2$
Cl
NH
•2HCl
**13**
1.90
2.08
0.89
3.01
1.98
1.03
0.92
1.07
0.97
0.91
1.82
0.72
1.14
16 15 14 13 12 11 10 9 8 7 6 5 4 3 2 1 0 -1 -2 -3
f1 (ppm)

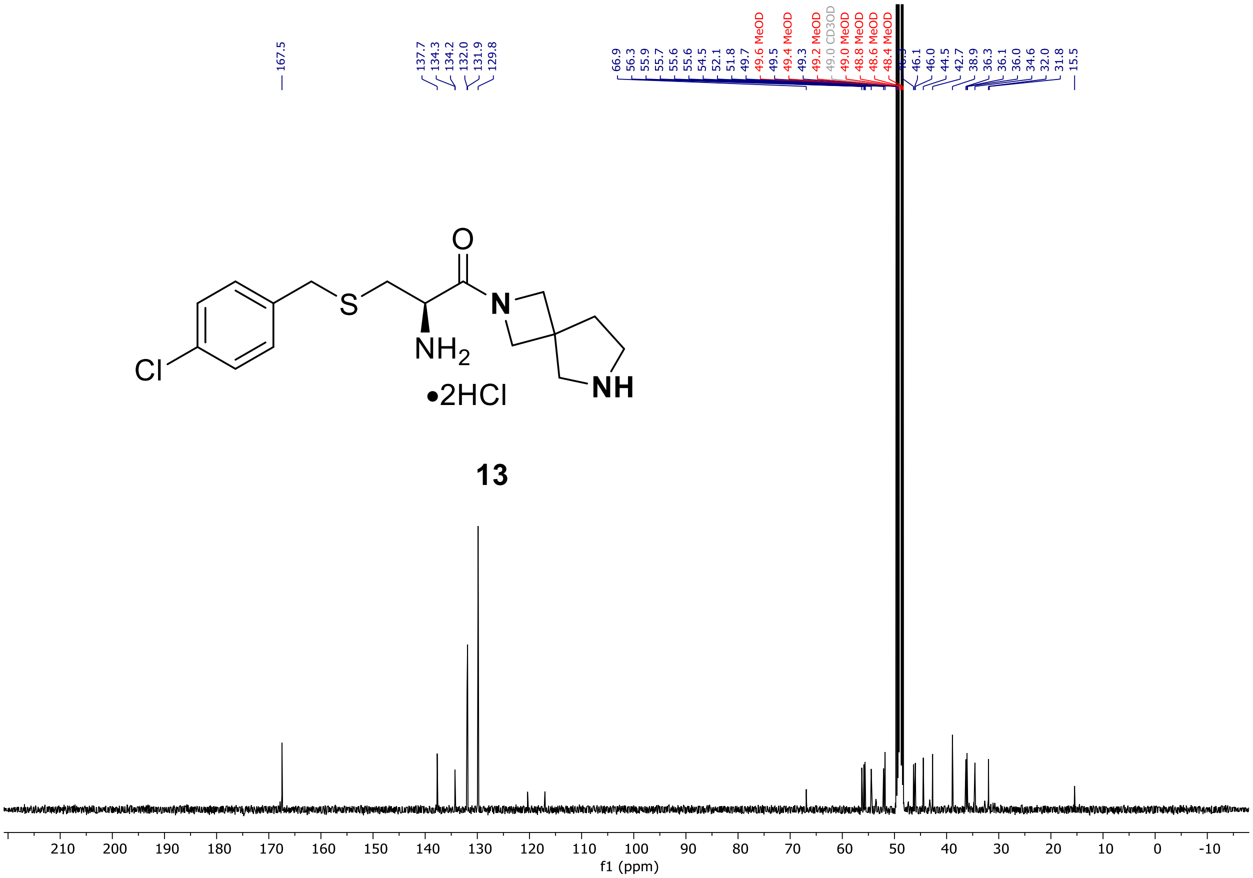

167.5
137.7
134.3
134.2
132.0
131.9
129.8
66.9
56.3
55.9
55.7
55.6
55.6
54.5
52.1
51.8
49.7
49.6 MeOD
49.5
49.4 MeOD
49.3
49.2 MeOD
49.0 CD3OD
49.0 MeOD
48.8 MeOD
48.6 MeOD
48.4 MeOD
46.3
46.1
46.0
44.5
42.7
38.9
36.3
36.1
36.0
34.6
32.0
31.8
15.5
O
S
N
$NH_2$
Cl
NH
•2HCl
**13**
210 200 190 180 170 160 150 140 130 120 110 100 90 80 70 60 50 40 30 20 10 0 -10
f1 (ppm)

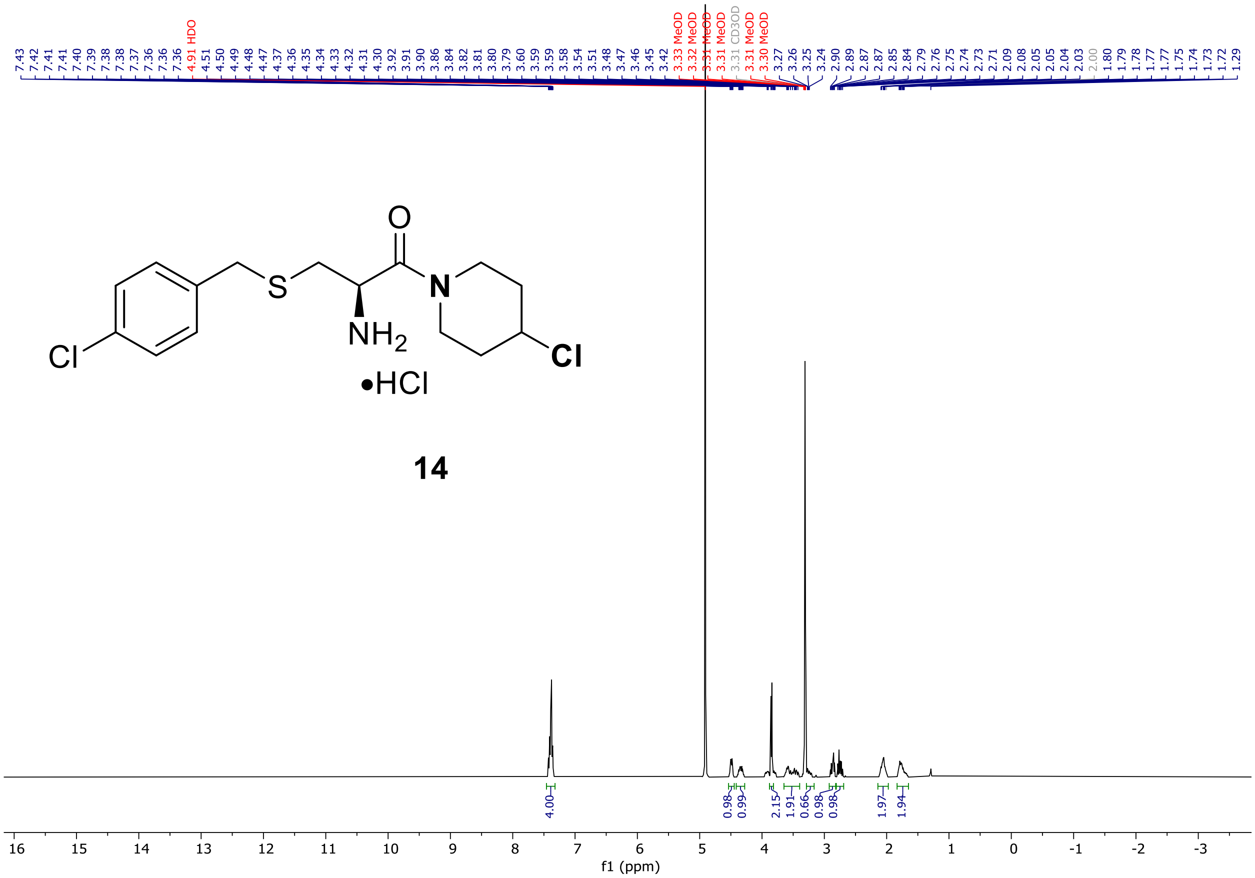

7.43
7.42
7.41
7.41
7.40
7.39
7.38
7.38
7.37
7.36
7.36
7.36
4.91 HDO
4.51
4.50
4.49
4.48
4.47
4.37
4.36
4.35
4.34
4.33
4.32
4.31
4.30
3.92
3.91
3.90
3.86
3.84
3.82
3.81
3.80
3.79
3.60
3.59
3.59
3.58
3.54
3.51
3.48
3.47
3.46
3.45
3.42
3.33 MeOD
3.32 MeOD
3.31 MeOD
3.31 MeOD
3.31 CD3OD
3.31 MeOD
3.30 MeOD
3.27
3.26
3.25
3.24
2.90
2.89
2.87
2.87
2.85
2.84
2.79
2.76
2.75
2.74
2.73
2.71
2.09
2.08
2.05
2.05
2.04
2.03
2.00
1.80
1.79
1.78
1.77
1.77
1.75
1.74
1.73
1.72
1.29
O
S
N
$NH_2$
Cl
Cl
•HCl
14
4.00
0.98
0.99
2.15
1.91
0.66
0.98
0.98
1.97
1.94
16 15 14 13 12 11 10 9 8 7 6 5 4 3 2 1 0 -1 -2 -3
f1 (ppm)

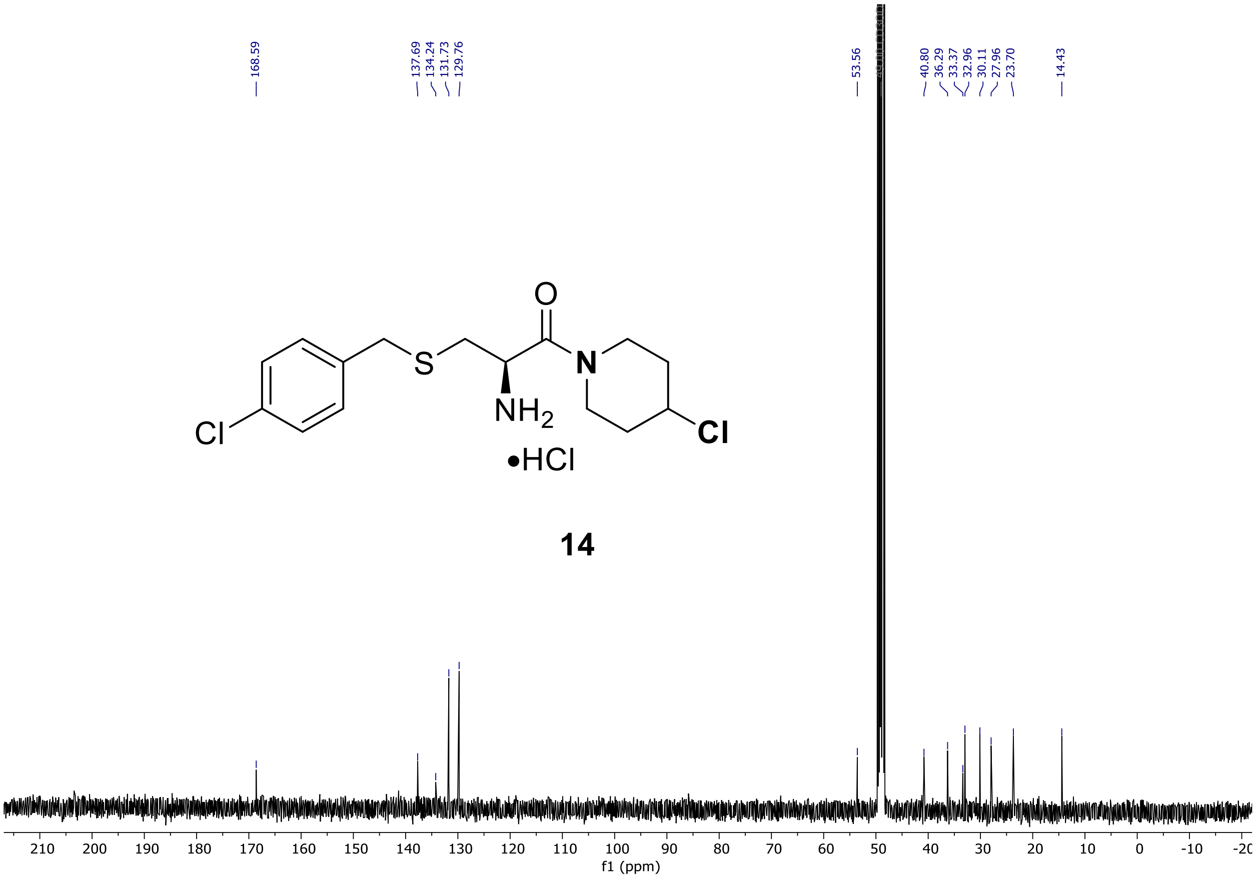

168.59
137.69
134.24
131.73
129.76
53.56
49.00 CD3OD
40.80
36.29
33.37
32.96
30.11
27.96
23.70
14.43
O
S
N
$NH_2$
Cl
Cl
•HCl
**14**
210 200 190 180 170 160 150 140 130 120 110 100 90 80 70 60 50 40 30 20 10 0 -10 -20
f1 (ppm)

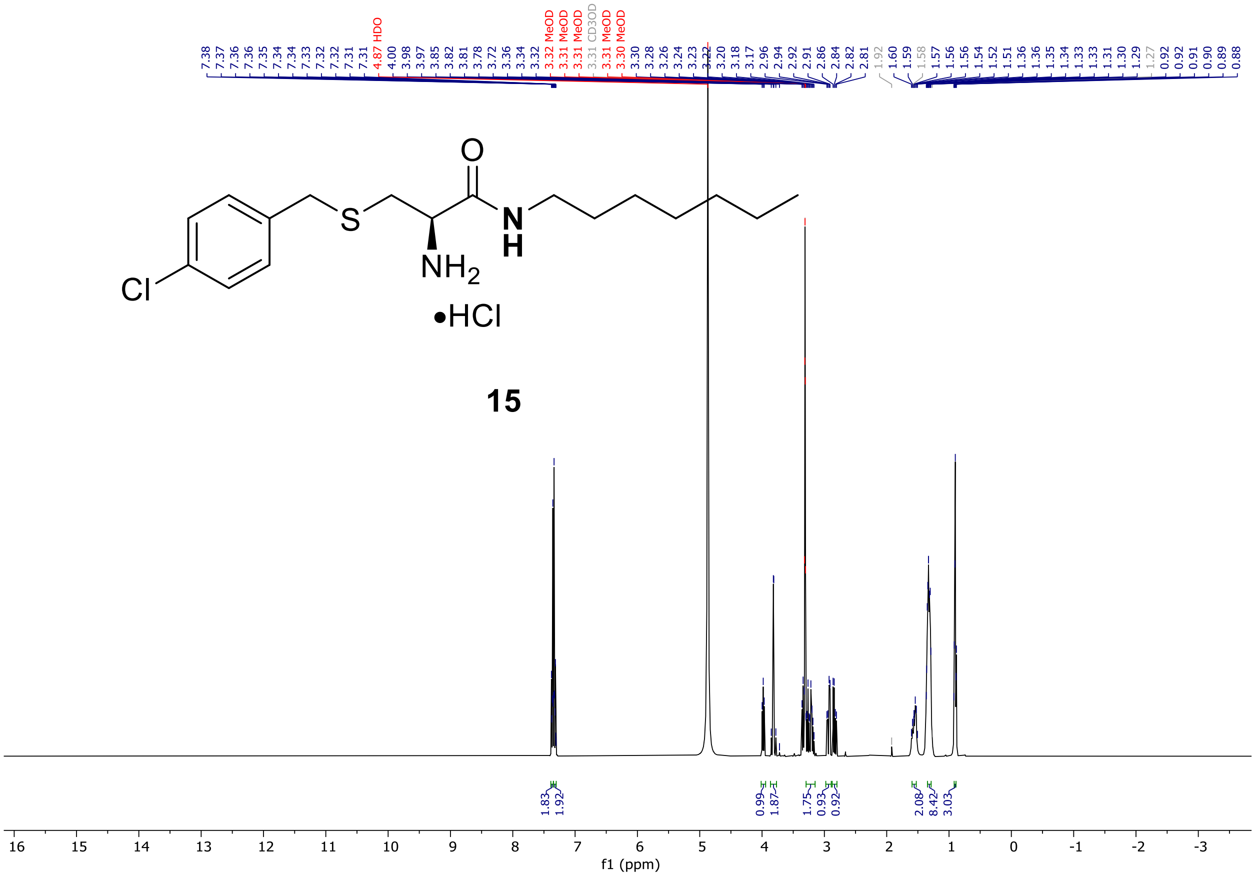

7.38
7.37
7.36
7.36
7.35
7.34
7.34
7.33
7.32
7.32
7.31
7.31
4.87 HDO
4.00
3.98
3.97
3.85
3.82
3.81
3.78
3.72
3.36
3.34
3.32
3.32 MeOD
3.31 MeOD
3.31 MeOD
3.31 CD3OD
3.31 MeOD
3.30 MeOD
3.30
3.28
3.26
3.24
3.23
3.22
3.20
3.18
3.17
2.96
2.94
2.92
2.91
2.86
2.84
2.82
2.81
1.92
1.60
1.59
1.58
1.57
1.56
1.56
1.54
1.52
1.51
1.36
1.36
1.35
1.34
1.33
1.33
1.31
1.30
1.29
1.27
0.92
0.92
0.91
0.90
0.89
0.88
O
S
N
H
$NH_2$
Cl
•HCl
**15**
1.83
1.92
0.99
1.87
1.75
0.93
0.92
2.08
8.42
3.03
16 15 14 13 12 11 10 9 8 7 6 5 4 3 2 1 0 -1 -2 -3
f1 (ppm)

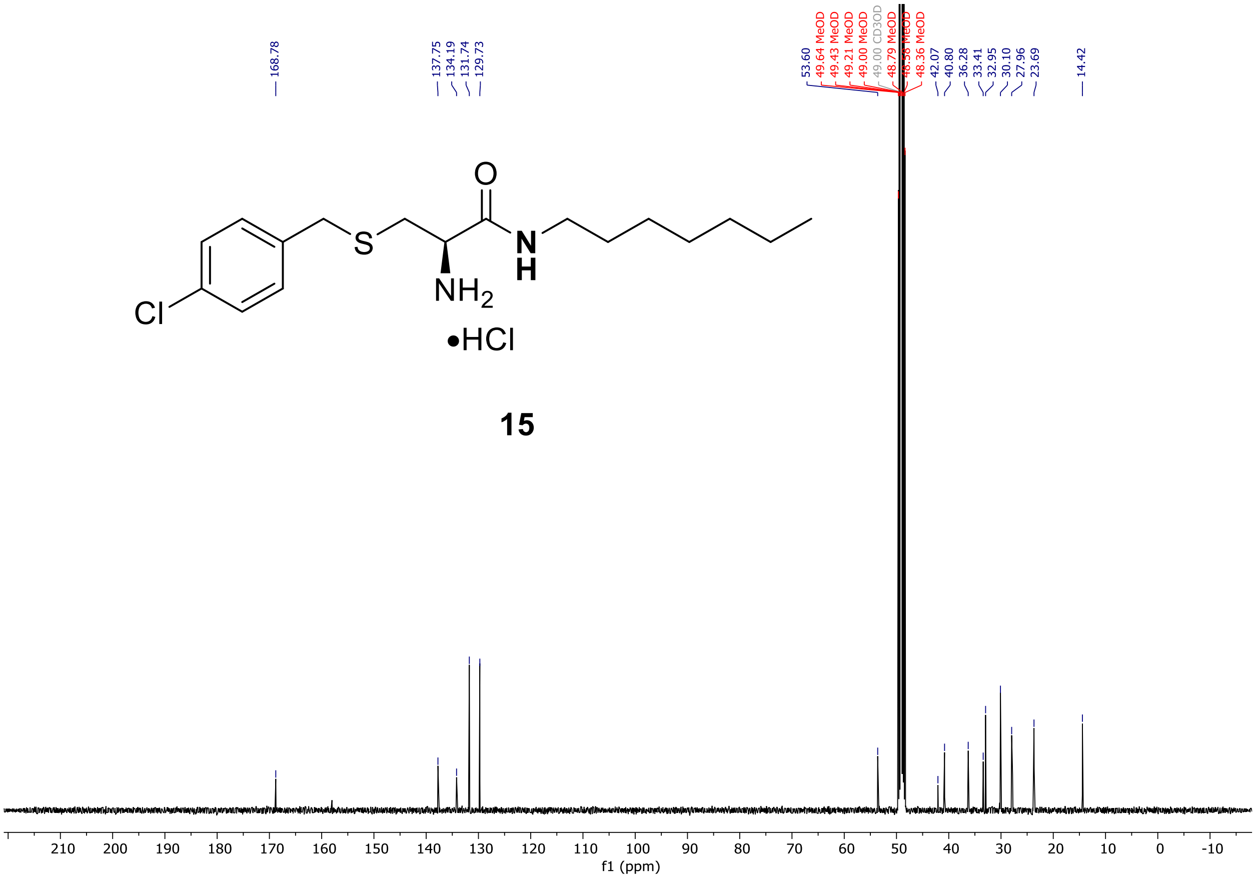

168.78
137.75
134.19
131.74
129.73
53.60
49.64 MeOD
49.43 MeOD
49.21 MeOD
49.00 MeOD
49.00 CD3OD
48.79 MeOD
48.58 MeOD
48.36 MeOD
42.07
40.80
36.28
33.41
32.95
30.10
27.96
23.69
14.42
O
S
N
H
$NH_2$
Cl
•HCl
**15**
210 200 190 180 170 160 150 140 130 120 110 100 90 80 70 60 50 40 30 20 10 0 -10
f1 (ppm)

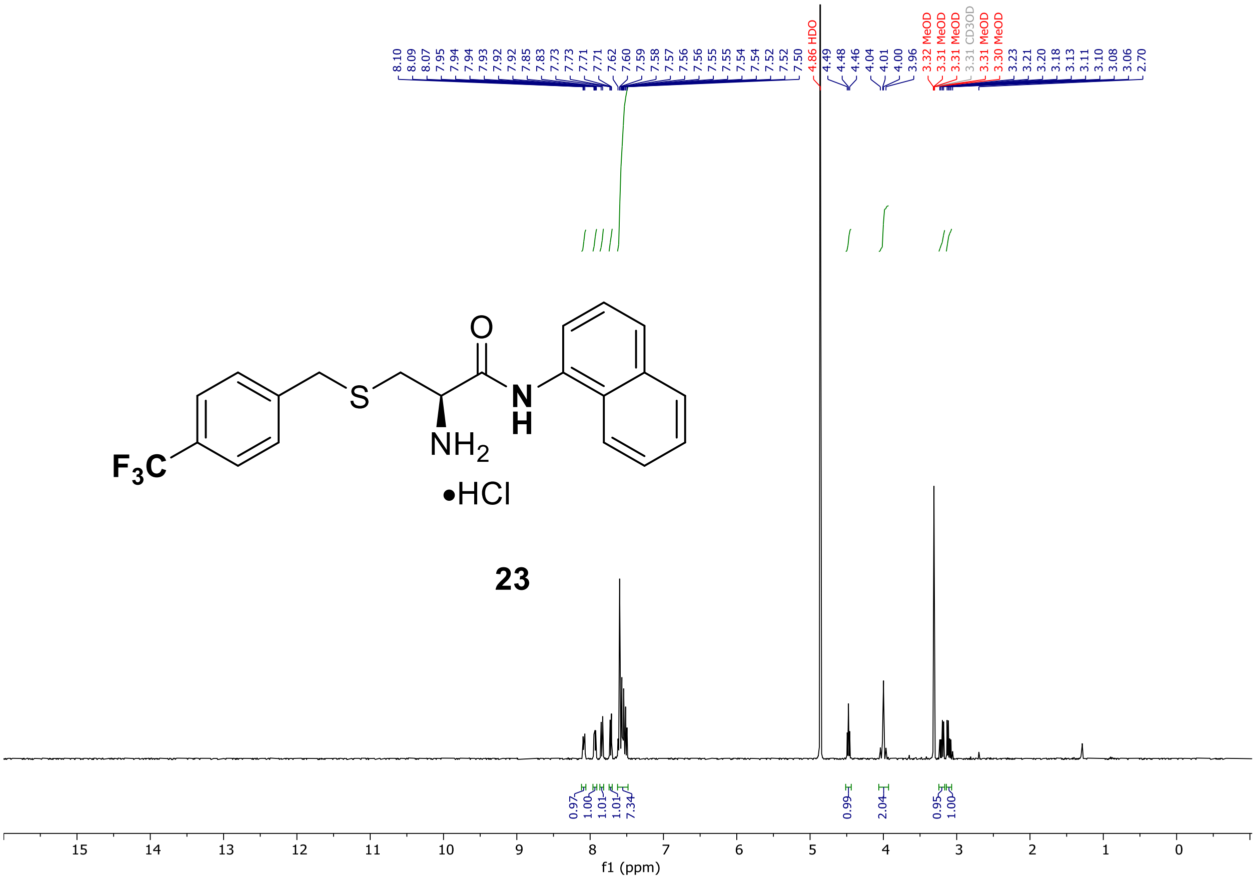

8.10
8.09
8.07
7.95
7.94
7.94
7.93
7.92
7.92
7.85
7.83
7.73
7.73
7.71
7.71
7.62
7.60
7.59
7.58
7.57
7.56
7.56
7.55
7.55
7.54
7.54
7.52
7.52
7.50
4.86 HDO
4.49
4.48
4.46
4.04
4.01
4.00
3.96
3.32 MeOD
3.31 MeOD
3.31 MeOD
3.31 CD3OD
3.31 MeOD
3.30 MeOD
3.23
3.21
3.20
3.18
3.13
3.11
3.10
3.08
3.06
2.70
O
S
N
H
$NH_2$
$F_3C$
•HCl
23
0.97
1.00
1.01
1.01
7.34
0.99
2.04
0.95
1.00
15 14 13 12 11 10 9 8 7 6 5 4 3 2 1 0
f1 (ppm)

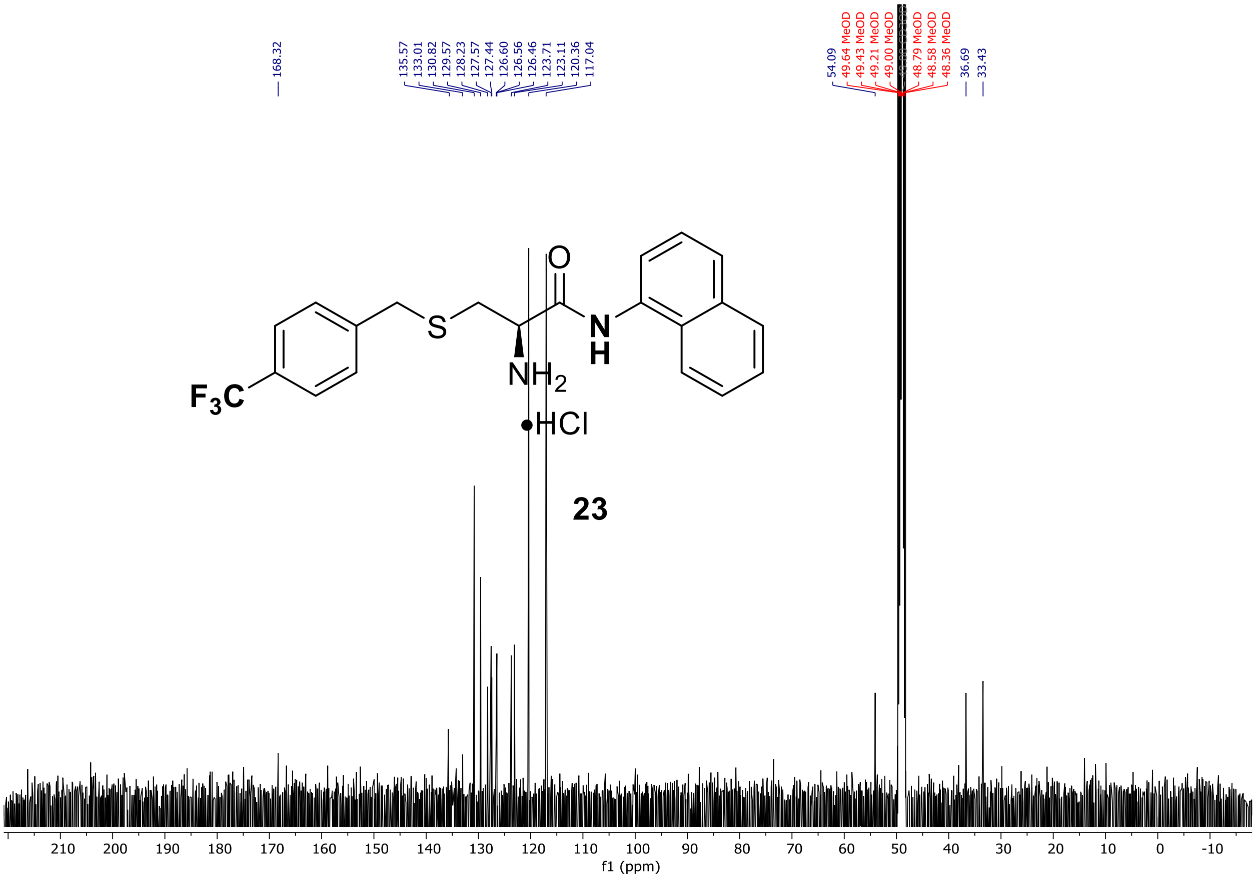

168.32
135.57
133.01
130.82
129.57
128.23
127.57
127.44
126.60
126.56
126.46
123.71
123.11
120.36
117.04
54.09
49.64 MeOD
49.43 MeOD
49.21 MeOD
49.00 MeOD
49.00 CD3OD
48.79 MeOD
48.58 MeOD
48.36 MeOD
36.69
33.43
O
S
N
H
$NH_2$
$F_3C$
•HCl
23
210 200 190 180 170 160 150 140 130 120 110 100 90 80 70 60 50 40 30 20 10 0 -10
f1 (ppm)

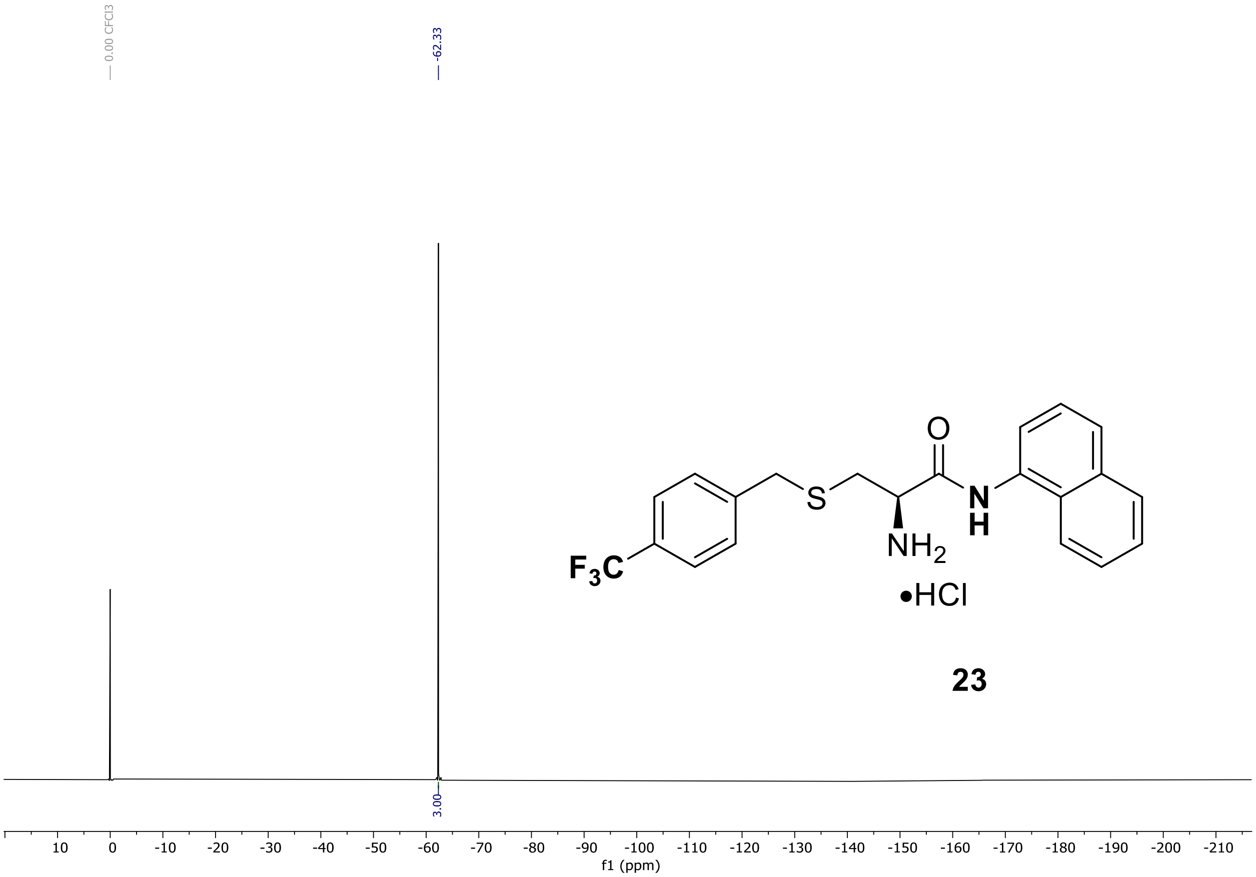

0.00 CFCl3
-62.33
3.00
$F_3C$
S
O
$NH_2$
N
H
•HCl
**23**
10 0 -10 -20 -30 -40 -50 -60 -70 -80 -90 -100 -110 -120 -130 -140 -150 -160 -170 -180 -190 -200 -210
f1 (ppm)

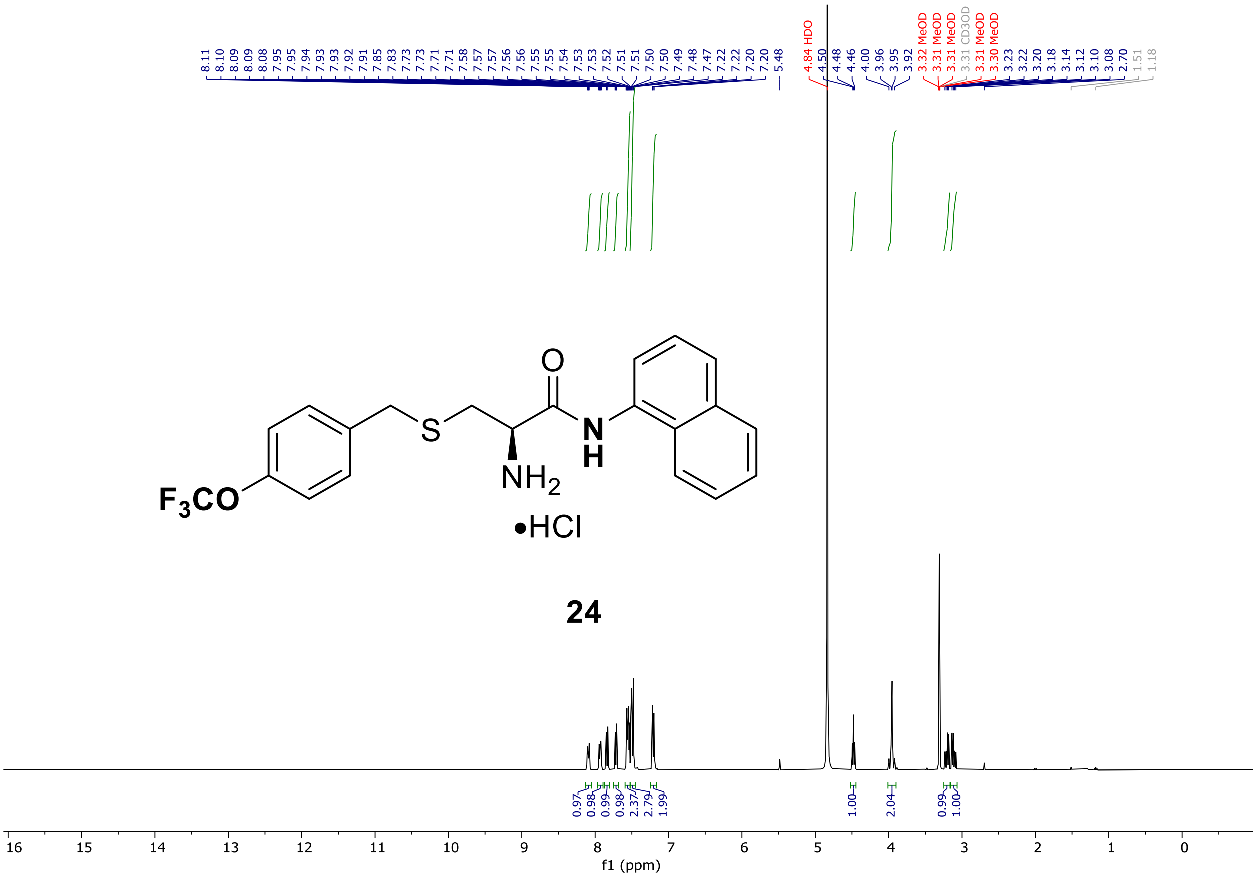

8.11
8.10
8.09
8.09
8.08
7.95
7.95
7.94
7.93
7.93
7.92
7.91
7.85
7.83
7.73
7.73
7.71
7.71
7.58
7.57
7.57
7.56
7.56
7.55
7.55
7.54
7.53
7.53
7.52
7.51
7.51
7.50
7.50
7.49
7.48
7.47
7.22
7.22
7.20
7.20
5.48
4.84 HDO
4.50
4.48
4.46
4.00
3.96
3.95
3.92
3.32 MeOD
3.31 MeOD
3.31 MeOD
3.31 CD3OD
3.31 MeOD
3.30 MeOD
3.23
3.22
3.20
3.18
3.14
3.12
3.10
3.08
2.70
1.51
1.18
O
S
**N**
**H**
$NH_2$
**$F_3CO$**
•HCl
**24**
0.97
0.98
0.99
0.98
2.37
2.79
1.99
1.00
2.04
0.99
1.00
16 15 14 13 12 11 10 9 8 7 6 5 4 3 2 1 0
f1 (ppm)

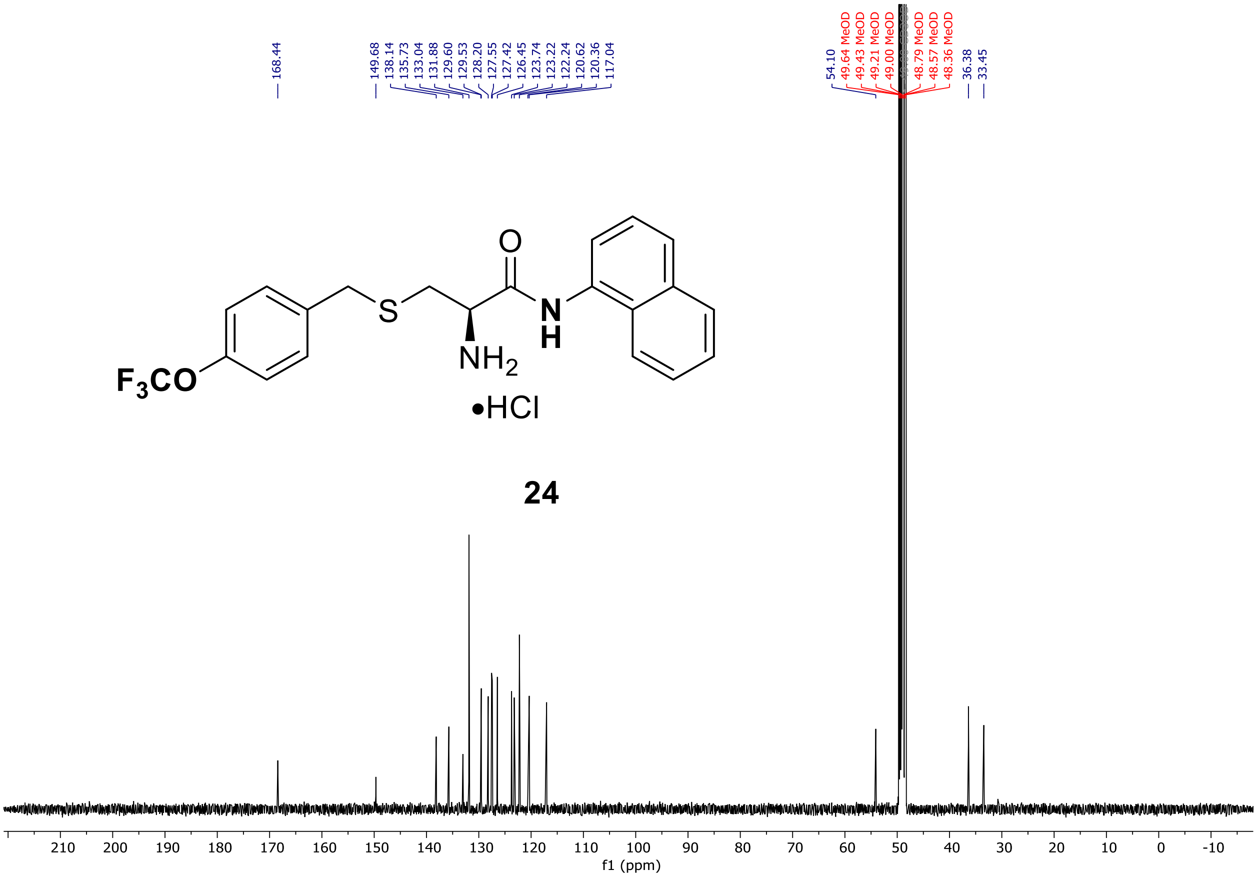

168.44
149.68
138.14
135.73
133.04
131.88
129.60
129.53
128.20
127.55
127.42
126.45
123.74
123.22
122.24
120.62
120.36
117.04
54.10
49.64 MeOD
49.43 MeOD
49.21 MeOD
49.00 MeOD
49.00 CD3OD
48.79 MeOD
48.57 MeOD
48.36 MeOD
36.38
33.45
$F_3CO$
S
O
$NH_2$
•HCl
N
H
**24**
210 200 190 180 170 160 150 140 130 120 110 100 90 80 70 60 50 40 30 20 10 0 -10
f1 (ppm)

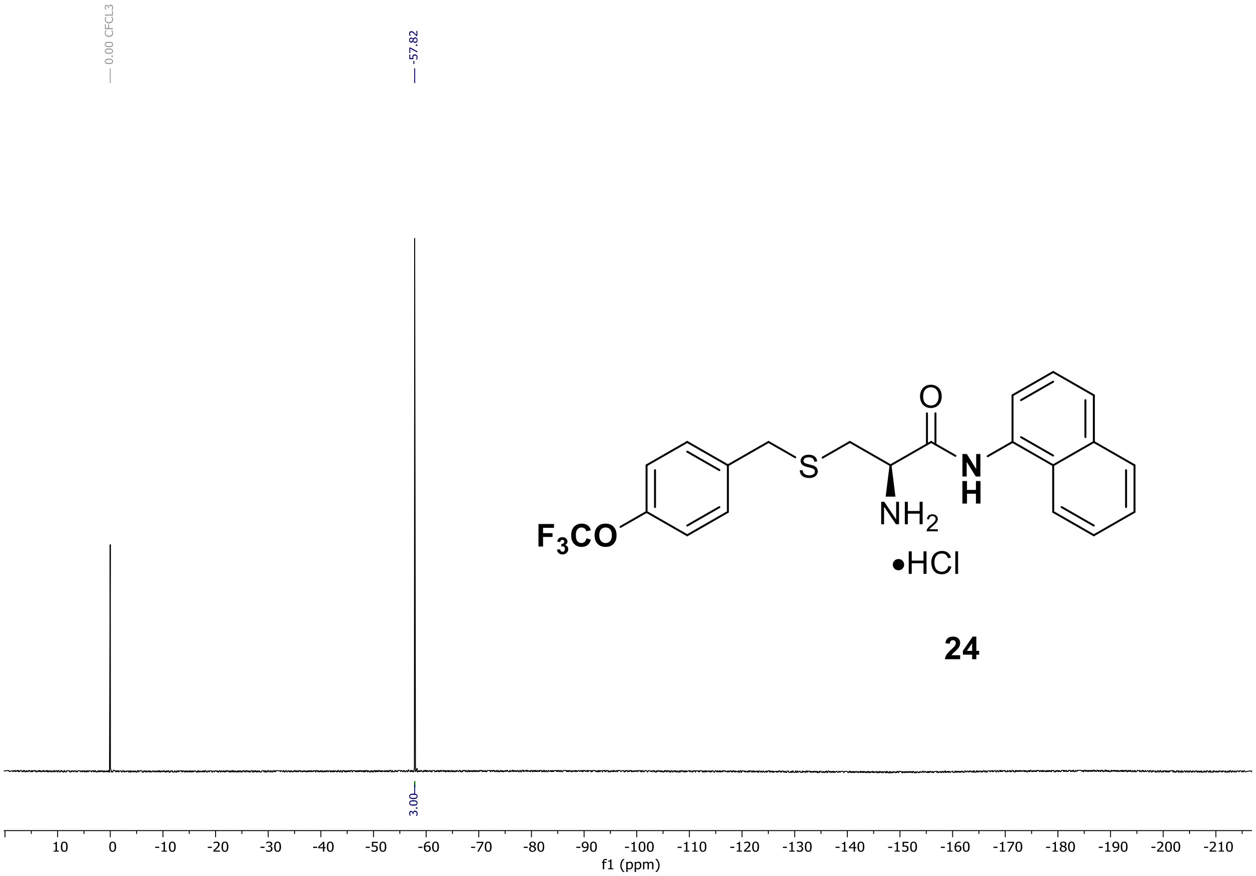

0.00 CFCL3
-57.82
3.00
10 0 -10 -20 -30 -40 -50 -60 -70 -80 -90 -100 -110 -120 -130 -140 -150 -160 -170 -180 -190 -200 -210
f1 (ppm)
O
S
N
H
$NH_2$
$F_3CO$
•HCl
**24**

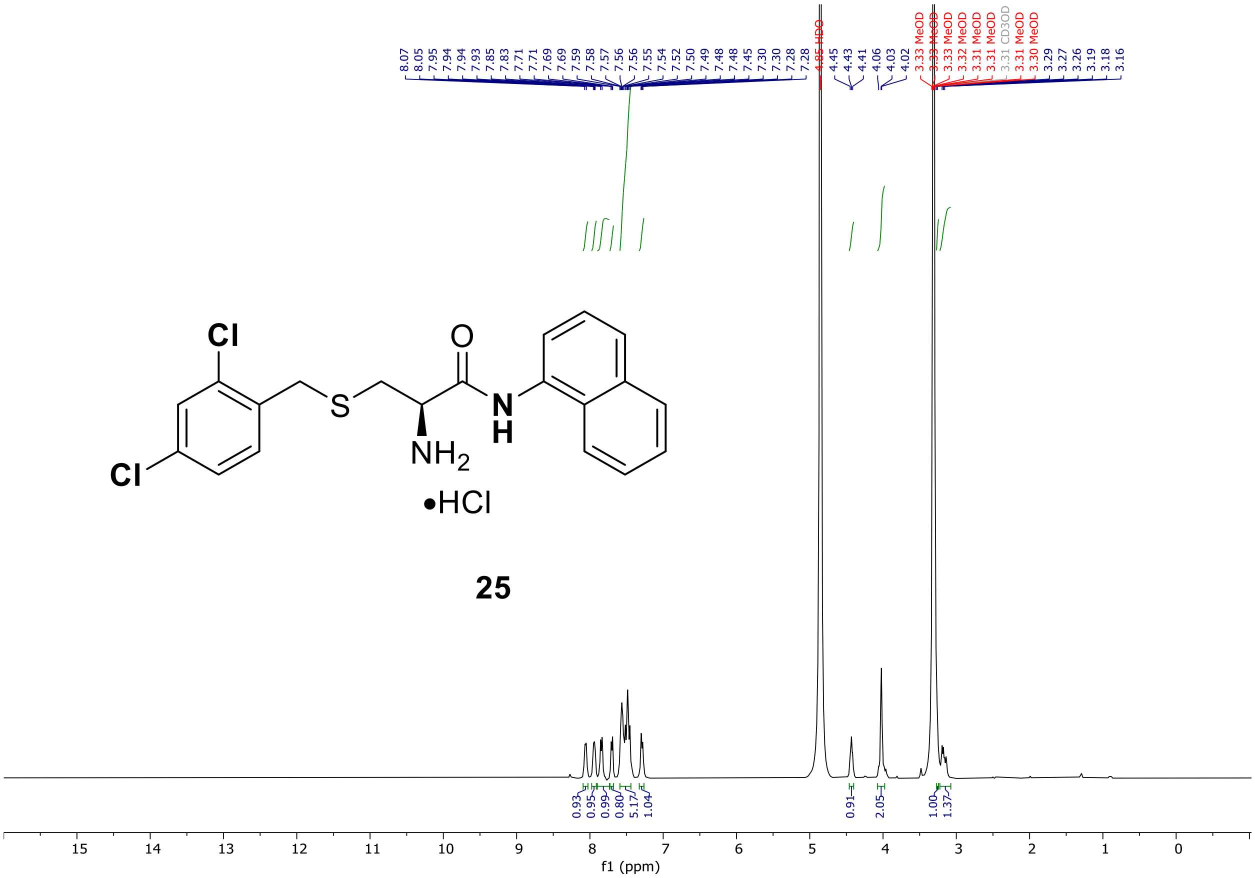

8.07
8.05
7.95
7.94
7.94
7.93
7.85
7.83
7.71
7.71
7.69
7.69
7.59
7.58
7.57
7.56
7.56
7.55
7.54
7.52
7.50
7.49
7.48
7.48
7.45
7.30
7.30
7.28
7.28
4.85 HDO
4.45
4.43
4.41
4.06
4.03
4.02
3.33 MeOD
3.33 MeOD
3.33 MeOD
3.32 MeOD
3.31 MeOD
3.31 MeOD
3.31 CD3OD
3.31 MeOD
3.30 MeOD
3.29
3.27
3.26
3.19
3.18
3.16
Cl
Cl
S
O
N
H
$NH_2$
•HCl
**25**
0.93
0.95
0.99
0.80
5.17
1.04
0.91
2.05
1.00
1.37
15 14 13 12 11 10 9 8 7 6 5 4 3 2 1 0
f1 (ppm)

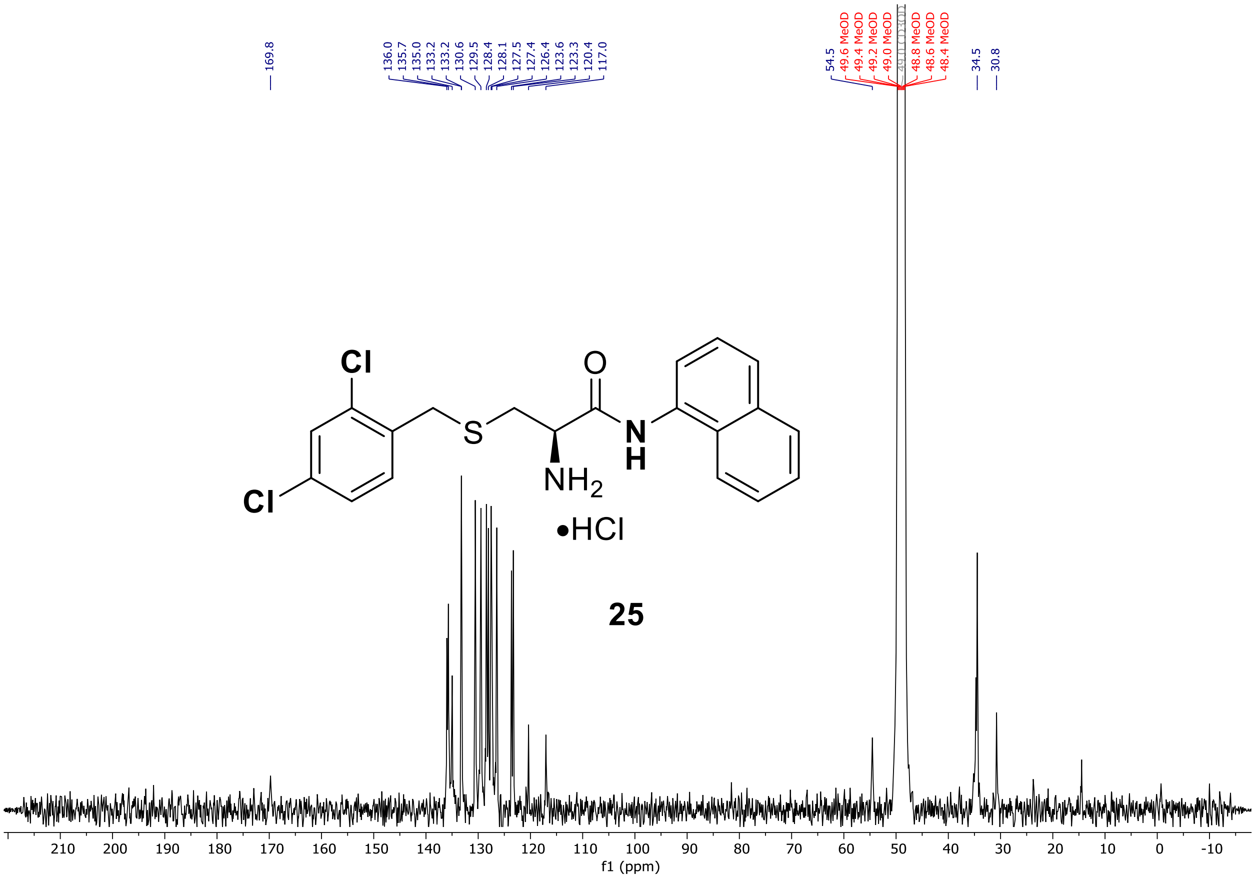

169.8
136.0
135.7
135.0
133.2
133.2
130.6
129.5
128.4
128.1
127.5
127.4
126.4
123.6
123.3
120.4
117.0
54.5
49.6 MeOD
49.4 MeOD
49.2 MeOD
49.0 MeOD
49.0 CD3OD
48.8 MeOD
48.6 MeOD
48.4 MeOD
34.5
30.8
Cl
Cl
S
O
N
H
$NH_2$
•HCl
**25**
210 200 190 180 170 160 150 140 130 120 110 100 90 80 70 60 50 40 30 20 10 0 -10
f1 (ppm)

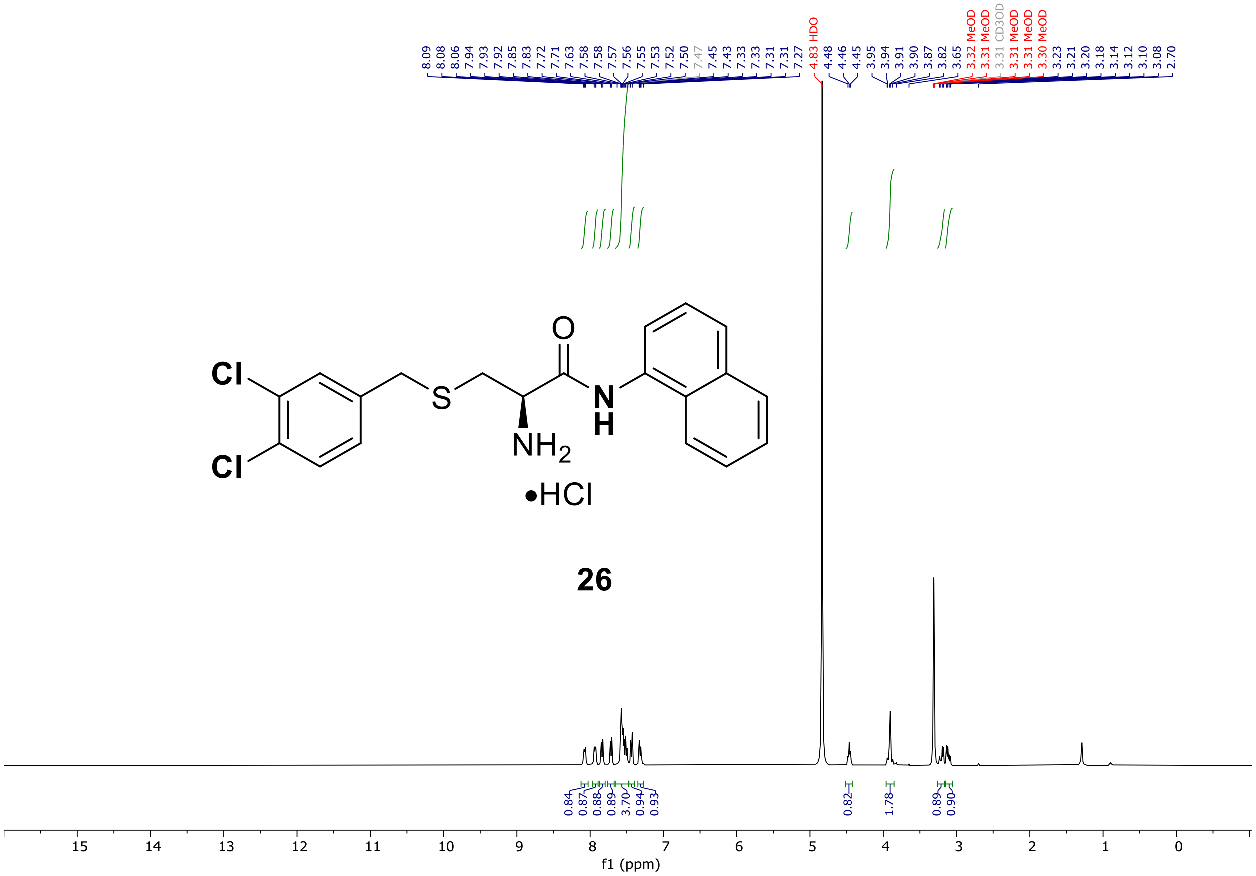

8.09
8.08
8.06
7.94
7.93
7.92
7.85
7.83
7.72
7.71
7.63
7.58
7.58
7.57
7.56
7.55
7.53
7.52
7.50
7.47
7.45
7.43
7.33
7.33
7.31
7.31
7.27
4.83 HDO
4.48
4.46
4.45
3.95
3.94
3.91
3.90
3.87
3.82
3.65
3.32 MeOD
3.31 MeOD
3.31 CD3OD
3.31 MeOD
3.31 MeOD
3.30 MeOD
3.23
3.21
3.20
3.18
3.14
3.12
3.10
3.08
2.70
Cl
Cl
S
O
N
H
$NH_2$
•HCl
**26**
0.84
0.87
0.88
0.89
3.70
0.94
0.93
0.82
1.78
0.89
0.90
15 14 13 12 11 10 9 8 7 6 5 4 3 2 1 0
f1 (ppm)

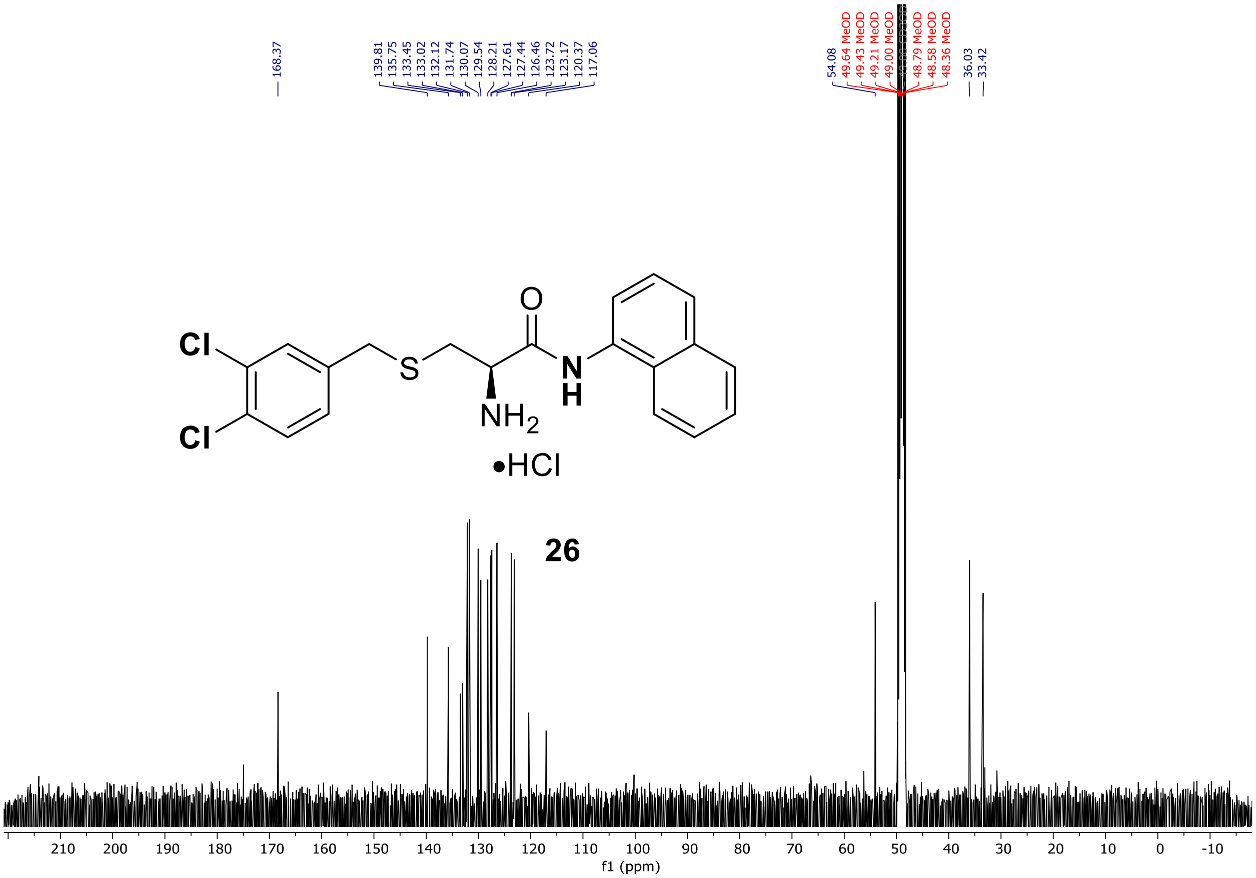

168.37
139.81
135.75
133.45
133.02
132.12
131.74
130.07
129.54
128.21
127.61
127.44
126.46
123.72
123.17
120.37
117.06
54.08
49.64 MeOD
49.43 MeOD
49.21 MeOD
49.00 MeOD
49.00 CD3OD
48.79 MeOD
48.58 MeOD
48.36 MeOD
36.03
33.42
Cl
Cl
S
O
N
H
$NH_2$
•HCl
**26**
210 200 190 180 170 160 150 140 130 120 110 100 90 80 70 60 50 40 30 20 10 0 -10
f1 (ppm)

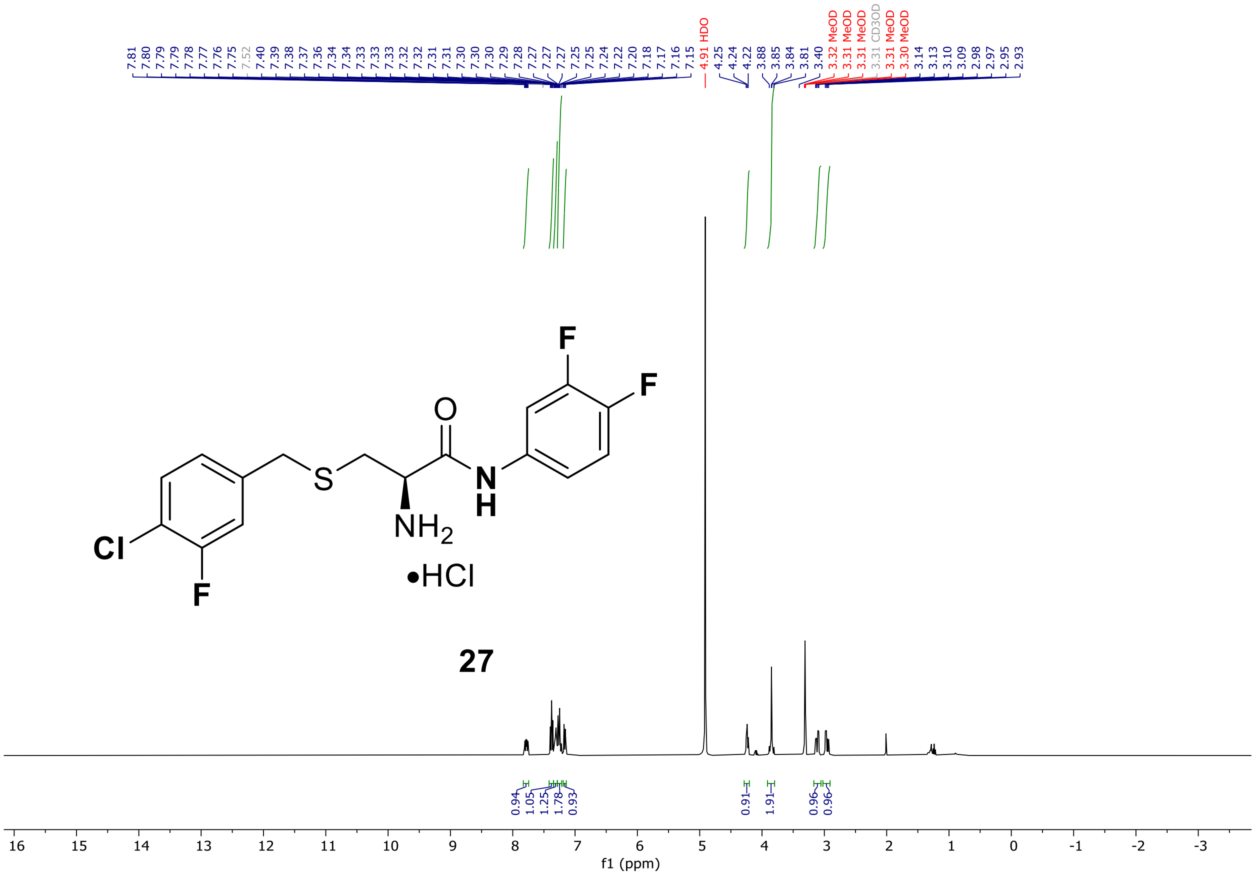

7.81
7.80
7.79
7.79
7.78
7.77
7.76
7.75
7.52
7.40
7.39
7.38
7.37
7.36
7.34
7.34
7.33
7.33
7.33
7.32
7.32
7.31
7.31
7.30
7.30
7.30
7.29
7.28
7.27
7.27
7.27
7.25
7.25
7.24
7.22
7.20
7.18
7.17
7.16
7.15
4.91 HDO
4.25
4.24
4.22
3.88
3.85
3.84
3.81
3.40
3.32 MeOD
3.31 MeOD
3.31 MeOD
3.31 CD3OD
3.31 MeOD
3.30 MeOD
3.14
3.13
3.10
3.09
2.98
2.97
2.95
2.93
F
F
O
S
N
H
$NH_2$
Cl
F
•HCl
**27**
0.94
1.05
1.25
1.78
0.93
0.91
1.91
0.96
0.96
16 15 14 13 12 11 10 9 8 7 6 5 4 3 2 1 0 -1 -2 -3
f1 (ppm)

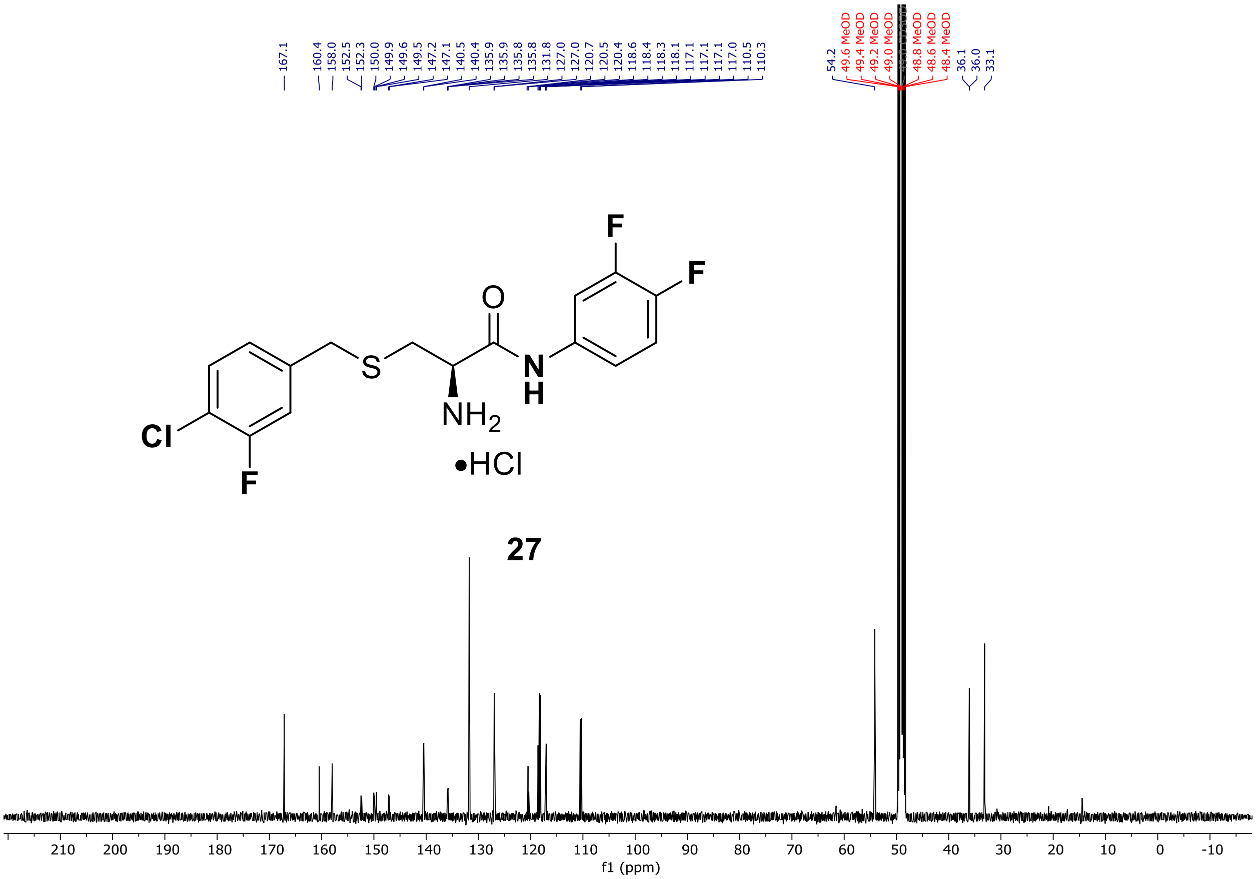

167.1
160.4
158.0
152.5
152.3
150.0
149.9
149.6
149.5
147.2
147.1
140.5
140.4
135.9
135.9
135.8
135.8
131.8
127.0
127.0
120.7
120.5
120.4
118.6
118.4
118.3
118.1
117.1
117.1
117.1
117.0
110.5
110.3
54.2
49.6 MeOD
49.4 MeOD
49.2 MeOD
49.0 MeOD
49.0 CD3OD
48.8 MeOD
48.6 MeOD
48.4 MeOD
36.1
36.0
33.1
F
F
O
S
N
H
$NH_2$
Cl
F
•HCl
27
210 200 190 180 170 160 150 140 130 120 110 100 90 80 70 60 50 40 30 20 10 0 -10
f1 (ppm)

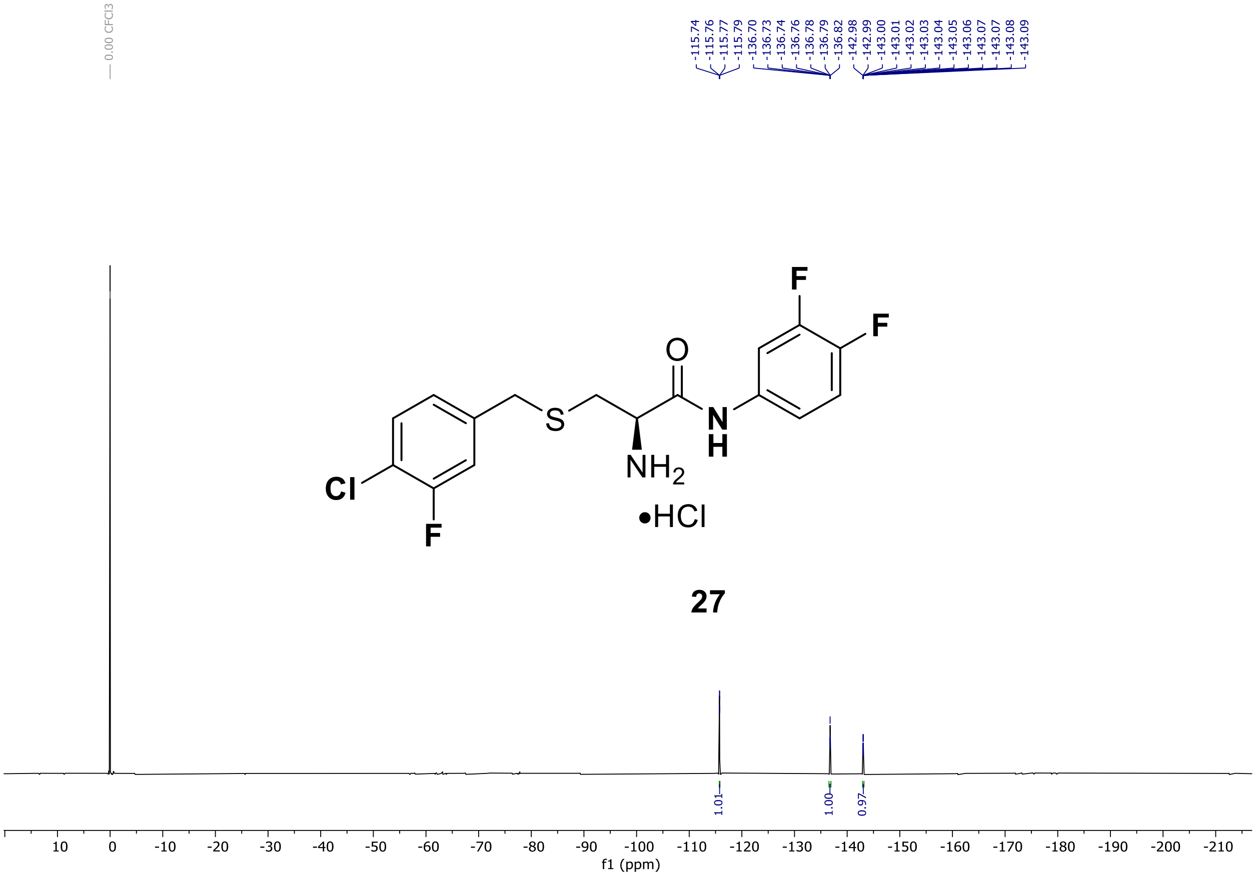

0.00 CFCl3
-115.74
-115.76
-115.77
-115.79
-136.70
-136.73
-136.74
-136.76
-136.78
-136.79
-136.82
-142.98
-142.99
-143.00
-143.01
-143.02
-143.03
-143.04
-143.05
-143.06
-143.07
-143.07
-143.08
-143.09
F
F
O
S
N
H
$NH_2$
Cl
F
•HCl
**27**
1.01
1.00
0.97
10 0 -10 -20 -30 -40 -50 -60 -70 -80 -90 -100 -110 -120 -130 -140 -150 -160 -170 -180 -190 -200 -210
f1 (ppm)

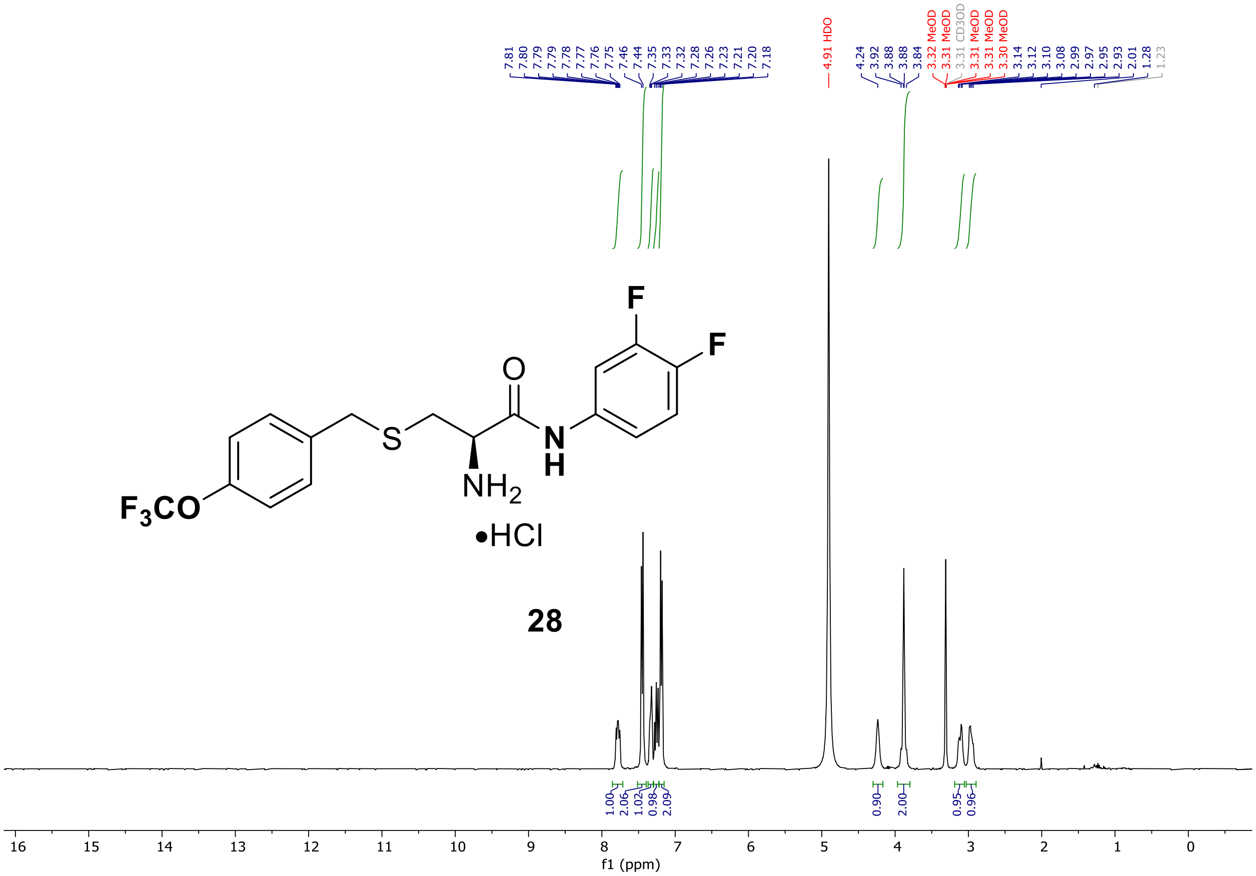

7.81
7.80
7.79
7.79
7.78
7.77
7.76
7.75
7.46
7.44
7.35
7.33
7.32
7.28
7.26
7.23
7.21
7.20
7.18
4.91 HDO
4.24
3.92
3.88
3.88
3.84
3.32 MeOD
3.31 MeOD
3.31 CD3OD
3.31 MeOD
3.31 MeOD
3.30 MeOD
3.14
3.12
3.10
3.08
2.99
2.97
2.95
2.93
2.01
1.28
1.23
F
F
O
S
N
H
$NH_2$
$F_3CO$
•HCl
**28**
1.00
2.06
1.02
0.98
2.09
0.90
2.00
0.95
0.96
16 15 14 13 12 11 10 9 8 7 6 5 4 3 2 1 0
f1 (ppm)

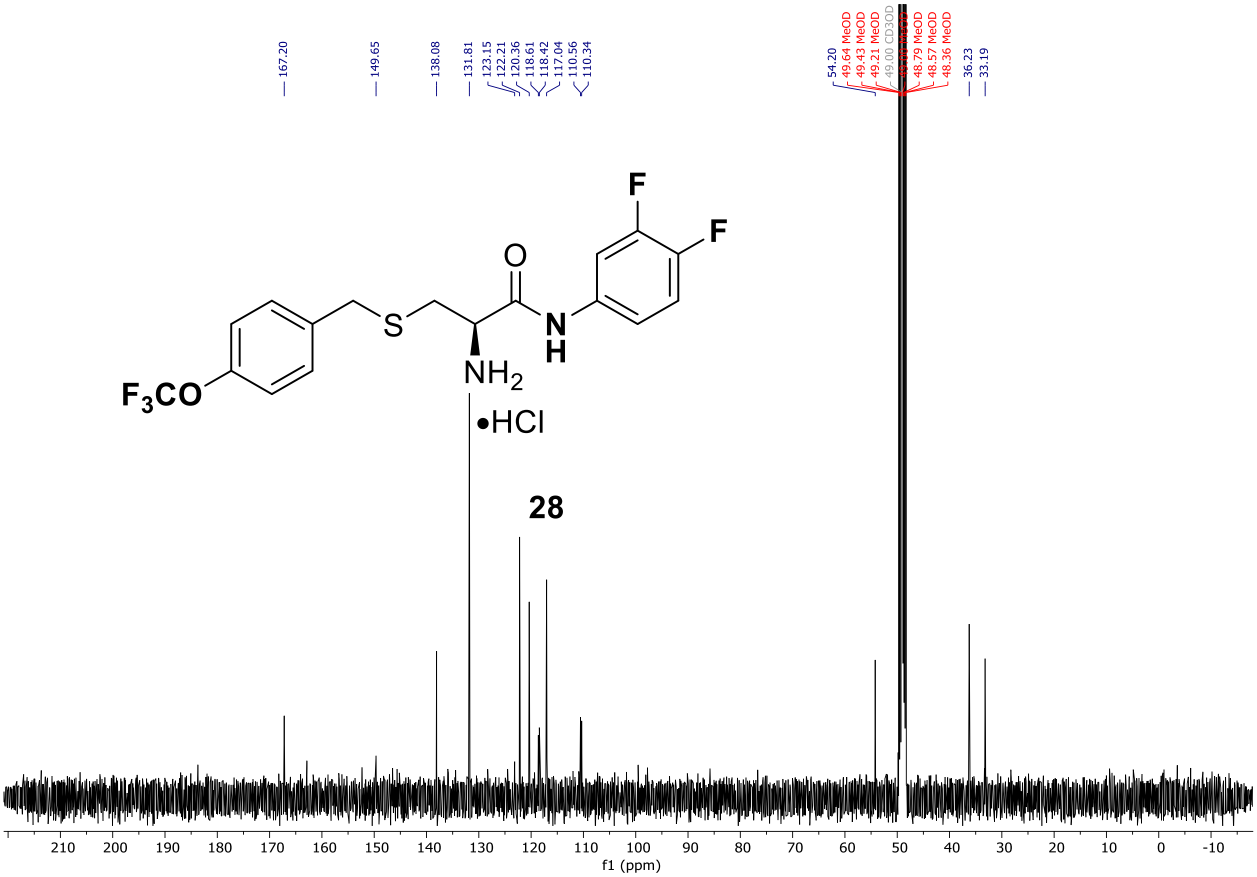

167.20
149.65
138.08
131.81
123.15
122.21
120.36
118.61
118.42
117.04
110.56
110.34
54.20
49.64 MeOD
49.43 MeOD
49.21 MeOD
49.00 CD3OD
49.00 MeOD
48.79 MeOD
48.57 MeOD
48.36 MeOD
36.23
33.19
F
F
O
S
N
H
$NH_2$
$F_3CO$
•HCl
**28**
210 200 190 180 170 160 150 140 130 120 110 100 90 80 70 60 50 40 30 20 10 0 -10
f1 (ppm)

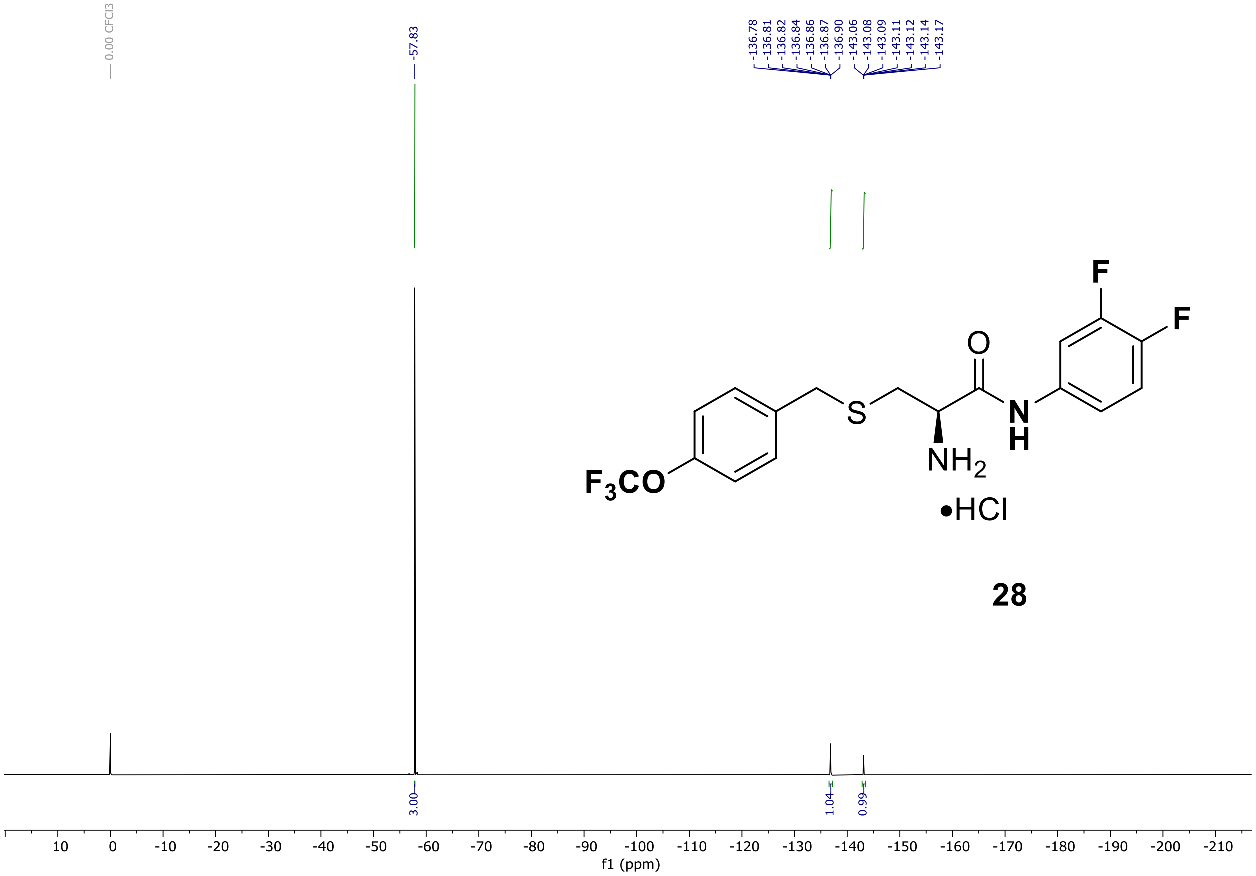

0.00 CFCl3
-57.83
-136.78
-136.81
-136.82
-136.84
-136.86
-136.87
-136.90
-143.06
-143.08
-143.09
-143.11
-143.12
-143.14
-143.17
F
F
O
S
N
H
$NH_2$
$F_3CO$
•HCl
28
3.00
1.04
0.99
10 0 -10 -20 -30 -40 -50 -60 -70 -80 -90 -100 -110 -120 -130 -140 -150 -160 -170 -180 -190 -200 -210
f1 (ppm)

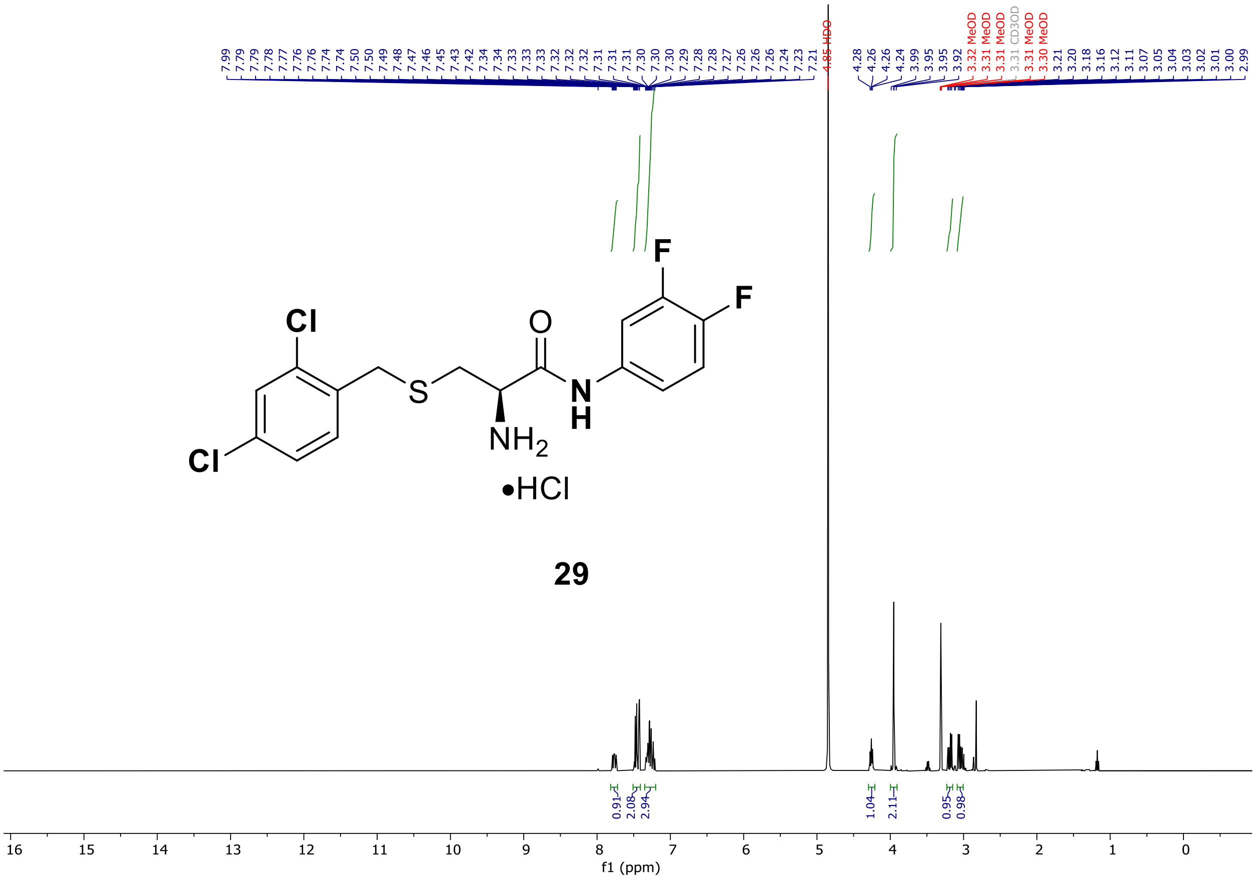

7.99
7.79
7.79
7.78
7.77
7.76
7.76
7.74
7.74
7.50
7.50
7.49
7.48
7.47
7.46
7.45
7.43
7.42
7.34
7.34
7.33
7.33
7.33
7.32
7.32
7.32
7.31
7.31
7.31
7.30
7.30
7.30
7.29
7.28
7.28
7.27
7.26
7.26
7.26
7.24
7.23
7.21
4.85 HDO
4.28
4.26
4.26
4.24
3.99
3.95
3.95
3.92
3.32 MeOD
3.31 MeOD
3.31 MeOD
3.31 CD3OD
3.31 MeOD
3.30 MeOD
3.21
3.20
3.18
3.16
3.12
3.11
3.07
3.05
3.04
3.03
3.02
3.01
3.00
2.99
F
F
Cl
O
S
N
H
$NH_2$
Cl
•HCl
**29**
0.91
2.08
2.94
1.04
2.11
0.95
0.98
16 15 14 13 12 11 10 9 8 7 6 5 4 3 2 1 0
f1 (ppm)

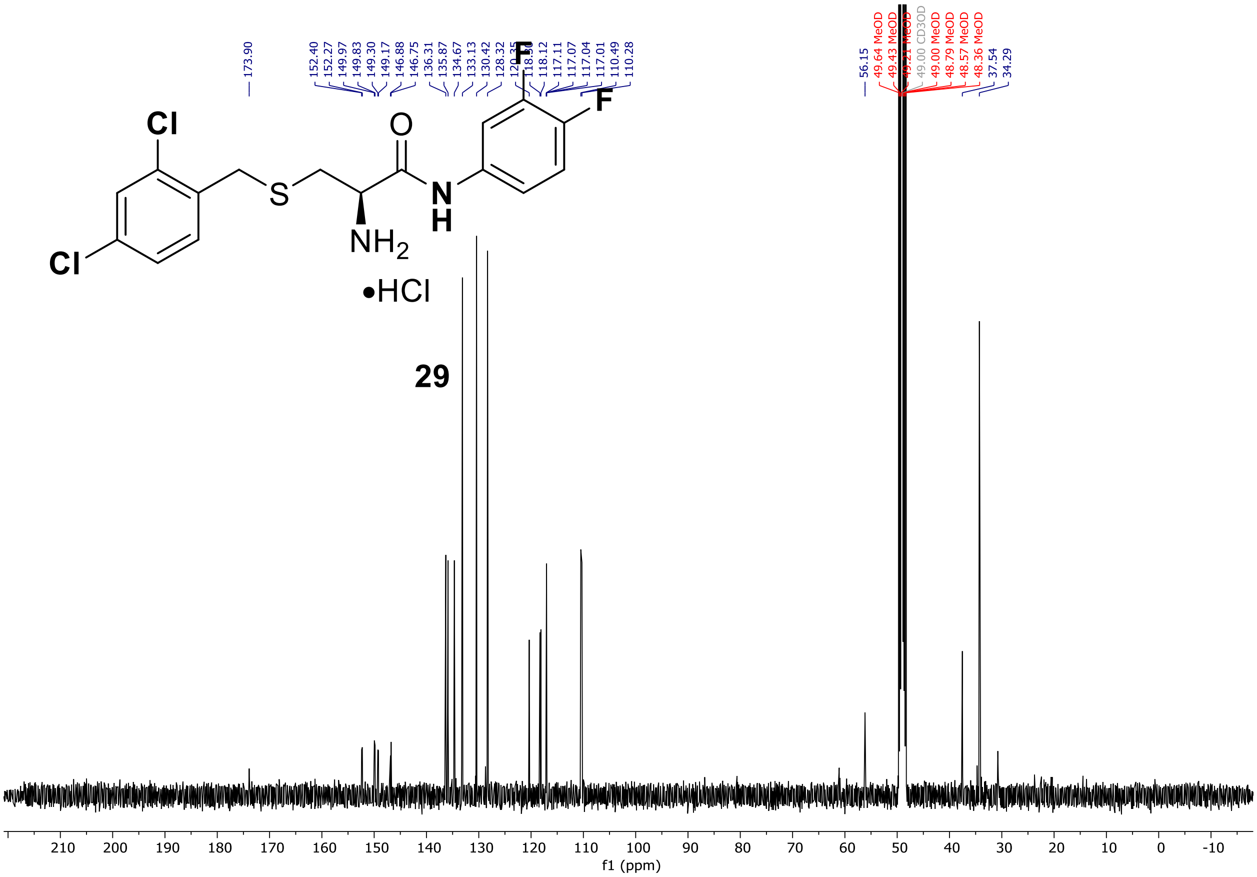

173.90
152.40
152.27
149.97
149.83
149.30
149.17
146.88
146.75
136.31
135.87
134.67
133.13
130.42
128.32
120.35
118.30
118.12
117.11
117.07
117.04
117.01
110.49
110.28
56.15
49.64 MeOD
49.43 MeOD
49.21 MeOD
49.00 CD3OD
49.00 MeOD
48.79 MeOD
48.57 MeOD
48.36 MeOD
37.54
34.29
Cl
Cl
S
O
N
H
$NH_2$
F
F
•HCl
29
210 200 190 180 170 160 150 140 130 120 110 100 90 80 70 60 50 40 30 20 10 0 -10
f1 (ppm)

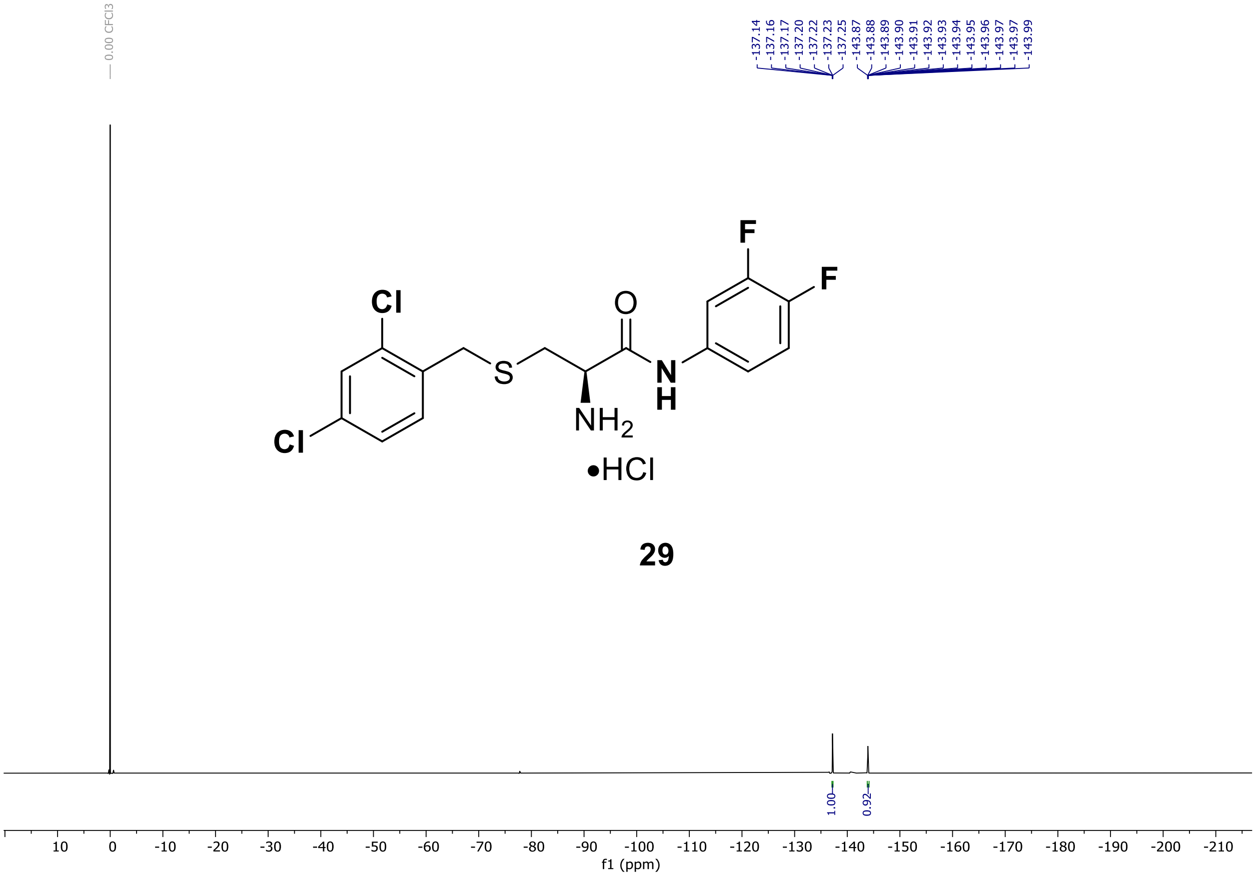

0.00 CFCl3
-137.14
-137.16
-137.17
-137.20
-137.22
-137.23
-137.25
-143.87
-143.88
-143.89
-143.90
-143.91
-143.92
-143.93
-143.94
-143.95
-143.96
-143.97
-143.97
-143.99
Cl
Cl
S
O
$NH_2$
N
H
F
F
•HCl
29
1.00
0.92
10 0 -10 -20 -30 -40 -50 -60 -70 -80 -90 -100 -110 -120 -130 -140 -150 -160 -170 -180 -190 -200 -210
f1 (ppm)

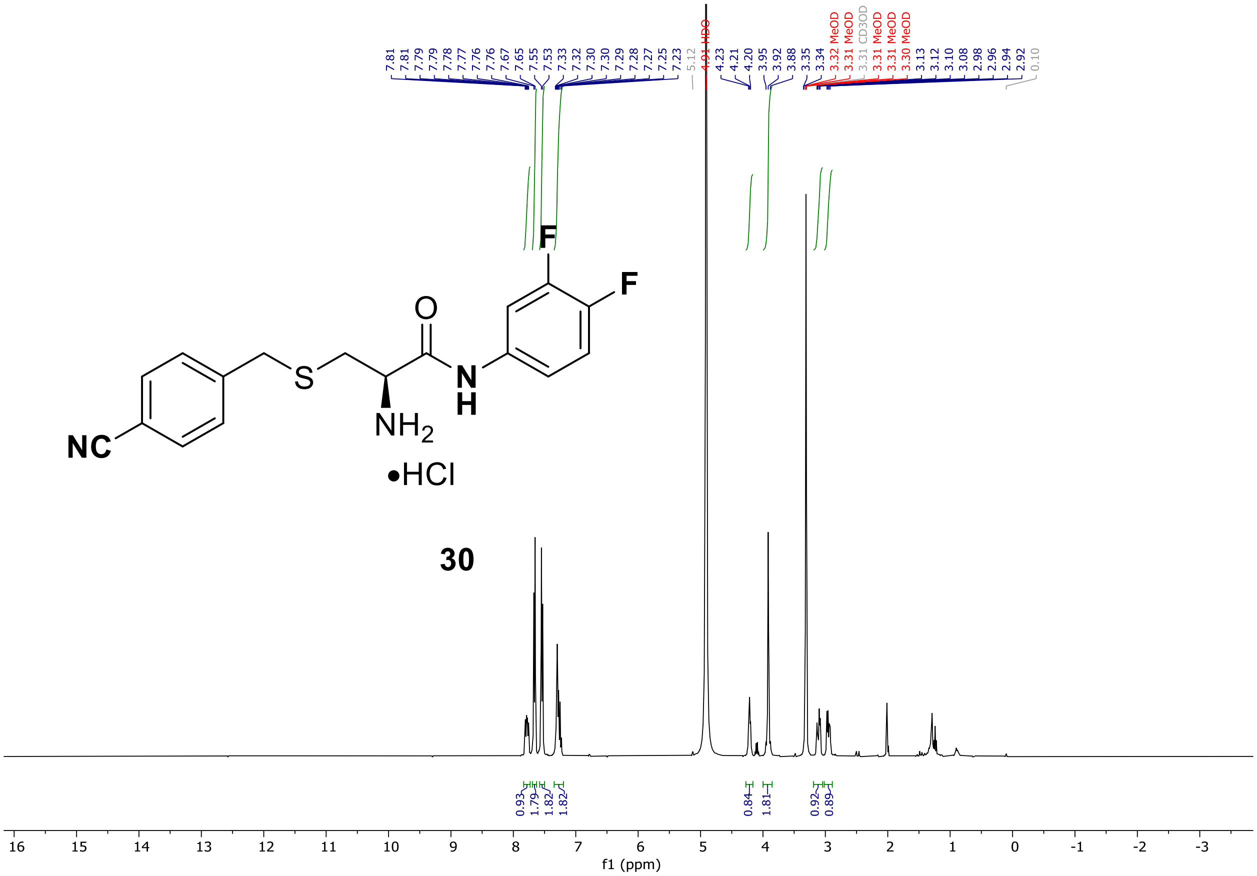

7.81
7.81
7.79
7.79
7.78
7.77
7.76
7.76
7.67
7.65
7.55
7.53
7.33
7.32
7.30
7.30
7.29
7.28
7.27
7.25
7.23
5.12
4.91 HDO
4.23
4.21
4.20
3.95
3.92
3.88
3.35
3.34
3.32 MeOD
3.31 MeOD
3.31 CD3OD
3.31 MeOD
3.31 MeOD
3.30 MeOD
3.13
3.12
3.10
3.08
2.98
2.96
2.94
2.92
0.10
F
F
O
S
N
H
$NH_2$
NC
•HCl
**30**
0.93
1.79
1.82
1.82
0.84
1.81
0.92
0.89
16 15 14 13 12 11 10 9 8 7 6 5 4 3 2 1 0 -1 -2 -3
f1 (ppm)

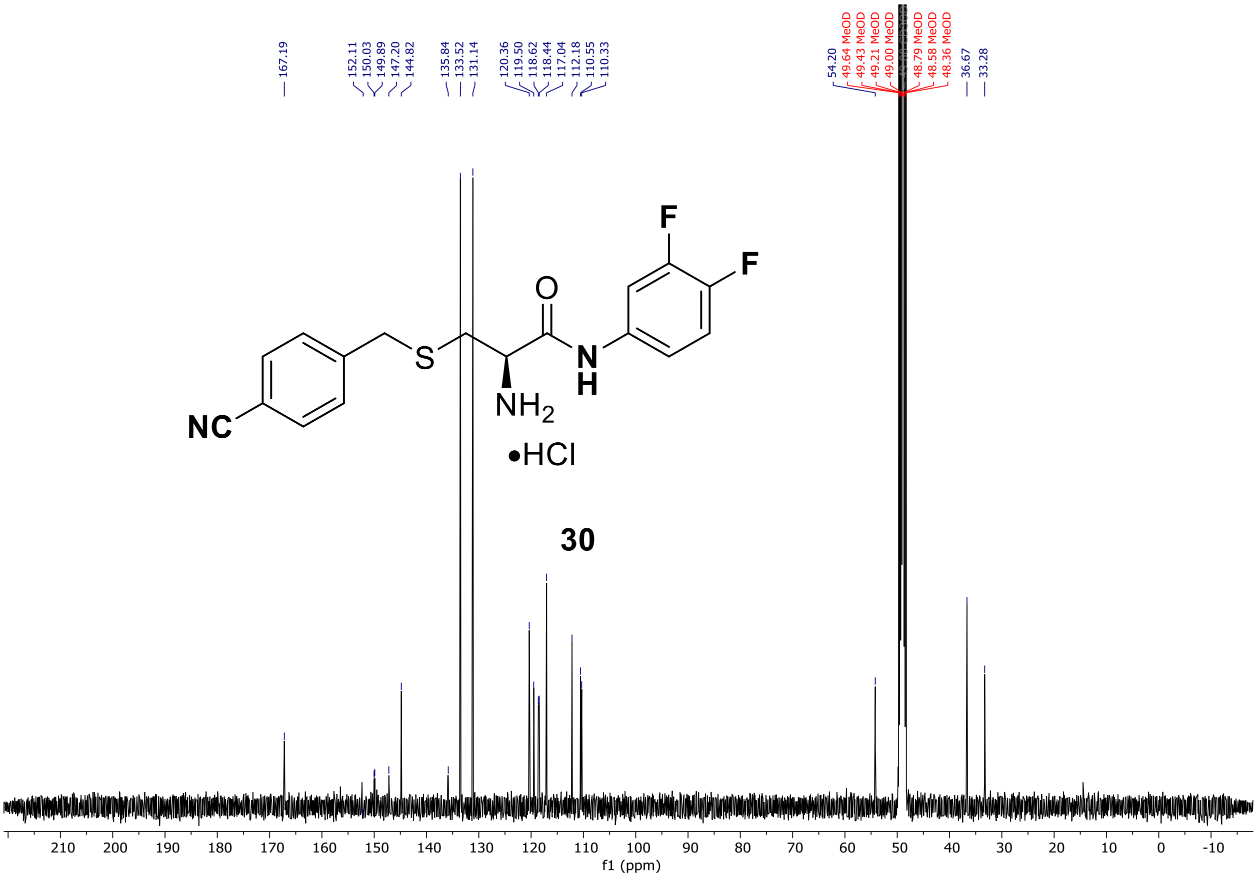

167.19
152.11
150.03
149.89
147.20
144.82
135.84
133.52
131.14
120.36
119.50
118.62
118.44
117.04
112.18
110.55
110.33
54.20
49.64 MeOD
49.43 MeOD
49.21 MeOD
49.00 MeOD
49.00 CD3OD
48.79 MeOD
48.58 MeOD
48.36 MeOD
36.67
33.28
F
F
O
S
N
H
$NH_2$
NC
•HCl
**30**
210 200 190 180 170 160 150 140 130 120 110 100 90 80 70 60 50 40 30 20 10 0 -10
f1 (ppm)

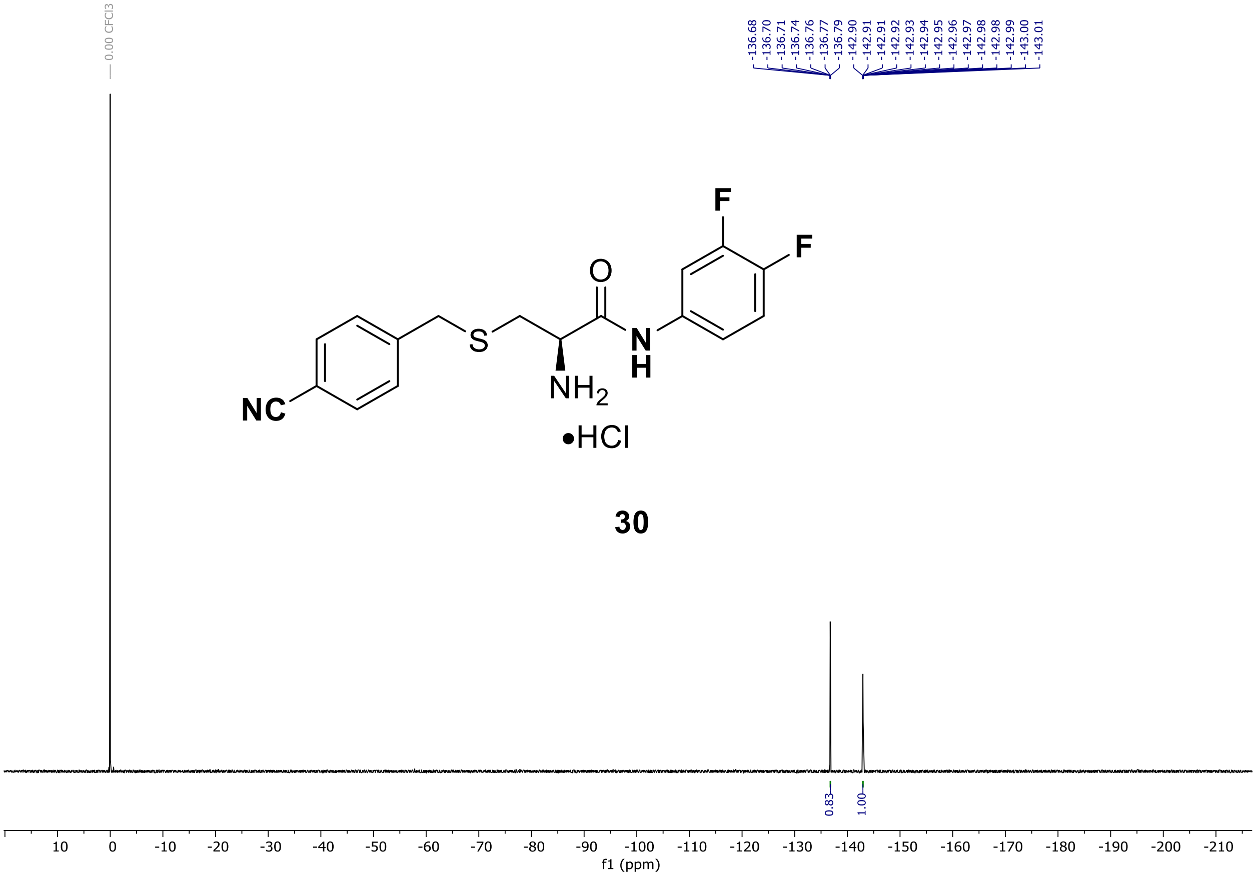

0.00 CFCl3
-136.68
-136.70
-136.71
-136.74
-136.76
-136.77
-136.79
-142.90
-142.91
-142.91
-142.92
-142.93
-142.94
-142.95
-142.96
-142.97
-142.98
-142.98
-142.99
-143.00
-143.01
F
F
O
S
N
H
$NH_2$
NC
•HCl
**30**
0.83
1.00
10 0 -10 -20 -30 -40 -50 -60 -70 -80 -90 -100 -110 -120 -130 -140 -150 -160 -170 -180 -190 -200 -210
f1 (ppm)

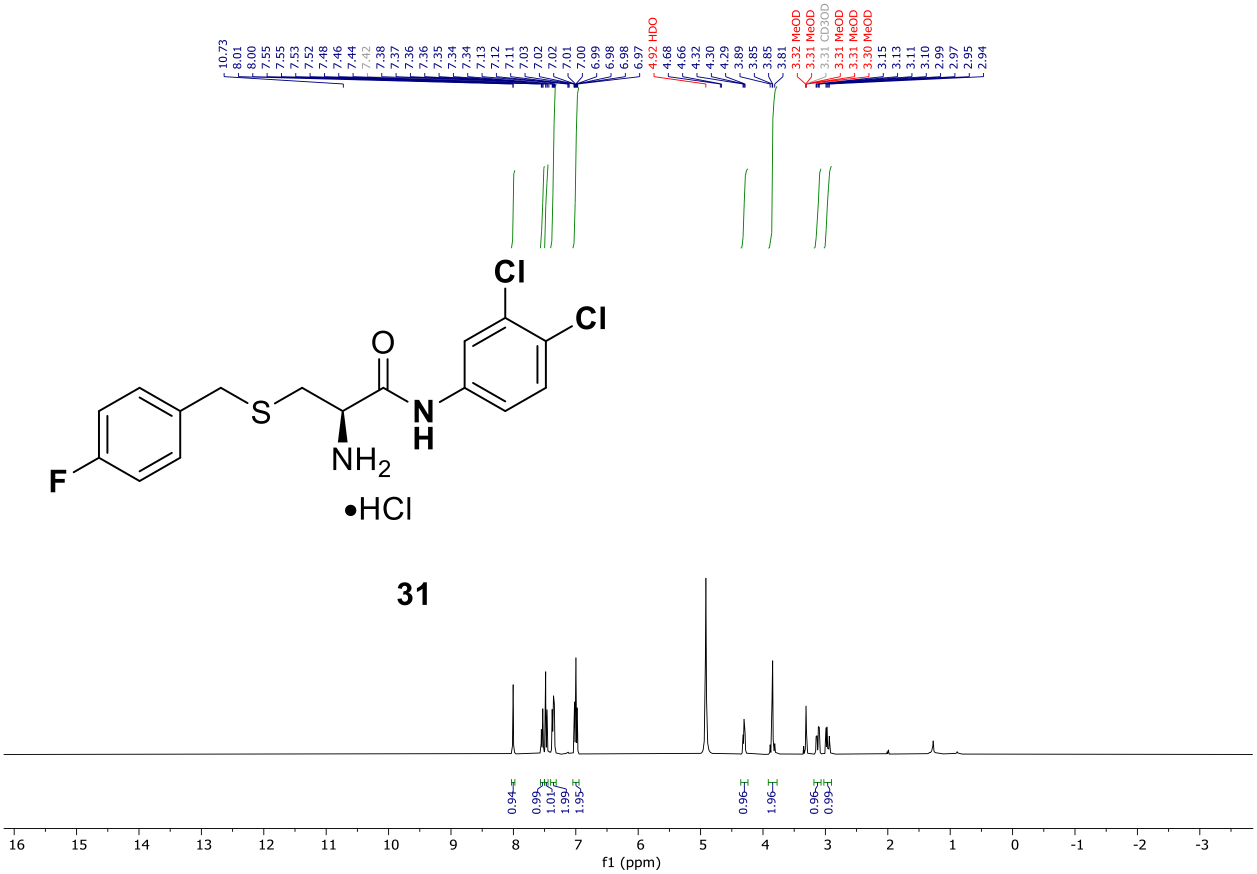

10.73
8.01
8.00
7.55
7.55
7.53
7.52
7.48
7.46
7.44
7.42
7.38
7.37
7.36
7.36
7.35
7.34
7.34
7.13
7.12
7.11
7.03
7.02
7.02
7.01
7.00
6.99
6.98
6.98
6.97
4.92 HDO
4.68
4.66
4.32
4.30
4.29
3.89
3.85
3.85
3.81
3.32 MeOD
3.31 MeOD
3.31 CD3OD
3.31 MeOD
3.31 MeOD
3.30 MeOD
3.15
3.13
3.11
3.10
2.99
2.97
2.95
2.94
Cl
Cl
O
S
N
H
$NH_2$
F
•HCl
0.94
0.99
1.01
1.99
1.95
0.96
1.96
0.96
0.99
16 15 14 13 12 11 10 9 8 7 6 5 4 3 2 1 0 -1 -2 -3
f1 (ppm)


**31**

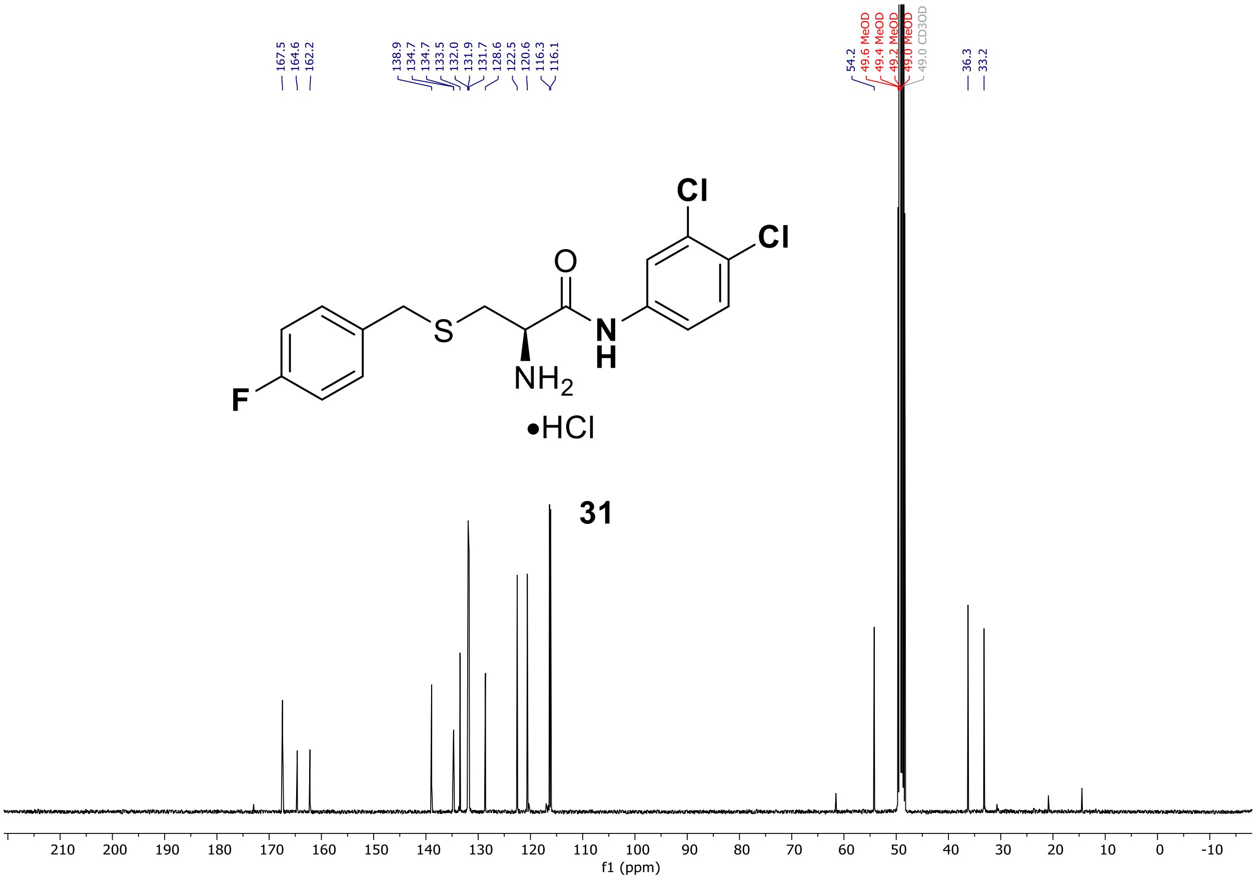

167.5
164.6
162.2
138.9
134.7
134.7
133.5
132.0
131.9
131.7
128.6
122.5
120.6
116.3
116.1
54.2
49.6 MeOD
49.4 MeOD
49.2 MeOD
49.0 MeOD
49.0 CD3OD
36.3
33.2
Cl
Cl
O
S
N
H
$NH_2$
F
•HCl
31
210 200 190 180 170 160 150 140 130 120 110 100 90 80 70 60 50 40 30 20 10 0 -10
f1 (ppm)

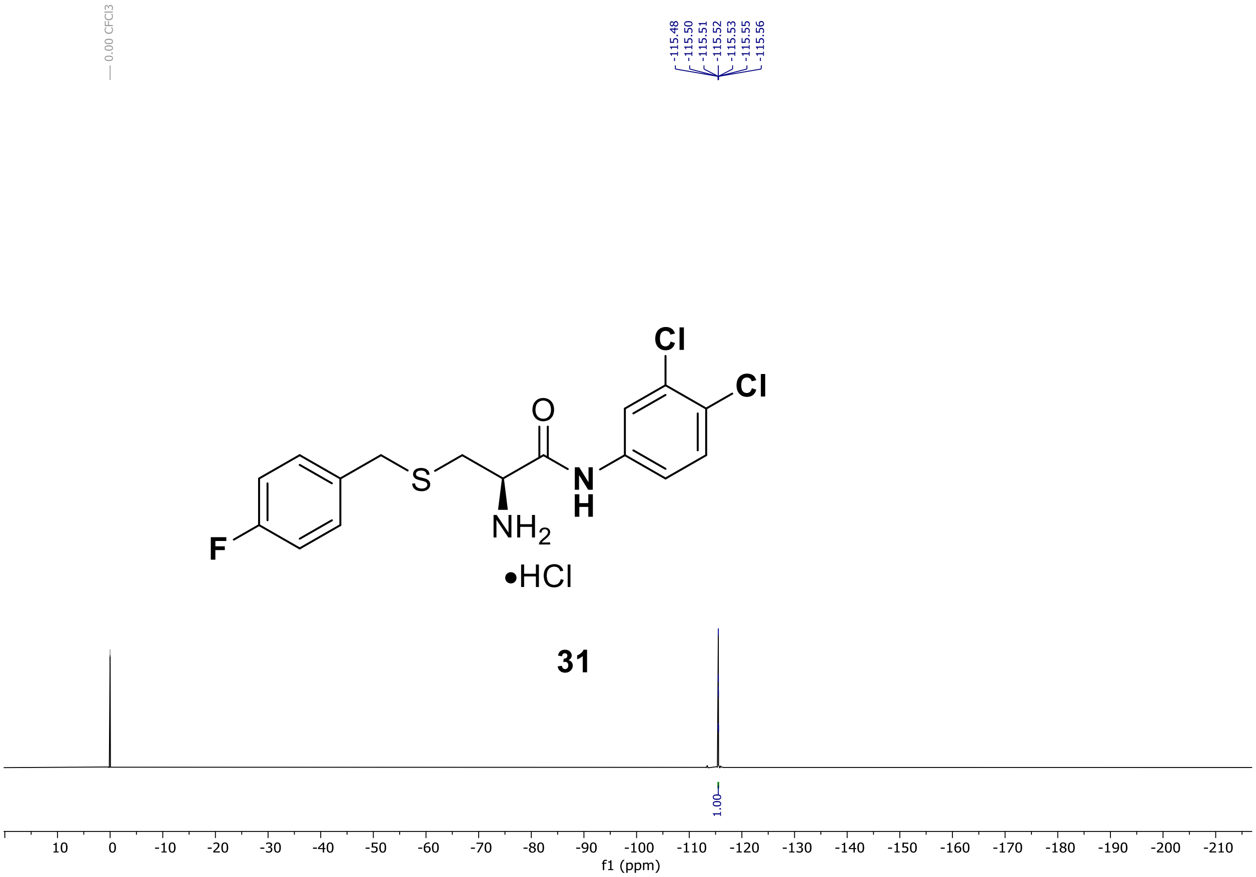

0.00 CFCl3
-115.48
-115.50
-115.51
-115.52
-115.53
-115.55
-115.56
Cl
Cl
O
S
N
H
$NH_2$
F
•HCl
**31**
1.00
10 0 -10 -20 -30 -40 -50 -60 -70 -80 -90 -100 -110 -120 -130 -140 -150 -160 -170 -180 -190 -200 -210
f1 (ppm)

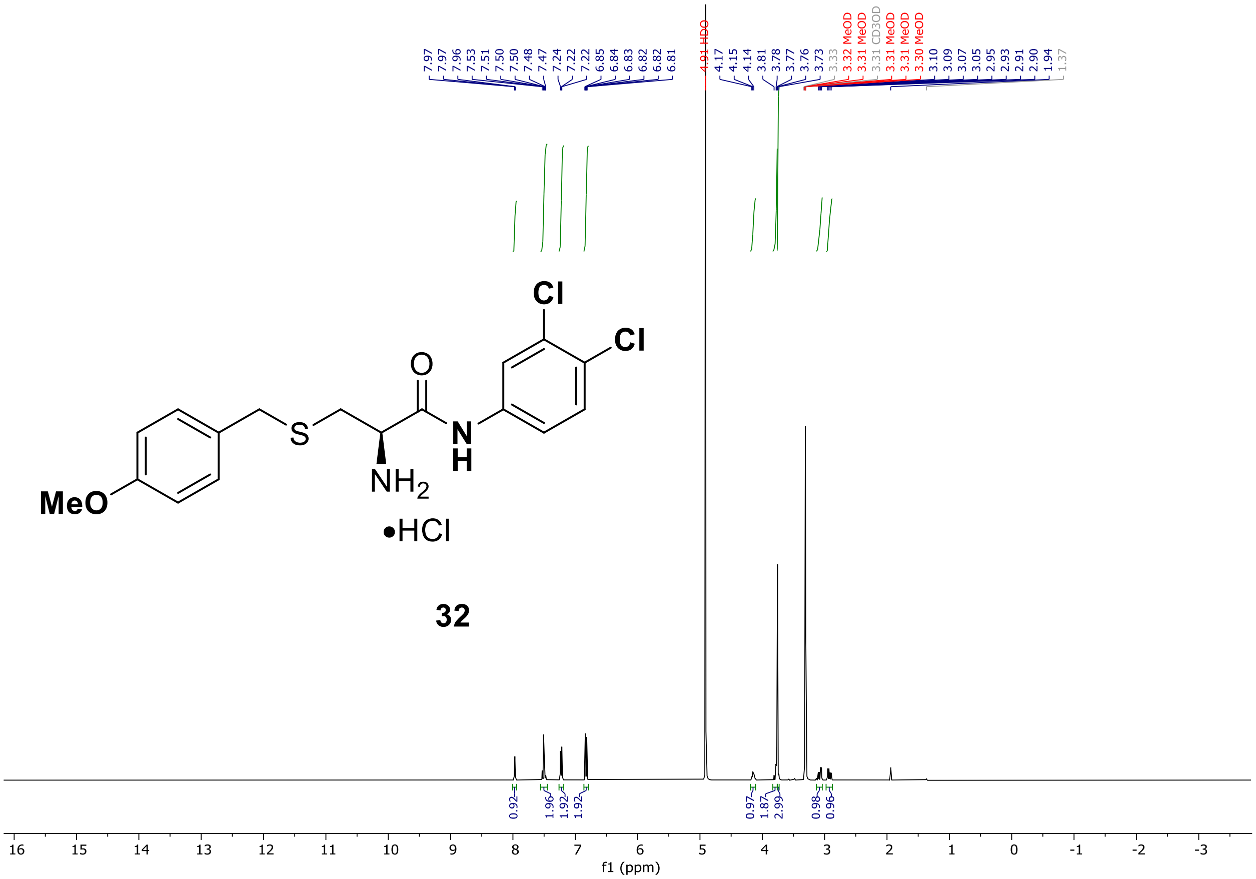


7.97
7.97
7.96
7.53
7.51
7.50
7.50
7.48
7.47
7.24
7.22
7.22
6.85
6.84
6.83
6.82
6.82
6.81
4.91 HDO
4.17
4.15
4.14
3.81
3.78
3.77
3.76
3.73
3.33
3.32 MeOD
3.31 MeOD
3.31 CD3OD
3.31 MeOD
3.31 MeOD
3.30 MeOD
3.10
3.09
3.07
3.05
2.95
2.93
2.91
2.90
1.94
1.37
Cl
Cl
O
S
N
H
$NH_2$
MeO
•HCl
**32**
0.92
1.96
1.92
1.92
0.97
1.87
2.99
0.98
0.96
16 15 14 13 12 11 10 9 8 7 6 5 4 3 2 1 0 -1 -2 -3
f1 (ppm)

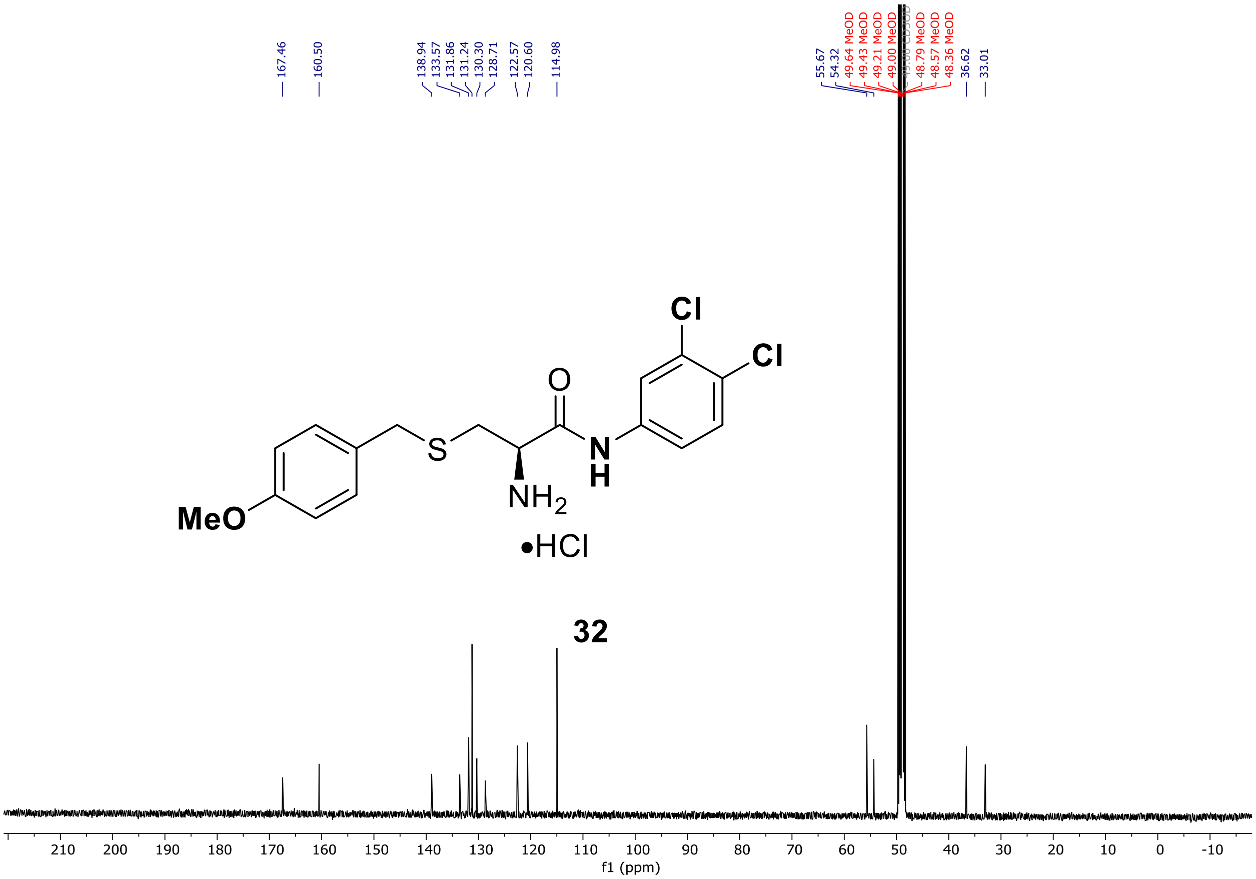

167.46
160.50
138.94
133.57
131.86
131.24
130.30
128.71
122.57
120.60
114.98
55.67
54.32
49.64 MeOD
49.43 MeOD
49.21 MeOD
49.00 MeOD
49.00 CD3OD
48.79 MeOD
48.57 MeOD
48.36 MeOD
36.62
33.01
Cl
Cl
O
S
N
H
$NH_2$
MeO
•HCl
32
210 200 190 180 170 160 150 140 130 120 110 100 90 80 70 60 50 40 30 20 10 0 -10
f1 (ppm)

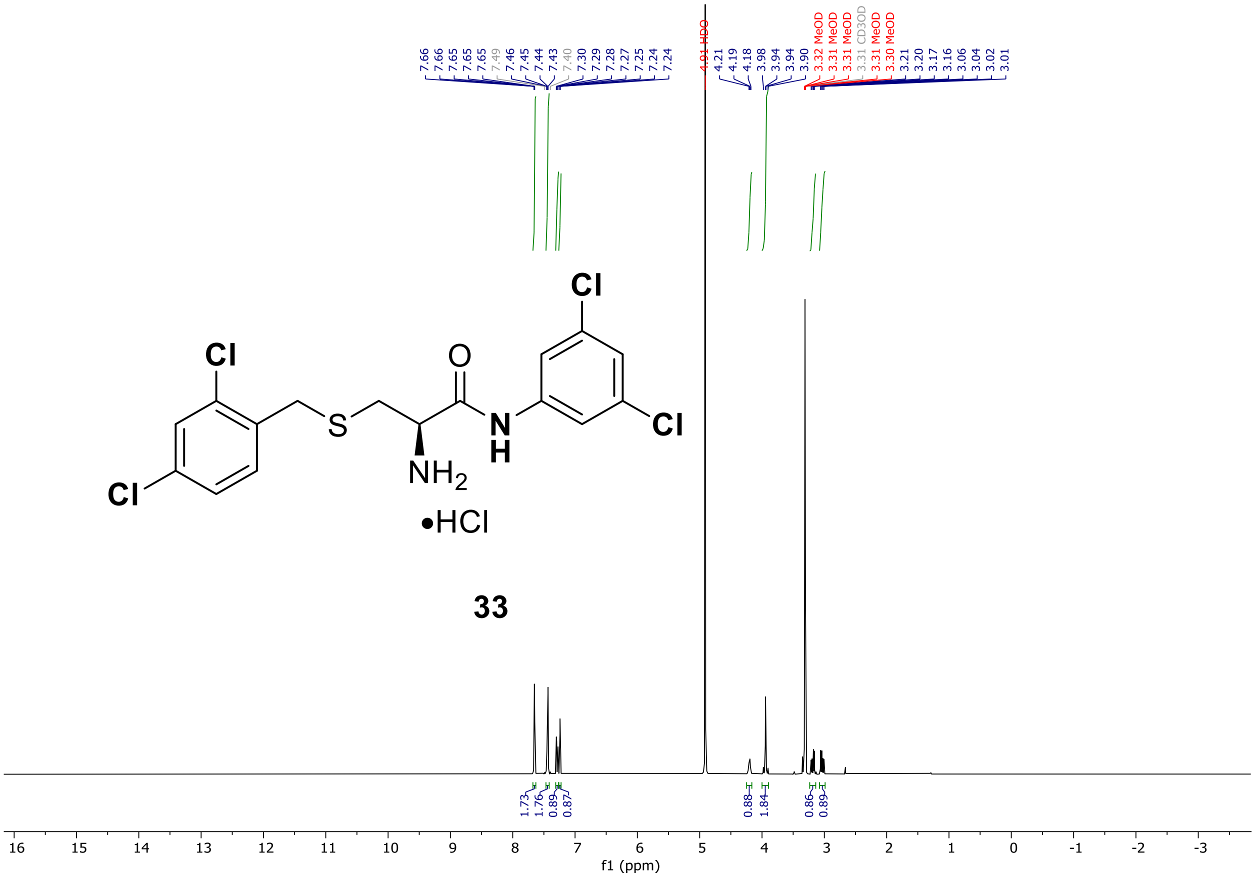


7.66
7.66
7.65
7.65
7.65
7.49
7.46
7.45
7.44
7.43
7.40
7.30
7.29
7.28
7.27
7.25
7.24
7.24
4.91 HDO
4.21
4.19
4.18
3.98
3.94
3.94
3.90
3.32 MeOD
3.31 MeOD
3.31 MeOD
3.31 CD3OD
3.31 MeOD
3.30 MeOD
3.21
3.20
3.17
3.16
3.06
3.04
3.02
3.01
Cl
Cl
O
Cl
S
N
H
Cl
$NH_2$
•HCl
**33**
1.73
1.76
0.89
0.87
0.88
1.84
0.86
0.89
16 15 14 13 12 11 10 9 8 7 6 5 4 3 2 1 0 -1 -2 -3
f1 (ppm)

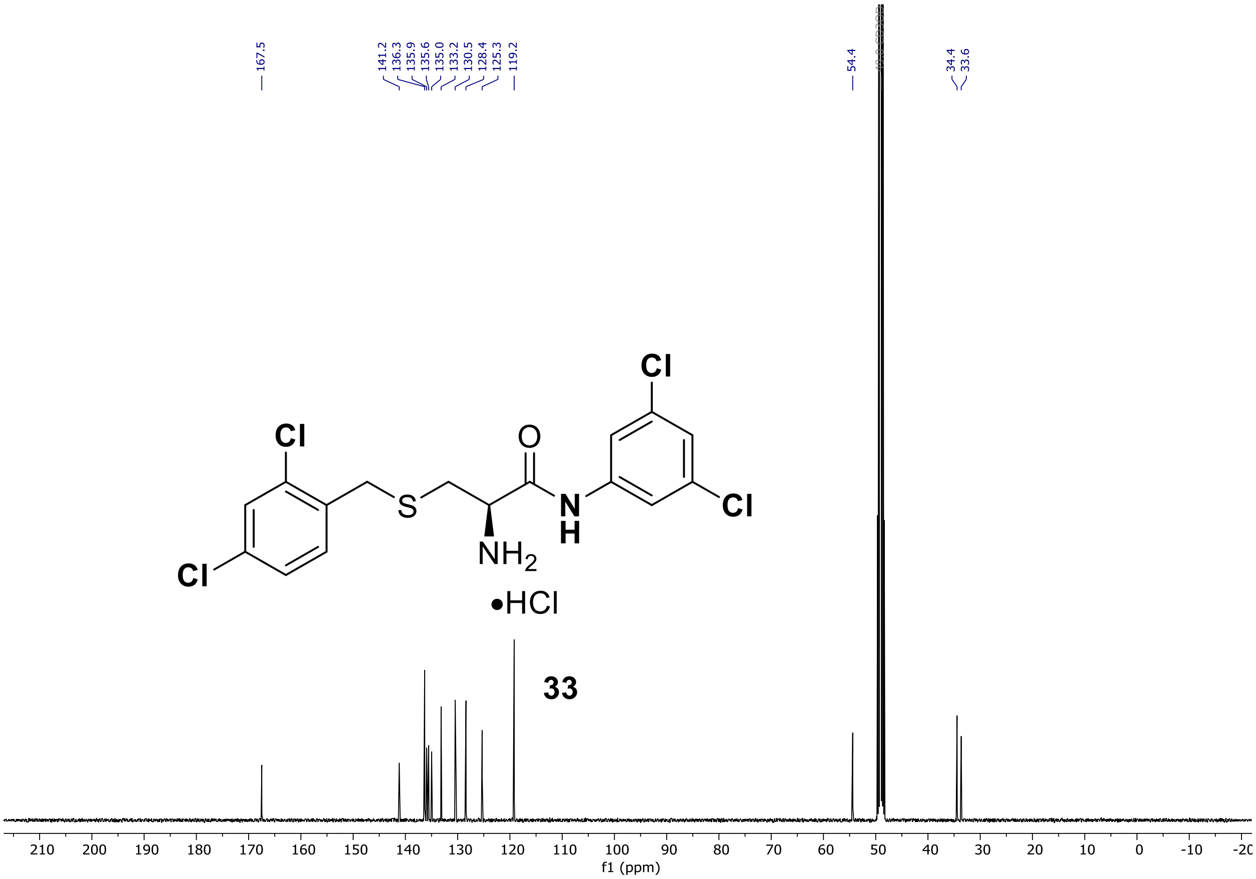

167.5
141.2
136.3
135.9
135.6
135.0
133.2
130.5
128.4
125.3
119.2
54.4
49.0 CD3OD
34.4
33.6
Cl
Cl
S
O
$NH_2$
N
H
Cl
Cl
•HCl
33
210 200 190 180 170 160 150 140 130 120 110 100 90 80 70 60 50 40 30 20 10 0 -10 -20
f1 (ppm)

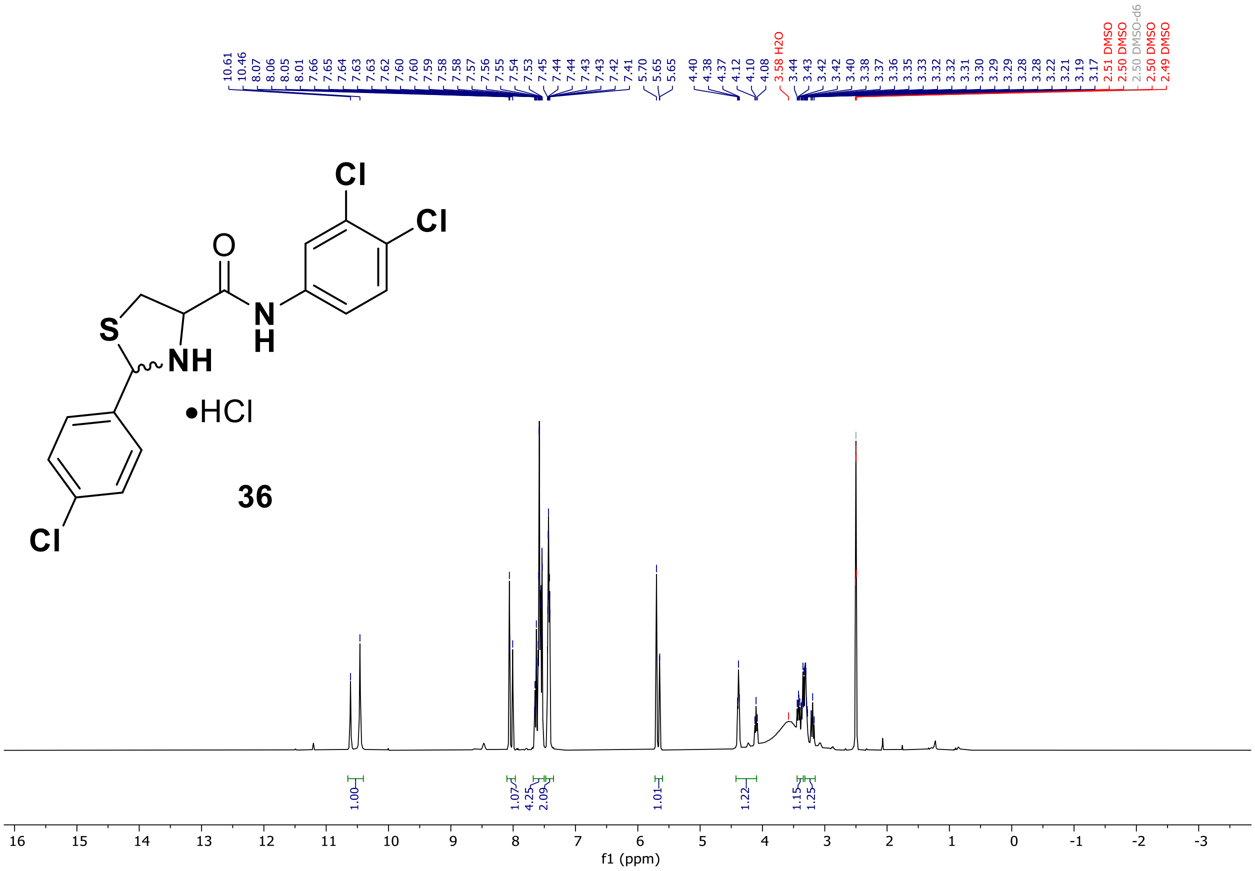

10.61
10.46
8.07
8.06
8.05
8.01
7.66
7.65
7.64
7.63
7.63
7.62
7.60
7.60
7.59
7.58
7.58
7.57
7.56
7.55
7.54
7.53
7.45
7.44
7.44
7.43
7.43
7.42
7.41
5.70
5.65
5.65
4.40
4.38
4.37
4.12
4.10
4.08
3.58 H2O
3.44
3.43
3.42
3.42
3.40
3.38
3.37
3.36
3.35
3.33
3.32
3.32
3.31
3.30
3.29
3.29
3.28
3.28
3.22
3.21
3.19
3.17
2.51 DMSO
2.50 DMSO
2.50 DMSO-d6
2.50 DMSO
2.49 DMSO
Cl
Cl
O
N
H
S
NH
•HCl
Cl
36
1.00
1.07
4.25
2.09
1.01
1.22
1.15
1.25
16 15 14 13 12 11 10 9 8 7 6 5 4 3 2 1 0 -1 -2 -3
f1 (ppm)

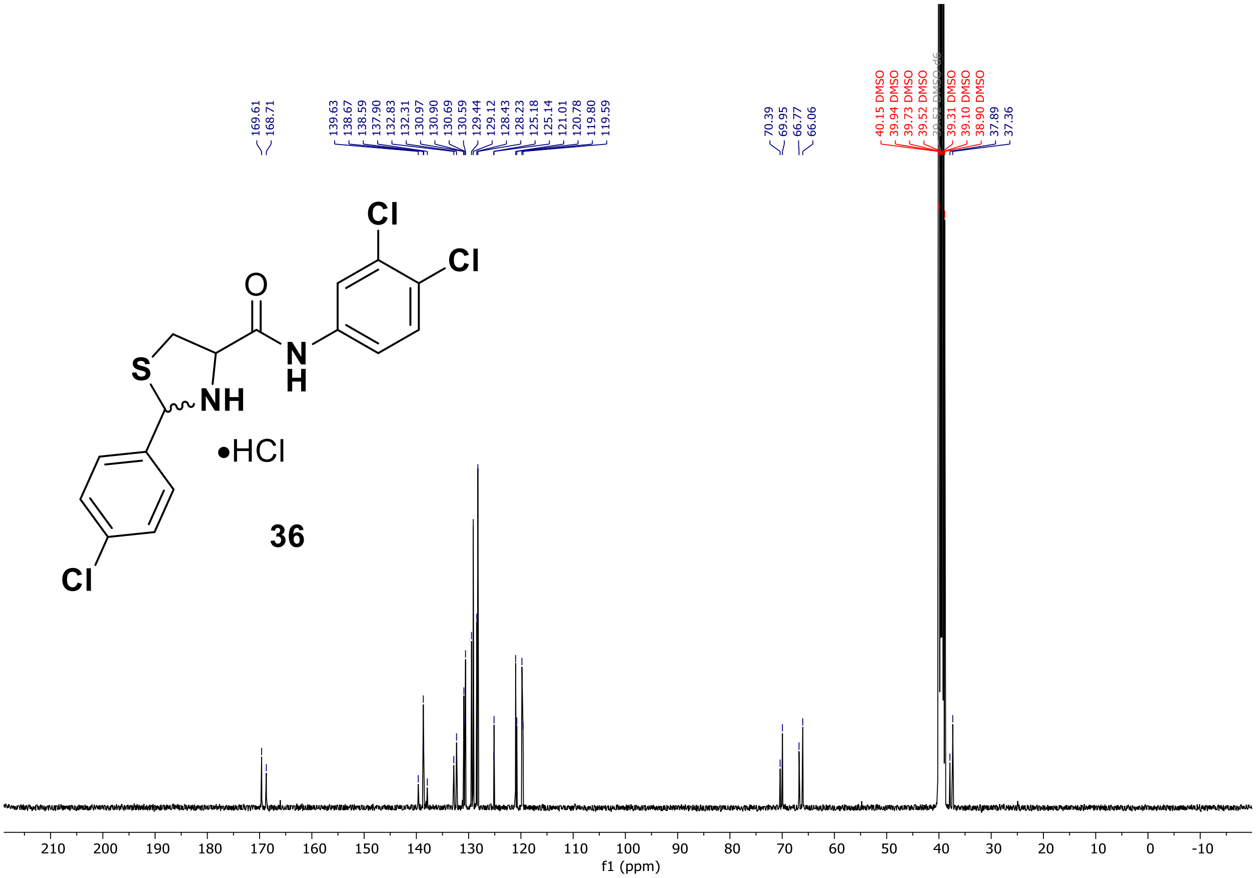


### 8. HPLC Purity chromatographs

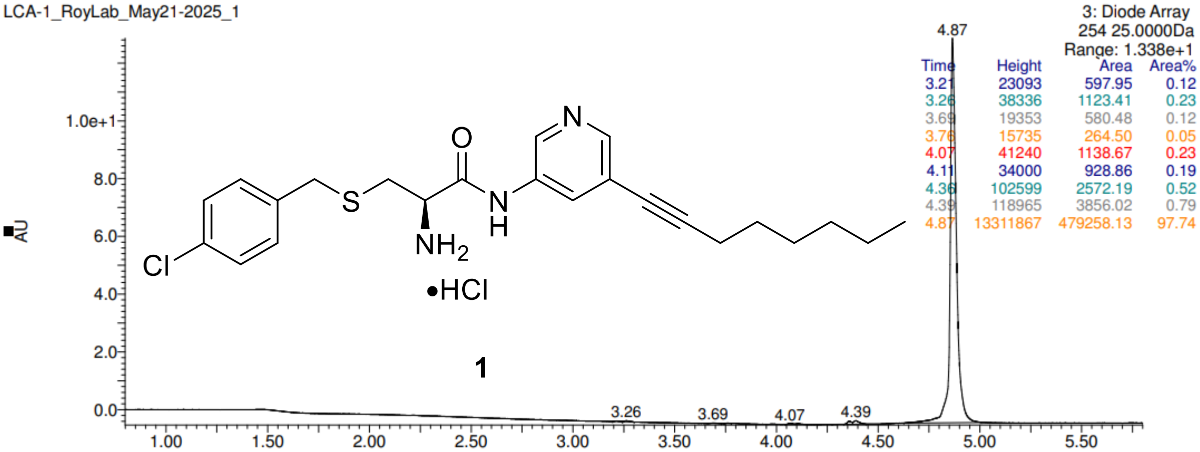


| Time | Height | Area | Area% |
|---|---|---|---|
| 3.21 | 23093 | 597.95 | 0.12 |
| 3.26 | 38336 | 1123.41 | 0.23 |
| 3.69 | 19353 | 580.48 | 0.12 |
| 3.76 | 15735 | 264.50 | 0.05 |
| 4.07 | 41240 | 1138.67 | 0.23 |
| 4.11 | 34000 | 928.86 | 0.19 |
| 4.36 | 102599 | 2572.19 | 0.52 |
| 4.39 | 118965 | 3856.02 | 0.79 |
| 4.87 | 13311867 | 479258.13 | 97.74 |

MK-2-19-30_RoyLab_14Jan26_2

3: Diode Array
254 20.0000Da
Range: 1.236e+1

| Time | Height | Area | Area% |
|---|---|---|---|
| 2.49 | 26022 | 351.20 | 0.08 |
| 2.79 | 165592 | 3433.68 | 0.77 |
| 3.01 | 12134498 | 443905.53 | 99.08 |
| 3.47 | 13649 | 324.17 | 0.07 |

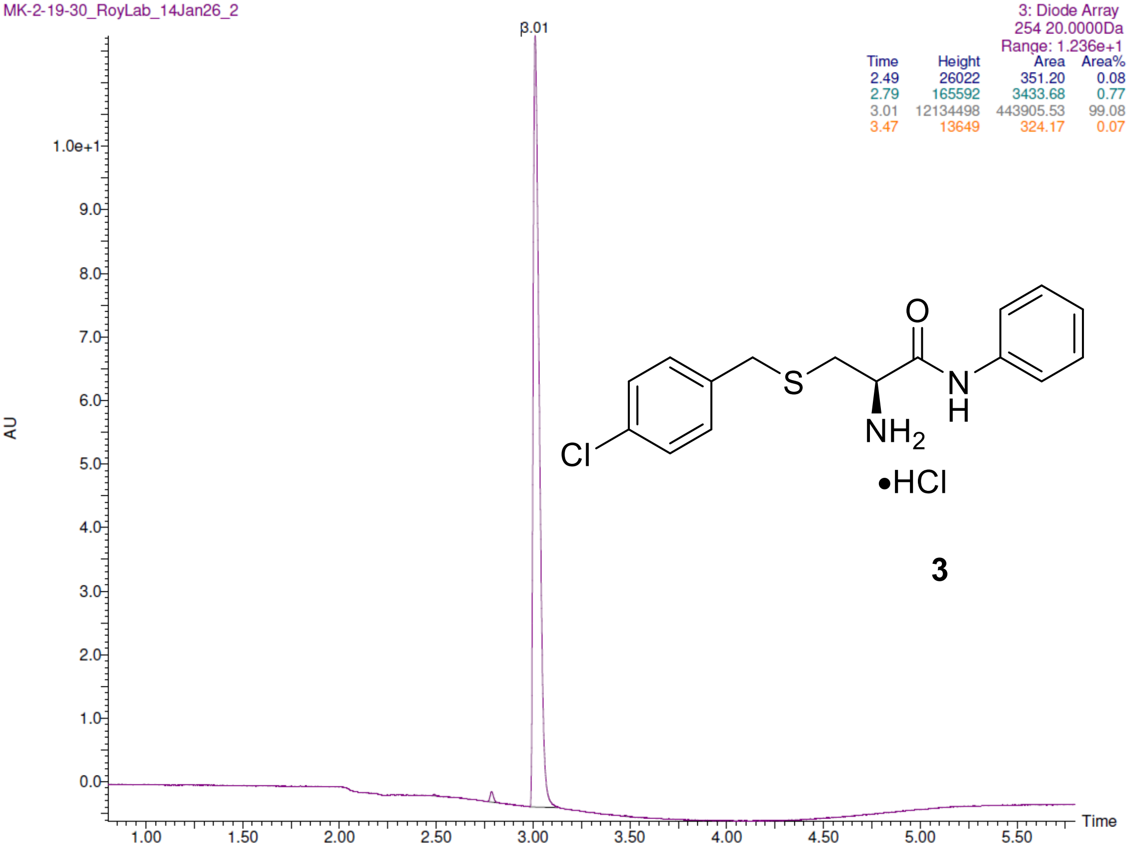


**3**

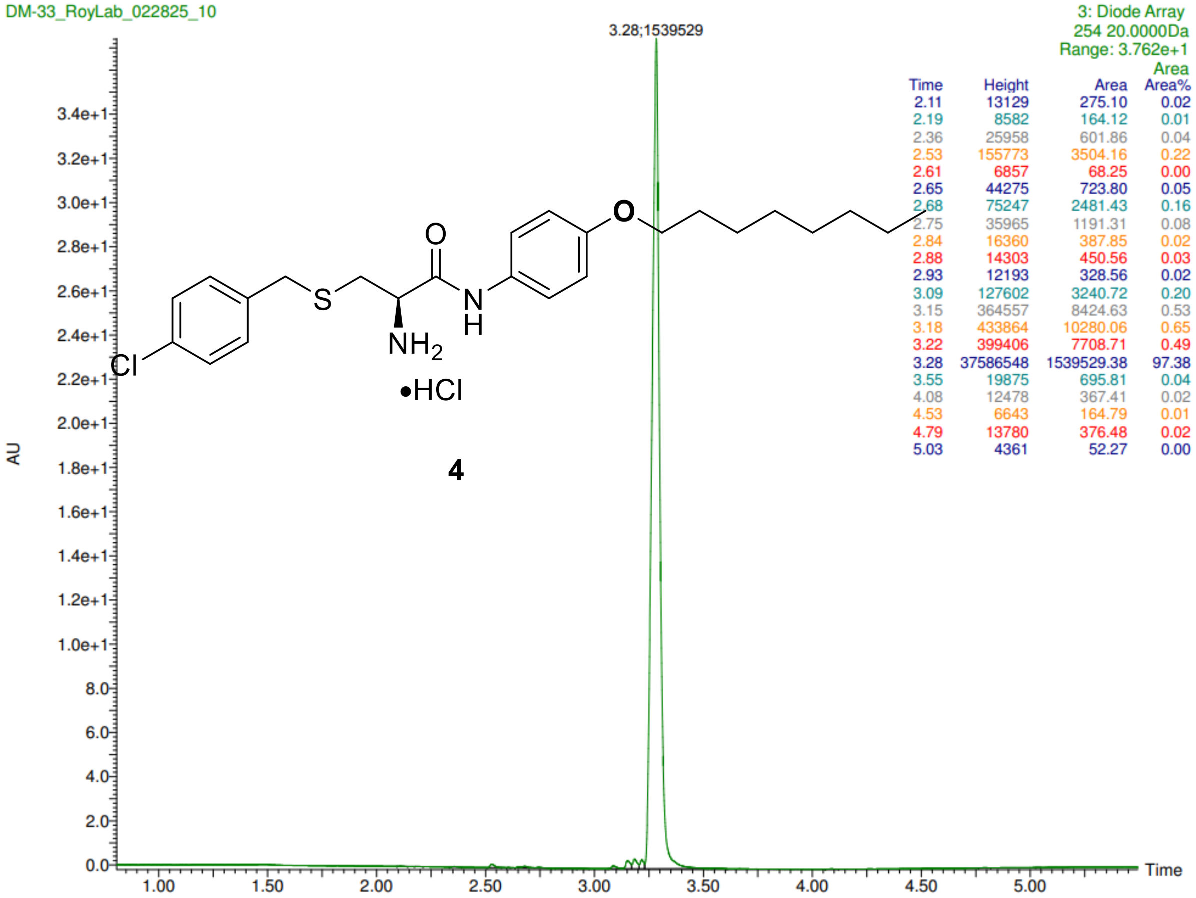


| Time | Height | Area | Area% |
|---|---|---|---|
| 2.11 | 13129 | 275.10 | 0.02 |
| 2.19 | 8582 | 164.12 | 0.01 |
| 2.36 | 25958 | 601.86 | 0.04 |
| 2.53 | 155773 | 3504.16 | 0.22 |
| 2.61 | 6857 | 68.25 | 0.00 |
| 2.65 | 44275 | 723.80 | 0.05 |
| 2.68 | 75247 | 2481.43 | 0.16 |
| 2.75 | 35965 | 1191.31 | 0.08 |
| 2.84 | 16360 | 387.85 | 0.02 |
| 2.88 | 14303 | 450.56 | 0.03 |
| 2.93 | 12193 | 328.56 | 0.02 |
| 3.09 | 127602 | 3240.72 | 0.20 |
| 3.15 | 364557 | 8424.63 | 0.53 |
| 3.18 | 433864 | 10280.06 | 0.65 |
| 3.22 | 399406 | 7708.71 | 0.49 |
| 3.28 | 37586548 | 1539529.38 | 97.38 |
| 3.55 | 19875 | 695.81 | 0.04 |
| 4.08 | 12478 | 367.41 | 0.02 |
| 4.53 | 6643 | 164.79 | 0.01 |
| 4.79 | 13780 | 376.48 | 0.02 |
| 5.03 | 4361 | 52.27 | 0.00 |

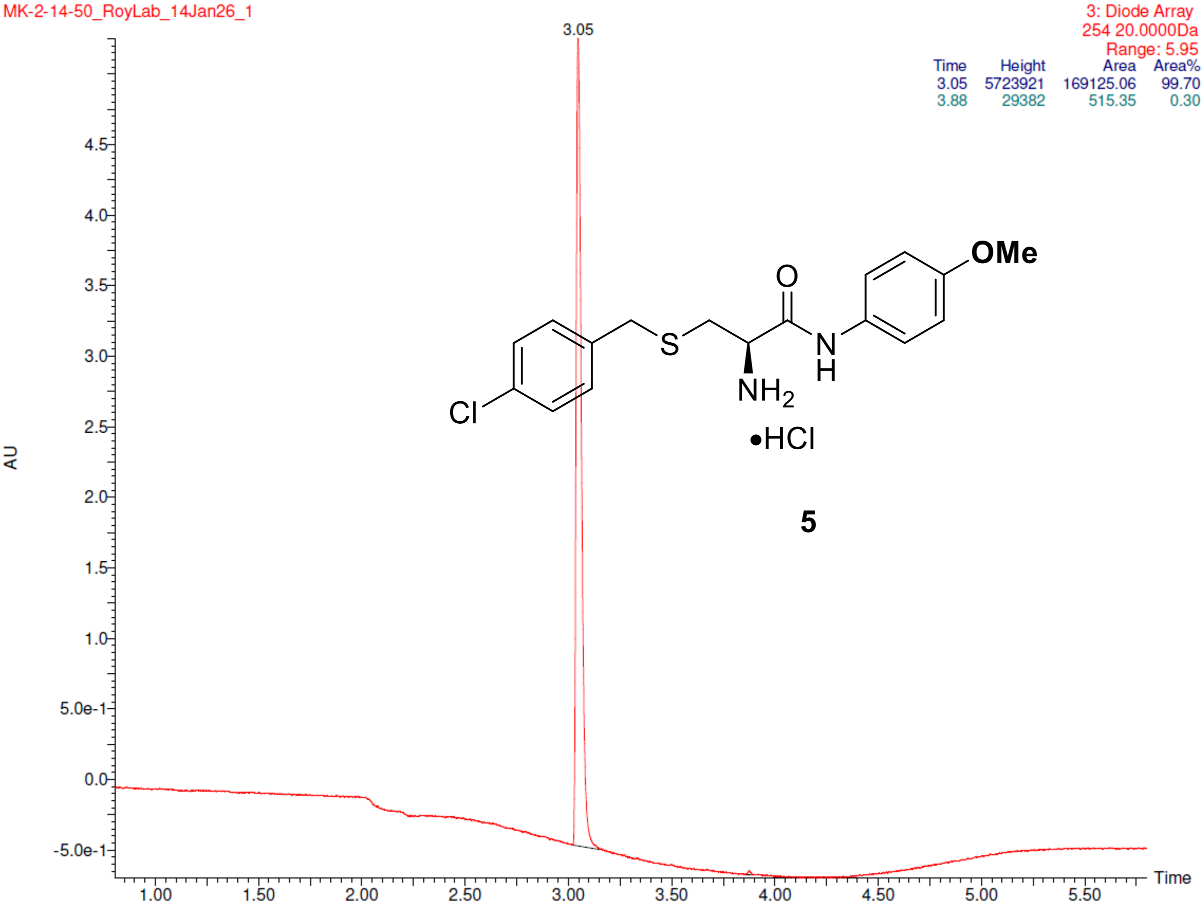


| Time | Height | Area | Area% |
| --- | --- | --- | --- |
| 3.05 | 5723921 | 169125.06 | 99.70 |
| 3.88 | 29382 | 515.35 | 0.30 |

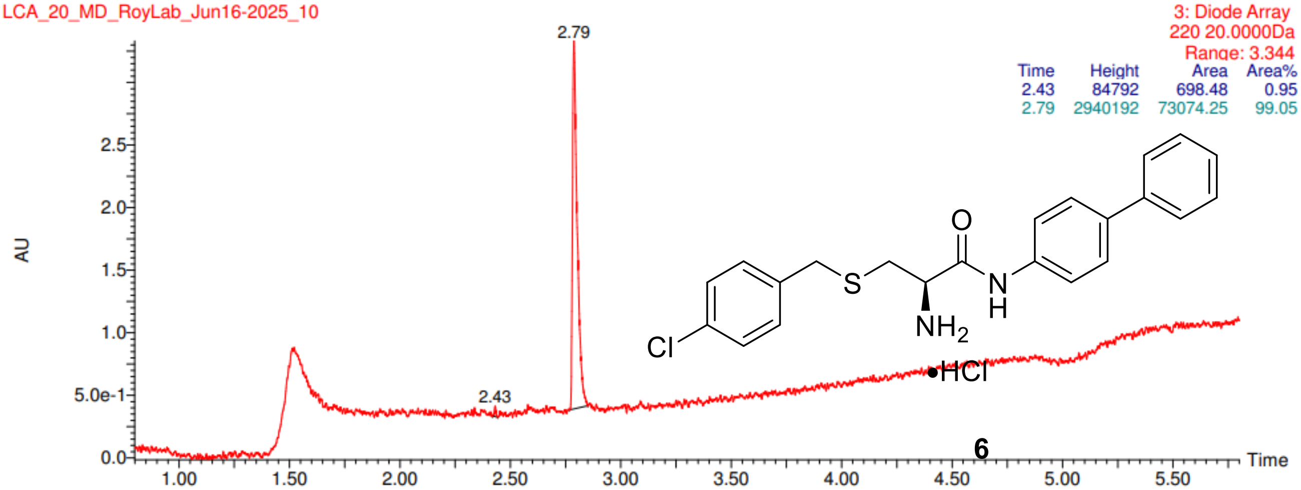


| Time | Height | Area | Area% |
| --- | --- | --- | --- |
| 2.43 | 84792 | 698.48 | 0.95 |
| 2.79 | 2940192 | 73074.25 | 99.05 |

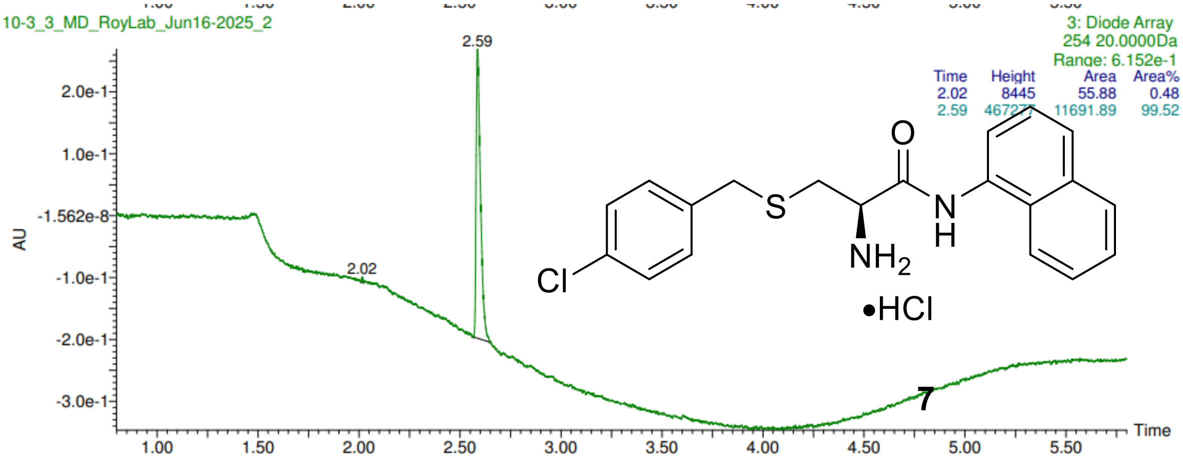


| Time | Height | Area | Area% |
| --- | --- | --- | --- |
| 2.02 | 8445 | 55.88 | 0.48 |
| 2.59 | 467277 | 11691.89 | 99.52 |

**7**

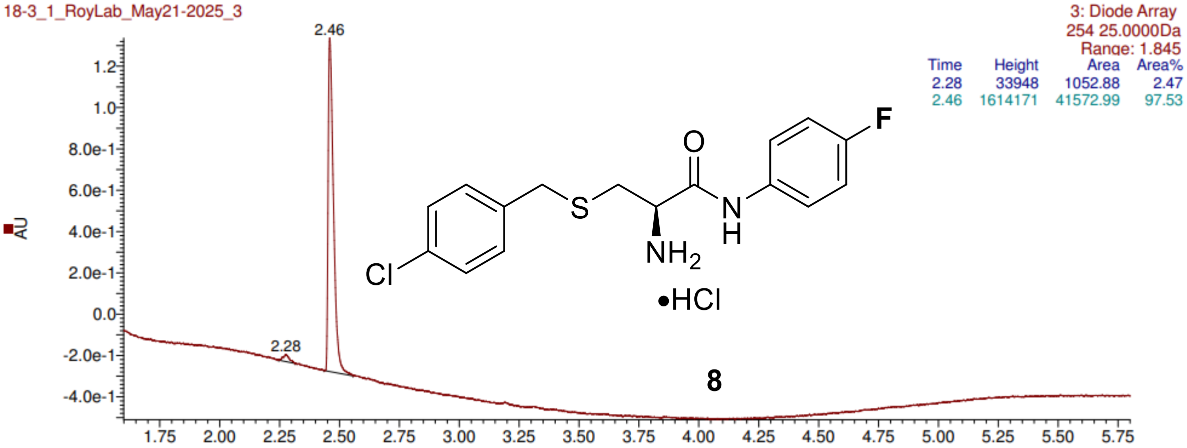


| Time | Height | Area | Area% |
| --- | --- | --- | --- |
| 2.28 | 33948 | 1052.88 | 2.47 |
| 2.46 | 1614171 | 41572.99 | 97.53 |

**8**

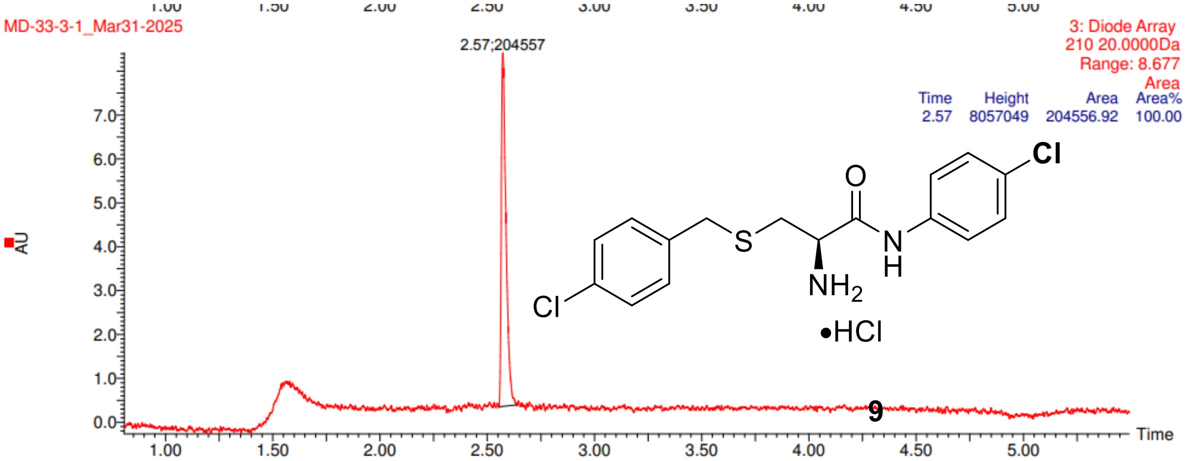


| Time | Height | Area | Area% |
| --- | --- | --- | --- |
| 2.57 | 8057049 | 204556.92 | 100.00 |

**9**

MK-2-21-28_RoyLab_05Feb26_8

3: Diode Array
245 20.0000Da
Range: 1.597e+1

| Time | Height | Area | Area% |
| --- | --- | --- | --- |
| 2.77 | 33718 | 726.16 | 0.11 |
| 2.85 | 25357 | 441.82 | 0.06 |
| 3.07 | 15851142 | 680494.50 | 99.71 |
| 3.86 | 28303 | 778.12 | 0.11 |

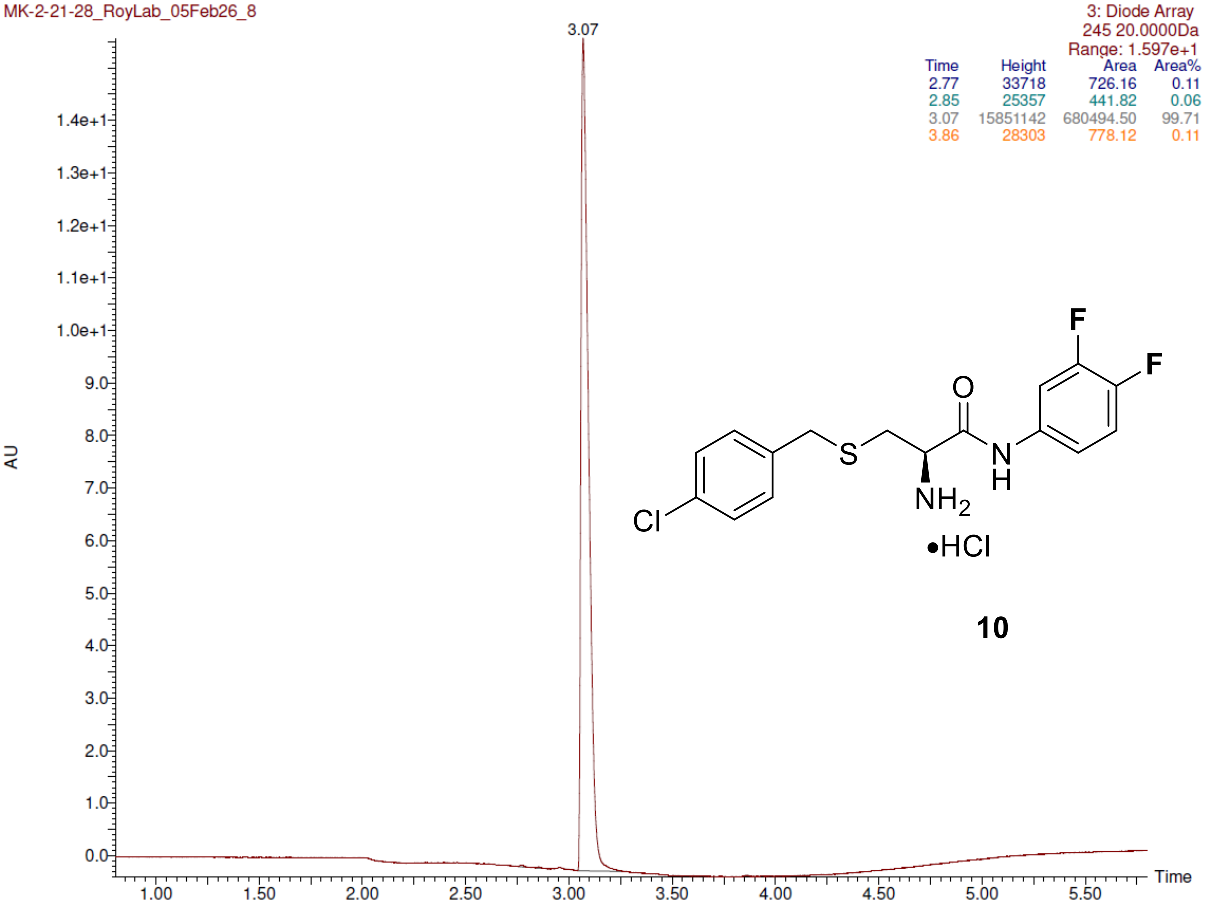


**10**

MD-17_RoyLab_Apr04-2025

3: Diode Array
252 20.0000Da
Range: 4.811

| | | | Area |
|---|---|---|---|
| Time | Height | Area | Area% |
| 1.99 | 4996 | 28.25 | 0.02 |
| 2.58 | 20107 | 479.64 | 0.40 |
| 2.70 | 4716348 | 119069.29 | 99.58 |

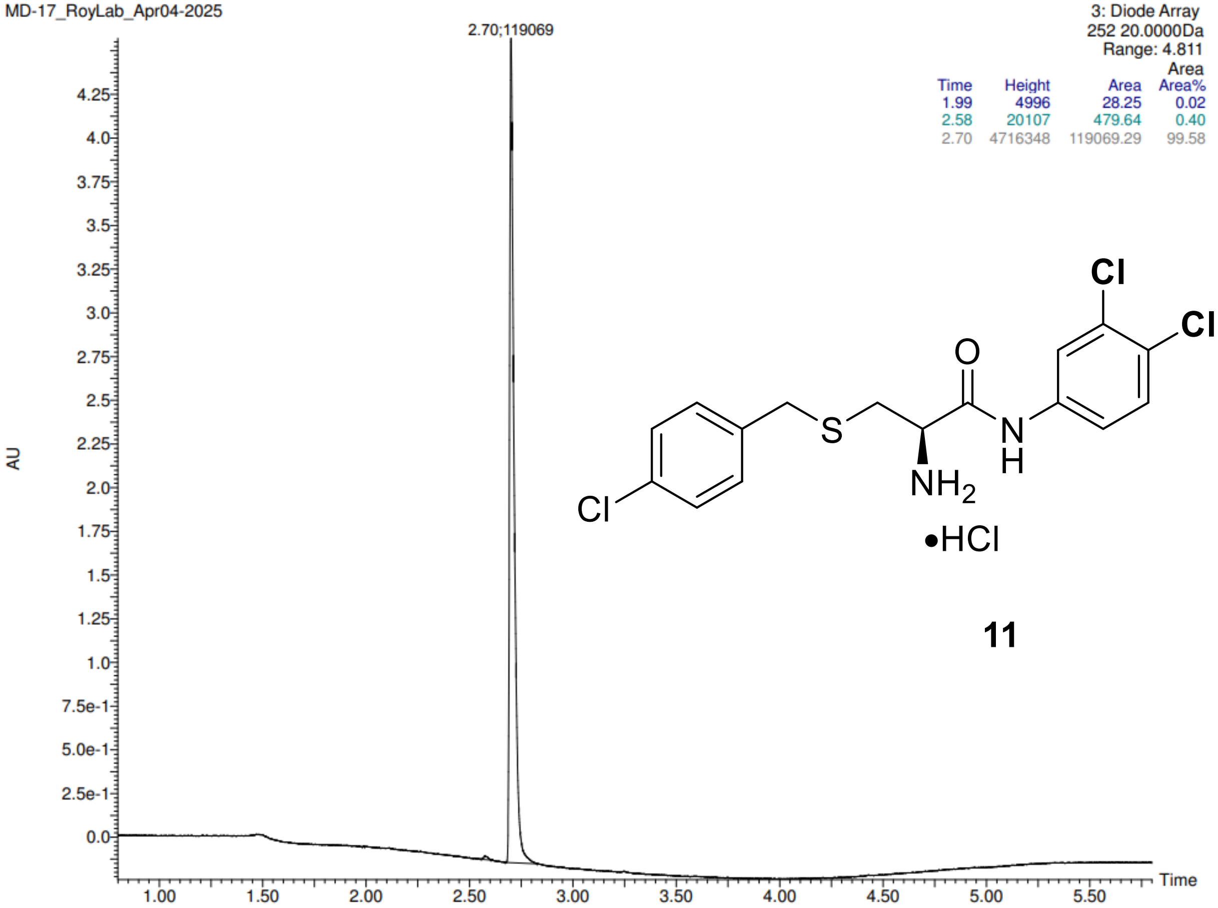


**11**

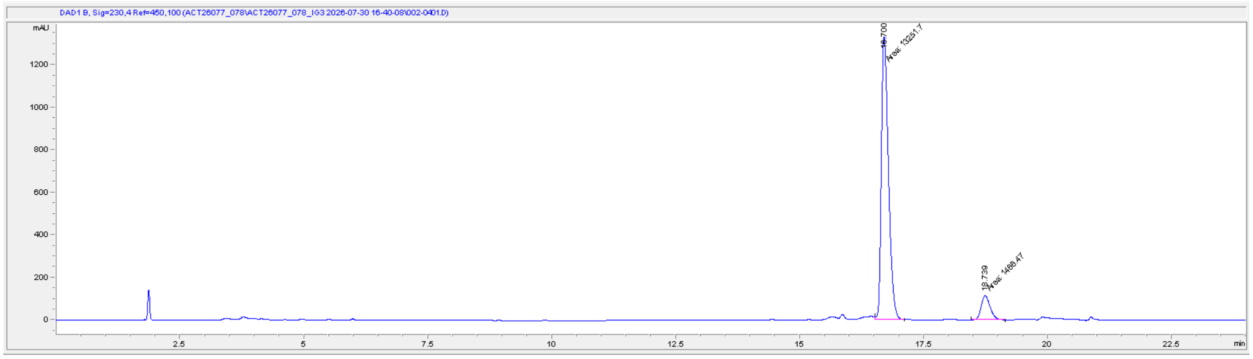

MK-2-20-46_RoyLab_05Feb26_4

3: Diode Array
245 50.0000Da
Range: 1.578e+1

| Time | Height | Area | Area% |
| --- | --- | --- | --- |
| 2.94 | 122972 | 8202.51 | 1.55 |
| 3.04 | 55179 | 880.69 | 0.17 |
| 3.39 | 15666790 | 520973.38 | 98.15 |
| 3.87 | 43657 | 711.90 | 0.13 |

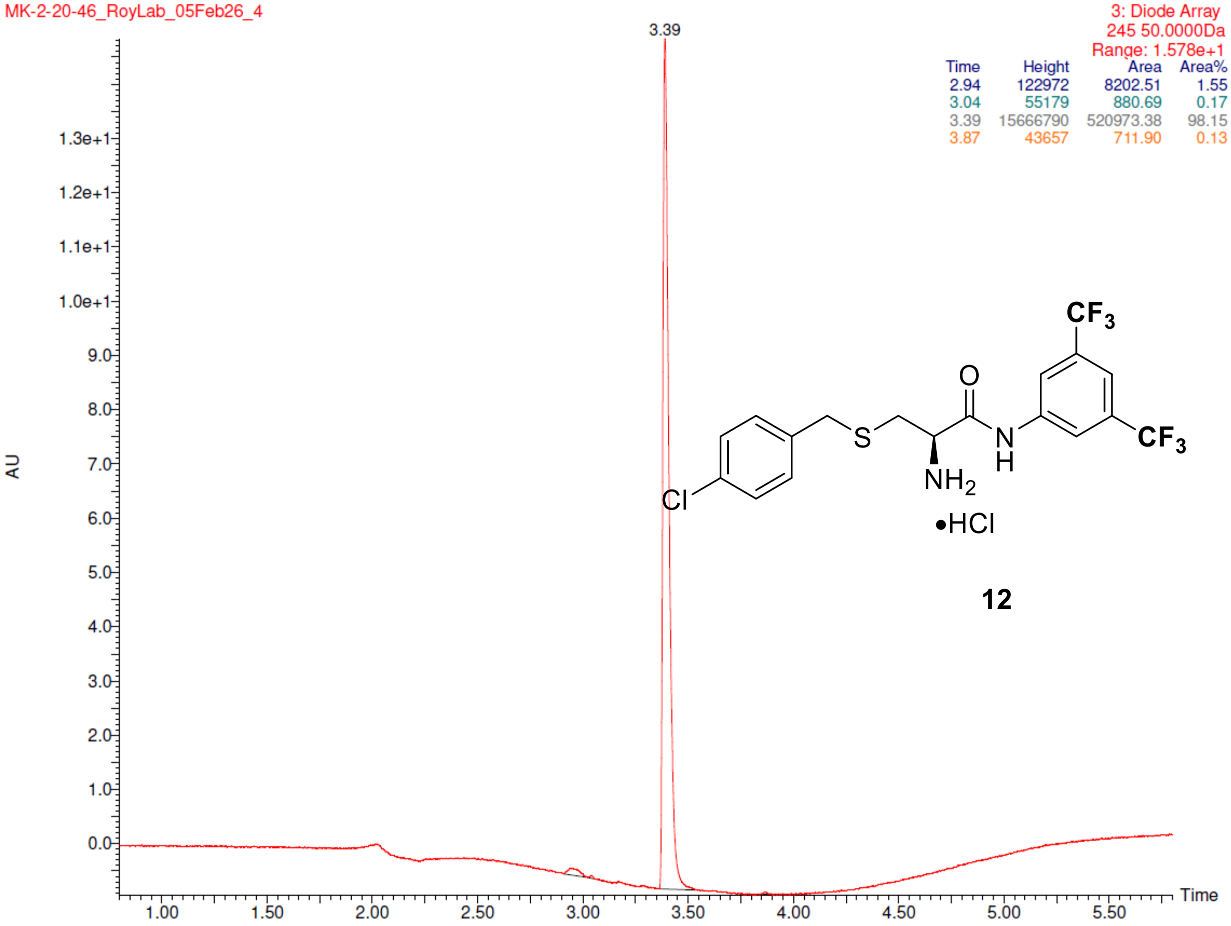


**12**

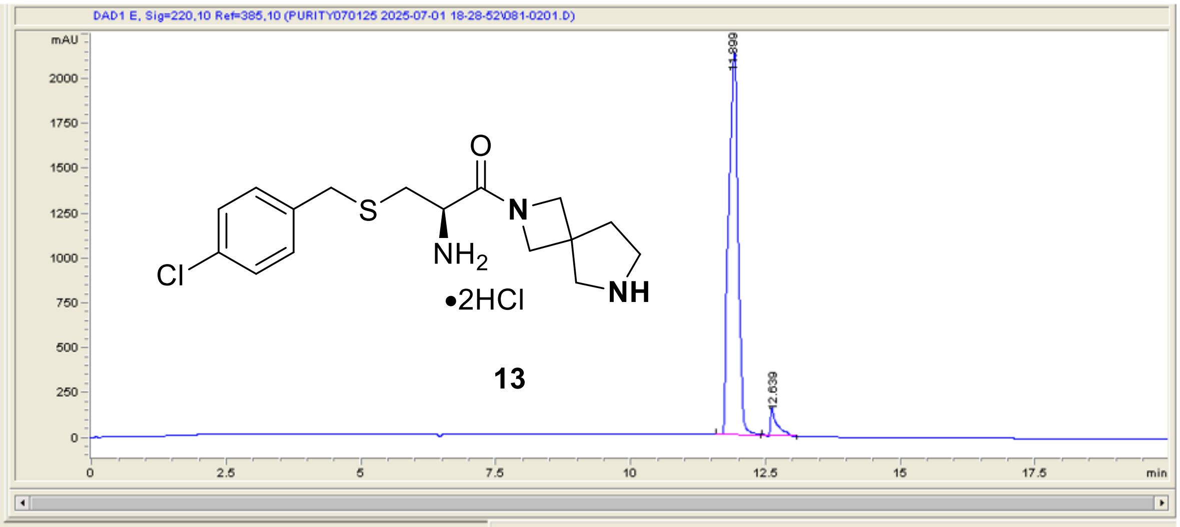


| # | Time | Area | Height | Width | Area% | Symmetry |
|---|---|---|---|---|---|---|
| 1 | 11.899 | 25714.9 | 2069.6 | 0.209 | 95.179 | 0.998 |
| 2 | 12.639 | 1302.4 | 115.9 | 0.1711 | 4.821 | 0.488 |

**File Information**

| | |
|---|---|
| LC-File | 081-0201.D |
| File Path | C:\CHEM32\1\DATA\PURITY070125 2025-07-01 18-28-52\ |
| Date | 01-Jul-25, 18:51:36 |
| Sample | 19-3.5_RoyLab |
| Sample Info | |
| Barcode | |
| Operator | |
| Method | PURITY_20MIN.M |
| Analysis Time | 20 min |
| Sampling Rate | 0.0067 min (0.402 sec), 3001 datapoints |

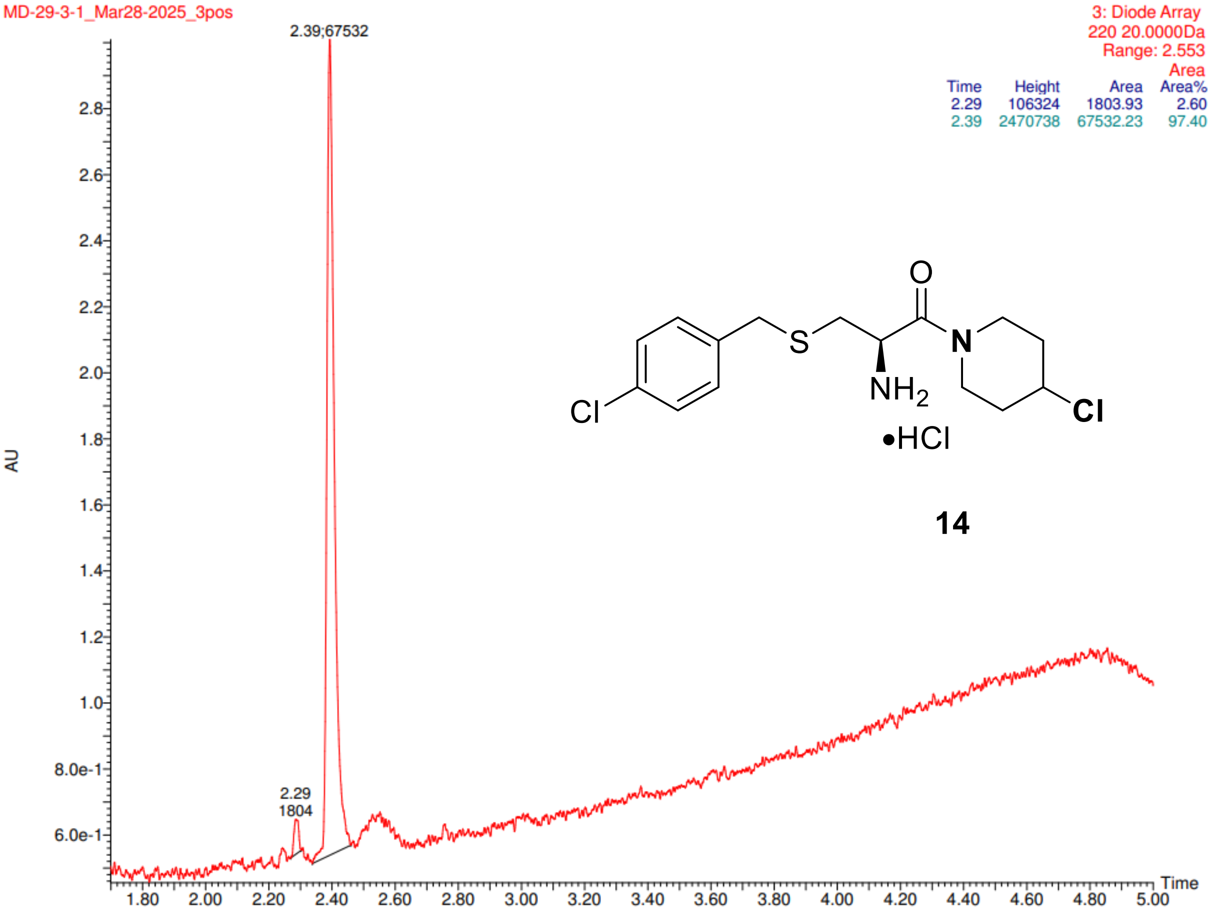



| Time | Height | Area | Area% |
| --- | --- | --- | --- |
| 2.29 | 106324 | 1803.93 | 2.60 |
| 2.39 | 2470738 | 67532.23 | 97.40 |

**14**

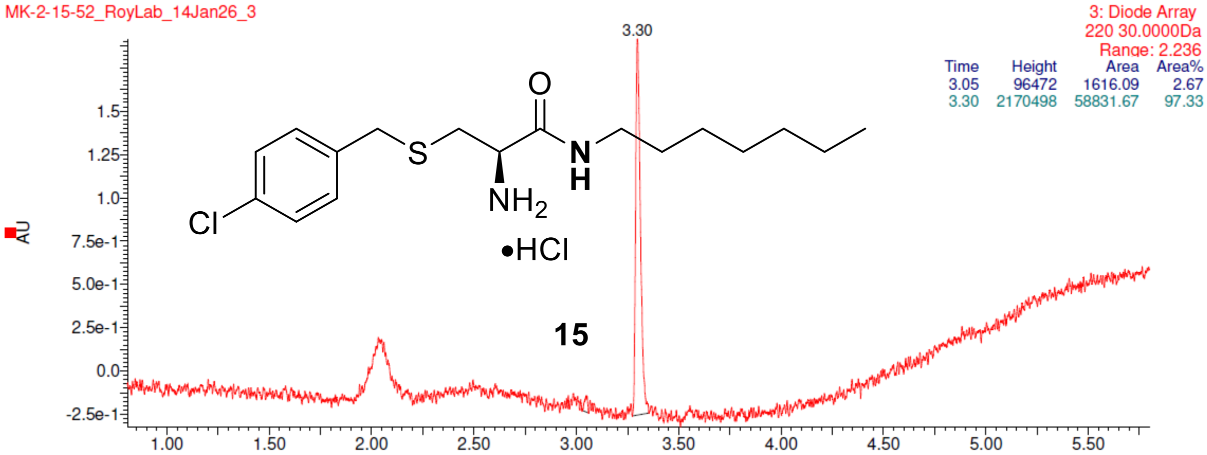



| Time | Height | Area | Area% |
| --- | --- | --- | --- |
| 3.05 | 96472 | 1616.09 | 2.67 |
| 3.30 | 2170498 | 58831.67 | 97.33 |

**15**

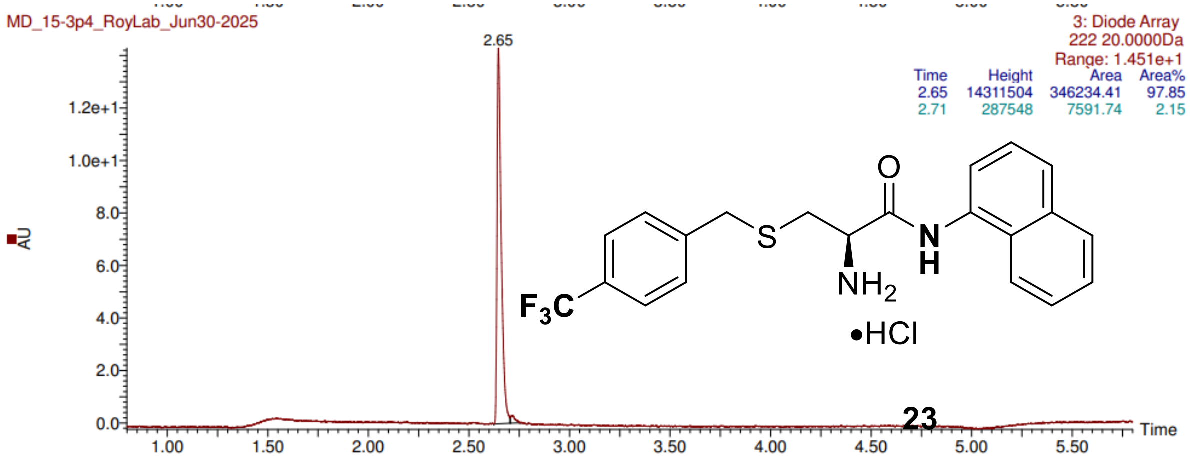


| Time | Height | Area | Area% |
| --- | --- | --- | --- |
| 2.65 | 14311504 | 346234.41 | 97.85 |
| 2.71 | 287548 | 7591.74 | 2.15 |

**23**

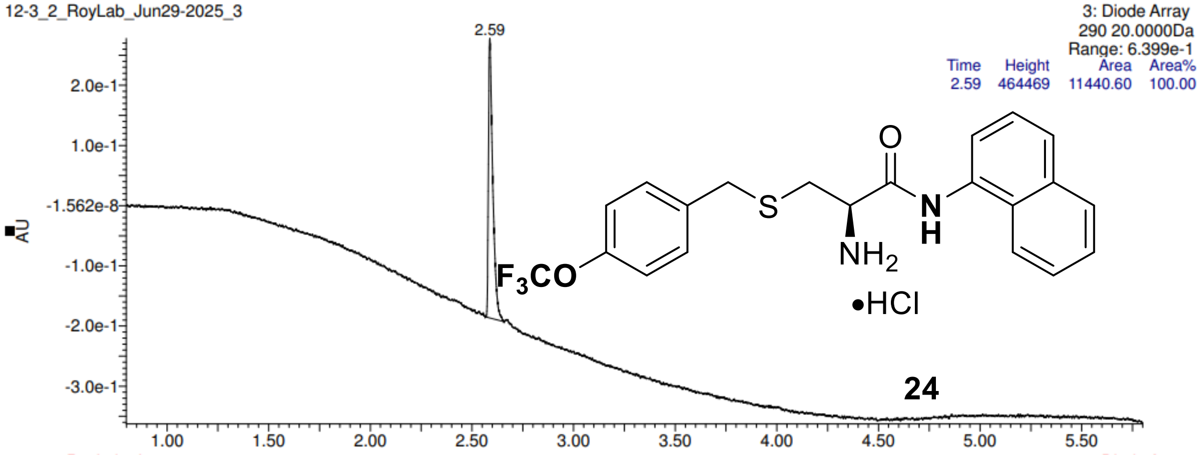


| Time | Height | Area | Area% |
| --- | --- | --- | --- |
| 2.59 | 464469 | 11440.60 | 100.00 |

**24**

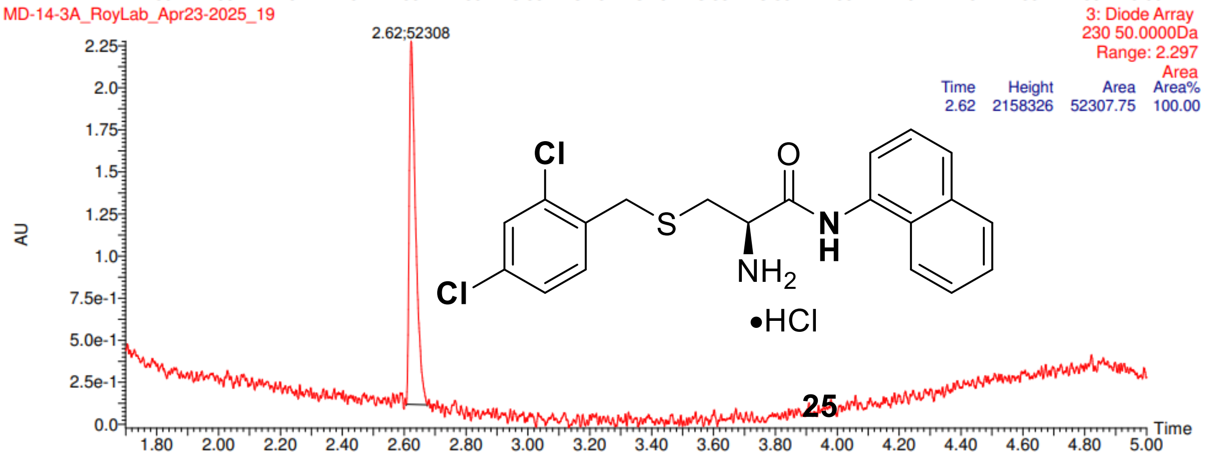


| Time | Height | Area | Area% |
| --- | --- | --- | --- |
| 2.62 | 2158326 | 52307.75 | 100.00 |

**25**

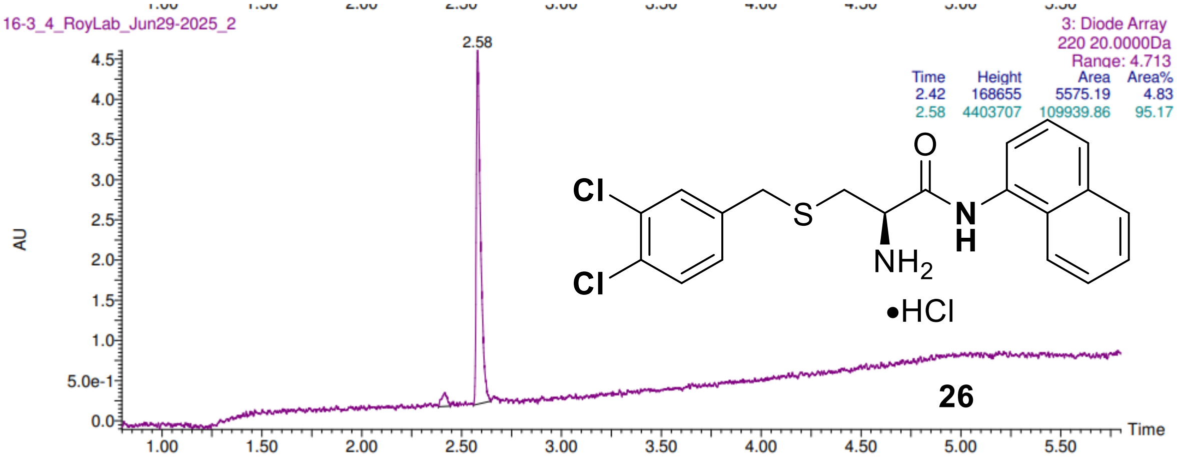


| Time | Height | Area | Area% |
|---|---|---|---|
| 2.42 | 168655 | 5575.19 | 4.83 |
| 2.58 | 4403707 | 109939.86 | 95.17 |

**26**

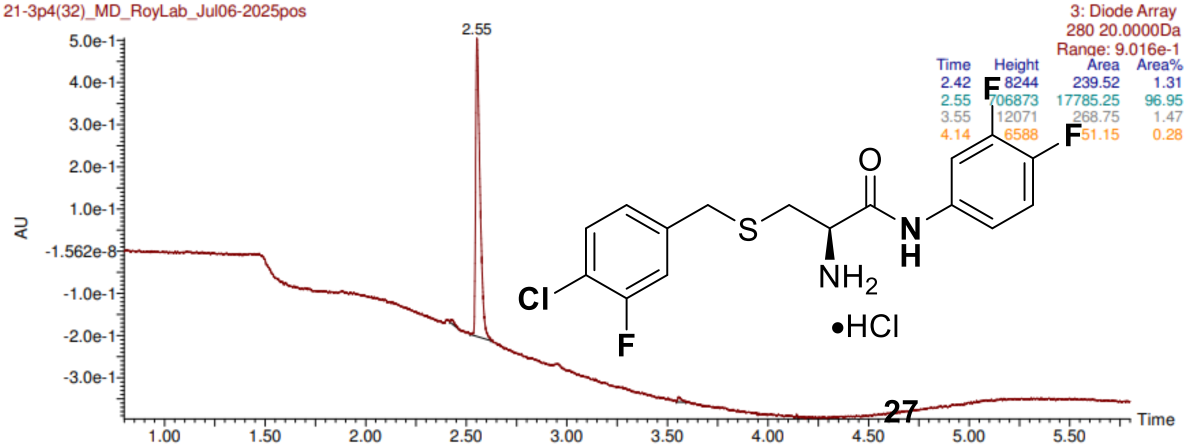


| Time | Height | Area | Area% |
|---|---|---|---|
| 2.42 | 8244 | 239.52 | 1.31 |
| 2.55 | 706873 | 17785.25 | 96.95 |
| 3.55 | 12071 | 268.75 | 1.47 |
| 4.14 | 6588 | 51.15 | 0.28 |

**27**

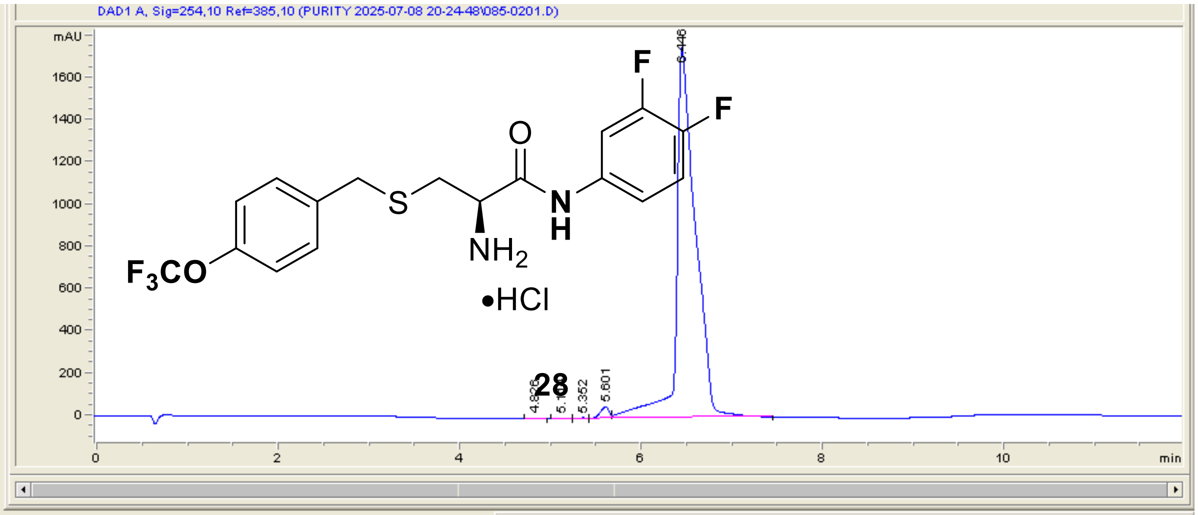


**28**

| # | Time | Area | Height | Width | Area% | Symmetry |
|---|---|---|---|---|---|---|
| 1 | 4.826 | 12.4 | 2.5 | 0.0745 | 0.047 | 1.156 |
| 2 | 5.114 | 17.5 | 2.3 | 0.1011 | 0.067 | 0.488 |
| 3 | 5.352 | 21.2 | 4.1 | 0.0782 | 0.081 | 1.559 |
| 4 | 5.601 | 375.6 | 55.5 | 0.103 | 1.439 | 1.398 |
| 5 | 6.446 | 25667.4 | 1756.4 | 0.1945 | 98.365 | 0.458 |

| | File Information |
|---|---|
| LC-File | 085-0201.D |
| File Path | C:\CHEM32\1\DATA\PURITY 2025-07-08 20-24-48\ |
| Date | 08-Jul-25, 20:47:31 |
| Sample | 12-3.1 (33) |
| Sample Info | H2O-MeOH 070825 |
| Barcode | |
| Operator | |
| Method | NA_DEC04-2023.M |
| Analysis Time | 12 min |

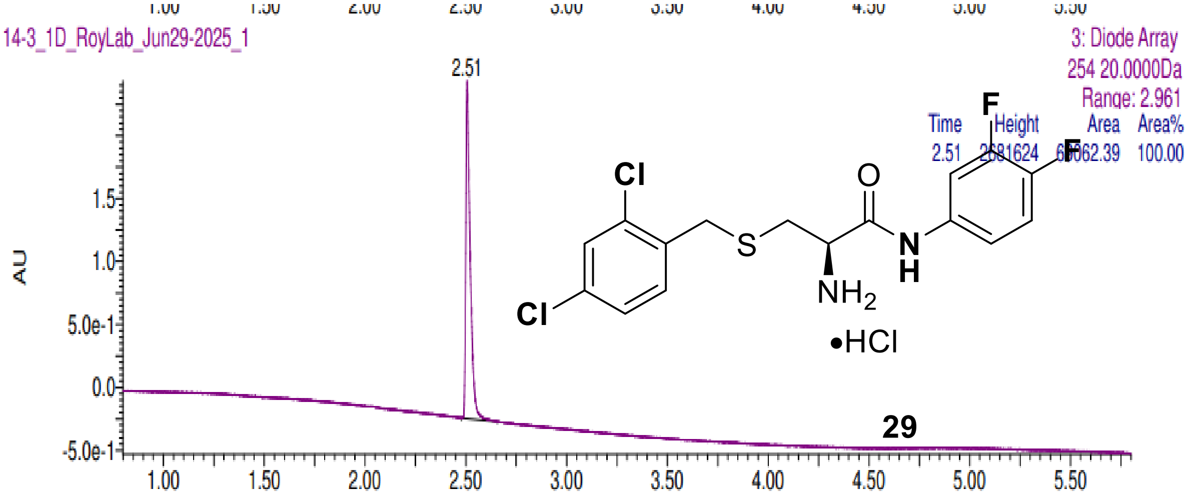


| Time | Height | Area | Area% |
|---|---|---|---|
| 2.51 | 2681624 | 6[illegible]062.39 | 100.00 |

**29**

13-3_2_MD_RoyLab_Jun16-2025_3

3: Diode Array
280 20.0000Da
Range: 2.901

| Time | Height | Area | Area% |
|---|---|---|---|
| 2.17 | 5931 | 81.93 | 0.12 |
| 2.32 | 2699417 | 68193.59 | 99.37 |
| 2.96 | 13315 | 348.38 | 0.51 |

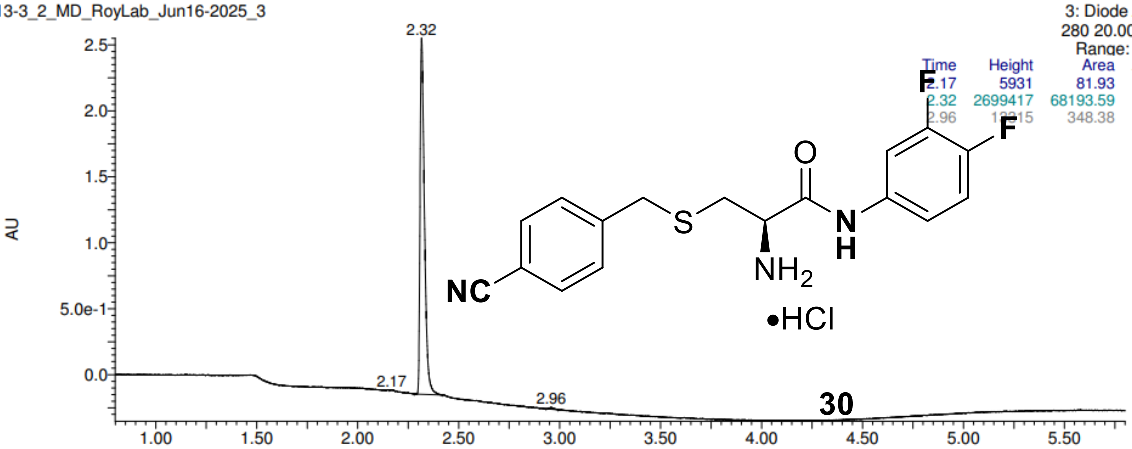


**30**

MD-30-3-1_Mar28-2025_4

3: Diode Array
254 20.0000Da
Range: 4.623

| | | | Area |
|---|---|---|---|
| Time | Height | Area | Area% |
| 2.26 | 25525 | 642.85 | 0.57 |
| 2.48 | 24552 | 534.54 | 0.47 |
| 2.61 | 4496865 | 111631.59 | 98.56 |
| 2.94 | 4418 | 30.93 | 0.03 |
| 3.60 | 17255 | 421.87 | 0.37 |

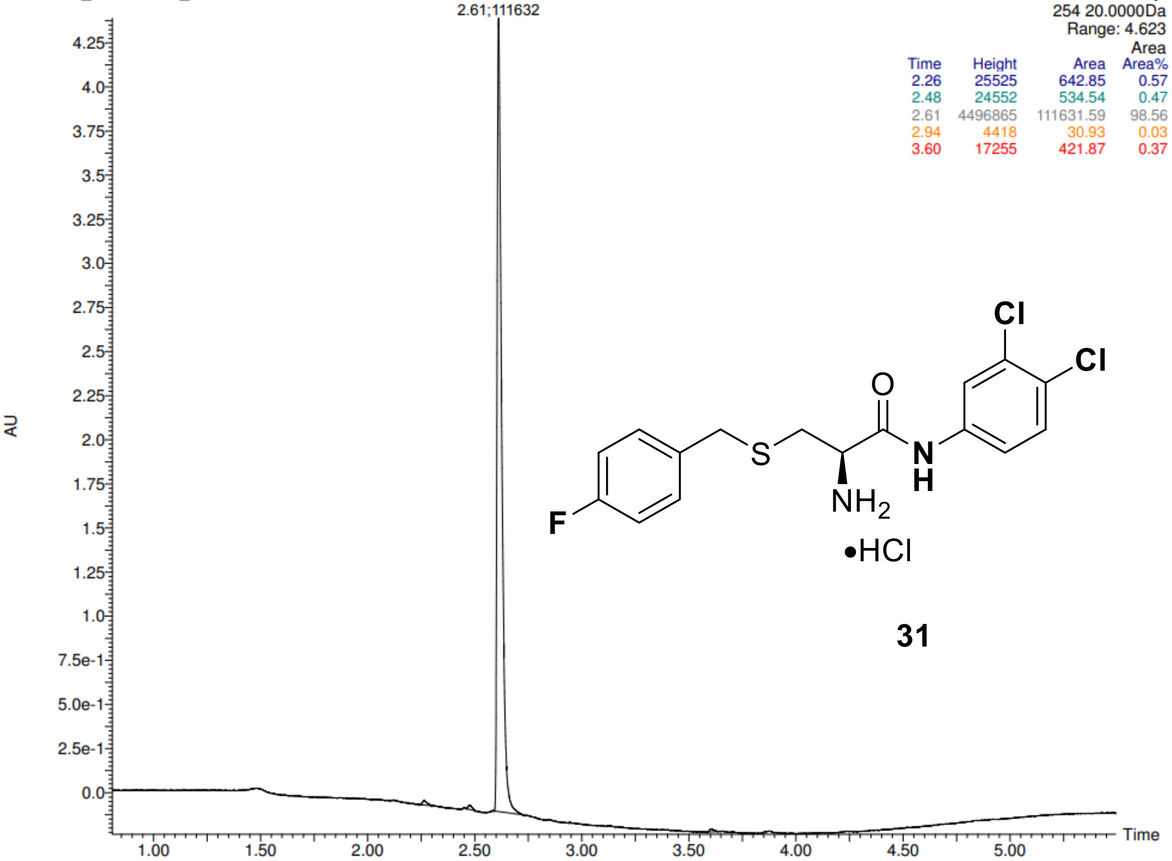


**31**

31-3-1_RoyLab_020625_8

3: Diode Array
220 20.0000Da
Range: 1.593e+1
Area

| Time | Height | Area | Area% |
| --- | --- | --- | --- |
| 2.22 | 44195 | 421.30 | 0.11 |
| 2.43 | 334154 | 9780.36 | 2.44 |
| 2.57 | 15883548 | 389979.28 | 97.45 |

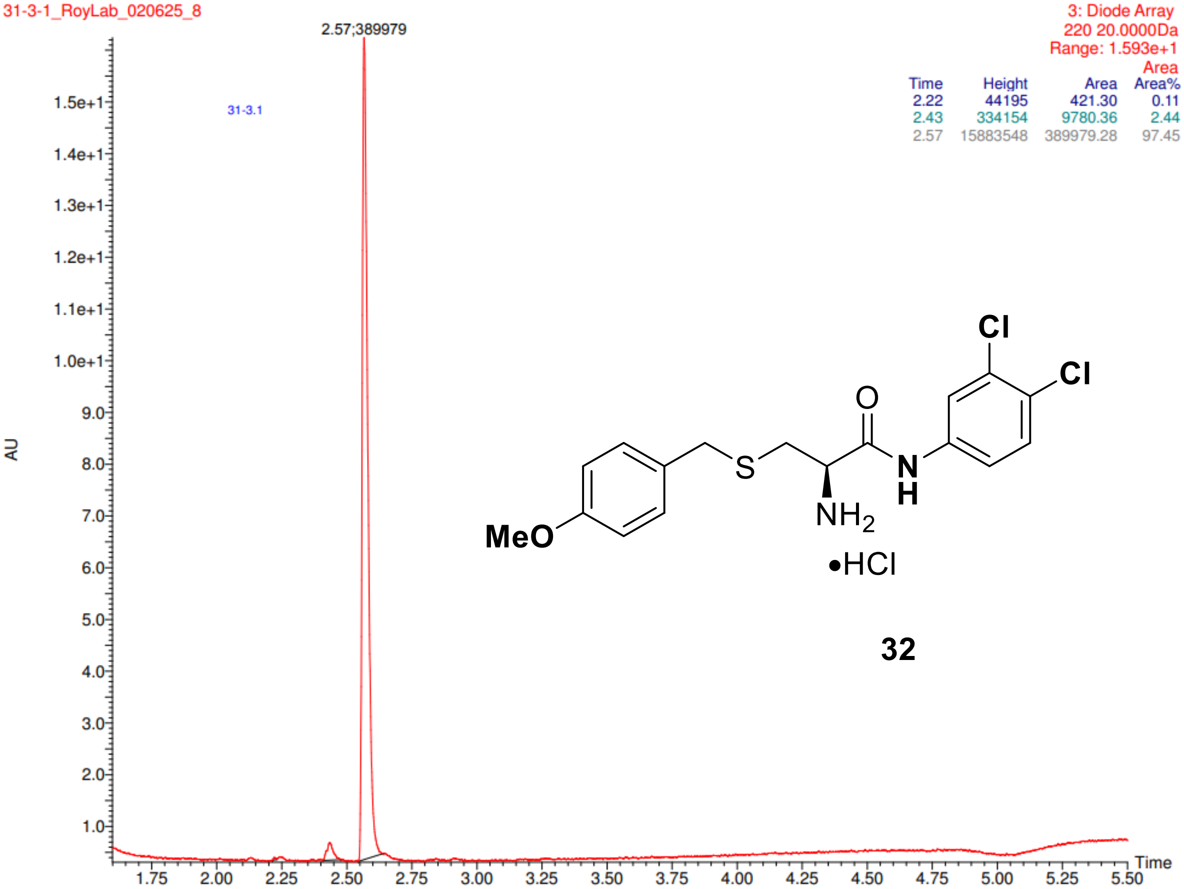


**32**

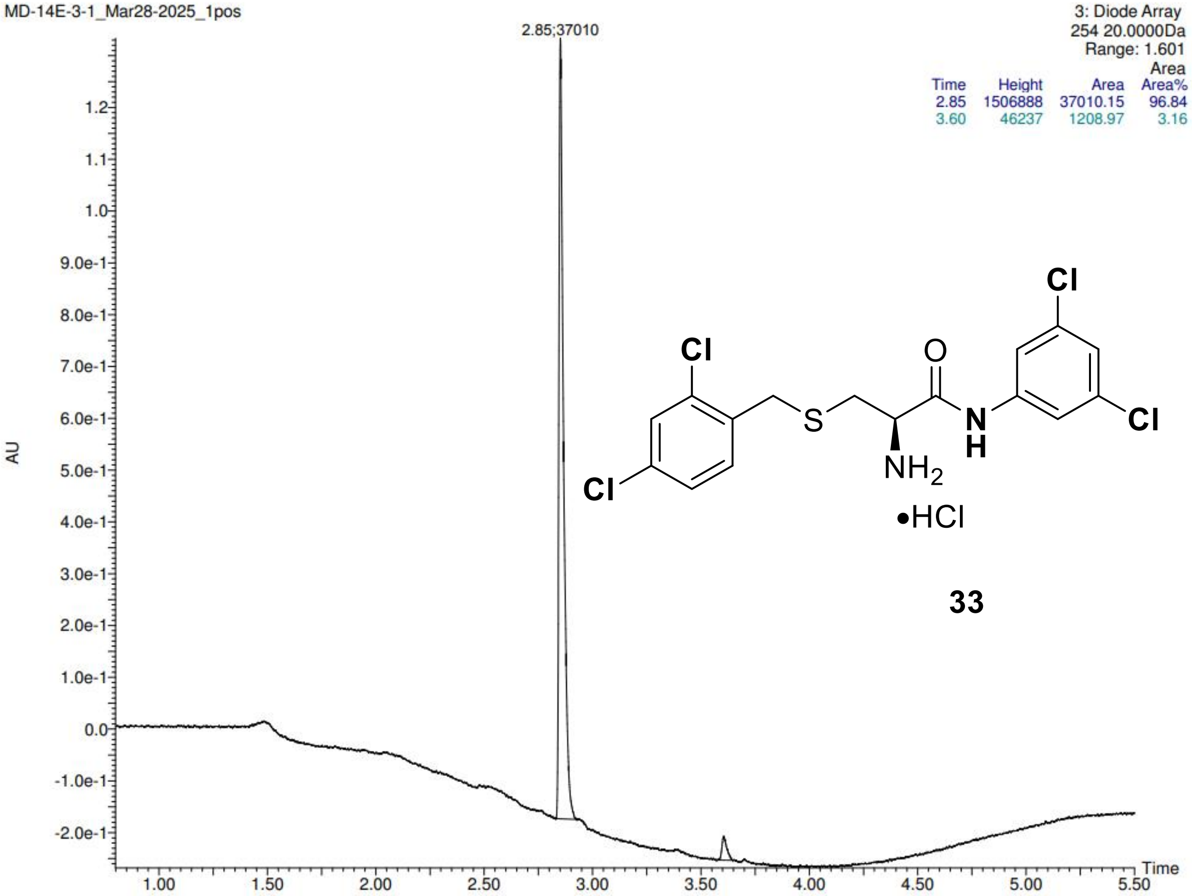


| Time | Height | Area | Area% |
|---|---|---|---|
| 2.85 | 1506888 | 37010.15 | 96.84 |
| 3.60 | 46237 | 1208.97 | 3.16 |

**33**

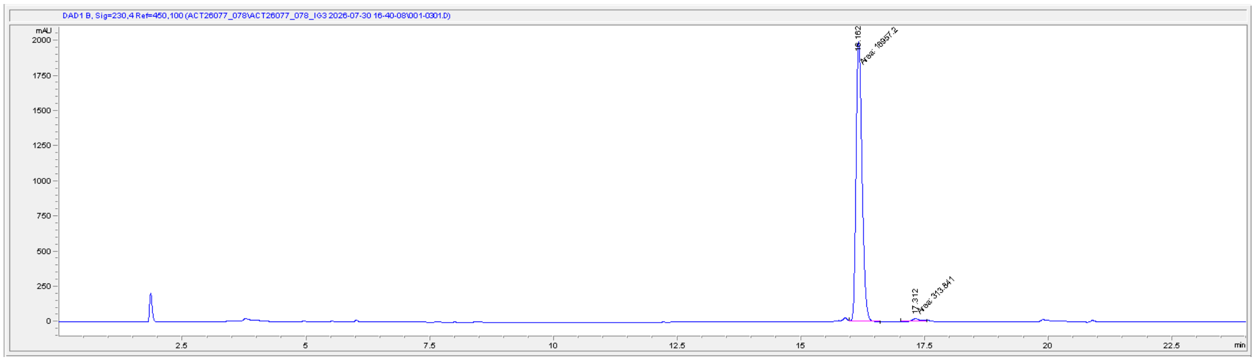

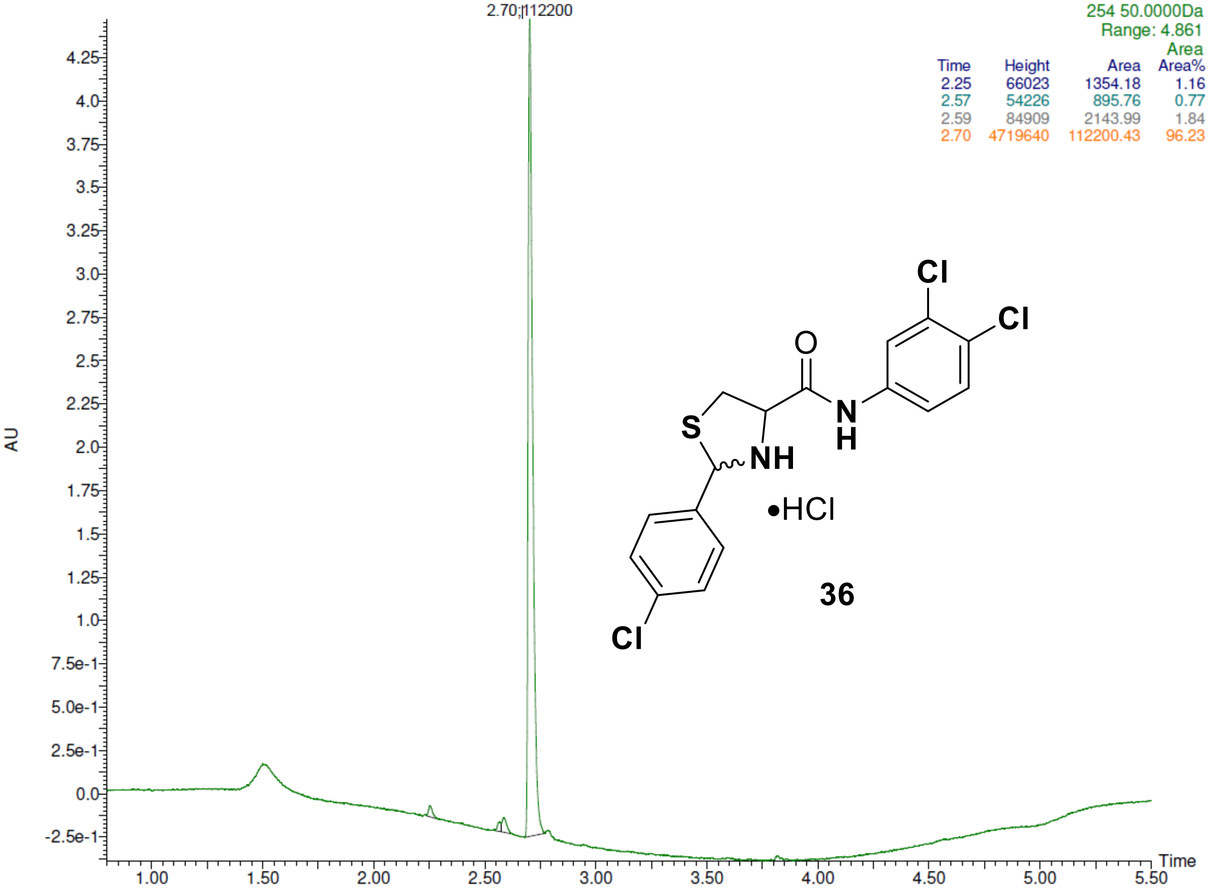



| Time | Height | Area | Area% |
| --- | --- | --- | --- |
| 2.25 | 66023 | 1354.18 | 1.16 |
| 2.57 | 54226 | 895.76 | 0.77 |
| 2.59 | 84909 | 2143.99 | 1.84 |
| 2.70 | 4719640 | 112200.43 | 96.23 |

#### 9. References


(1) Song, Z.-C.; Ma, G.-Y.; Zhu, H.-L. Synthesis, Characterization and Antibacterial Activities of N-Tert-Butoxycarbonyl-Thiazolidine Carboxylic Acid. *RSC Adv.* **2015**, 5 (32), 24824–24833. https://doi.org/10.1039/c4ra15284k

(2) Berida, T.; McKee, S. R.; Chatterjee, S.; Manning, D. L.; Li, W.; Pandey, P.; Tripathi, S. K.; Mreyoud, Y.; Smirnov, A.; Doerksen, R. J.; Jackson, M.; Ducho, C.; Stallings, C. L.; Roy, S. Discovery, Synthesis, and Optimization of 1,2,4-Triazolyl Pyridines Targeting Mycobacterium Tuberculosis. *ACS Infect. Dis.* **2023**, *9* (11), 2282–2298. https://doi.org/10.1021/acsinfecdis.3c00341

(3) Filipová, L.; Kohagen, M.; Štacko, P.; Muchová, E.; Slavíček, P.; Klán, P. Photoswitching of Azobenzene-Based Reverse Micelles above and at Subzero Temperatures As Studied by NMR and Molecular Dynamics Simulations. *Langmuir* **2017**, *33* (9), 2306–2317. https://doi.org/10.1021/acs.langmuir.6b04455

(4) Chen, S.; Zhou, Y.; Chen, Y.; Gu, J. Fastp: An Ultra-Fast All-in-One FASTQ Preprocessor. *Bioinformatics* **2018**, *34* (17), i884–i890. https://doi.org/10.1093/bioinformatics/bty560

(5) Dobin, A.; Davis, C. A.; Schlesinger, F.; Drenkow, J.; Zaleski, C.; Jha, S.; Batut, P.; Chaisson, M.; Gingeras, T. R. STAR: Ultrafast Universal RNA-Seq Aligner. *Bioinformatics* **2013**, *29* (1), 15–21. https://doi.org/10.1093/bioinformatics/bts635

(6) Janbon, G.; Ormerod, K. L.; Paulet, D.; Byrnes, E. J.; Yadav, V.; Chatterjee, G.; Mullapudi, N.; Hon, C.-C.; Billmyre, R. B.; Brunel, F.; Bahn, Y.-S.; Chen, W.; Chen, Y.; Chow, E. W. L.; Coppée, J.-Y.; Floyd-Averette, A.; Gaillardin, C.; Gerik, K. J.; Goldberg, J.; Gonzalez-Hilarion, S.; Gujja, S.; Hamlin, J. L.; Hsueh, Y.-P.; Ianiri, G.; Jones, S.; Kodira, C. D.; Kozubowski, L.; Lam, W.; Marra, M.; Mesner, L. D.; Mieczkowski, P. A.; Moyrand, F.; Nielsen, K.; Proux, C.; Rossignol, T.; Schein, J. E.; Sun, S.; Wollschlaeger, C.; Wood, I. A.; Zeng, Q.; Neuvéglise, C.; Newlon, C. S.; Perfect, J. R.; Lodge, J. K.; Idnurm, A.; Stajich, J. E.; Kronstad, J. W.; Sanyal, K.; Heitman, J.; Fraser, J. A.; Cuomo, C. A.; Dietrich, F. S. Analysis of the Genome and Transcriptome of

Cryptococcus Neoformans Var. Grubii Reveals Complex RNA Expression and Microevolution Leading to Virulence Attenuation. *PLoS Genet.* **2014**, *10* (4), e1004261. https://doi.org/10.1371/journal.pgen.1004261

(7) Danecek, P.; Bonfield, J. K.; Liddle, J.; Marshall, J.; Ohan, V.; Pollard, M. O.; Whitwham, A.; Keane, T.; McCarthy, S. A.; Davies, R. M.; Li, H. Twelve Years of SAMtools and BCFtools. *GigaScience* **2021**, *10* (2), giab008. https://doi.org/10.1093/gigascience/giab008

(8) Liu, D. Algorithms for Efficiently Collapsing Reads with Unique Molecular Identifiers. *PeerJ* **2019**, *7*, e8275. https://doi.org/10.7717/peerj.8275

(9) Liao, Y.; Smyth, G. K.; Shi, W. featureCounts: An Efficient General Purpose Program for Assigning Sequence Reads to Genomic Features. *Bioinformatics* **2014**, *30* (7), 923–930. https://doi.org/10.1093/bioinformatics/btt656

(10) Ewels, P.; Magnusson, M.; Lundin, S.; Käller, M. MultiQC: Summarize Analysis Results for Multiple Tools and Samples in a Single Report. *Bioinformatics* **2016**, *32* (19), 3047–3048. https://doi.org/10.1093/bioinformatics/btw354

(11) Okonechnikov, K.; Conesa, A.; García-Alcalde, F. Qualimap 2: Advanced Multi-Sample Quality Control for High-Throughput Sequencing Data. *Bioinformatics* **2016**, *32* (2), 292–294. https://doi.org/10.1093/bioinformatics/btv566

(12) Wang, L.; Wang, S.; Li, W. RSeQC: Quality Control of RNA-Seq Experiments. *Bioinformatics* **2012**, *28* (16), 2184–2185. https://doi.org/10.1093/bioinformatics/bts356

(13) Robinson, M. D.; McCarthy, D. J.; Smyth, G. K. edgeR: A Bioconductor Package for Differential Expression Analysis of Digital Gene Expression Data. *Bioinformatics* **2010**, *26* (1), 139–140. https://doi.org/10.1093/bioinformatics/btp616

(14) Chen, Y.; Lun, A. T. L.; Smyth, G. K. From Reads to Genes to Pathways: Differential Expression Analysis of RNA-Seq Experiments Using Rsubread and the edgeR Quasi-Likelihood Pipeline. *F1000Research* **2016**, *5*, 1438. https://doi.org/10.12688/f1000research.8987.2

(15) Kanehisa, M.; Goto, S. KEGG: Kyoto Encyclopedia of Genes and Genomes. *Nucleic Acids Res.* **2000**, *28* (1), 27–30. https://doi.org/10.1093/nar/28.1.27

(16) Kanehisa, M. Toward Understanding the Origin and Evolution of Cellular Organisms. *Protein Sci. Publ. Protein Soc.* **2019**, *28* (11), 1947–1951. https://doi.org/10.1002/pro.3715

(17) Kanehisa, M.; Furumichi, M.; Sato, Y.; Matsuura, Y.; Ishiguro-Watanabe, M. KEGG: Biological Systems Database as a Model of the Real World. *Nucleic Acids Res.* **2025**, *53* (D1), D672–D677. https://doi.org/10.1093/nar/gkae909

(18) UniProt Consortium. UniProt: The Universal Protein Knowledgebase in 2021. *Nucleic Acids Res.* **2021**, *49* (D1), D480–D489. https://doi.org/10.1093/nar/gkaa1100

(19) Ashburner, M.; Ball, C. A.; Blake, J. A.; Botstein, D.; Butler, H.; Cherry, J. M.; Davis, A. P.; Dolinski, K.; Dwight, S. S.; Eppig, J. T.; Harris, M. A.; Hill, D. P.; Issel-Tarver, L.; Kasarskis, A.; Lewis, S.; Matese, J. C.; Richardson, J. E.; Ringwald, M.; Rubin, G. M.; Sherlock, G. Gene Ontology: Tool for the Unification of Biology. The Gene Ontology Consortium. *Nat. Genet.* **2000**, *25* (1), 25–29. https://doi.org/10.1038/75556

(20) Gene Ontology Consortium; Aleksander, S. A.; Balhoff, J.; Carbon, S.; Cherry, J. M.; Drabkin, H. J.; Ebert, D.; Feuermann, M.; Gaudet, P.; Harris, N. L.; Hill, D. P.; Lee, R.; Mi, H.; Moxon, S.; Mungall, C. J.; Muruganugan, A.; Mushayahama, T.; Sternberg, P. W.; Thomas, P. D.; Van Auken, K.; Ramsey, J.; Siegele, D. A.; Chisholm, R. L.; Fey, P.; Aspromonte, M. C.; Nugnes, M. V.; Quaglia, F.; Tosatto, S.; Giglio, M.; Nadendla, S.; Antonazzo, G.; Attrill, H.; Dos Santos, G.; Marygold, S.; Strelets, V.; Tabone, C. J.; Thurmond, J.; Zhou, P.; Ahmed, S. H.; Asanitthong, P.; Luna Buitrago, D.; Erdol, M. N.; Gage, M. C.; Ali Kadhum, M.; Li, K. Y. C.; Long, M.; Michalak, A.; Pesala, A.; Pritazahra, A.; Saverimuttu, S. C. C.; Su, R.; Thurlow, K. E.; Lovering, R. C.; Logie, C.; Oliferenko, S.; Blake, J.; Christie, K.; Corbani, L.; Dolan, M. E.; Drabkin, H. J.; Hill, D. P.; Ni, L.; Sitnikov, D.; Smith, C.; Cuzick, A.; Seager, J.; Cooper, L.; Elser, J.; Jaiswal, P.; Gupta, P.; Jaiswal, P.; Naithani, S.; Lera-Ramirez, M.; Rutherford, K.; Wood, V.; De Pons, J. L.; Dwinell, M. R.; Hayman, G. T.; Kaldunski, M. L.; Kwitek, A. E.; Laulederkind, S. J. F.; Tutaj, M. A.; Vedi, M.; Wang, S.-J.; D’Eustachio, P.; Aimo, L.; Axelsen, K.; Bridge, A.; Hyka-Nouspikel, N.; Morgat, A.; Aleksander, S. A.; Cherry, J. M.; Engel, S. R.; Karra, K.; Miyasato, S. R.; Nash, R. S.; Skrzypek, M. S.; Weng, S.; Wong, E. D.; Bakker, E.; Berardini, T. Z.; Reiser, L.; Auchincloss, A.; Axelsen, K.; Argoud-Puy, G.; Blatter, M.-C.; Boutet, E.; Breuza, L.; Bridge, A.; Casals-Casas, C.; Coudert, E.; Estreicher, A.; Livia Famiglietti, M.; Feuermann, M.; Gos, A.; Gruaz-Gumowski, N.; Hulo, C.; Hyka-Nouspikel, N.; Jungo, F.; Le Mercier, P.; Lieberherr, D.; Masson, P.; Morgat, A.; Pedruzzi, I.; Pourcel, L.; Poux, S.; Rivoire, C.; Sundaram, S.; Bateman, A.; Bowler-Barnett, E.; Bye-A-Jee, H.; Denny, P.; Ignatchenko, A.; Ishtiaq, R.; Lock, A.; Lussi, Y.; Magrane, M.; Martin, M. J.; Orchard, S.; Raposo, P.; Speretta, E.; Tyagi, N.; Warner, K.; Zaru, R.; Diehl, A. D.; Lee, R.; Chan, J.; Diamantakis, S.; Raciti, D.; Zarowiecki, M.; Fisher, M.; James-Zorn, C.; Ponferrada, V.; Zorn, A.; Ramachandran, S.; Ruzicka, L.; Westerfield, M. The Gene Ontology

Knowledgebase in 2023. *Genetics* **2023**, *224* (1), iyad031. https://doi.org/10.1093/genetics/iyad031

(21) Wu, T.; Hu, E.; Xu, S.; Chen, M.; Guo, P.; Dai, Z.; Feng, T.; Zhou, L.; Tang, W.; Zhan, L.; Fu, X.; Liu, S.; Bo, X.; Yu, G. clusterProfiler 4.0: A Universal Enrichment Tool for Interpreting Omics Data. *Innov. Camb. Mass* **2021**, *2* (3), 100141. https://doi.org/10.1016/j.xinn.2021.100141
